# ZOMBI2: simulating dependent evolution across species, genomes, sequences and traits

**DOI:** 10.64898/2026.12.06.771687

**Authors:** Adrián A. Davín, Alyssa Henderson, Krister Swenson, Shinichi Sunagawa

## Abstract

Genome content, phenotypes, and lineage diversification can influence one another, yet phylogenetic benchmarks commonly simulate them as separate processes. We developed ZOMBI2 to generate datasets in which these dependencies are specified explicitly. ZOMBI2 simulates species trees under birth–death processes; genomes at different resolutions, with gene gains, losses and rearrangements; nucleotide and amino-acid sequences with substitutions, insertions, deletions and rate variation; and continuous or discrete traits. Users can make an evolutionary parameter depend on a trait, gene content or sequence composition. The controlling state is the *driver*, and the parameter it affects is the *target*. When the driver does not depend on the target, the driver is simulated first, and the target is then simulated conditionally on the driver’s recorded history. When the driver and target influence each other, they are simulated jointly. We present three worked examples that use these interdependencies to examine habitat-dependent gene transfer, gene-dependent diversification, and feedback between habitat and gene loss. The examples illustrate how extinction, limited character variation, and the choice of observed character affect phylogenetic inference. Our Python library and command-line interface support seeded simulations and produce event histories, gene trees, and ancestral states for evaluating inference methods. ZOMBI2 is available under the MIT licence, with documentation and a gallery of executable examples available online.

## Introduction

Evaluating phylogenetic methods is difficult because the true evolutionary history behind an empirical dataset is usually unknown. The gene tree underlying a set of sequences, the gains and losses that shaped a genome, and ancestral trait values must themselves be inferred. Simulations generate data together with their evolutionary histories, providing a known reference against which inference methods can be evaluated.

Zombi (Davín et al. 2020), hereafter ZOMBI1, was developed to provide ground truth for phylogenetic studies. It combined birth–death species trees with time-varying rates, genome-level events (duplication, transfer, loss, translocations and inversions) and complete gene-tree/species-tree reconciliations, retaining lineages that subsequently became extinct. ZOMBI1 has since been used in marker-gene and reconciliation benchmarks (Secaira-Morocho et al. 2025), evaluations of phylogenetic reconciliation methods (Coleman et al. 2021), tests of archaeal taxonomy (Rinke et al. 2021), and dating of the bacterial tree of life (Davín et al. 2025). ZOMBI2 supports these applications by providing complete species and gene histories, including their reconciliation, as ground truth for evaluating phylogenetic methods.

ZOMBI1’s main limitation is the independence of its evolutionary levels: a process at one level could not respond to the state of another. Other limitations concern model flexibility and accessibility. For example: duplication, transfer and loss rates can vary among genomes but not among gene copies or along a lineage; simulations cannot start from an annotated genome; chromosomes are necessarily circular with fixed karyotypes; intergenic sequence evolution is absent; and traits cannot be simulated. ZOMBI1 provides a command-line interface but no dedicated Python API.

Many phylogenomic simulators, including ALF (Dalquen et al. 2012), SimPhy (Mallo et al. 2016) and AsymmeTree (Schaller et al. 2022), first generate a species tree, then gene histories, and finally sequences. This sequence can support a one-way dependency when a completed history determines a later process’s parameters, but feedback requires the connected processes to be simulated together. State-dependent diversification models allow speciation and extinction rates to depend on a trait state (Maddison et al. 2007; FitzJohn 2012; Goldberg and Igić 2012), but these models do not explicitly simulate genome evolution. Aevol (Luiselli et al. 2025) decodes genomes into phenotypes under selection in a population of digital organisms. However, these approaches do not provide a common framework for modelling both one-way dependencies and feedback among genome content, traits and lineage diversification along a phylogeny. ZOMBI2 provides this framework and extends the capabilities of existing simulators (Table 1).

**Table 1.**
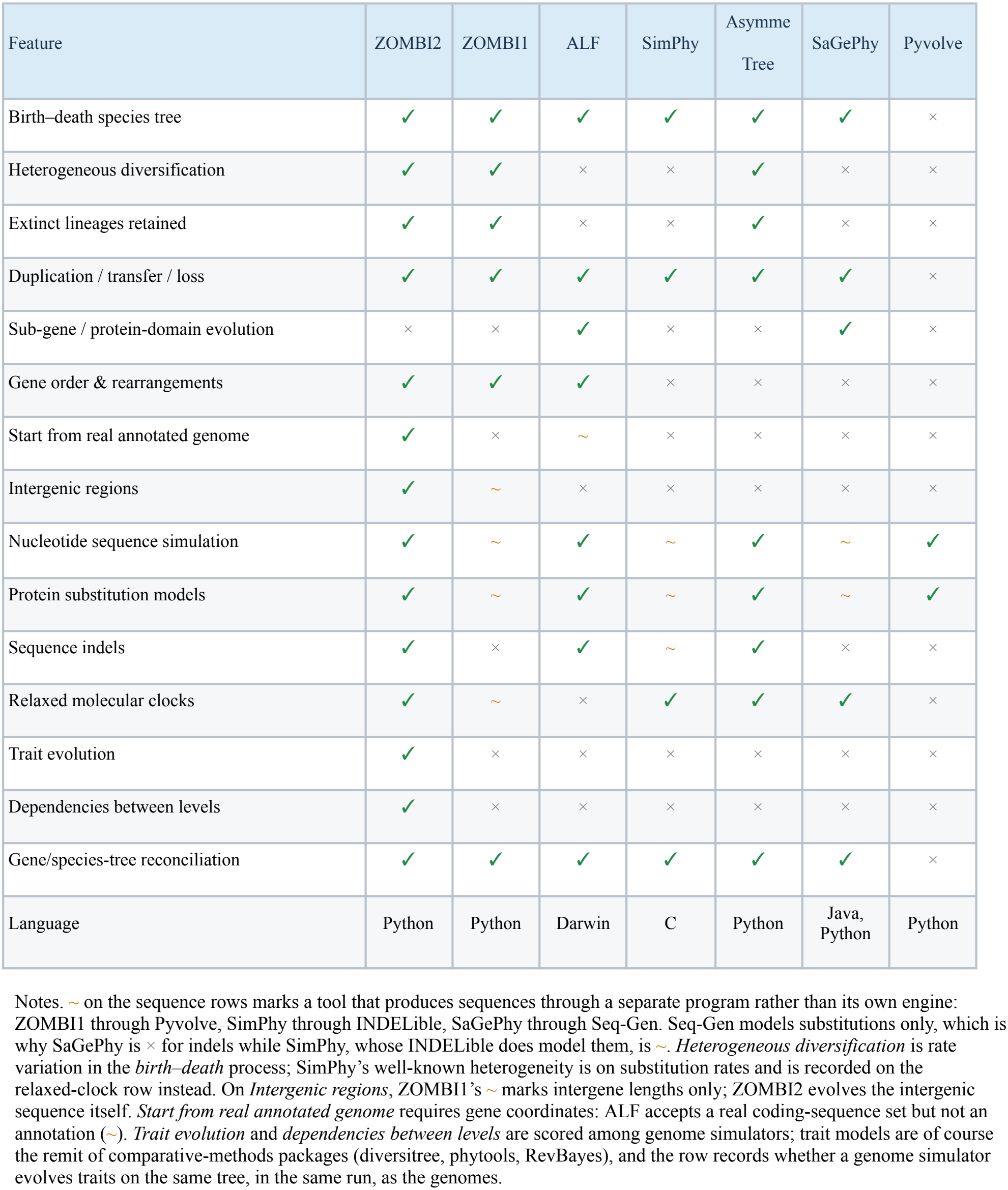
Feature comparison between widely used evolution simulators (ALF (Dalquen et al. 2012), SimPhy (Mallo et al. 2016), AsymmeTree (Schaller et al. 2022), SaGePhy (Kundu and Bansal 2019), Pyvolve (Spielman and Wilke 2015)). ✓ available in the tool itself, ∼ available through a bundled or external program, or partial, × not available.

| Feature | ZOMBI2 | ZOMBI1 | ALF | SimPhy | AsymmeTree | SaGePhy | Pyvolve |
|---|---|---|---|---|---|---|---|
| Birth–death species tree | ✓ | ✓ | ✓ | ✓ | ✓ | ✓ | × |
| Heterogeneous diversification | ✓ | ✓ | × | × | ✓ | × | × |
| Extinct lineages retained | ✓ | ✓ | × | × | ✓ | × | × |
| Duplication / transfer / loss | ✓ | ✓ | ✓ | ✓ | ✓ | ✓ | × |
| Sub-gene / protein-domain evolution | × | × | ✓ | × | × | ✓ | × |
| Gene order & rearrangements | ✓ | ✓ | ✓ | × | × | × | × |
| Start from real annotated genome | ✓ | × | ~ | × | × | × | × |
| Intergenic regions | ✓ | ~ | × | × | × | × | × |
| Nucleotide sequence simulation | ✓ | ~ | ✓ | ~ | ✓ | ~ | ✓ |
| Protein substitution models | ✓ | ~ | ✓ | ~ | ✓ | ~ | ✓ |
| Sequence indels | ✓ | × | ✓ | ~ | ✓ | × | × |
| Relaxed molecular clocks | ✓ | ~ | × | ✓ | ✓ | ✓ | × |
| Trait evolution | ✓ | × | × | × | × | × | × |
| Dependencies between levels | ✓ | × | × | × | × | × | × |
| Gene/species-tree reconciliation | ✓ | ✓ | ✓ | ✓ | ✓ | ✓ | × |
| Language | Python | Python | Darwin | C | Python | Java, Python | Python |

Notes. ~ on the sequence rows marks a tool that produces sequences through a separate program rather than its own engine: ZOMBI1 through Pyvolve, SimPhy through INDELible, SaGePhy through Seq-Gen. Seq-Gen models substitutions only, which is why SaGePhy is × for indels while SimPhy, whose INDELible does model them, is ~. *Heterogeneous diversification* is rate variation in the *birth–death* process; SimPhy’s well-known heterogeneity is on substitution rates and is recorded on the relaxed-clock row instead. On *Intergenic regions*, ZOMBI1’s ~ marks intergene lengths only; ZOMBI2 evolves the intergenic sequence itself. *Start from real annotated genome* requires gene coordinates: ALF accepts a real coding-sequence set but not an annotation (~). *Trait evolution* and *dependencies between levels* are scored among genome simulators; trait models are of course the remit of comparative-methods packages (diversitree, phytools, RevBayes), and the row records whether a genome simulator evolves traits on the same tree, in the same run, as the genomes.

ZOMBI2 retains ZOMBI1’s sequential, reproducible pipeline, human-readable output and complete histories of extant and extinct lineages, but rebuilds and extends every level. Genomes can be simulated at three resolutions: 1) gene-family copy numbers, without assigning genes to positions on chromosomes; 2) genes arranged along chromosomes, with their positions and order recorded; and 3) base-pair coordinates for genes and intergenic regions. Simulations can also start from an annotated genome. Sequence evolution models include indels, site profiles and relaxed clocks; traits are introduced; and rates can vary through time, among lineages or by inheritance. Crucially, the state produced at one level can determine a rate at another—for example, a trait can modify gene-loss rates or a gene family can modify speciation rates.

## Results

### The simulation levels of ZOMBI2

ZOMBI2 comprises four simulation levels (Fig. 1). Genomes and traits evolve on a species tree. At the genome level, gene origination, duplication, transfer and loss shape the gene trees of individual families. These event-annotated gene trees provide ground truth for benchmarking reconciliation methods. The sequence level then evolves nucleotide or amino-acid sequences along these trees.

**Figure 1.**
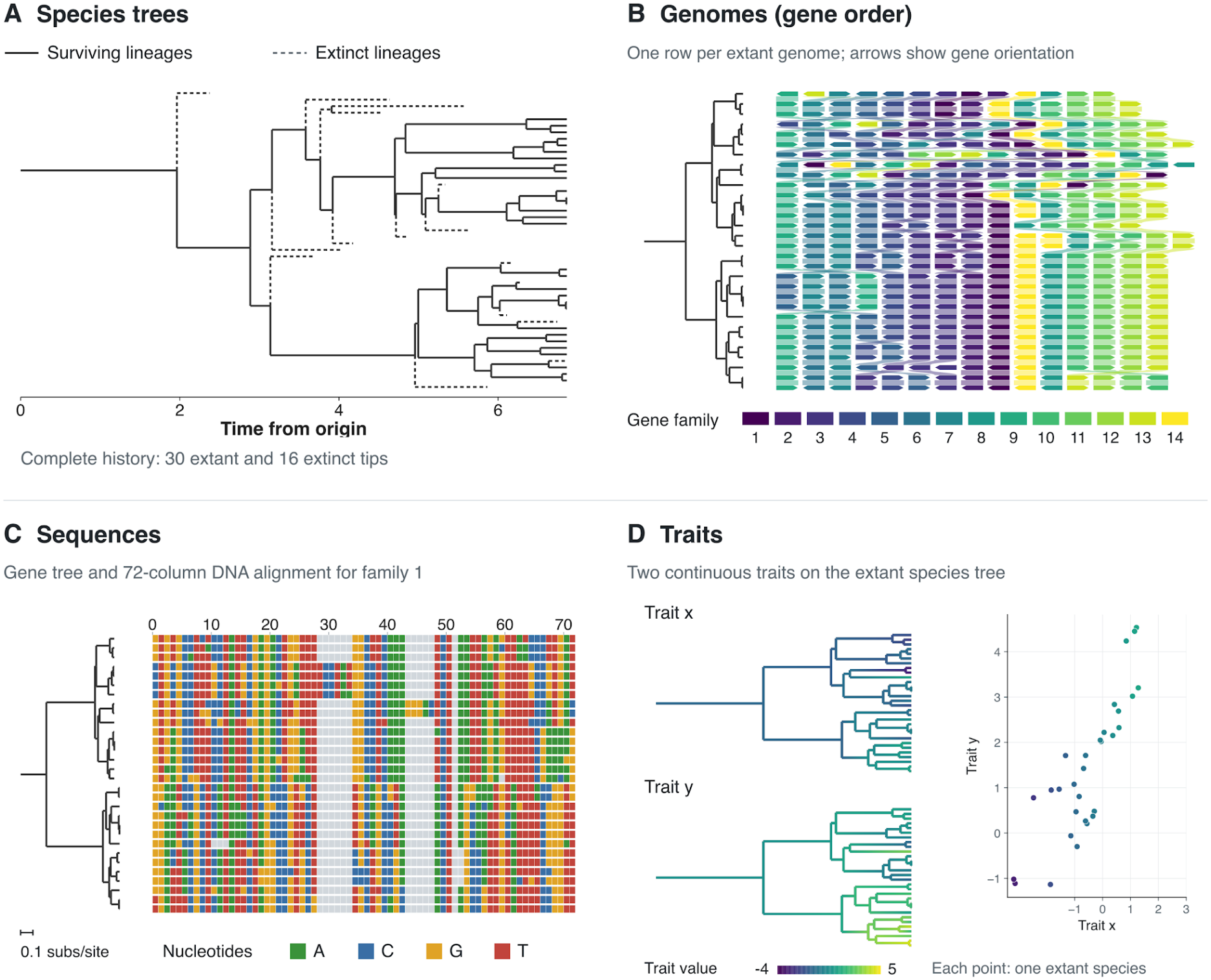
The four simulation levels of ZOMBI2, illustrated on one simulated species history. (A) The complete species tree contains 30 extant and 16 extinct tips; dashed branches lead only to extinct descendants. Time is measured from the origin of the tree. (B) Gene orders of the 30 extant species, aligned to their species tree. Each arrow represents a gene and its strand direction. Colours identify 14 gene families, numbered by their ancestral order in single chromosomes. (C) The gene tree and 72-column DNA alignment for family 1, which is single-copy in all 30 extant species. Sequences were simulated with a threefold rate multiplier on the two basal branches to illustrate between-clade divergence. Branch lengths represent expected substitutions per site; colours identify nucleotides, and grey cells indicate alignment gaps. (D) Two continuous traits simulated by correlated Brownian motion on the same species tree, with an increment correlation of 0.9. Branch colours interpolate between simulated ancestral and descendant values using a shared scale. Each scatterplot point represents one extant species and is coloured by its value of trait x. Alt text: Four panels display a species tree with extinct branches dashed, gene orders with gene families distinguished by colour, one gene family’s DNA alignment beside its gene tree, and two correlated continuous traits shown on trees and in a scatterplot. Legends explain all colours and symbols.

### Species trees

ZOMBI2 grows a dated species tree forward from a single lineage using an event-by-event (Gillespie) birth–death process (Gillespie 1976, 1977); alternatively, users can supply a dated Newick tree. All later levels use this tree as their backbone. Rates may be constant, follow a time schedule, or skyline (Stadler 2011), decline as diversity approaches carrying capacity (Rabosky and Lovette 2008; Etienne et al. 2012), be inherited from parent to daughter, as in ClaDS (Maliet et al. 2019), or be drawn independently for each lineage. With among-lineage variation, event rates are branch specific, allowing faster-diversifying clades to accumulate tips more rapidly. Scheduled mass-extinction pulses remove each standing lineage independently with a specified probability. Incomplete sampling marks a fraction of survivors as unobserved and therefore changes observation rather than process (Stadler 2009). Fossils are recovered along each branch by a Poisson process without altering the tree (Heath et al. 2014). Extinct lineages remain available throughout, enabling gene transfers from extinct donors (Szöllősi et al. 2013b).

Genomes.

Genomes can be simulated at three resolutions, with different levels of detail and computational cost. At family resolution, a genome is a multiset of gene families, with one event-annotated gene tree per family. At gene-order resolution (“ordered” in ZOMBI2), genomes are represented as chromosomes with explicit gene order and orientation; genome rearrangements include inversions, transpositions and translocations, while chromosome fission, fusion, chromosome loss and the creation of new replicons allow the karyotype to evolve. At nucleotide resolution, genes and intergenic regions are represented in base-pair coordinates. Simulations can start from an annotated genome: a GFF3 file specifies genes at their starting coordinates, and a paired FASTA supplies the starting sequence. Insertions and deletions can affect both genes and intergenic regions. Gene and intergenic sequences can evolve under different substitution models and at different rates. At every resolution, gene families undergo duplication, transfer, loss and gene origination along each branch.

Sequences.

Gene sequences evolve along the gene trees generated by genome simulation. At nucleotide resolution, ZOMBI2 also simulates intergenic sequences and outputs complete genomes for ancestral nodes and tips. Available substitution models include four nucleotide models (Jukes and Cantor 1969; Kimura 1980; Hasegawa et al. 1985; Tavaré 1986), the Poisson amino-acid model and four empirical models—Dayhoff (Dayhoff et al. 1978), JTT (Jones et al. 1992), WAG (Whelan and Goldman 2001) and LG (Le and Gascuel 2008), or a user-specified matrix for any alphabet. Coding sequences can also evolve under the GY94 codon model (Goldman and Yang 1994). Among-site rate variation follows a discretised Gamma distribution, optionally with an invariant class (Yang 1994; Gu et al. 1995). Protein families may instead use site-specific equilibrium-frequency profiles while retaining the exchange rates of the base model. At family and gene-order resolutions, sequence insertions and deletions occur at rates relative to substitution, so the same lineage clock scales substitutions and indels; indel lengths may follow any chosen distribution. At nucleotide resolution, insertions and deletions are simulated at genome-event rates rather than rates relative to substitution. Among-lineage variation can use a strict clock, uncorrelated branch rates (Drummond et al. 2006), or inherited lognormal multipliers applied at each split. The inherited model introduces autocorrelation but does not scale rate variance by branch duration as in the time-based model of Thorne et al. (1998). Ancestral sequences are recorded at every internal node, allowing reconstruction methods to be scored residue by residue.

Traits.

ZOMBI2 simulates continuous and discrete traits along the species tree and records their values at every node. Continuous traits can diffuse by Brownian motion (Felsenstein 1985), revert towards an optimum under Ornstein–Uhlenbeck dynamics (Hansen 1997; Butler and King 2004), decelerate through a stepwise rate schedule approximating an early burst (Harmon et al. 2010), change rate from parent to daughter, slow as standing diversity increases, evolve as a correlated set (Clavel et al. 2015), or shift among several optima (Beaulieu et al. 2012). Discrete traits evolve as a Markov chain simulated exactly along each branch (Lewis 2001), or arise by thresholding an underlying continuous liability (Felsenstein 2012).

### Dependent runs

The models above simulate one level at a time. Sequential runs are independent unless one process is allowed to affect another. Many biological scenarios require such a dependency: habitat may alter gene-loss rates, a gene may change diversification, or a trait may accelerate the molecular clock. ZOMBI2 represents these effects as *connections*, allowing a parameter to depend on a state at another level or on a separate object within the same level, such as one gene family affecting another (Fig. 2). Each connection specifies a dependence in the generating process and its effect on the target parameter. For comparison, users can simulate the model with the connection disabled while keeping all other model settings unchanged. Even when the connection is enabled, the dependence it introduces may not produce a detectable association in data from present-day species.

**Figure 2.**
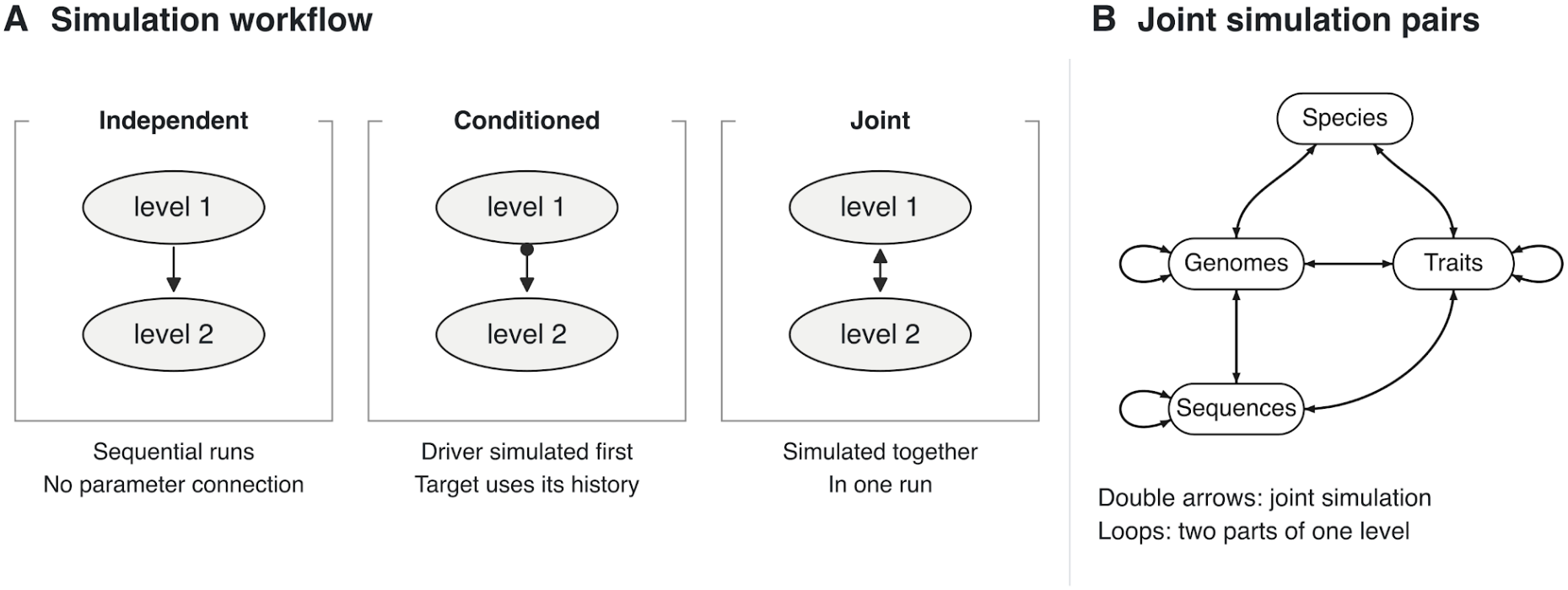
Dependent simulations in ZOMBI2. (A) Independent, conditioned and joint execution. Independent runs have no state-to-parameter connection between the simulated processes. In a conditioned run, a completed driver history determines a parameter in the subsequent target simulation (filled dot). A joint run advances two dependent components together because neither can be completed first. The plain arrow in the independent example indicates the sequence of runs, rather than a parameter connection. (B) Pairs of evolutionary levels supported in joint runs. A double-headed edge indicates that the two components are simulated together; it does not require two explicit, opposing connections. A loop denotes two parts of one level. Connections that drive species diversification make the species tree an output of the joint run; the other pairs use a supplied species tree. Alt text: Two panels explain dependent simulations. The first contrasts sequential independent runs, a driver followed by a conditioned target, and two processes simulated jointly. The second links Species, Genomes, Sequences and Traits by double-headed edges for supported joint pairs, with loops for within-level dependencies. There is no direct joint edge between Species and Sequences.

Each connection has three parts. The *driver* is the simulated state used to determine the target parameter, such as a trait state, the presence of a gene family or a genome’s gene count. The *target* is the parameter controlled by the driver. The *link* specifies how the driver affects the target. For example, habitat can control the gene-loss rate through a table assigning rate multipliers of four to aquatic lineages and one to terrestrial lineages. Users declare a connection by writing the link directly on the target rate. Supplementary Table S4 illustrates the syntax. Serializable rate expressions can be used in Python, on the command line and in TOML parameter files. Python users can also supply functions where the API accepts them.

Most connections can be simulated sequentially: one run generates the driver, and a second generates the target after the connection is declared. We call these *conditioned runs*. *Joint simulation* is required when the elements must evolve simultaneously. This occurs with opposing connections—for example, a trait controlling a gene’s substitution rate while the gene’s composition controls the trait. Joint simulation is also required when a driver affects the history on which it evolves. For example, a gene’s sequence composition can control gene-loss rates, which determine whether copies of that gene persist. Similarly, a trait can control speciation, which shapes the tree along which the trait evolves. In these cases, neither component can be simulated first.

The documentation lists the supported driver–target combinations. Drivers may be traits, specific gene families (Fig. 3), user-defined modules of gene families (Fig. 4), or the sequence composition of a particular gene. Targets include genome-level duplication, transfer, loss and origination rates; the choice of transfer recipients, which permits transfer highways; and *event extent*, measured as the number of genes affected at gene-order resolution or base pairs affected at the nucleotide resolution. A run may contain several connections, each declared on its own target.

**Figure 3.**
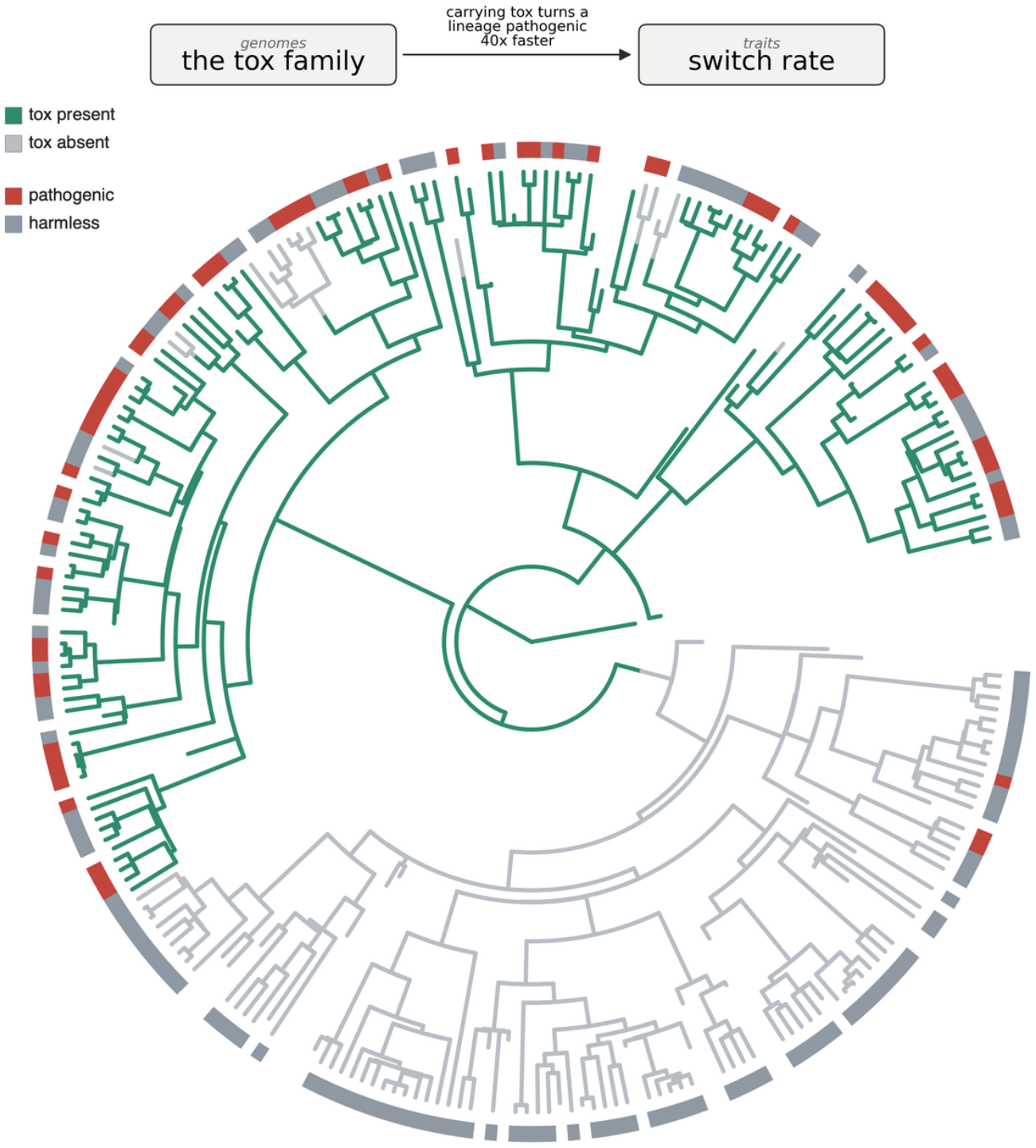
A gene drives a trait. The presence of a toxin family is the driver, mapped onto branches from its gene tree. It changes within a branch when the family is gained or its last copy is lost. The outer ring shows the resulting pathogenicity at each tip. When the toxin family is present, transitions from harmless to pathogenic occur at a higher rate. The reverse transition rate does not depend on the family. Of 200 tips, 105 carry the family. Among the 66 pathogenic tips, 58 carry it and the remaining 8 arise from the background rate. Alt text: A species tree maps the presence and absence of a toxin gene family, with a ring marking pathogenicity at the tips. The gene increases the transition rate into pathogenicity; pathogenic tips mostly carry the family.

**Figure 4.**
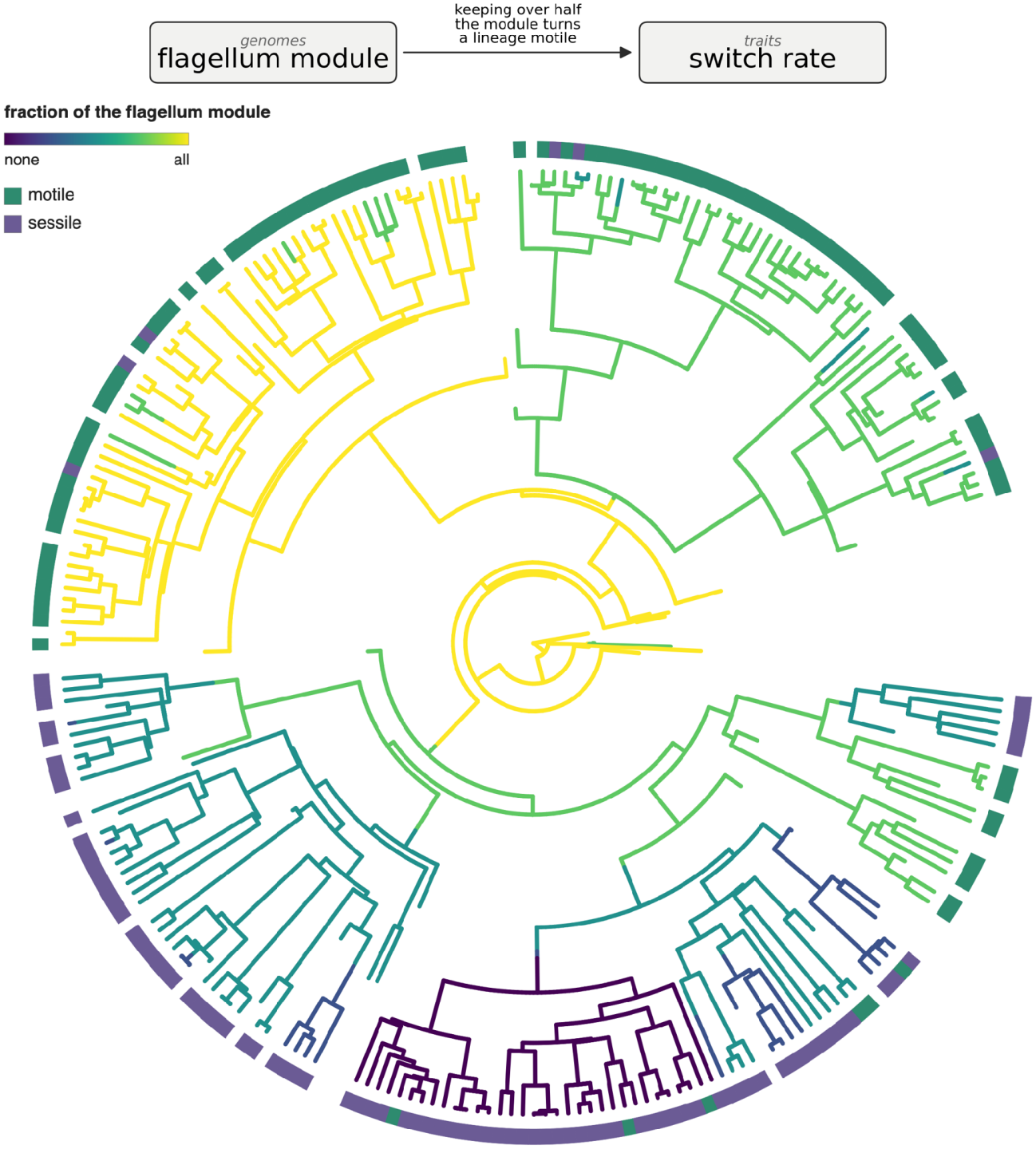
A module drives a trait through a threshold. Four gene families form a flagellum, and the driver is the fraction present in each lineage. The response is thresholded: lineages retaining more than half of the module become motile twenty times faster, whereas those retaining half or less become sessile at the same multiplied rate. The ring shows motility at each tip. Opposite mappings connect both transitions to module completion, so the trait tracks gene content: the predicted state covers 95% of total branch length and 187 of 200 tips. Alt text: A species tree shows retention of four flagellum gene families and a tip ring showing motility. Motility follows a threshold in module completion: retaining more than half of the families favours the motile state.

A simulation is exact when every driver changes only at discrete times, as when a trait appears at time 2: rates remain constant between events, satisfying the assumption of a Gillespie step. Drivers that vary between events, such as diffusing traits or sequence composition, require an approximation. Each branch is divided into short intervals within which the driver is held fixed. At an interval boundary, a conditioned run reads the value from the previously simulated driver trajectory, whereas a joint run advances the driver model over that interval.

Table 2 summarizes examples of dependent simulations; Supplementary Table S4 provides the full catalogue of models, references and code examples. The project website provides a gallery of worked examples, including the generating code and illustrations produced with Phylustrator (Davín 2026a), a plotting library designed to read ZOMBI2 output.

**Table 2.** Examples of dependent simulations in ZOMBI2.

| **Example** | **Driver** | **Target** | **Execution** |
|---|---|---|---|
| Trait-dependent molecular evolution | Habitat or another trait | Sequence substitution rate | Conditioned |
| Multi-optimum OU | Discrete habitat state | Optimum of a continuous trait | Conditioned |
| State-dependent diversification: BiSSE, MuSSE and QuaSSE | Discrete or continuous trait | Speciation and/or extinction rates | Joint |
| Habitat-dependent gene transfer | Habitats of donor and recipient | Choice of transfer recipient | Conditioned |
| Gene-dependent diversification | Presence of a gene family | Speciation rate | Joint |
| Genome–habitat feedback | Habitat and gene-family presence | Gene-loss and habitat-switching rates, respectively | Joint |

Conditioned simulations use a previously simulated driver history. Joint simulations generate the connected components together. Execution modes refer to the examples shown. Continuous drivers are evaluated using the interval approximation described in the text. Model references and code examples are provided in Supplementary Table S4.

### Three worked examples

Three examples show how ZOMBI2 can generate data with a known history and use them to test phylogenetic inference. The repository contains the scripts, seeds and outcomes, and the website provides a companion page for each example. The first biases gene-transfer recipients towards the donor’s habitat and asks whether ancestral habitats can be recovered from the inferred transfers. The second lets a gene family affect speciation and tests whether Binary State Speciation and Extinction (BiSSE) identifies it. The third creates feedback between a genome and a trait and asks whether a test of correlated evolution detects the dependence.

### Can horizontal gene transfer reveal ancestral habitats?

Horizontal transfer is more likely between lineages that share a habitat, so an inferred transfer network retains information about where ancestral lineages lived. To illustrate an application of conditioned simulations, we explored ancestral-habitat reconstruction in a single simulated dataset. A two-state habitat evolved first on a complete tree with 100 extant and 75 extinct lineages. Switches were rare, causing each habitat to occupy entire clades. We then evolved 1,000 gene families on the same tree under constant duplication, transfer and loss rates. A conditioned connection gave transfer recipients sharing the donor’s habitat at that moment a tenfold preference. As a result, 90.1% of the 4,750 transfers joined lineages in the same habitat (Fig. 5A,D).

**Figure 5.**
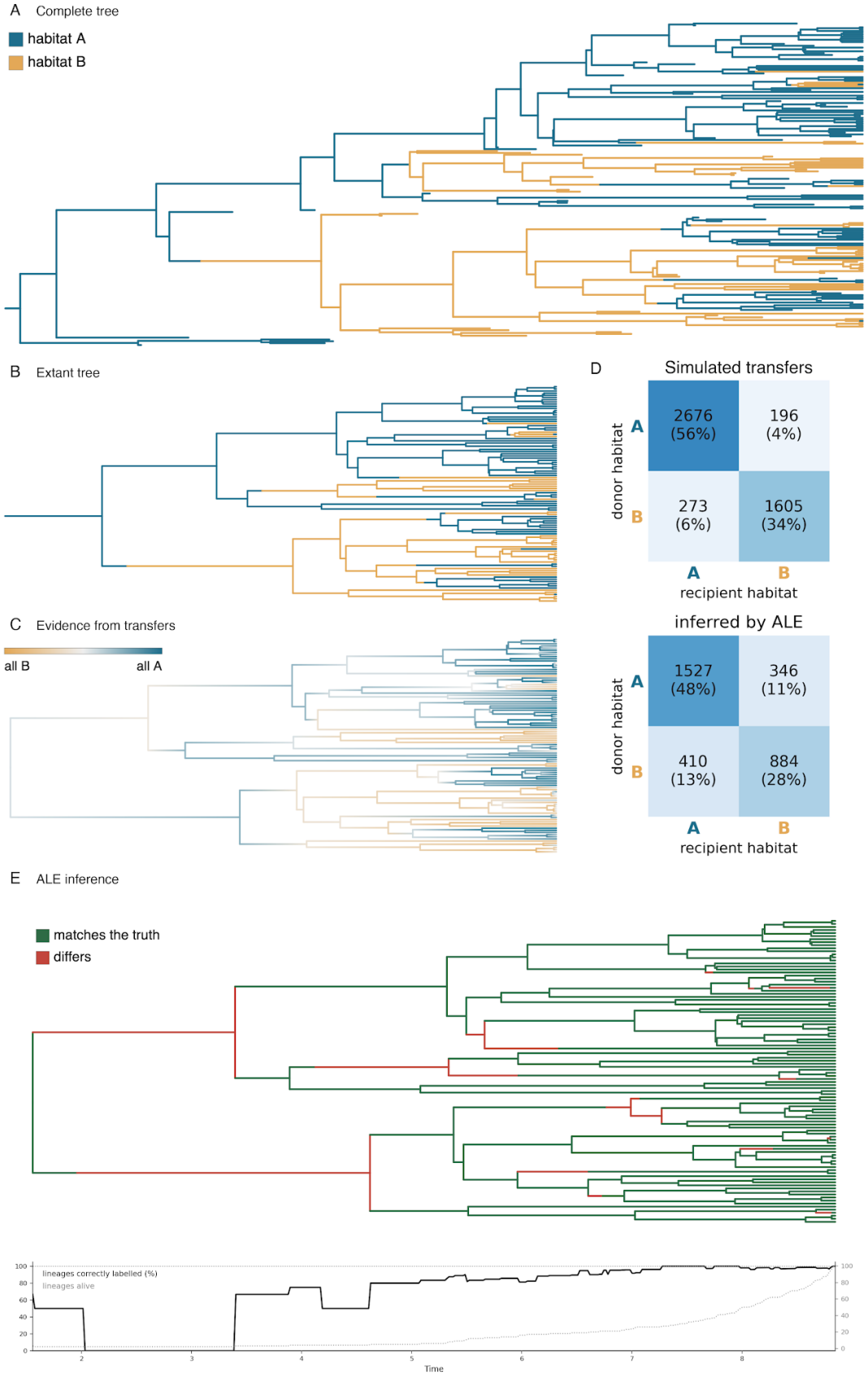
Inference of habitat via gene transfer. (A) the complete tree, coloured by the true habitat of every lineage, extinct lineages included. (B) the extant tree, coloured by the same true history; the colour changes within a branch at the instant of each switch. (C) each branch coloured by the habitat of its inferred transfer partners, from amber (all partners in habitat B) to blue (all partners in habitat A); pale branches have mixed evidence. (D) the transfer counts by habitat, simulated and inferred by ALE: the same-habitat share of gene transfer drops from 90% to 76%. (E) each branch’s assigned habitat compared with the true history; a branch whose true habitat switched is cut at the switch point. Beneath the tree, on the same time axis, the share of contemporaneous lineages correctly labelled (solid) and the number of lineages alive (dotted grey). Alt text: Panels compare complete and extant species trees with true habitat histories, ancestral habitats inferred from transfer partners, transfer counts, and reconstruction accuracy through time. The inferred transfer network retains habitat structure, while reconstruction errors concentrate in the deepest branches.

Only the extant species tree and extant gene trees were treated as observed data (Fig. 5B). One third of transfers left no trace because all descendants of the transferred copy died. Of the two thirds detectable in principle, 22.5% originated from donors without surviving descendants (Szöllősi et al. 2013b); these can be assigned only to the extant branch from which the donor lineage diverged. After extinction and reassignment, 86.6% of detectable transfers still joined lineages from the same habitat.

We reconciled the true gene tree of each family present in at least four species—718 of the original 1,000—against the extant species tree using ALEml_undated (ALE 0.4; Szöllősi et al. 2013a; Szöllősi et al. 2015). We scored donor–recipient branch pairs within each family. With a frequency threshold of at least 0.5, precision was 88.2% and recall 53.3% against 3,143 detectable true pairs in the scored families. Using all inferred calls, the frequency-weighted total in this replicate was close to the number of detectable transfer events (3,167 versus 3,160); 76.1% of the inferred network weight joined lineages in the same habitat (Fig. 5D).

We inferred ancestral habitats using the observed habitats of present-day tips to label their terminal branches (the branches ending at those tips). For each ancestral branch, we summed ALE transfer frequencies over its terminal-branch partners in each habitat, considering both donor and recipient connections, and assigned the habitat with the larger total (Fig. 5C). Transfers between two ancestral branches were not used. A tip’s present-day habitat was thus taken to represent its terminal branch, without reconstructing changes along that branch. An assignment was counted as correct if it matched the habitat occupying the largest fraction of the ancestral branch’s duration in the simulated history. This assigned all 99 ancestral branches, with 91 correct assignments (91.9%).

Tip-anchored voting on the projected true-transfer network classified 80 of 99 branches, with 67 correct (83.8%); an iterative variant classified 92, with 85 correct (92.4%). These networks and classified branch sets differed, so the one-replicate results do not establish a general accuracy ceiling. Using true gene trees isolates reconciliation error and excludes error from estimating gene trees from sequences. Errors were concentrated deep in the tree, where few lineages coexist: the correctly labelled share was zero over part of the deep tree and approached 100% at the present (Fig. 5E). An undated reconciliation cannot locate a habitat switch within a branch, so each of the seven branches that switched habitat is partly mislabelled regardless of the state assigned.

This example demonstrates a reconstruction workflow in one simulated dataset. Establishing its general accuracy and quantifying the additional information provided by transfers would require replicated simulations and comparison with reconstruction based only on the species tree and tip habitats.

### Can BiSSE find the gene that drives speciation?

Simulating a gene-dependent speciation rate requires a joint run. A named family, present in the root genome and lost per copy at rate 0.12, multiplies the speciation rate by a factor f while a lineage carries it. For each of six speciation-rate multipliers (f = 1, 1.25, 1.5, 2, 3 and 5), we grew 200 replicate clades to 150 extant tips. The f = 1 runs form the null because the multiplier is one. Every genome also carried a control family that was present at the root and lost at the same rate but affected no process. Changes in control prevalence can therefore reveal effects of tree shape shared by both families (Fig. 6).

**Figure 6.**
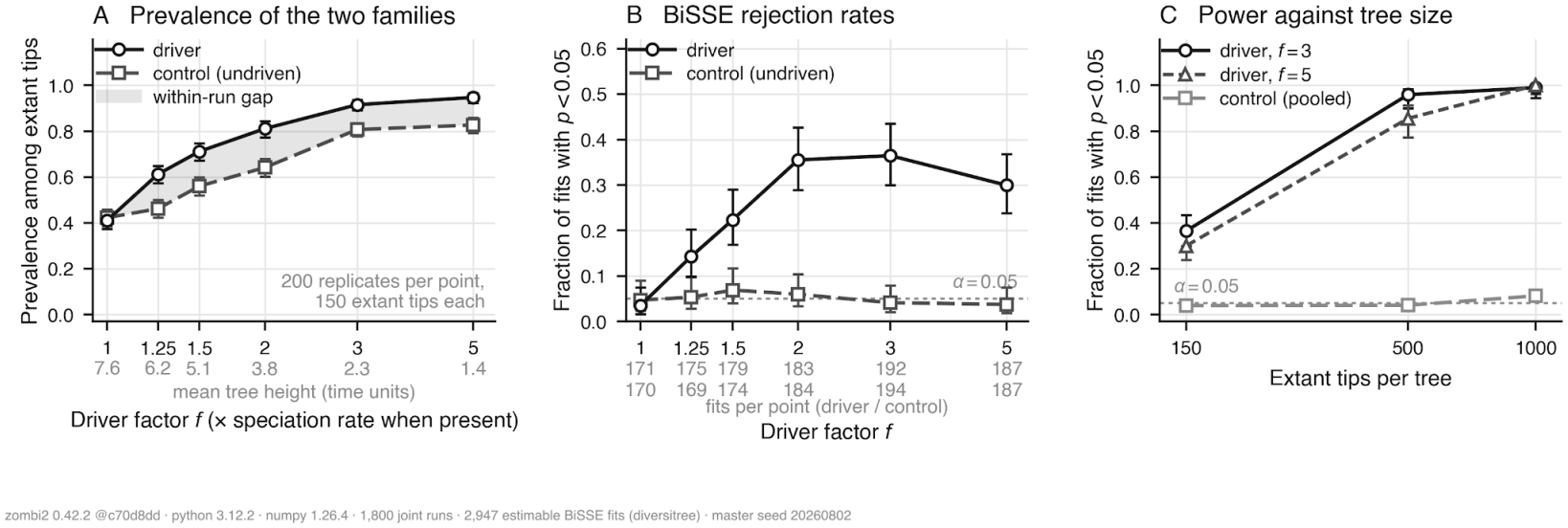
A gene that drives speciation, and what BiSSE sees. (A) prevalence of the driver family among 150 extant tips against the driver factor f (mean and 95% bootstrap CI, 200 replicates per point), with the undriven control family carried in the same genomes; the second row of tick labels is the mean tree height; the falling height is what raises the control’s prevalence. (B) the fraction of estimable replicates on which a BiSSE fit (diversitree; likelihood-ratio test against λ₁=λ₀, μ₁=μ₀, α=0.05) rejects state-independence, for the driver and for the control. Control rejection remains close to 5% in this 150-tip sweep; the driver’s power peaks near f=3 and falls at f=5 as the family approaches fixation. (C) Power against tree size: rerunning the f=3 and f=5 sweeps at 500 and 1,000 extant tips lifts detection to 86–100%. The control curve pools f = 3 and f = 5 at every tree size. The pooled control rejection rate at 1,000 tips is 8.2% (95% bootstrap CI 4.5–12.3%); this interval includes the nominal 5% level. Alt text: Three panels show driver and control gene prevalence, BiSSE detection rates as the speciation multiplier increases, and detection rates with larger trees. Strong effects increase prevalence but can reduce detection in small trees; larger trees improve power. The pooled control confidence interval at 1,000 tips includes the nominal 5% rejection rate.

Driver prevalence among extant tips rose from 0.41 under the null to 0.95 at five-fold (Fig. 6A). The control separated two causes of this increase. Its prevalence rose from 0.42 to 0.83 despite having no effect: driven clades reached 150 tips sooner—the mean tree height fell from 7.6 to 1.4—and younger trees had lost fewer copies of every family. At f = 3, driver prevalence exceeded the null by 0.50 (95% CI 0.46–0.55). Most of this increase was also present in the control, reflecting greater gene retention in shorter trees. On the same simulated trees, the driver was 0.11 more prevalent than the control (95% CI 0.08–0.14; sign-flip test p = 5 × 10⁻⁶), reflecting the faster proliferation of lineages carrying the driver. Empirical genomes would reveal only the raw difference; the simulated control exposes its two components.

We applied the widely used BiSSE model for state-dependent diversification (Maddison et al. 2007), to the simulated data. Following the documentation, we fitted BiSSE with diversitree (FitzJohn 2012) to the tip presence of both the driver and the control; Materials and Methods gives the full specification. We attempted 2,400 fits, of which 2,165 were estimable; 235 were skipped because the character was invariant at the tips. Detection rates below are conditional on estimable fits. At 150 tips, observed null rejection rates were close to the nominal level: under the null, BiSSE rejected for the driver in 6 of 171 fits (3.5%; Wilson 95% CI 1.6–7.4%), and it rejected for the control in 47 of 908 fits (5.2%; CI 3.7–6.8%) even on trees with genuine rate heterogeneity caused by the other family. When BiSSE rejected at f > 1, it assigned the higher speciation rate to carriers in 255 of 256 fits.

Power was the main limitation and was not monotonic in effect size (Fig. 6B): it reached 36% for a three-fold effect but only 30% for a five-fold effect. Stronger effects drove the family towards fixation and produced shorter, more uniform trees with fewer state changes to inform the likelihood (Maddison and FitzJohn 2015).

Larger trees clarified this limit (Fig. 6C). Repeating the f = 3 and f = 5 sweeps at 500 and 1,000 tips, using 100 matched-seed replicates at each size and 800 additional fits, raised power at f = 3 from 36% at 150 tips to 96% at 500 and 99% at 1,000; at f = 5 it rose from 30% to 86% and 100%. The five-fold deficit persisted at 500 tips but disappeared at 1,000. The increase in power with tree size supports limited information as an explanation for lower detection in the 150-tip simulations. At 1,000 tips, BiSSE rejected state independence for the control in 16 of 196 estimable fits (8.2%; 95% confidence interval 4.5–12.3%). This interval includes the nominal 5% rate, so these simulations do not establish false-positive inflation.

### Can Pagel’s test detect a feedback?

This example asks whether comparative methods can detect both connections of a feedback loop (Fig. 7B). In connection 1, a binary habitat trait, free-living or parasitic, drives the loss rate of every gene family: parasitic lineages lose copies five times faster. In connection 2, family A, present at the root, drives habitat: lineages that have lost A turn parasitic twelve times faster. Simulated jointly, the two connections reinforce each other (Fig. 7A).

**Figure 7.**
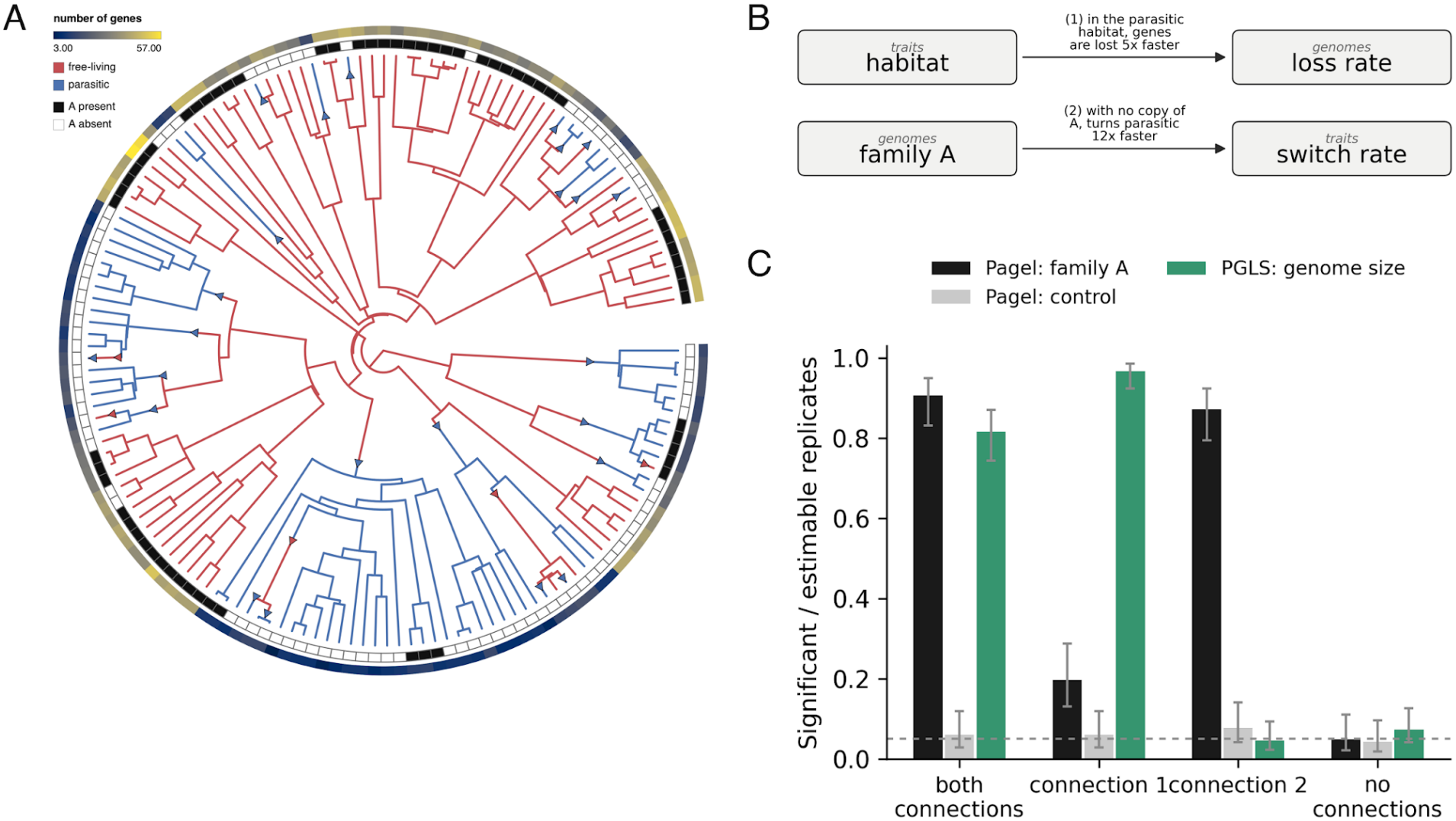
Genome–habitat feedback and its detection. (A) One replicate with both connections: branches are coloured by habitat, arrowheads mark switches, and rings show family A and genome size. (B) The two specified connections. (C) Rejection proportions among estimable replicates at α = 0.05, with Wilson 95% intervals: Pagel’s test of habitat against A or the unconnected control, and PGLS of log genome size on habitat. The dashed line marks 5%. Pagel’s test primarily detects connection 2 in this regime; PGLS detects connection 1. There were 96–102 estimable A fits and 116 control fits per treatment. PGLS had 141, 148, 150 and 150 estimable fits for both connections, connection 1, connection 2 and neither, respectively. Skipped fits are excluded, rather than counted as negative tests. Supplementary Table S1 reports the counts. Alt text: Three panels show a simulated tree with habitat, gene-family presence and genome size; the two feedback connections; and rejection rates for Pagel tests and a phylogenetic genome-size regression. In this parameter regime, Pagel’s test mainly detects gene-dependent habitat switching, whereas genome size reveals habitat-dependent gene loss.

We ran 150 replicates under four treatments with matched seeds (both connections, connection 1 only, connection 2 only, or neither). Each replicate used its own Yule tree (birth rate 1, 150 extant tips), simulated first and held fixed across the four treatments. Genomes started with 40 families plus A and evolved by loss (0.25 per copy), duplication (0.05 per copy) and origination (8 new families per lineage), while habitat switched to parasitic at 0.08 and back at 0.10 (all rates per unit time). An unconnected control family (loss 0.2, transfer 0.25) was simulated separately on the same tree.

We used Pagel’s test (Pagel 1994; fitPagel in phytools, Revell 2012) to compare independent and dependent evolution of habitat and family A. A phylogenetic generalized least-squares regression (PGLS) tested whether log genome size differed between habitats after accounting for shared ancestry. With neither connection present, the observed rejection rates were 5/101 (5.0%; Wilson 95% CI 2.1–11.1%) for Pagel’s test and 11/150 (7.3%; CI 4.1–12.7%) for PGLS. Pagel’s test on the unconnected control rejected in 4.3–7.8% of estimable replicates across treatments. These are observed null rejection rates under this design, rather than a general calibration result.

The tests responded to different connections (Fig. 7C). Pagel’s test detected an association in 89/102 estimable replicates (87.3%) with connection 2 alone and 87/96 (90.6%) with both, but in 19/96 (19.8%) with connection 1 alone. PGLS rejected in 143/148 (96.6%) with connection 1 alone, 115/141 (81.6%) with both, and 7/150 (4.7%) with connection 2 alone. Invariant binary characters were excluded from Pagel fits, and replicates with zero-sized genomes were excluded from the log-size regression. Supplementary Table S1 gives all denominators and confidence intervals.

The lower detection of connection 1 by Pagel’s test is consistent with its dependence on lineages being parasitic while still carrying A. Loss was faster than the baseline switch to parasitic, A could not be regained, and connection 2 had the larger multiplier. Genome size can retain a signal of connection 1 after A is lost because the connection affects every family. Thus a nonsignificant test of one family does not imply that habitat leaves genome evolution unaffected.

Under the original parameter regime, combining the two test outcomes classified the four treatments correctly in 78.9–88.1% of replicates in which both tests were estimable. The rule uses significant PGLS to indicate connection 1 and significant Pagel’s test to indicate connection 2. It distinguishes these generating treatments; it does not identify causal direction in general.

The asymmetry was reduced in two sensitivity regimes with baseline loss and switching rates of 0.1 and equal connection multipliers. Pagel’s test rejected in 31.1% and 35.4% of estimable replicates with connection 1 or 2 alone, respectively, at five-fold effects; at twelve-fold effects, these rates were 69.3% and 75.4% (Supplementary Fig. S1; Supplementary Table S1). Background duplication and origination also differed from the original regime, so these comparisons assess dependence on the generating regime rather than isolating a single parameter. Across the three regimes, zero-inclusive regressions of log(1 + gene count) rejected in 82.7–96.7% of replicates with connection 1 present (Supplementary Material).

### Performance

We measured performance at the released version ZOMBI2 0.64.2 (Fig. 8). Species-tree simulation took a median of 5.90 s for one million extant tips across three replicate runs. Genome simulations at family, gene-order and nucleotide resolutions showed different costs because they retained different representations and used different starting genome sizes; their configurations and timing endpoints are specified in Supplementary Material and Supplementary Tables S2 and S3.

**Figure 8.**
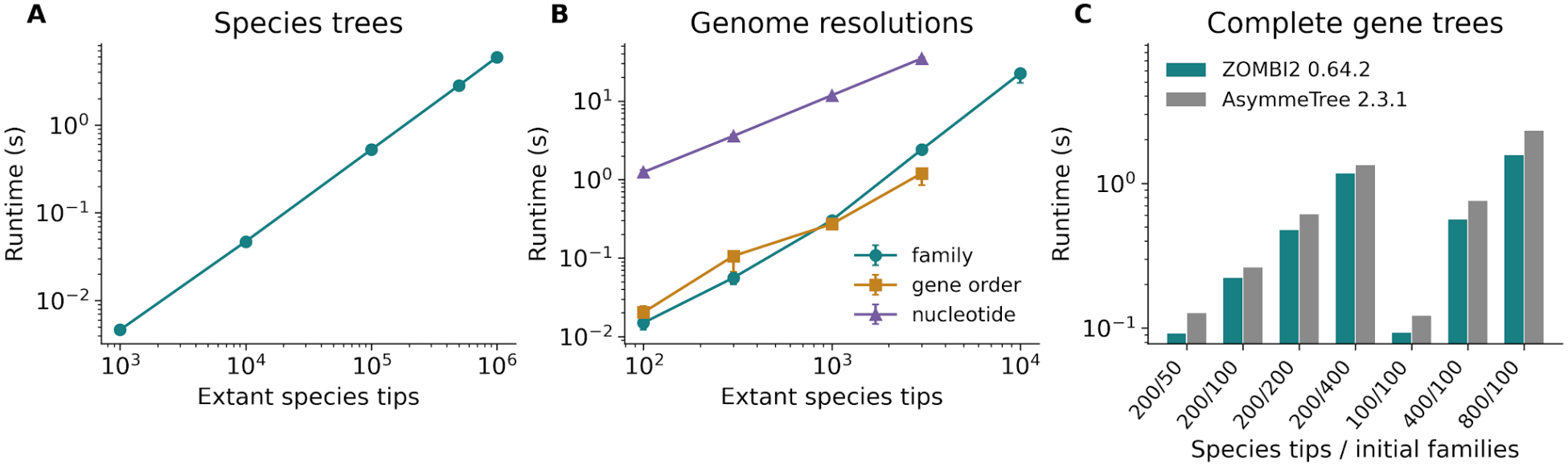
Performance of ZOMBI2 0.64.2. (A) Species-tree simulation, with three replicate runs per size. (B) Genome simulation at three resolutions: gene-family copy numbers, gene order and nucleotide coordinates. Points show medians and bars show ranges across three independent runs. Family and gene-order genomes start with 20 families, whereas nucleotide genomes start with 4,000 genes in 4.41 Mb of synthetic DNA; the curves describe these configurations. (C) Duplication, transfer and loss along shared species trees, comparing ZOMBI2 with AsymmeTree *2.3.1; bars show medians of seven paired runs. Panel C includes complete gene-tree materialization in both timers. Panels A and B stop when simulation returns. Tree setup and file writing are excluded throughout. Protocols, raw timings and computing environments are provided in Supplementary Material and Supplementary Data S1*. Alt text: Three panels show runtime as species-tree size increases, runtime for three genome representations, and median complete-gene-tree runtimes for ZOMBI2 and AsymmeTree across seven workloads. Nucleotide runs take longest at shared tree sizes; family and gene-order runtimes intersect as tree size increases. ZOMBI2 has shorter median runtimes than AsymmeTree for the shared task.

We compared ZOMBI2 with AsymmeTree 2.3.1 (Schaller et al. 2022) for duplication, transfer and loss along identical dated species trees. Both timers included materialization of all complete gene trees and excluded species-tree generation, output traversal and file writing. Seven paired replicates per workload alternated execution order. Median complete-gene-tree leaf counts differed by at most 1.63%, providing a workload check rather than proof that the output distributions were identical.

Across the seven workloads, the ratio of AsymmeTree’s median runtime to ZOMBI2’s ranged from 1.14 to 1.47. ZOMBI2 used more memory: with 200 initial families, median peak resident memory was 307 versus 197 MiB at 400 species tips and 540 versus 332 MiB at 800 tips, measured in three fresh processes per tool and size. These measurements describe the shared task in the recorded computing environment; they do not compare capabilities unique to either tool.

## Discussion

### What ZOMBI2 is for

ZOMBI2 produces benchmarks with known answers: gene trees annotated with every duplication, transfer and loss; alignments paired with the true gene trees and every ancestral sequence; and trait histories recording the value at every node. The main advance of ZOMBI2 is a common framework for modelling one-way dependencies and feedback among species diversification, genome evolution, sequence evolution and traits. These dependencies better reflect biological systems, in which evolutionary levels are not independent, and they test methods beyond the simplified conditions used in many benchmarks. The design includes matched controls: the dependency can be disabled in a repeated run, and independent characters can be evolved on the same trees.

## Relation to other simulators

Table 1 compares ZOMBI2 with widely used simulators. ALF (Dalquen et al. 2012) evolves proteins or codons with indels from a real coding-sequence set. AsymmeTree (Schaller et al. 2022) combines an episodic birth–death process with gene-family histories and sequence evolution. SimPhy (Mallo et al. 2016) models rate heterogeneity across species, loci and genes, whereas SaGePhy (Kundu and Bansal 2019) extends below the gene to protein domains, a level that ZOMBI2 does not currently represent. Aevol (Luiselli et al. 2025) follows a Wright–Fisher population whose genomes are decoded into phenotypes, allowing selection to reshape genome architecture and rearrangements to break or fuse genes. ZOMBI2 omits population genetics while recording the species tree, gene trees and the events linking them.

### Limitations

ZOMBI2 is a phylogenetic simulator and has no population-genetic layer. Questions about selection coefficients or allele frequencies are better addressed with forward, individual-based simulators such as SLiM (Haller et al. 2026). Simulation of incomplete lineage sorting is currently not supported, but on the near-term roadmap. The current version supports GY94 codon evolution and allows insertions and deletions within genes. Codon models cannot yet be combined with indels. Protein-domain evolution and gene fusion and fission are not explicitly modelled. At the species level, a driver is accepted only in a joint run, and a driver that changes between events is read at a specified time step rather than continuously.

## Materials and Methods

### Simulation

Discrete events are simulated with the Gillespie algorithm (Gillespie 1976, 1977). The waiting time depends on the sum of all event rates, and the next event is sampled in proportion to its rate. With lineage-specific rates, it chooses the next lineage in proportion to its effective rate. Continuous quantities are handled separately: a diffusing trait follows its exact transition law between read points, whereas a continuously changing driver is read at fixed time steps. Within each time step, event rates are calculated using the driver’s value at the start. At the end of the step, the driver is updated according to its evolution model, and the rates are recalculated for the next step. Approximate simulations should be checked across independent replicates at successively smaller time steps.

### The rate grammar

An effective rate is the product of a base rate and one or more dimensionless modifiers. The scope specifies whether the base rate is counted per lineage, per gene copy or per site. Modifiers are dimensionless and can depend on context, including elapsed time, standing diversity, a parent value or an independent draw. A rate can also be multiplied by a factor determined by a driver from another simulation level. Serializable expressions use the same notation in Python, on the command line and in TOML parameter files; Python callbacks are available only through the Python API.

### Analyses of the examples

For the transfer analysis, we reconciled the true gene tree of each family present in at least four species against the extant species tree with ALEml_undated (ALE 0.4). Each ancestral branch was assigned the habitat with the largest summed ALE transfer frequency among its terminal-branch partners, whose labels were the observed habitats of present-day tips. Donor and recipient connections were treated alike. Assignments were scored against the habitat occupying the largest fraction of each ancestral branch’s simulated duration. For the BiSSE analysis, each fit compared the six-parameter model with the state-independent constraints λ₁ = λ₀ and μ₁ = μ₀ using diversitree; significance was assessed by a likelihood-ratio test with two degrees of freedom at α = 0.05. Fifteen fits in which the full-model likelihood was lower than the null-model likelihood were refitted from multiple starting points, including the null-model parameter estimates. For control rejection rates pooled across speciation-rate multipliers, bootstrap confidence intervals accounted for the reuse of simulation seeds across treatments by resampling those runs together. Supplementary Material describes both procedures. For the Pagel analysis, each fit compared the dependent eight-parameter model with the independent four-parameter model using fitPagel in phytools, with a likelihood-ratio test at α = 0.05. For the genome-size analysis, each fit regressed the logarithm of the number of genes at each tip on habitat by generalized least squares with a Brownian-motion correlation structure (gls in nlme, corBrownian in ape), and tested the habitat coefficient at α = 0.05. Supplementary Material also reports a zero-inclusive sensitivity check using log(1 + gene count).

Validation.

We checked the simulator against mathematical expectations, including the size distribution of a Yule tree, birth–death extinction probability, per-copy event counts, substitution-model divergences, Brownian and Ornstein–Uhlenbeck moments, discrete-trait transition probabilities, and the realised multiplier of driven rates. Table 3 gives selected quantities and their expectations. Numerical comparisons are in Supplementary Table S5. All 33 mathematical validation tests passed with ZOMBI2 0.64.2. The validation code, fixed seeds and tolerances are included in the versioned test suite. These checks assess particular model properties; passing them does not establish equivalence to every published model or guarantee detection of an arbitrarily small implementation error.

**Table 3.** Selected mathematical expectations used to validate the simulator. The versioned tests compare simulated quantities with these expectations using fixed seeds and explicitly defined tolerances. The rate λ denotes birth, μ death, q a symmetric discrete-trait transition rate, σ² a Brownian variance rate and d substitution distance; T denotes elapsed time.

| Level | Quantity checked | Theoretical expectation |
|---|---|---|
| Species | Yule population size | E[N(T)] = exp(λT) |
| Species | Unconditioned birth–death size | E[N(T)] = exp((λ − μ)T) |
| Genomes | Post-initialization origination count | E[count \| tree] = rate × lineage time |
| Genomes | Duplication, transfer and loss counts | E[count] = rate × E[gene-copy time] |
| Sequences | JC69 ancestor–descendant differences | 3[1 − exp(−4d/3)]/4 |
| Sequences | Stationary composition and reversibility | Stationary frequencies π; balanced i→j and j→i flux |
| Traits | Brownian increment | Mean 0; variance σ<sup>2</sup>Δt |
| Traits | Ornstein–Uhlenbeck increment | Exact transition mean and variance |
| Traits | Symmetric binary-trait change | [1 − exp(−2qΔt)]/2 |
| Drivers | Driven event rate | Base rate × declared multiplier |

### Reproducibility

Repeating a run with the same seed, software version, parameters and computing environment reproduces its output. Each run records its version and arguments in a manifest. The versioned test suite covers simulation behaviour and mathematical expectations, alongside static type checking and linting. Supplementary Material describes the benchmark and comparative-analysis protocols, with timing summaries in Supplementary Tables S2 and S3 and feedback-test summaries in Supplementary Table S1. Supplementary Data S1 contains the additional scripts, environments and per-replicate results used for this revision.

## Data availability

ZOMBI2 is released under the MIT licence and requires Python 3.10 or newer, NumPy and tqdm, plus tomli on Python 3.10. Source code is available at https://github.com/AADavin/ZOMBI2; documentation and executable examples are at https://aadavin.github.io/ZOMBI2/. The software description refers to version 0.64.2 (Davín 2026b), commit 047ce05fd963, archived at https://doi.org/10.5281/zenodo.24569028. The performance measurements, all 33 mathematical validation tests and 27 executable model examples were repeated with version 0.64.2 on 27 November 2026. Earlier 0.54.0 results remain in Supplementary Data S1 with their original version labels. The original BiSSE study used version 0.42.2; the transfer and genome–habitat studies used version 0.43.2. Their scripts and archived results are in analyses/bisse, analyses/transfers and analyses/pagel in the public repository. Supplementary Data S1 provides the archived transfer calls and truth tables, together with the additional benchmark, PGLS and sensitivity-analysis scripts, fit records and environment information. No new empirical data were generated. Figures use Phylustrator (Davín 2026a), archived at https://doi.org/10.5281/zenodo.22071925.

## Acknowledgements

We thank the ETH IT services and HPC facilities for granting access to the Euler cluster.

Claude (Anthropic; Opus 5.5 and Fable 5.1) and ChatGPT/Codex (OpenAI; Sol 6.1) were used extensively for software development, analyses, documentation and manuscript preparation. AAD directed the work, developed the software, monitored decisions throughout, reviewed the AI-assisted code, tests and text, and wrote the manuscript. AH tested the software and contributed to the genome–habitat feedback case study. KS contributed numerous software tests. SS secured funding and critically revised manuscript drafts. All authors reviewed the manuscript, provided critical feedback and take responsibility for the final software, analyses and manuscript.

## Funding

This work was supported by core funding from ETH Zurich and by the Swiss National Science Foundation through NCCR Microbiomes, Phase II (grant 51NF40_225148 to S.S.).

## Competing interests

The authors declare no competing interests.

## Notes

https://aadavin.github.io/ZOMBI2/

### Competing Interest Statement

The authors have declared no competing interest.

## References

Beaulieu, Jeremy M., Dwueng-Chwuan Jhwueng, Carl Boettiger, and Brian C. O’Meara. 2012. “Modeling Stabilizing Selection: Expanding the Ornstein–Uhlenbeck Model of Adaptive Evolution.” Evolution 66 (8): 2369–83. 10.1111/j.1558-5646.2012.01619.x.

Butler, Marguerite A., and Aaron A. King. 2004. “Phylogenetic Comparative Analysis: A Modeling Approach for Adaptive Evolution.” The American Naturalist 164 (6): 683–95. 10.1086/426002.

Clavel, Julien, Gilles Escarguel, and Gildas Merceron. 2015. “mvMORPH: an R package for fitting multivariate evolutionary models to morphometric data.” Methods in Ecology and Evolution 6 (11): 1311–19. 10.1111/2041-210X.12420.

Coleman, Gareth A., Adrián A. Davín, Tara A. Mahendrarajah, et al. 2021. “A rooted phylogeny resolves early bacterial evolution.” Science 372 (6542): eabe0511. 10.1126/science.abe0511.

Dalquen, Daniel A., Maria Anisimova, Gaston H. Gonnet, and Christophe Dessimoz. 2012. “ALF–a Simulation Framework for Genome Evolution.” Molecular Biology and Evolution 29 (4): 1115–23. 10.1093/molbev/msr268.

Davín, Adrián A. 2026a. Phylustrator. 10.5281/zenodo.22071925.

Davín, Adrián A. 2026b. ZOMBI2 (version 0.64.2). Zenodo. 10.5281/zenodo.24569028.

Davín, Adrián A., Théo Tricou, Eric Tannier, Damien M. de Vienne, and Gergely J. Szöllősi. 2020. “Zombi: a phylogenetic simulator of trees, genomes and sequences that accounts for dead linages.” Bioinformatics 36 (4): 1286–88. 10.1093/bioinformatics/btz710.

Davín, Adrián A., Ben J. Woodcroft, Rochelle M. Soo, et al. 2025. “A geological timescale for bacterial evolution and oxygen adaptation.” Science 388 (6742): eadp1853. 10.1126/science.adp1853.

Dayhoff, Margaret O., Robert M. Schwartz, and Bruce C. Orcutt. 1978. “A model of evolutionary change in proteins.” Atlas of Protein Sequence and Structure 5 (Suppl. 3): 345–52.

Drummond, Alexei J., Simon Y. W. Ho, Matthew J. Phillips, and Andrew Rambaut. 2006. “Relaxed Phylogenetics and Dating with Confidence.” PLoS Biology 4 (5): e88. 10.1371/journal.pbio.0040088.

Etienne, Rampal S., Bart Haegeman, Tanja Stadler, et al. 2012. “Diversity-dependence brings molecular phylogenies closer to agreement with the fossil record.” Proceedings of the Royal Society B: Biological Sciences 279 (1732): 1300–1309. 10.1098/rspb.2011.1439.

Felsenstein, Joseph. 1985. “Phylogenies and the Comparative Method.” The American Naturalist 125 (1): 1–15. 10.1086/284325.

Felsenstein, Joseph. 2012. “A Comparative Method for Both Discrete and Continuous Characters Using the Threshold Model.” The American Naturalist 179 (2): 145–56. 10.1086/663681.

FitzJohn, Richard G. 2012. “Diversitree: comparative phylogenetic analyses of diversification in R.” Methods in Ecology and Evolution 3 (6): 1084–92. 10.1111/j.2041-210X.2012.00234.x.

Gillespie, Daniel T. 1976. “A general method for numerically simulating the stochastic time evolution of coupled chemical reactions.” Journal of Computational Physics 22 (4): 403–34. 10.1016/0021-9991(76)90041-3.

Gillespie, Daniel T. 1977. “Exact stochastic simulation of coupled chemical reactions.” The Journal of Physical Chemistry 81 (25): 2340–61. 10.1021/j100540a008.

Goldberg, Emma E., and Boris Igić. 2012. “Tempo and mode in plant breeding system evolution.” Evolution 66 (12): 3701–9. 10.1111/j.1558-5646.2012.01730.x.

Goldman, Nick, and Ziheng Yang. 1994. “A codon-based model of nucleotide substitution for protein-coding DNA sequences.” Molecular Biology and Evolution 11 (5): 725–36. 10.1093/oxfordjournals.molbev.a040153.

Gu, Xun, Yun-Xin Fu, and Wen-Hsiung Li. 1995. “Maximum likelihood estimation of the heterogeneity of substitution rate among nucleotide sites.” Molecular Biology and Evolution 12 (4): 546–57. 10.1093/oxfordjournals.molbev.a040235.

Haller, Benjamin C., Peter L. Ralph, and Philipp W. Messer. 2026. “SLiM 5: Unifying Genomic Data and Simulation in Population Genetics.” Molecular Biology and Evolution 43 (1): msaf313. 10.1093/molbev/msaf313.

Hansen, Thomas F. 1997. “Stabilizing Selection and the Comparative Analysis of Adaptation.” Evolution 51 (5): 1341–51. 10.1111/j.1558-5646.1997.tb01457.x.

Harmon, Luke J., Jonathan B. Losos, T. Jonathan Davies, et al. 2010. “Early Bursts of Body Size and Shape Evolution Are Rare in Comparative Data.” Evolution 64 (8): 2385–96. 10.1111/j.1558-5646.2010.01025.x.

Hasegawa, Masami, Hirohisa Kishino, and Taka-aki Yano. 1985. “Dating of the human-ape splitting by a molecular clock of mitochondrial DNA.” Journal of Molecular Evolution 22 (2): 160–74. 10.1007/BF02101694.

Heath, Tracy A., John P. Huelsenbeck, and Tanja Stadler. 2014. “The fossilized birth–death process for coherent calibration of divergence-time estimates.” Proceedings of the National Academy of Sciences 111 (29): E2957–66. 10.1073/pnas.1319091111.

Jones, David T., William R. Taylor, and Janet M. Thornton. 1992. “The rapid generation of mutation data matrices from protein sequences.” Computer Applications in the Biosciences (CABIOS) 8 (3): 275–82. 10.1093/bioinformatics/8.3.275.

Jukes, Thomas H., and Charles R. Cantor. 1969. “Evolution of protein molecules.” In Mammalian Protein Metabolism. Academic Press. 10.1016/B978-1-4832-3211-9.50009-7.

Kimura, Motoo. 1980. “A simple method for estimating evolutionary rates of base substitutions through comparative studies of nucleotide sequences.” Journal of Molecular Evolution 16 (2): 111–20. 10.1007/BF01731581.

Kundu, Soumya, and Mukul S. Bansal. 2019. “SaGePhy: An Improved Phylogenetic Simulation Framework for Gene and Subgene Evolution.” Bioinformatics 35 (18): 3496–98. 10.1093/bioinformatics/btz081.

Le, Si Quang, and Olivier Gascuel. 2008. “An improved general amino acid replacement matrix.” Molecular Biology and Evolution 25 (7): 1307–20. 10.1093/molbev/msn067.

Lewis, Paul O. 2001. “A Likelihood Approach to Estimating Phylogeny from Discrete Morphological Character Data.” Systematic Biology 50 (6): 913–25. 10.1080/106351501753462876.

Luiselli, Juliette, David P. Parsons, Romain Gallé, Paul Banse, Jonathan Rouzaud-Cornabas, and Guillaume Beslon. 2025. “Aevol-9: A Simulation Platform to Decipher the Evolution of Genome Architecture.” bioRxiv [preprint]. 10.1101/2025.04.10.648095.

Maddison, Wayne P., and Richard G. FitzJohn. 2015. “The Unsolved Challenge to Phylogenetic Correlation Tests for Categorical Characters.” Systematic Biology 64 (1): 127–36. 10.1093/sysbio/syu070.

Maddison, Wayne P., Peter E. Midford, and Sarah P. Otto. 2007. “Estimating a Binary Character’s Effect on Speciation and Extinction.” Systematic Biology 56 (5): 701–10. 10.1080/10635150701607033.

Maliet, Odile, Florian Hartig, and Hélène Morlon. 2019. “A model with many small shifts for estimating species-specific diversification rates.” Nature Ecology & Evolution 3 (7): 1086–92. 10.1038/s41559-019-0908-0.

Mallo, Diego, Leonardo de Oliveira Martins, and David Posada. 2016. “SimPhy: Phylogenomic Simulation of Gene, Locus, and Species Trees.” Systematic Biology 65 (2): 334–44. 10.1093/sysbio/syv082.

Pagel, Mark. 1994. “Detecting correlated evolution on phylogenies: a general method for the comparative analysis of discrete characters.” Proceedings of the Royal Society of London. Series B: Biological Sciences 255 (1342): 37–45. 10.1098/rspb.1994.0006.

Rabosky, Daniel L., and Irby J. Lovette. 2008. “Density-dependent diversification in North American wood warblers.” Proceedings of the Royal Society B: Biological Sciences 275 (1649): 2363–71. 10.1098/rspb.2008.0630.

Revell, Liam J. 2012. “phytools: an R package for phylogenetic comparative biology (and other things).” Methods in Ecology and Evolution 3 (2): 217–23. 10.1111/j.2041-210X.2011.00169.x.

Rinke, Christian, Maria Chuvochina, Aaron J. Mussig, et al. 2021. “A Standardized Archaeal Taxonomy for the Genome Taxonomy Database.” Nature Microbiology 6: 946–59. 10.1038/s41564-021-00918-8.

Schaller, David, Marc Hellmuth, and Peter F. Stadler. 2022. “AsymmeTree: A Flexible Python Package for the Simulation of Complex Gene Family Histories.” Software 1 (3): 276–98. 10.3390/software1030013.

Secaira-Morocho, Henry, Xingyu Jiang, and Qiyun Zhu. 2025. “Augmenting Microbial Phylogenomic Signal with Tailored Marker Gene Sets.” Nature Communications 16 (1): 9943. 10.1038/s41467-025-64881-2.

Spielman, Stephanie J., and Claus O. Wilke. 2015. “Pyvolve: A Flexible Python Module for Simulating Sequences Along Phylogenies.” PLoS ONE 10 (9): e0139047. 10.1371/journal.pone.0139047.

Stadler, Tanja. 2009. “On incomplete sampling under birth–death models and connections to the sampling-based coalescent.” Journal of Theoretical Biology 261 (1): 58–66. 10.1016/j.jtbi.2009.07.018.

Stadler, Tanja. 2011. “Mammalian phylogeny reveals recent diversification rate shifts.” Proceedings of the National Academy of Sciences 108 (15): 6187–92. 10.1073/pnas.1016876108.

Szöllősi, Gergely J., Adrián Arellano Davín, Eric Tannier, Vincent Daubin, and Bastien Boussau. 2015. “Genome-scale phylogenetic analysis finds extensive gene transfer among fungi.” Philosophical Transactions of the Royal Society B: Biological Sciences 370 (1678): 20140335. 10.1098/rstb.2014.0335.

Szöllősi, Gergely J., Wojciech Rosikiewicz, Bastien Boussau, Eric Tannier, and Vincent Daubin. 2013a. “Efficient Exploration of the Space of Reconciled Gene Trees.” Systematic Biology 62 (6): 901–12. 10.1093/sysbio/syt054.

Szöllősi, Gergely J., Eric Tannier, Nicolas Lartillot, and Vincent Daubin. 2013b. “Lateral Gene Transfer from the Dead.” Systematic Biology 62 (3): 386–97. 10.1093/sysbio/syt003.

Tavaré, Simon. 1986. “Some probabilistic and statistical problems in the analysis of DNA sequences.” In Lectures on Mathematics in the Life Sciences, vol. 17. American Mathematical Society.

Thorne, Jeffrey L., Hirohisa Kishino, and Ian S. Painter. 1998. “Estimating the rate of evolution of the rate of molecular evolution.” Molecular Biology and Evolution 15 (12): 1647–57. 10.1093/oxfordjournals.molbev.a025892.

Whelan, Simon, and Nick Goldman. 2001. “A general empirical model of protein evolution derived from multiple protein families using a maximum-likelihood approach.” Molecular Biology and Evolution 18 (5): 691–99. 10.1093/oxfordjournals.molbev.a003851.

Yang, Ziheng. 1994. “Maximum likelihood phylogenetic estimation from DNA sequences with variable rates over sites: approximate methods.” Journal of Molecular Evolution 39 (3): 306–14. 10.1007/BF00160154.

