## Supplementary material for "ZOMBI2: simulating dependent evolution across species, genomes, sequences and traits": caption.txt

Figure 1. The four simulation levels of ZOMBI2, illustrated on one simulated species history. (A) The complete species tree contains 30 extant and 16 extinct tips; dashed branches lead only to extinct descendants. Time is measured from the origin of the tree. (B) Ordered genomes of the 30 extant species, aligned to their species tree. Each arrow represents a gene and points in its strand direction. Colours identify 14 gene families, numbered by their ancestral order. (C) The true gene tree and 60-site DNA alignment for family 1, which is single-copy in all 30 extant species. Branch lengths represent expected substitutions per site, and cell colours identify nucleotides. (D) Two continuous traits simulated by correlated Brownian motion on the same species tree, with an increment correlation of 0.9. Branch colours interpolate between simulated ancestral and descendant values using a shared scale. Each scatterplot point represents one extant species and is coloured by its value of trait x.

Alt text: Four panels display a species tree with extinct branches dashed, ordered genomes with gene families distinguished by colour, one gene family's DNA alignment beside its gene tree, and two correlated continuous traits shown on trees and in a scatterplot. Legends explain all colours and symbols.
