## Supplementary material for "ZOMBI2: simulating dependent evolution across species, genomes, sequences and traits": README.md

# Figure 1 revision for review

The manuscript, its embedded figure, and all Google Docs comment threads are unchanged. This folder is a proposed replacement.

- `ZOMBI2-Figure-1-revised.pdf`: vector figure, 180 mm wide.
- `ZOMBI2-Figure-1-revised.svg`: editable vector source.
- `ZOMBI2-Figure-1-revised.png`: 3,200-pixel-wide preview (approximately 452 dpi at 180 mm).
- `caption.txt`: proposed caption and alt text.
- `data/`: the exact plotted inputs; `provenance.json` records their hashes and versions.
- `components/`: vector panels generated with Phylustrator and the scatterplot generated with Matplotlib.

The archived species, genomes and sequences are the inputs used by the previous figure, generated with ZOMBI2 0.22.0. The trait overlay was regenerated from the archived complete species tree with ZOMBI2 0.54.0, using the original model, seed and increment correlation. Consequently, the trait realization differs from the earlier raster figure. This is an illustration, not an additional benchmark or case-study result. Software versions are recorded accurately in the provenance file. Family labels in the figure are one-based ancestral positions; the archived family identifiers are zero-based.

To rebuild using the pinned 0.54.0 software checkout:

```bash
python reproducibility/figure1_revision.py --source-root /path/to/zombi2-v0.54.0
```

The script uses the packaged inputs once present and does not rerun the archived species, genome or sequence simulations. It requires NumPy, Matplotlib, Phylustrator 0.18.0 and `rsvg-convert`. The local renderer path is set in the script; adjust it on other systems.
