## Supplementary material for "ZOMBI2: simulating dependent evolution across species, genomes, sequences and traits": README.md

# Figure 1 sequence panel

This approved update replaces panel C of the November 14 figure. The other panels retain their archived data and artwork. The sequence simulation uses ZOMBI2 0.64.1 with the same gene-family history and 30 extant tips. Two basal paths have a threefold substitution-rate multiplier; the displayed branch lengths and alignment are outputs of that model. The alignment starts with 60 sites and has 72 columns after simulated insertions and deletions. Grey cells indicate gaps, without an extra legend entry.

`provenance.json` records the model, seed, baseline rate, affected species branches and branch-length checks. `data/source-run/` contains the complete species tree and genome event log needed to reconstruct the gene history. `simulation/` contains the new alignments and phylograms. `caption.txt` matches the updated main-document caption. The SVG, PNG and PDF files provide the figure and a close view of panel C.

Reproduce with `reproducibility/figure1_sequences_revision.py`; instructions and software requirements are in `reproducibility/README.md`. The archived components in `figure-review/figure1-2026-11-08/` are also required and are included in Supplementary Data S1. Submission assets are installed under `figures/fig1_levels.*`, with a 180 mm wide vector PDF.
