## Supplementary material for "ZOMBI2: simulating dependent evolution across species, genomes, sequences and traits": ZOMBI2-Figure-1-proposed.pdf

### A Species trees

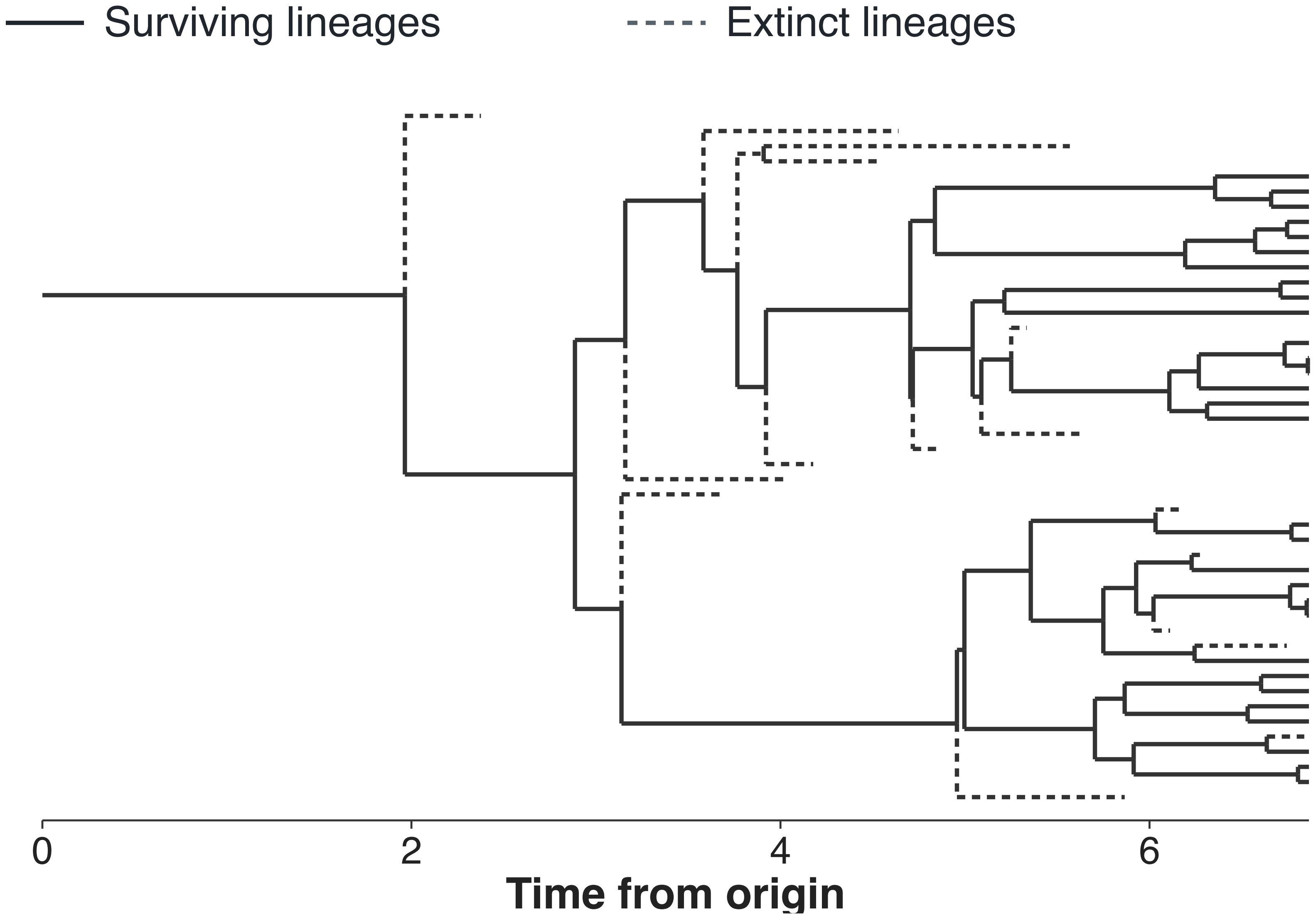



Complete history: 30 extant and 16 extinct tips

### B Genomes (gene order)

One row per extant genome; arrows show gene orientation

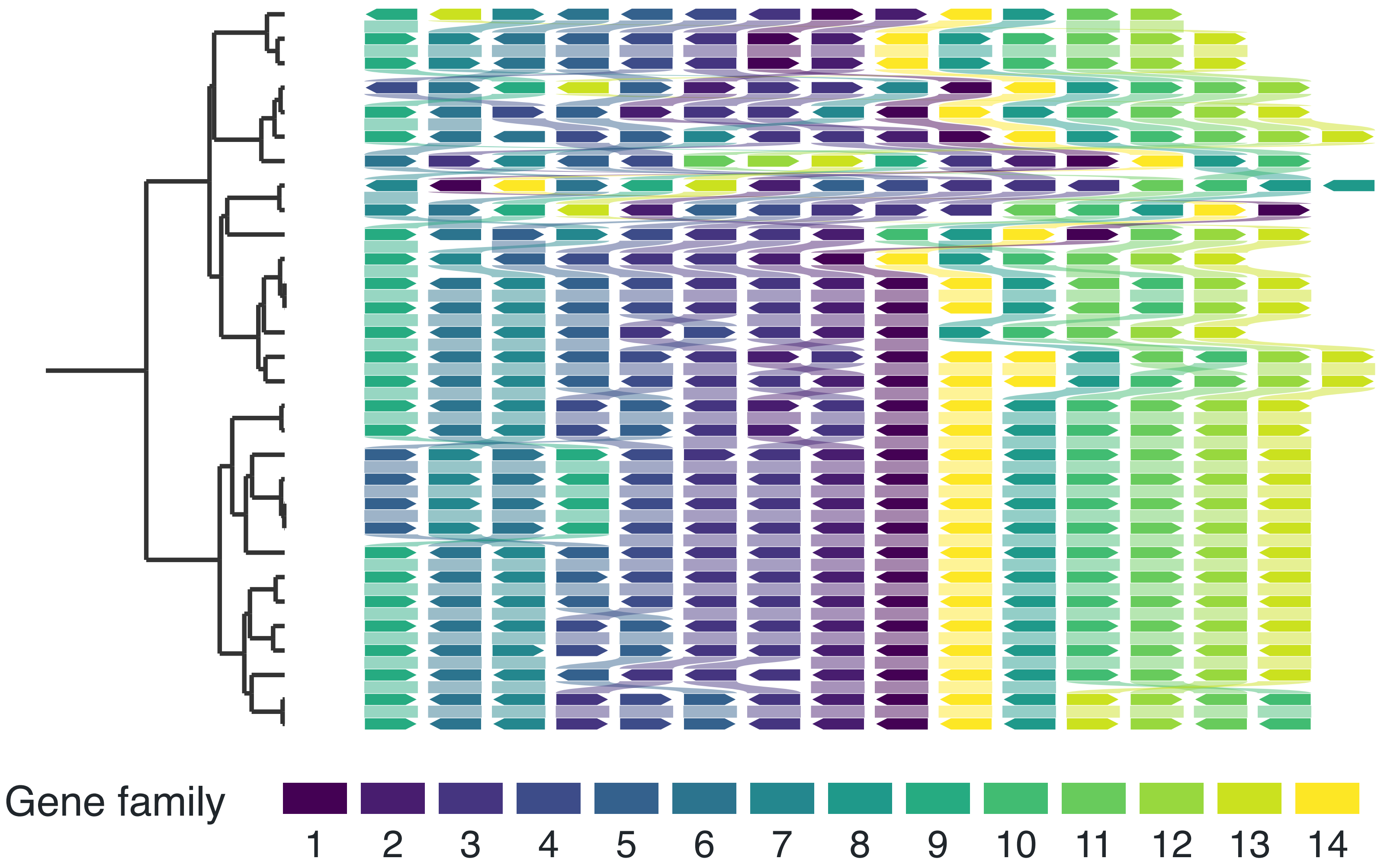



### C Sequences

Gene tree and 72-column DNA alignment for family 1

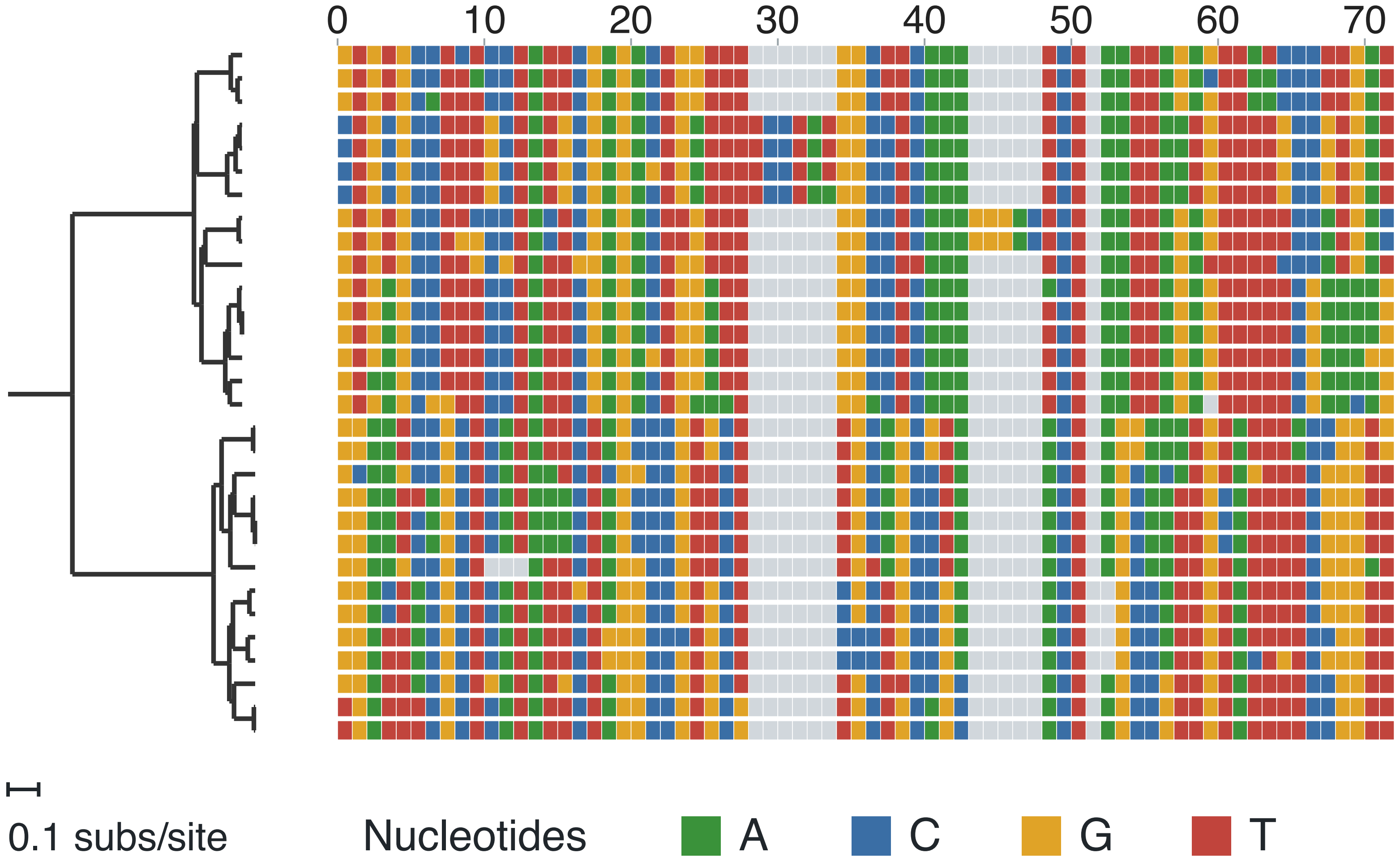



### D Traits

Two continuous traits on the extant species tree

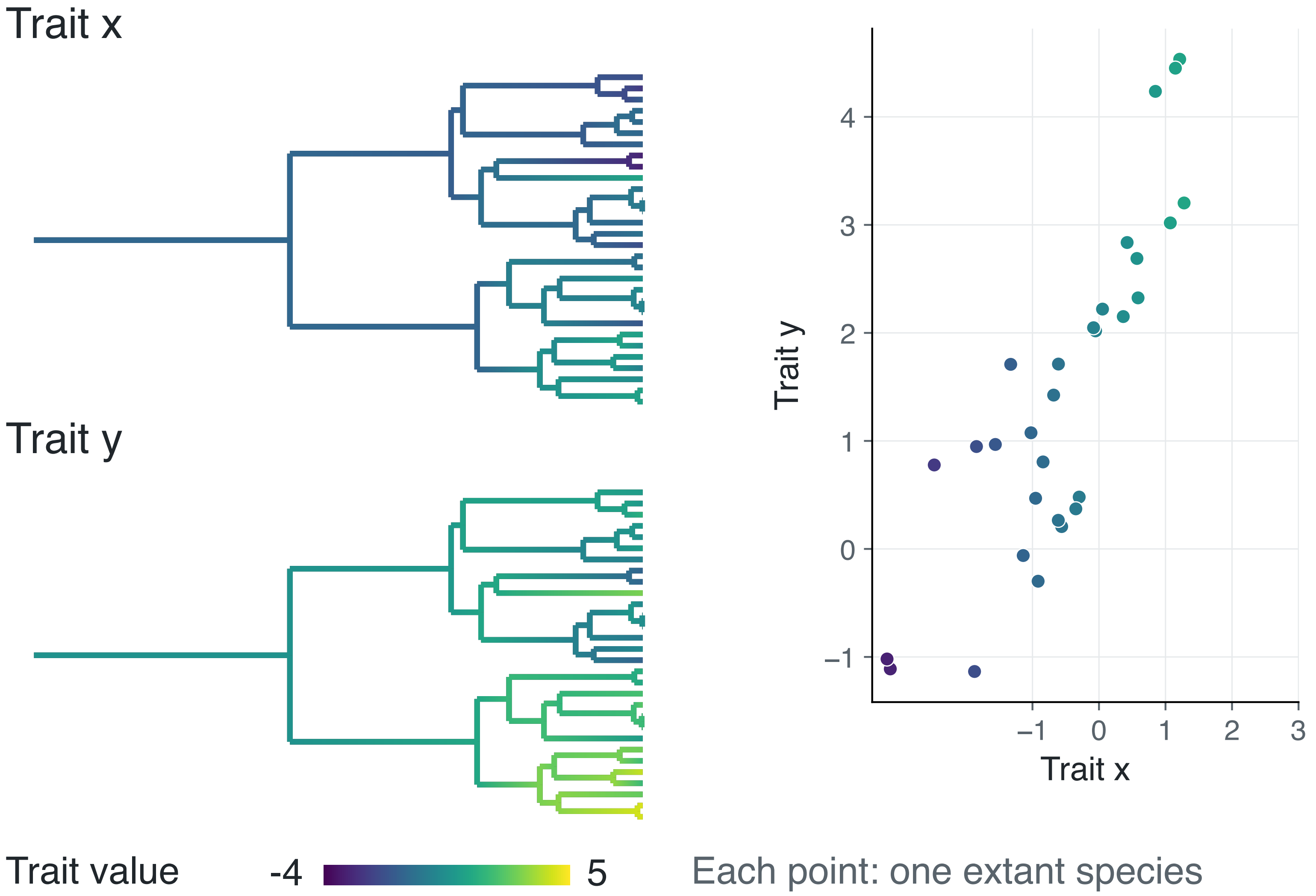
