## Supplementary material for "ZOMBI2: simulating dependent evolution across species, genomes, sequences and traits": README.md

# Reproducing the ZOMBI2 manuscript analyses

This package contains the archived inputs, scripts and results behind the manuscript. Its software description refers to ZOMBI2 0.64.2 (commit `047ce05fd96362439a9b9f633b13ce0cfd45f94e`, https://doi.org/10.5281/zenodo.24569028). The current performance and validation results were repeated with 0.64.2 on 27 November 2026. Earlier 0.54.0 records are preserved alongside them. The simulation versions used for each analysis remain explicit. Regenerating an archived analysis is separate from benchmarking a newer ZOMBI2 release.

The check below reconstructs results from saved records, runs mathematical validation, regenerates figures, regenerates selected simulation inputs and refits selected comparative models. It works in a separate copy and never edits the input package or manuscript.

## Prerequisites

Use CPython 3.12 (tested with 3.12.2) and, for R fitting, R 4.4.3. The exact Python dependencies for the main analyses, peer comparison and revised Figure 1 are in `reproducibility/environments/{main,peer,figure1}.txt`. The 38 R source packages, versions, download URLs and SHA-256 hashes are in `r-packages.json` in that directory.

Install these external tools before setup:

- **Cairo** for Phylustrator's PNG/PDF exports. The Python export dependencies are already included in the pinned files.
- **librsvg**, providing `rsvg-convert`.
- **TeX**, providing `pdflatex`, with the packages used by `supplementary/main.tex` (including lmodern, microtype, amsmath, booktabs, longtable, geometry, hyperref and setspace).
- For building the R packages: working C, C++ and Fortran compilers, GSL, FFTW, and the development libraries required by ape, deSolve and igraph (including libxml2; igraph can use an installed GLPK).

On macOS, Cairo, librsvg and common development libraries can be installed with Homebrew:

```sh
brew install cairo librsvg pkg-config gsl fftw libxml2 glpk
```

Install R 4.4.3, a compatible Fortran toolchain and a TeX distribution separately. Put `rsvg-convert` and `pdflatex` on `PATH`. With conda R, select that environment's `Rscript` explicitly. The setup script uses the system C/C++ compiler on macOS so an older conda linker does not have to read a newer macOS SDK.

On Linux, install the corresponding Cairo, librsvg, TeX and development packages using the distribution's package manager; R must still be the pinned version. The supplied procedure has been tested on macOS, not independently across operating systems. A Python virtual environment does not replace native libraries or compilers.

## Install and run

From the extracted package root, choose a new, empty work directory outside the package:

```sh
REPRO_WORK="$PWD/../zombi2-repro-work"
python3.12 reproducibility/setup_reproduction.py --work-dir "$REPRO_WORK" --rscript /absolute/path/to/Rscript
python3.12 reproducibility/check_reproduction.py --work-dir "$REPRO_WORK"
```

The setup command downloads immutable ZOMBI2 source snapshots, verifies their checksums, creates three isolated Python environments and builds the locked R packages into an empty library. It verifies that R does not fall back to contributed packages in a shared library. On macOS it checks common Homebrew/conda locations for native Cairo and records the configuration actually used.

For a Python-only check, add `--skip-r` to setup. R checks will then be explicitly marked **SKIPPED**. To resume an interrupted setup after resolving a missing system dependency, rerun setup with `--resume`. Choose a new work directory for an independent clean installation. The script does not install operating-system packages or alter an existing Python/R installation.

Every check creates a fresh `check-*/package/` copy inside the work directory. Optimisation checkpoints are excluded from that copy. `report.txt`, `report.json` and individual command logs are written beside it; `latest-check.json` points to the latest report. A failing check returns a nonzero exit code.

A report distinguishes reconstruction from archived outputs, actual regeneration, expected export-failure checks and skipped expensive stages. It does not label reused panels as newly generated. Full figure rebuilds use temporary output directories and stop if a requested PNG was not created; `--compose-only` on the feedback script explicitly means reuse of archived panels.

## Source snapshots

`reproducibility/environments/sources.json` records immutable source URLs and download checksums. The setup command fetches these exact commits rather than assuming a release tag identifies the required snapshot:

| Use | ZOMBI2 version | Source commit |
| --- | --- | --- |
| BiSSE generating code | 0.42.2 | `c70d8ddcfea12a6633d12de314ae22e414452885` |
| Transfer and feedback studies | 0.43.2 | `ae659ae4d2c07eb4f7cc99106bcaf49f07f3d6aa` |
| Historical validation/benchmarks and original illustrations | 0.54.0 | `9d37d4f000f273a51eff1081a875490267feadb0` |
| Revised Figure 1 sequence panel | 0.64.1 | `ff581fadcb6be357dfc36bda903ef164d443213a` |
| Current software description, performance, validation and model examples | 0.64.2 | `047ce05fd96362439a9b9f633b13ce0cfd45f94e` |

The historical `957c15fd119e05ae98774a17d4e5df27f3b84f3a` identifier is the annotated v0.43.2 **tag object**; it resolves to commit `ae659ae...`. The recorded BiSSE snapshot `c70d8dd...` differs from the public v0.42.2 tag target, so the commit above is used directly. Both checked historical simulation samples regenerate exactly from these snapshots.

The archived 0.54.0 release is cited at https://doi.org/10.5281/zenodo.23647082. Original Figure 1 species/genome data from 0.22.0 are supplied as inputs; regenerating them is not required by the revised sequence-panel recipe. Figure 1 traits use 0.54.0. The corresponding seeds, affected basal paths and sequence-model settings are preserved in its provenance files.

## Commands for individual results and figures

Use the same configured checker with `--only`. Run `--list` to list all check names. Each invocation works in a new copy.

```sh
python3.12 reproducibility/check_reproduction.py --work-dir "$REPRO_WORK" --only summaries tables
python3.12 reproducibility/check_reproduction.py --work-dir "$REPRO_WORK" --only validation illustration-counts gy94-example
python3.12 reproducibility/check_reproduction.py --work-dir "$REPRO_WORK" --only bisse-inputs feedback-inputs bisse-refits feedback-refits
python3.12 reproducibility/check_reproduction.py --work-dir "$REPRO_WORK" --only benchmark-smoke cache-guard
```

| Artifact | Check name | What actually runs |
| --- | --- | --- |
| Figure 1 | `figure1` | Regenerates the 0.64.1 sequences and figure; checks the saved sequence/phylogram files |
| Figure 2 | `figure2` | Rebuilds the dependency diagram from the packaged manual SVGs |
| Figures 3 and 4 | `driver-figures` | Calls the two pinned 0.54.0 gallery functions, generating both illustrations in a fresh directory |
| Figure 5 | `figure5` | Rebuilds transfer panels from archived inputs/calls; verifies the accepted title correction separately |
| Figure 6 | `figure6` | Rebuilds the historical BiSSE plot and verifies the accepted title correction |
| Figure 7 | `figure7` | Regenerates all three feedback panels and their composition; never falls back to cached PNGs |
| Figure 8 and Supplementary Figure S1 | `figure8` | Replots archived benchmark and sensitivity results; does not repeat timings or inference |
| Tables S1–S5 | `tables` | Regenerates all table sources and compares them with the supplied sources |
| Supplementary PDF | `supplement` | Compiles the supplied source in two passes |

For example, to regenerate all figures and the supplement:

```sh
python3.12 reproducibility/check_reproduction.py --work-dir "$REPRO_WORK" --only figure1 figure2 driver-figures figure5 figure6 figure7 figure8 tables supplement
```

Tables and figures are reconstructed in the check copy. Original inputs and fit records remain available for inspection. Fonts and rendering-library versions may affect pixels; the checker separately tests the underlying numerical records.

## Numerical checks and archived results

The validation check runs all 33 mathematical tests and the original 26 executable model examples at 0.64.2. The separate `gy94-example` check supplies the 27th executable example. The capture script regenerates all 350 recorded assertion diagnostics, including the 18 selected comparisons in Table S5, and compares values and source-code hashes. The selected 18 values are unchanged from the older 0.54.0 measurements; current and historical provenance are kept distinct. These tests check particular properties, not equivalence to every published model or the absence of all implementation errors.

The transfer check reads all 718 ALE `.uTs` files and their species-tree mapping. Precision/recall use distinct donor–recipient pairs within families (3,143 true pairs), whereas the 3,160 detectable events and weighted network totals describe different quantities. The scores can be recalculated without repeating ALE inference.

The original 1,600 BiSSE trees and 1,600 state tables are supplied under `reproducibility/historical/bisse/data/` and `data_size/`; `results/bisse/input-manifest.json` records their hashes. Historical fit tables remain unchanged. The accepted repaired table is `results/bisse/fits-repaired.tsv`; the 15 refits and per-start optimisation diagnostics are in `results/bisse/nested-refits/`. All 15 remain nonsignificant. `reproducibility/bisse/README.md` gives the fitting procedure and explains why unflagged fits have not been claimed to reach a global optimum.

For pooled control rejection, bootstrap resamples keep all multiplier-specific runs sharing a simulation seed together. The interval calculation and its seed are in `results/bisse/refit-comparison.json`. The 150-tip comparison pools only multipliers greater than one. Pooling across arms is not treated as independent binomial sampling.

The feedback package contains 1,800 datasets (150 seeds, four arms, three regimes), the archived Pagel/PGLS fits, invariance/zero-size exclusions, sensitivity fits and log(1 + genes) results. `summaries` reconstructs the reported rates from all these records. Selected fresh fitting is a separate check and is labelled as such. Original and newly generated environments remain distinguished in their session records.

The input regeneration checks compare 13 selected BiSSE datasets and 36 feedback datasets with their original tree/state files. The input files, seeds and source snapshots for every archived replicate remain supplied; this sample is not represented as a rerun of all replicates.

## Optional expensive reruns

The default check does **not** repeat full ALE inference, every original comparative-model fit, all simulation replicates or the complete performance grid. These are separate computations, not silently skipped successful checks. Historical generation, R fitting, scoring, aggregation and cluster scripts are preserved under `reproducibility/historical/` and `reproducibility/pagel/`. Work in a separate copy before using scripts that write results beside their inputs.

To repeat the accepted 0.64.2 timing study in a separate copy:

```sh
/path/to/main/python reproducibility/run_performance.py --source-root /path/to/pinned-0.64.2 --python /path/to/main/python --peer-python /path/to/peer/python
```

Run timing measurements serially while other analysis jobs are stopped. Hardware, operating system and system load affect measured times; exact repetition of runtime values is not expected. The two comparison tools must share the peer environment and timing endpoint. The 0.64.2 study preserved the original workload sizes, rates, seeds, repeat counts and timing endpoints. Its drivers are under `reproducibility/performance/v0.64.2/`; older drivers and raw 0.54.0 records remain available. The nucleotide workload retains 50-base event extents against 1,000-base genes and therefore rarely changes complete genes, as explained in Supplementary Section S3.1.

## Archive integrity and figure metadata

`MANIFEST-SHA256.txt` covers every other packaged file. The checker verifies it before executing a downloaded/extracted package. A source checkout without this manifest is identified as such in the report. The package builder does not include environments, optimisation caches or author review files.

The accepted Figure 6 title is “BiSSE rejection rates”. Its corrected footer reports 1,800 joint runs (including 200 duration-matched null simulations) and 2,947 estimable character fits out of 3,200 attempts. The title and fit-count corrections preserve all plotted pixels and the original simulation version; `figure-review/figure6-2026-11-26/verification.json` records the checks.

## Conditions for the 27 November 2026 timing run

The laptop was connected to AC power with low-power mode disabled. Startup indexing and compilation were allowed to settle before timing. Each serial component started after three CPU observations with at least 85% idle time and one-minute load at most 5. No validation or other analysis job from this study ran concurrently with timing. `results/performance/system-observations-v0.64.2.txt` records the observations, and `system-before-v0.64.2.txt` records power and thermal status. Dependency freezes accompany the raw results. Absolute times depend on the machine and session.
