## Supplementary material for "ZOMBI2: simulating dependent evolution across species, genomes, sequences and traits": README.md

# BiSSE reproducibility and optimisation review

Run commands from the extracted package root. No new ZOMBI2 simulations are required to refit the saved trees and states.

## Inputs and original results

The `reproducibility/historical/bisse/` directory contains:

- `data/trees/` and `data/states/`: 1,200 trees and state tables for six multipliers and 200 seeds each, at 150 tips.
- `data_size/trees/` and `data_size/states/`: 400 trees and state tables for two multipliers, two tree sizes and 100 seeds each.
- `fits.tsv`, `fits_n500.tsv` and `fits_n1000.tsv`: the original 3,200 attempted character fits, including invariant-character exclusions.
- `results.json` and `results_size.json`: generating settings, seeds, versions and prevalence summaries.
- `experiment.py`, `size_experiment.py`, `fit_bisse.R`, `fit_bisse_size.R` and aggregation/plotting scripts: historical analysis code.

The simulations used ZOMBI2 0.42.2, commit `c70d8ddcfea12a6633d12de314ae22e414452885`. The original inputs are now archived directly; their hashes are in `results/bisse/input-manifest.json`. Input labels, tip counts and driver/control counts were checked against the archived fit tables. The recovered original fit tables are byte-identical to those already in this package.

Historical fitting did not save optimiser convergence codes or a complete BiSSE R session. Do not interpret the new refit session information as a record of the original fitting environment. Re-evaluating all 15 flagged full-model parameter vectors in the refit environment reproduces the archived log likelihoods to within 1e-12.

## Reproduce the original fits

Use a separate working copy because the historical fitting and aggregation scripts write their output beside their input files. The original analysis uses diversitree and ape. An R setup compatible with the recorded refit versions below also permits direct likelihood checks.

```sh
BISSE_REPRO_DIR=$(mktemp -d /tmp/zombi2-bisse-reproduce.XXXXXX)
cp -R reproducibility/historical/bisse/. "$BISSE_REPRO_DIR/"
Rscript "$BISSE_REPRO_DIR/fit_bisse.R" 4
Rscript "$BISSE_REPRO_DIR/fit_bisse_size.R" n500 fits_n500.tsv 4
Rscript "$BISSE_REPRO_DIR/fit_bisse_size.R" n1000 fits_n1000.tsv 4
python "$BISSE_REPRO_DIR/aggregate.py"
python "$BISSE_REPRO_DIR/aggregate_size.py"
```

These commands intentionally reproduce the original single-start procedure, including its failure to flag negative full-minus-null likelihood differences. The repaired procedure below addresses the 15 identified violations. The original procedures must not be presented as the repaired analysis.

To regenerate the simulations instead, use the pinned ZOMBI2 source and dependencies recorded in `results.json` (Python 3.12.2 and NumPy 1.26.4), and run `experiment.py` and `size_experiment.py` in a separate copy. Do not run the scripts against a moving ZOMBI2 branch or overwrite the archived inputs.

## Refit the identified nested-model violations

The recorded refits used R 4.4.3, diversitree 0.10-1, ape 5.8-1, subplex 1.9 and deSolve 1.42. The complete new session is in `results/bisse/nested-refits/R-sessionInfo.txt`. Official source-package URLs and SHA-256 hashes for diversitree and subplex are in `results/bisse/runtime-provenance/source-manifest.json`. Install compatible builds in an isolated R library; a compiled package built against an incompatible R version may not load. For the recorded run, diversitree and subplex were rebuilt from those official source archives against R 4.4.3, without changing the shared R installation.

With those packages available to `Rscript`:

```sh
Rscript reproducibility/bisse/refit_nested.R "$PWD" 4
python reproducibility/bisse/summarize_refits.py
```

If using an isolated library, set `R_LIBS_USER` to its absolute path before running R. NumPy is required by the summary script. The R script identifies the 15 cases from the original `fits.tsv`; it does not use a hand-picked list. It uses the same likelihood, complete sampling, survival conditioning and observed-root treatment as the historical analysis. The null is fitted from two deterministic starting points and polished with a second optimiser. Full-model starts include the optimised null, the archived full estimates and the package starting point. The null is revisited after the best full fit. Subplex uses relative tolerance 1e-7 and a maximum of 20,000 evaluations; nlminb uses relative tolerance 1e-9, 2,000 iterations and 4,000 evaluations. All rates are constrained to be nonnegative. A fit is not accepted unless both selected candidates report convergence and the nested ordering holds within 1e-6 log-likelihood units. The new null and full likelihoods must not be materially worse than their archived counterparts.

The script saves per-case RDS checkpoints locally and skips completed cases on rerun. RDS files are not required in the distributed archive: the input files, per-start TSV records, selected `refits.tsv` and summary script suffice to inspect the calculations. To force fresh optimisation in a working copy, move that copy's existing `results/bisse/nested-refits/` aside first. The command with an optional third argument `1` runs only the first flagged case as a setup check; run without that limit to produce all 15 records required by the summary script.

All 15 repaired cases remain nonsignificant (p values 0.192–0.956). No rejection count or denominator changes, and the original plotted curves therefore remain numerically unchanged. The accepted repaired table is `results/bisse/fits-repaired.tsv`; `results/bisse/refit-comparison.json` compares its summaries with the historical results. The refitting procedure and pooled-control interval calculation were incorporated into the manuscript Methods and Supplementary Section S2.2 on 26 November 2026. Neither the refit nor summary script overwrites the historical tables, manuscript, supplementary text or figures. Nonflagged fits were not comprehensively refitted, so no claim is made that every archived optimisation reached the global maximum.

## Intervals for pooled control rejection

Wilson intervals remain appropriate for each individual multiplier/size cell because its replicate seeds are independent. When pooling arms that share seeds, `summarize_refits.py` instead resamples replicate IDs, keeping all arms for a seed together and retaining invariant-character exclusions. The statistic is total significant fits divided by total estimable fits in each resample. It uses 200,000 draws, seed 20261126 and a percentile 95% interval. At 150 tips the pooled main-text comparison uses only multipliers greater than one, as in the original 47/908 calculation. Figure 6C instead pools only f = 3 and f = 5 at every size; its 150-tip control point is 15/381 (3.9%), rather than the five-arm main-text value of 47/908 (5.2%).

The pooled control rates and seed-cluster intervals are 47/908 (5.2%; 3.7–6.8%) at 150 tips, 8/196 (4.1%; 1.5–7.1%) at 500 tips, and 16/196 (8.2%; 4.5–12.3%) at 1,000 tips. All three intervals include 5%. The 150-tip pool spans five multiplier arms; the larger-tree pools span two, so these are not identical mixtures across sizes. No formal test of a tree-size trend is supplied by these marginal intervals.
