## Supplementary material for "ZOMBI2: simulating dependent evolution across species, genomes, sequences and traits": refit_nested.R

```
#!/usr/bin/env Rscript
# Refit the archived BiSSE cases violating nested-model likelihood ordering.
# Original inputs and fit tables are never modified. All starts, convergence
# codes, warnings and coefficients are saved. Defaults preserve the original
# survival conditioning, observed-root treatment and complete sampling.
#
# Rscript reproducibility/bisse/refit_nested.R PACKAGE_ROOT [CORES] [LIMIT]
# R_LIBS_USER may point to an isolated, compatible diversitree installation.
suppressPackageStartupMessages({library(diversitree); library(ape); library(parallel)})
args <- commandArgs(trailingOnly=TRUE)
root <- normalizePath(args[[1]], mustWork=TRUE)
cores <- if (length(args) >= 2) as.integer(args[[2]]) else 4L
limit <- if (length(args) >= 3) as.integer(args[[3]]) else Inf
historical <- file.path(root, "reproducibility", "historical", "bisse")
out <- file.path(root, "results", "bisse", "nested-refits")
dir.create(out, recursive=TRUE, showWarnings=FALSE)
capture.output(sessionInfo(), file=file.path(out, "R-sessionInfo.txt"))
capture.output(dput(list(diversitree=as.character(packageVersion("diversitree")),
                        subplex=as.character(packageVersion("subplex")),
                        root="ROOT.OBS", condition.surv=TRUE, sampling.f=c(1,1),
                        lower=0, subplex=list(reltol=1e-7, maxit=20000),
                        nlminb=list(rel.tol=1e-9, iter.max=2000, eval.max=4000))),
               file=file.path(out, "settings.txt"))
old <- read.delim(file.path(historical, "fits.tsv"), stringsAsFactors=FALSE)
tasks <- old[old$status == "ok" & old$lnL_full < old$lnL_null - 1e-6, ]
if (is.finite(limit)) tasks <- head(tasks, limit)
stopifnot(nrow(tasks) > 0)
full_names <- c("lambda0", "lambda1", "mu0", "mu1", "q01", "q10")

run_case <- function(i) {
  r <- tasks[i, ]
  key <- paste(r$tag, r$character, sep="-")
  checkpoint <- file.path(out, paste0(key, ".rds"))
  if (file.exists(checkpoint)) return(readRDS(checkpoint)$summary)
  t0 <- proc.time()[[3]]
  cat("START", key, "\n")
  flush.console()
  tr <- read.tree(file.path(historical, "data", "trees", paste0(r$tag, ".nwk")))
  st <- read.delim(file.path(historical, "data", "states", paste0(r$tag, ".tsv")))
  stopifnot(!anyDuplicated(st$tip), setequal(st$tip, tr$tip.label))
  x <- setNames(as.integer(st[[r$character]]), st$tip)[tr$tip.label]
  stopifnot(!anyNA(x), sum(x) == r$n_present, length(x) == r$n_tips)
  lik <- make.bisse(tr, x, sampling.f=c(1,1))
  lik0 <- constrain(lik, lambda1 ~ lambda0, mu1 ~ mu0)
  p0 <- starting.point.bisse(tr)
  previous <- setNames(as.numeric(unlist(r[1, full_names], use.names=FALSE)), full_names)
  previous_evaluated <- lik(previous, root=ROOT.OBS, condition.surv=TRUE)
  if (abs(previous_evaluated-r$lnL_full) > 1e-5)
    stop("Archived full-model likelihood is not reproduced for ", key)
  logs <- list()
  fits <- list()
  fit_from <- function(f, start, model, label, method="subplex") {
    start <- start[argnames(f)]
    stopifnot(!anyNA(start), all(start >= 0))
    warning_text <- character()
    at <- proc.time()[[3]]
    control <- if (method == "subplex") list(reltol=1e-7, maxit=20000) else
      list(rel.tol=1e-9, iter.max=2000, eval.max=4000)
    ans <- tryCatch(withCallingHandlers(
      find.mle(f, start, method=method, lower=0, control=control,
               root=ROOT.OBS, condition.surv=TRUE, keep.func=FALSE),
      warning=function(w) {
        warning_text <<- c(warning_text, conditionMessage(w)); invokeRestart("muffleWarning")
      }), error=function(e) e)
    err <- inherits(ans, "error")
    valid <- !err && is.finite(ans$lnLik) && !is.null(ans$convergence) &&
      ans$convergence == 0 && all(is.finite(coef(ans))) && all(coef(ans) >= 0)
    row <- data.frame(tag=r$tag, character=r$character, model=model, start=label,
                      method=method, lnL=if (err) NA_real_ else ans$lnLik,
                      convergence=if (err) NA_integer_ else ans$convergence,
                      accepted_candidate=valid,
                      seconds=proc.time()[[3]]-at,
                      warnings=paste(unique(warning_text), collapse=" | "),
                      error=if (err) conditionMessage(ans) else "",
                      stringsAsFactors=FALSE)
    row$initial <- paste(names(start), format(start, digits=17), sep="=", collapse=";")
    row$final <- if (err) "" else paste(names(coef(ans)), format(coef(ans), digits=17),
                                         sep="=", collapse=";")
    logs[[length(logs)+1]] <<- row
    if (valid) fits[[paste(model, label, method, sep=":")]] <<- ans
    if (valid) ans else NULL
  }
  best <- function(model) {
    candidates <- fits[startsWith(names(fits), paste0(model, ":"))]
    if (!length(candidates)) stop("No converged ", model, " fit for ", key)
    candidates[[which.max(vapply(candidates, function(f) f$lnLik, numeric(1)))]]
  }
  # Two deterministic null starts and a second optimiser. Both full-model
  # searches include the embedded, optimised null as a guaranteed feasible point.
  pooled <- c(lambda0=mean(previous[c("lambda0", "lambda1")]),
              mu0=mean(previous[c("mu0", "mu1")]),
              q01=previous[["q01"]], q10=previous[["q10"]])
  fit_from(lik0, p0, "null", "default")
  fit_from(lik0, pooled, "null", "collapsed_archived")
  fit_from(lik0, coef(best("null")), "null", "polish", "nlminb")
  null <- best("null")
  embedded <- coef(null, full=TRUE)[full_names]
  stopifnot(abs(lik(embedded)-null$lnLik) < 1e-7)
  fit_from(lik, embedded, "full", "embedded_null")
  fit_from(lik, previous, "full", "archived")
  fit_from(lik, p0, "full", "default")
  full <- best("full")
  fit_from(lik, coef(full), "full", "polish", "nlminb")
  full <- best("full")
  # Revisit the null from the best full fit, then revisit the full if needed.
  collapsed <- c(lambda0=mean(coef(full)[c("lambda0", "lambda1")]),
                 mu0=mean(coef(full)[c("mu0", "mu1")]),
                 q01=coef(full)[["q01"]], q10=coef(full)[["q10"]])
  fit_from(lik0, collapsed, "null", "collapsed_best_full")
  null <- best("null")
  if (null$lnLik > full$lnLik + 1e-6) {
    fit_from(lik, coef(null, full=TRUE), "full", "updated_null")
    full <- best("full")
  }
  delta <- full$lnLik-null$lnLik
  valid <- delta >= -1e-6 && null$lnLik >= r$lnL_null-1e-5 &&
    full$lnLik >= r$lnL_full-1e-5
  summary <- data.frame(tag=r$tag, character=r$character, n_tips=r$n_tips,
                        n_present=r$n_present, lnL_full=full$lnLik, lnL_null=null$lnLik,
                        chisq=if (valid) max(0, 2*delta) else NA_real_,
                        p=if (valid) pchisq(max(0, 2*delta), 2, lower.tail=FALSE) else NA_real_,
                        status=if (valid) "ok" else "unresolved_optimisation",
                        archived_lnL_full=r$lnL_full, archived_lnL_null=r$lnL_null,
                        archived_p=r$p, archived_full_reevaluated=previous_evaluated,
                        full_convergence=full$convergence, null_convergence=null$convergence,
                        seconds=proc.time()[[3]]-t0, stringsAsFactors=FALSE)
  for (n in full_names) summary[[n]] <- coef(full)[[n]]
  for (n in names(coef(null))) summary[[paste0("null_", n)]] <- coef(null)[[n]]
  attempts <- do.call(rbind, logs)
  file <- file.path(out, paste0(key, "-attempts.tsv"))
  write.table(attempts, file, sep="\t", row.names=FALSE, quote=TRUE, na="NA")
  temp <- paste0(checkpoint, ".tmp")
  saveRDS(list(summary=summary, attempts=attempts, full=full, null=null), temp)
  stopifnot(file.rename(temp, checkpoint))
  cat("DONE", key, summary$status, "p =", summary$p, "seconds =", summary$seconds, "\n")
  flush.console()
  summary
}
rows <- mclapply(seq_len(nrow(tasks)), run_case, mc.cores=cores, mc.preschedule=FALSE)
failed <- vapply(rows, function(x) inherits(x, "try-error") || is.null(x), logical(1))
if (any(failed)) stop("Unfinished cases: ", paste(tasks$tag[failed], collapse=", "))
summary <- do.call(rbind, rows)
write.table(summary, file.path(out, "refits.tsv"), sep="\t", row.names=FALSE,
            quote=FALSE, na="NA")
cat("Completed", nrow(summary), "cases; unresolved", sum(summary$status != "ok"), "\n")
```
