## Supplementary material for "ZOMBI2: simulating dependent evolution across species, genomes, sequences and traits": summarize_refits.py

```
"""Compare accepted nested-likelihood repairs with the immutable historical fits.

Also report pooled control intervals by resampling replicate seeds, retaining all
factor arms and each arm's invariant-character exclusion within the same cluster.
This writes the repaired analysis tables; it preserves historical results and figures.
"""
from __future__ import annotations

import argparse
import csv
import hashlib
import json
import math
from pathlib import Path

import numpy as np


def read(path: Path) -> list[dict[str, str]]:
    with path.open() as handle:
        return list(csv.DictReader(handle, delimiter="\t"))


def wilson(k: int, n: int) -> list[float] | None:
    if not n:
        return None
    z = 1.959963984540054
    p = k / n
    den = 1 + z*z/n
    centre = (p + z*z/(2*n)) / den
    half = z*math.sqrt(p*(1-p)/n + z*z/(4*n*n)) / den
    return [max(0, centre-half), min(1, centre+half)]


def cell(rows: list[dict[str, str]]) -> dict:
    ok = [r for r in rows if r["status"] == "ok"]
    sig = [r for r in ok if float(r["p"]) < .05]
    return {
        "attempted": len(rows), "estimable": len(ok), "significant": len(sig),
        "rate": len(sig)/len(ok) if ok else None,
        "wilson95": wilson(len(sig), len(ok)),
        "significant_right_direction": sum(float(r["lambda1"]) > float(r["lambda0"])
                                           for r in sig),
    }


def factor(row: dict[str, str]) -> float:
    return float(next(p[1:] for p in row["tag"].split("_") if p.startswith("f")))


def cluster_interval(rows: list[dict[str, str]], draws: int = 200000) -> dict:
    clusters: dict[str, list[int]] = {}
    for row in rows:
        key = row["tag"].split("_")[-1]
        counts = clusters.setdefault(key, [0, 0])
        if row["status"] == "ok":
            counts[0] += int(float(row["p"]) < .05)
            counts[1] += 1
    values = np.asarray([clusters[k] for k in sorted(clusters)], dtype=int)
    rng = np.random.default_rng(20261126)
    ratios = []
    for start in range(0, draws, 10000):
        idx = rng.integers(0, len(values), size=(min(10000, draws-start), len(values)))
        sampled = values[idx].sum(axis=1)
        ratios.extend((sampled[:, 0] / sampled[:, 1]).tolist())
    counts = cell(rows)
    # Retain the old interval only as an explicitly labelled comparison; the
    # pooled estimate uses the bootstrap interval accounting for reused seeds.
    counts["independence_assuming_wilson95_reference_only"] = counts.pop("wilson95")
    return {
        **counts, "seed_clusters": len(values), "bootstrap_draws": draws,
        "bootstrap_seed": 20261126,
        "seed_cluster_percentile95": np.quantile(ratios, [.025, .975]).tolist(),
        "method": "Resample replicate IDs with replacement; retain all factor arms and "
                  "invariant-fit exclusions within each ID; ratio of total rejections to "
                  "total estimable fits. Percentile interval.",
    }


def main() -> None:
    parser = argparse.ArgumentParser(description=__doc__)
    parser.add_argument("--root", type=Path, default=Path(__file__).resolve().parents[2])
    args = parser.parse_args()
    historical = args.root / "reproducibility/historical/bisse"
    output = args.root / "results/bisse"
    original = read(historical / "fits.tsv")
    refits_path = output / "nested-refits/refits.tsv"
    refits = {(r["tag"], r["character"]): r for r in read(refits_path)}
    expected = {(r["tag"], r["character"]) for r in original
                if r["status"] == "ok" and float(r["lnL_full"]) < float(r["lnL_null"])-1e-6}
    if set(refits) != expected:
        raise RuntimeError("Refit records do not exactly match all flagged historical cases")
    corrected, changes = [], []
    for row in original:
        r = dict(row)
        new = refits.get((r["tag"], r["character"]))
        if new:
            if new["status"] != "ok":
                raise RuntimeError("Unresolved fit: " + r["tag"] + " " + r["character"])
            if abs(float(new["archived_lnL_full"])-float(r["lnL_full"])) > 1e-9:
                raise RuntimeError("Historical record mismatch")
            if float(new["lnL_full"]) < float(new["lnL_null"])-1e-6:
                raise RuntimeError("Nested ordering still violated")
            for name in r:
                r[name] = new[name]
            changes.append({"tag": r["tag"], "character": r["character"],
                            "old_p": float(row["p"]), "new_p": float(r["p"]),
                            "changed_rejection": (float(row["p"]) < .05) != (float(r["p"]) < .05)})
        corrected.append(r)
    with (output / "fits-repaired.tsv").open("w") as handle:
        writer = csv.DictWriter(handle, list(original[0]), delimiter="\t", lineterminator="\n")
        writer.writeheader()
        writer.writerows(corrected)
    report = {"status": "accepted BiSSE repairs and pooled-control intervals; adopted in manuscript methods and supplement",
              "scope": "Repair all 15 nested-order violations in the 150-tip fit table; "
                       "unflagged fit records retained without claiming global optimisation.",
              "sources": {str(p.relative_to(args.root)): hashlib.sha256(p.read_bytes()).hexdigest()
                          for p in [historical/"fits.tsv", historical/"fits_n500.tsv",
                                    historical/"fits_n1000.tsv", refits_path]},
              "changes": changes, "cells150": {}, "pooled_controls": {}}
    for f in sorted({factor(r) for r in original}):
        for char in ["driver", "control"]:
            select = lambda rs: [r for r in rs if factor(r) == f and r["character"] == char]
            report["cells150"][f"f{f}_{char}"] = {
                "original": cell(select(original)), "repaired": cell(select(corrected))}
    for size, rows in [(150, corrected), (500, read(historical/"fits_n500.tsv")),
                       (1000, read(historical/"fits_n1000.tsv"))]:
        controls = [r for r in rows if r["character"] == "control" and factor(r) > 1]
        report["pooled_controls"][str(size)] = cluster_interval(controls)
    (output / "refit-comparison.json").write_text(json.dumps(report, indent=2)+"\n")
    print(json.dumps({"repairs": len(changes),
                      "changed_rejections": [r for r in changes if r["changed_rejection"]],
                      "cells150": {k: {"old": [v["original"]["significant"], v["original"]["estimable"]],
                                       "new": [v["repaired"]["significant"], v["repaired"]["estimable"]]}
                                   for k, v in report["cells150"].items()},
                      "pooled_controls": report["pooled_controls"]}, indent=2))


if __name__ == "__main__":
    main()
```
