## Supplementary material for "ZOMBI2: simulating dependent evolution across species, genomes, sequences and traits": build_model_catalogue.py

```
"""Render the complete former main-text model table as Supplementary Table S4.

Model entries originate from the preserved Google Docs snapshot. Captions,
notes and prose annotations were polished for the supplement; numerical
arguments and model definitions are preserved. Line breaks affect layout only.
"""
from pathlib import Path
import json
import re

ROOT = Path(__file__).resolve().parents[1]
SUPP = ROOT / 'supplementary'


def escape(text):
    replacements = {
        '\\': r'\textbackslash{}', '&': r'\&', '%': r'\%', '$': r'\$',
        '#': r'\#', '_': r'\_', '{': r'\{', '}': r'\}',
        '~': r'\textasciitilde{}', '^': r'\textasciicircum{}',
        '…': r'\ldots{}', '–': '--', '—': '---',
    }
    return ''.join(replacements.get(c, c) for c in text)


def written_form(text):
    # Permit code to wrap at punctuation while preserving every visible character.
    output = []
    for i, c in enumerate(text):
        if c == "'":
            token = r'\textquotesingle{}'
        elif c == '"':
            token = r'\textquotedbl{}'
        else:
            token = escape(c)
        decimal_point = (c == '.' and i > 0 and i + 1 < len(text)
                         and text[i - 1].isdigit() and text[i + 1].isdigit())
        if c in '=.,()[]' and not decimal_point:
            token += r'\allowbreak{}'
        output.append(token)
    return ''.join(output).replace('\n', r'\newline{}')


def reference(text):
    parts = re.split(r'(https://\S+)', text)
    rendered = []
    for part in parts:
        if part.startswith('https://'):
            url = part.rstrip('.')
            rendered.append(r'\url{' + url + '}' + part[len(url):])
        else:
            rendered.append(escape(part))
    return ''.join(rendered)


def main():
    data = json.loads((SUPP / 'model-catalogue.json').read_text())
    caption = re.sub(r'^Table S4\. ', '', data['caption'])
    lines = [
        r'\begingroup', r'\setlength{\tabcolsep}{4pt}',
        r'\renewcommand{\arraystretch}{1.22}',
        r'\setlength{\LTcapwidth}{\textwidth}',
        r'\setlength{\LTleft}{0pt}', r'\setlength{\LTright}{0pt}',
        r'\footnotesize',
        r'\begin{longtable}{@{}>{\raggedright\arraybackslash}p{31mm}'
        r'>{\raggedright\arraybackslash}p{40mm}'
        r'>{\raggedright\arraybackslash\ttfamily}p{83mm}@{}}',
        r'\caption{' + escape(caption) + r'}\label{tab:model-catalogue}\\',
        r'\toprule \textbf{Model} & \textbf{Reference} & \textnormal{\textbf{Example arguments}} \\ \midrule',
        r'\endfirsthead',
        r'\multicolumn{3}{l}{\textit{Table \thetable\ continued.}}\\',
        r'\toprule \textbf{Model} & \textbf{Reference} & \textnormal{\textbf{Example arguments}} \\ \midrule',
        r'\endhead', r'\midrule',
        r'\multicolumn{3}{r}{\textit{Continued on next page.}}\\',
        r'\endfoot', r'\bottomrule', r'\endlastfoot',
    ]
    for model, ref, code in data['rows'][1:]:
        if not ref and not code:
            lines.append(r'\addlinespace[6pt]\multicolumn{3}{l}{\textbf{' + escape(model) + r'}}\\*')
        else:
            lines.append(escape(model) + ' & ' + escape(ref) + ' & ' + written_form(code) + r' \\')
    lines += [r'\end{longtable}', r'\endgroup',
              r'{\footnotesize ' + escape(data['notes']) + r'\par}']
    (SUPP / 'model-catalogue.tex').write_text('\n'.join(lines) + '\n')

    # Keep the supplement self-contained, including its original analysis references.
    refs = sorted({r['text'] for r in data['references']} | set(data['additionalSupplementReferences']))
    (SUPP / 'model-references.tex').write_text(
        '\\begingroup\n\\interlinepenalty=10000\n'
        + '\n\n'.join(reference(r) for r in refs)
        + '\n\\par\\endgroup\n')
    print(f"Preserved {len(data['rows']) - 6} model rows and {len(data['references'])} cited works in Table S4.")


if __name__ == '__main__':
    main()
```
