## Supplementary material for "ZOMBI2: simulating dependent evolution across species, genomes, sequences and traits": build_submission_pdf.py

```
"""Keep the manuscript tab; add review line numbers and page numbers to its PDF export."""
from pathlib import Path
from io import BytesIO
import argparse,re
import pdfplumber
from pypdf import PdfReader,PdfWriter
from reportlab.pdfgen import canvas
def norm(s):return re.sub(r'\s+',' ',s).strip()
def main():
 p=argparse.ArgumentParser();p.add_argument('--input',required=True);p.add_argument('--output',required=True);a=p.parse_args()
 reader=PdfReader(a.input);writer=PdfWriter();line=0;body=False;notes='ZOMBI2 Pagel example: three versions'
 with pdfplumber.open(a.input) as pdf:
  for i,page in enumerate(reader.pages):
   text=norm(page.extract_text() or '')
   if notes in text:break
   if text.startswith('Introduction'):body=True
   if text.startswith('References'):body=False
   width=float(page.mediabox.width);height=float(page.mediabox.height)
   buf=BytesIO();c=canvas.Canvas(buf,pagesize=(width,height));c.setFont('Times-Roman',9)
   c.drawCentredString(width/2,28,str(i+1))
   if body:
    words=[w for w in pdf.pages[i].extract_words() if w['x0']>60 and w['x1']<width-45 and w['top']<height-55]
    groups=[]
    for word in sorted(words,key=lambda w:(w['top'],w['x0'])):
     hit=next((g for g in groups if abs(g[0]['top']-word['top'])<3),None)
     if hit is None:groups.append([word])
     else:hit.append(word)
    c.setFont('Times-Roman',7);c.setFillColorRGB(.45,.45,.45)
    for group in sorted(groups,key=lambda g:g[0]['top']):
     line+=1;y=height-max(w['bottom'] for w in group)+1
     c.drawRightString(55,y,str(line))
   c.save();buf.seek(0);page.merge_page(PdfReader(buf).pages[0]);writer.add_page(page)
 writer.add_metadata({'/Title':'ZOMBI2: simulating dependent evolution across species, genomes, sequences and traits','/Author':'Adrián A. Davín; Alyssa Henderson; Krister Swenson; Shinichi Sunagawa'})
 out=Path(a.output);out.parent.mkdir(parents=True,exist_ok=True)
 with out.open('wb') as f:writer.write(f)
 print(f'{len(writer.pages)} manuscript pages; {line} numbered review lines; author-notes tab excluded')
if __name__=='__main__':main()
```
