## Supplementary material for "ZOMBI2: simulating dependent evolution across species, genomes, sequences and traits": build_supplement.py

```
"""Write supplementary tables directly from archived benchmark and fit records."""
from pathlib import Path
import json,shutil
ROOT=Path(__file__).resolve().parents[1];S=ROOT/'supplementary';D=ROOT/'results'
def main():
 a=json.loads((D/'performance/asymmetree-v0.64.2.json').read_text())
 lines=[r'\begin{table}[p]\centering\small',r'\caption{Runtime comparison including complete gene-tree construction. Values are medians of seven paired runs for ZOMBI2 0.64.2 and AsymmeTree 2.3.1. The ratio is the AsymmeTree median divided by the ZOMBI2 median.}',r'\begin{tabular}{rrrrr}\toprule',r'Species tips & Initial families & ZOMBI2 (s) & AsymmeTree (s) & Ratio \\\midrule']
 for r in a['summary']:
  lines.append(f"{r['tips']} & {r['families']} & {r['zombi2_complete_median_s']:.3f} & {r['asymmetree_complete_median_s']:.3f} & {r['speedup_complete']:.2f}"+r' \\')
 lines += [r'\bottomrule\end{tabular}\end{table}',r'\begin{table}[p]\centering\small',r'\caption{Scaling benchmarks for ZOMBI2 0.64.2. Values are median runtimes from three repeats per point. Species-tree runs used separate processes; genome configurations and timing boundaries are defined in Section S3.1.}',r'\begin{tabular}{lrr}\toprule',r'Configuration & Species tips & Median runtime (s) \\\midrule']
 for r in json.loads((D/'performance/species-v0.64.2.json').read_text())['summary']:
  lines.append(f"Species tree & {r['tips']:,} & {r['median_s']:.3f}"+r' \\')
 for r in json.loads((D/'performance/genomes-v0.64.2.json').read_text())['summary']:
  label='Gene-order' if r['resolution']=='ordered' else r['resolution'].capitalize()
  lines.append(f"{label} genome & {r['tips']:,} & {r['median_s']:.3f}"+r' \\')
 lines += [r'\bottomrule\end{tabular}\end{table}',r'\clearpage']
 (S/'performance-tables.tex').write_text('\n'.join(lines)+'\n')
 x=json.loads((D/'pagel/summary.json').read_text())
 if len(x)!=3:return
 (S/'images').mkdir(exist_ok=True)
 shutil.copy2(ROOT/'figures/feedback-sensitivity.pdf',S/'images/feedback-sensitivity.pdf')
 lines=[r'\begin{table}[p]\centering\scriptsize',r'\caption{Feedback tests by parameter regime and treatment. Each entry gives the number of significant fits divided by the number of estimable fits, followed by the percentage and Wilson 95\% confidence interval. Each treatment contains 150 simulations. Pagel results concern habitat and family A.}',r'\begin{tabular}{llp{50mm}p{50mm}}\toprule',r'Regime & Connections & Pagel & PGLS: log genome size \\\midrule']
 names={'original':'Original','equal5':'Equal 5-fold','equal12':'Equal 12-fold'}
 arms={'feedback':'Both','trait2gen':'1 only','gen2trait':'2 only','null':'Neither'}
 def cell(v):
  lo,hi=v['wilson95'];return f"{v['significant']}/{v['estimable']}: {100*v['rate']:.1f}\\% [{100*lo:.1f}, {100*hi:.1f}]"
 for v in names:
  for arm in arms:lines.append(f"{names[v]} & {arms[arm]} & {cell(x[v][arm]['A'])} & {cell(x[v][arm]['pgls'])}"+r' \\')
  lines.append(r'\addlinespace')
 lines += [r'\bottomrule\end{tabular}',r'\parbox{\linewidth}{\footnotesize Control-family Pagel results in the original regime were 7/116 (6.0\%) with both connections, 7/116 (6.0\%) with connection 1 only, 9/116 (7.8\%) with connection 2 only, and 5/116 (4.3\%) with neither. Zero-sized genomes led to exclusion of 9 and 2 PGLS replicates with both connections and connection 1 only, respectively, in the original regime; the corresponding counts were 1 and 0 in the five-fold regime, and 67 and 39 in the twelve-fold regime. Individual results and reasons for exclusion are recorded in Supplementary Data S1.}',r'\end{table}']
 lines += [r'\begin{figure}[p]\centering',r'\includegraphics[width=\linewidth]{images/feedback-sensitivity.pdf}',r'\caption{Sensitivity to the generating conditions. Rejection proportions for (A) Pagel\textquotesingle s test and (B) PGLS of $\log(1+\mathrm{genes})$, with Wilson 95\% confidence intervals. Each regime contains 150 simulations per treatment. Pagel denominators are given in Table S1; the PGLS analysis includes zero-sized genomes and has 150 estimable fits per treatment. The equal-rate regimes also change duplication and origination, as specified in Section S2.3. The dashed line marks the nominal 5\% significance level.}',r'\par\small\textbf{Alt text:} Two panels compare rejection proportions for Pagel tests and genome-size regressions across four treatments in the original and two equal-rate regimes. Symbols identify regimes, vertical bars show 95\% confidence intervals, and a dashed line marks the nominal 5\% significance level.',r'\end{figure}']
 (S/'results-feedback.tex').write_text('\n'.join(lines)+'\n')
if __name__=='__main__':main()
```
