## Supplementary material for "ZOMBI2: simulating dependent evolution across species, genomes, sequences and traits": build_validation_table.py

```
"""Render approved Supplementary Table S5 from its full-precision measurements."""
from pathlib import Path
import json
import math

ROOT = Path(__file__).resolve().parents[1]


def escape(s):
    return (s.replace('&', r'\&').replace('%', r'\%').replace('_', r'\_')
            .replace('–', '--').replace('−', '-'))


def main():
    data = json.loads((ROOT / 'results/validation/table-s5-v0.64.2.json').read_text())
    rows = data['rows']
    assert data['release'] == '0.64.2' and len(rows) == 18
    assert data['suite_passed'] == data['suite_total'] == 33
    lines = [
        r'\begingroup', r'\setlength{\tabcolsep}{4pt}',
        r'\renewcommand{\arraystretch}{1.13}',
        r'\setlength{\LTcapwidth}{\textwidth}',
        r'\setlength{\LTleft}{0pt}', r'\setlength{\LTright}{0pt}', r'\footnotesize',
        r'\begin{longtable}{@{}>{\raggedright\arraybackslash}p{72mm}'
        r'>{\raggedleft\arraybackslash}p{23mm}'
        r'>{\raggedleft\arraybackslash}p{23mm}'
        r'>{\raggedleft\arraybackslash}p{18mm}'
        r'>{\raggedleft\arraybackslash}p{11mm}@{}}',
        r'\caption{Selected numerical validation results for ZOMBI2 0.64.2. Expected and observed values are shown for 18 diagnostics, including conditioned and joint simulations. All 33 validation tests passed.}\label{tab:numerical-validation}\\',
        r'\toprule \textbf{Check} & \textbf{Expected} & \textbf{Observed} & \textbf{Replicates} & $\boldsymbol{z}$ \\ \midrule',
        r'\endfirsthead',
        r'\multicolumn{5}{l}{\textit{Table \thetable\ continued.}}\\',
        r'\toprule \textbf{Check} & \textbf{Expected} & \textbf{Observed} & \textbf{Replicates} & $\boldsymbol{z}$ \\ \midrule',
        r'\endhead', r'\midrule',
        r'\multicolumn{5}{r}{\textit{Continued on next page.}}\\',
        r'\endfoot', r'\bottomrule', r'\endlastfoot',
    ]
    for i, row in enumerate(rows):
        assert math.isfinite(row['observed']) and row['replicates'] > 0
        if row['z'] is not None:
            assert abs(row['z']) < 4
            assert math.isclose((row['observed'] - row['expected']) / row['standard_error'], row['z'], abs_tol=1e-12)
        label = escape(row['check'])
        if i >= 13:
            if i == 13:
                lines.append(r'\addlinespace[5pt]')
            label = r'\textbf{' + label + '}'
        expected = f"{row['expected']:,.4f}".rstrip('0').rstrip('.')
        observed = f"{row['observed']:,.5f}".rstrip('0').rstrip('.')
        z = f"${row['z']:+.2f}$" if row['z'] is not None else '---'
        reps = f"{row['replicates']:,}"
        if row['units'].startswith('pooled'):
            observed = f"{row['observed']:,.0f}"
        if row['z'] is None:
            assert row['observed'] < 1e-9
            mantissa, exponent = f"{row['observed']:.2e}".split('e')
            observed = '$' + mantissa + r'\times10^{' + str(int(exponent)) + '}$'
        lines.append(' & '.join([label, expected, observed, reps, z]) + r' \\')
    lines += [r'\end{longtable}',
        r'\noindent\textbf{Notes.} Replicates are independently seeded simulation runs; some share a fixed input tree. $z=(\mathrm{observed}-\mathrm{expected})/\mathrm{SE}$, using the uncertainty calculation specified in each test; the criterion for the listed stochastic checks is $|z|<4$. This measures agreement within an implementation check; it is not a significance test of a biological hypothesis.\par',
        r'Origination and duplication/transfer/loss rows report mean event counts. Expected duplication, transfer and loss counts equal the specified per-copy rate multiplied by the mean total time accumulated by gene copies in the same runs. JC69 (Jukes--Cantor) and binary Mk (Markov-chain) values are pooled counts. The JC69 check uses one dataset with eight gene families and 400 sites per sequence.\par',
        r'Brownian and Ornstein--Uhlenbeck (OU) increments are standardized by their theoretical branch-specific moments; these diagnostics pool 18,000 and 90,000 increments, respectively. Conditioned origination and joint speciation values are event rates per unit lineage time.\par',
        r'The trait-dependent sequence-rate check compares gene-tree branch lengths in expected substitutions per site with the rate integrated over the recorded trait history: 1,004 branches, including 391 with a trait switch, across 20 datasets. Its criterion is maximum relative error $<10^{-9}$. Full-precision measurements, diagnostic records and scripts are included in Supplementary Data S1.\par',
        r'\endgroup']
    output = ROOT / 'supplementary/validation-table.tex'
    output.write_text('\n'.join(lines) + '\n')
    print(f'Wrote {len(rows)} approved rows to {output}')


if __name__ == '__main__':
    main()
```
