## Supplementary material for "ZOMBI2: simulating dependent evolution across species, genomes, sequences and traits": check_feedback_fits.R

```
suppressPackageStartupMessages({library(phytools);library(ape);library(nlme)})
args<-commandArgs(trailingOnly=TRUE);root<-normalizePath(args[[1]]);w<-normalizePath(args[[2]]);lib<-normalizePath(Sys.getenv("R_LIBS_USER"))
loaded<-setdiff(loadedNamespaces(),"base");paths<-sapply(loaded,function(p)getNamespaceInfo(p,"path"));nonbase<-vapply(loaded,function(p){d<-packageDescription(p);is.null(d$Priority)||d$Priority!="base"},logical(1));stopifnot(all(startsWith(paths[nonbase],lib)))
write.table(data.frame(package=loaded,path=paths),file.path(w,"r-feedback-library-paths.tsv"),sep="\t",row.names=FALSE,quote=TRUE)
capture.output(sessionInfo(),file=file.path(w,"r-feedback-session.txt"))
variants<-c("original","equal5","equal12");arms<-c("feedback","trait2gen","gen2trait","null");results<-list()
check<-function(label,variant,arm,rep,expected_gls=NA_real_,expected_pagel=NA_real_,pair="A",rseed=NULL){
 base<-file.path(root,"results/pagel",variant,"data");tr<-read.tree(file.path(base,"trees",sprintf("%s_r%03d.nwk",arm,rep)));dat<-read.delim(file.path(base,"states",sprintf("%s_r%03d.tsv",arm,rep)));dat<-dat[match(tr$tip.label,dat$tip),];rownames(dat)<-dat$tip
 dat$habitat<-factor(dat$habitat,levels=c("free-living","parasitic"));pg<-NA_real_;pp<-NA_real_;repeat_difference<-NA_real_
 if(!is.na(expected_gls)){fit<-gls(log(genes)~habitat,data=dat,correlation=corBrownian(phy=tr,form=~tip),method="REML");pg<-summary(fit)$tTable["habitatparasitic","p-value"]}
 if(!is.na(expected_pagel)){
  x<-setNames(as.character(dat$habitat),dat$tip);y<-setNames(dat[[pair]],dat$tip);i<-match(variant,variants)+3L*(match(arm,arms)-1L)+12L*(rep-1L);set.seed(if(is.null(rseed))20261031+i else rseed);fit<-fitPagel(tr,x,y);pp<-fit$P
  if(variant=="original"){set.seed(999);fit2<-fitPagel(tr,x,y);repeat_difference<-abs(pp-fit2$P)}
 }
 row<-data.frame(check=label,variant=variant,arm=arm,rep=rep,old_gls=expected_gls,new_gls=pg,old_pagel=expected_pagel,new_pagel=pp,gls_difference=abs(pg-expected_gls),pagel_difference=abs(pp-expected_pagel),pagel_different_seed_difference=repeat_difference,stringsAsFactors=FALSE)
 results[[length(results)+1]]<<-row;write.table(do.call(rbind,results),file.path(w,"r-feedback-checks.tsv"),sep="\t",row.names=FALSE,quote=TRUE);print(row);flush.console()
}
for(variant in variants){
 rows<-read.delim(file.path(root,"results/pagel",paste0(variant,"-new-fits.tsv")));sel<-rows[!is.na(rows$pgls_P)&(variant=="original"|!is.na(rows$pagel_P)),,drop=FALSE];r<-sel[1,];check(paste0(variant,"_fresh_fit"),variant,as.character(r$arm),r$rep,r$pgls_P,if(variant=="original")NA_real_ else r$pagel_P)
}
arch<-read.delim(file.path(root,"results/pagel/original-archived-pagel-fits.tsv"));print(names(arch));sel<-arch[arch$pair=="A"&!is.na(arch$P),,drop=FALSE];r<-sel[1,];check("original_archived_Pagel","original",as.character(r$arm),r$rep,expected_pagel=r$P,rseed=1)
```
