## Supplementary material for "ZOMBI2: simulating dependent evolution across species, genomes, sequences and traits": check_reproduction.py

```
"""Check a supplementary package in an isolated working copy, leaving inputs intact."""
from pathlib import Path
import argparse
import csv
import hashlib
import json
import math
import os
import shutil
import subprocess
import sys
import tempfile
import time

from runtime import child_environment, graphics_environment

ROOT = Path(__file__).resolve().parents[1]


def sha(path):
    return hashlib.sha256(Path(path).read_bytes()).hexdigest()


def read_tsv(path):
    with Path(path).open() as handle:
        return list(csv.DictReader(handle, delimiter="\t"))


def main():
    parser = argparse.ArgumentParser(description=__doc__)
    parser.add_argument("--work-dir", type=Path, default=ROOT / ".repro-work")
    parser.add_argument("--only", nargs="+", help="Run named checks; see --list")
    parser.add_argument("--list", action="store_true")
    names = ["summaries", "tables", "validation", "gy94-example", "illustration-counts", "figure1", "figure2", "driver-figures", "figure5", "figure6", "figure7", "figure8", "supplement", "cache-guard", "bisse-inputs", "feedback-inputs", "benchmark-smoke", "bisse-refits", "feedback-refits"]
    args = parser.parse_args()
    if args.list:
        print("\n".join(names))
        return
    if args.only and set(args.only) - set(names):
        parser.error("Unknown checks: " + ", ".join(sorted(set(args.only)-set(names))))
    work = args.work_dir.resolve()
    config = json.loads((work / "setup.json").read_text())
    run = Path(tempfile.mkdtemp(prefix="check-", dir=work))
    package = run / "package"
    package.mkdir()
    evidence = run / "evidence"
    evidence.mkdir()
    manifest = ROOT / "MANIFEST-SHA256.txt"
    if manifest.exists():
        for line in manifest.read_text().splitlines():
            expected, name = line.split("  ", 1)
            if sha(ROOT / name) != expected:
                raise RuntimeError("Input manifest mismatch: " + name)
    for name in ["reproducibility", "results", "supplementary", "figures", "figure-review"]:
        def ignore(directory, files):
            return [f for f in files if f in ["__pycache__", "checkpoints", ".repro-work"] or f.endswith((".rds", ".RData", ".Rhistory"))]
        shutil.copytree(ROOT / name, package / name, ignore=ignore)
    records = []
    counter = 0
    current = ""

    def environment(version="0.54.0", name="main"):
        env = child_environment(config["environments"][name], [config["sources"][version]])
        env.update(config.get("graphics_environment", {}))
        env.update(MPLCONFIGDIR=str(work / "mpl"), ZOMBI2_SOURCE=config["sources"]["0.54.0"], ZOMBI2_HISTORICAL_SOURCE=config["sources"]["0.43.2"], ZOMBI2_GALLERY=str(Path(config["sources"]["0.54.0"]) / "gallery"))
        if config["R"]:
            env.update(R_LIBS_USER=config["R"]["library"], R_LIBS_SITE=config["R"]["library"])
        return env

    # Fail before starting analysis if PNG export is unavailable in the selected interpreter.
    graphics_environment(config["environments"]["main"], environment())

    def command(cmd, env=None, expect_failure=False):
        nonlocal counter
        counter += 1
        log = evidence / f"{counter:02d}-{current}.log"
        with log.open("w") as handle:
            result = subprocess.run(list(map(str, cmd)), cwd=package, env=env or environment(), stdout=handle, stderr=subprocess.STDOUT, timeout=1800)
        output = log.read_text(errors="replace")
        if expect_failure:
            if result.returncode == 0:
                raise RuntimeError("Expected an export failure, but the command claimed success.")
        elif result.returncode:
            raise RuntimeError(f"Command exited {result.returncode}; {log.name}\n" + output[-1800:])
        return output

    def python(script, *arguments, version="0.54.0", name="main"):
        return command([config["environments"][name], package / "reproducibility" / script, *arguments], environment(version, name))

    def identical(files, action):
        before = {name: (package / name).read_bytes() for name in files}
        action()
        for name, old in before.items():
            if (package / name).read_bytes() != old:
                raise RuntimeError("Reconstructed output differs: " + name)
        return {"byte_identical_outputs": files}

    def summaries():
        score = python("historical/transfers/score.py", version="0.43.2")
        for expected in ["precision 88.2%", "recall 53.3%", "91/99", "scored families: 3143"]:
            if expected not in score:
                raise RuntimeError("Transfer score mismatch: " + expected)
        oracle = python("historical/transfers/oracle.py", version="0.43.2")
        if not all(value in oracle for value in ["4750", "67/80", "85/92"]):
            raise RuntimeError("Transfer oracle mismatch")
        comparisons = []
        for script, files in [
            ("bisse/summarize_refits.py", ["results/bisse/fits-repaired.tsv", "results/bisse/refit-comparison.json"]),
            ("pagel/summarize_feedback.py", ["results/pagel/summary.json"]),
            ("pagel/summarize_robustness.py", ["results/pagel/log1p-summary.json"]),
            ("pagel/audit_inputs.py", ["results/pagel/input-audit.json"])]:
            identical(files, lambda script=script: python(script))
            comparisons.extend(files)
        return {"byte_identical_outputs": comparisons, "ALE_families_scored": 718}

    def tables():
        return identical(["supplementary/model-catalogue.tex", "supplementary/model-references.tex", "supplementary/validation-table.tex", "supplementary/performance-tables.tex", "supplementary/results-feedback.tex"], lambda: [python(script) for script in ["build_model_catalogue.py", "build_validation_table.py", "build_supplement.py"]])

    def validation():
        output = command([config["environments"]["main"], "-m", "pytest", Path(config["sources"]["0.64.2"]) / "tests/test_validation.py", "-q"], environment("0.64.2"))
        if "33 passed" not in output:
            raise RuntimeError("Expected 33 validation tests")
        if "26 passed / 26 total" not in python("table2_verify.py", version="0.64.2"):
            raise RuntimeError("Model example count mismatch")
        target = evidence / "validation-regenerated.json"
        python("validation/v0.64.2/capture.py", "--source-root", config["sources"]["0.64.2"], "--output", target, version="0.64.2")
        generated = json.loads(target.read_text())
        original = json.loads((package / "results/validation/numerical-v0.64.2.json").read_text())
        for key in ["diagnostics", "z_diagnostics", "test_sha256", "package_source_sha256"]:
            if generated[key] != original[key]:
                raise RuntimeError("Validation records differ: " + key)
        return {"tests": 33, "model_examples": 26, "identical_diagnostic_records": len(generated["diagnostics"])}

    def figure1():
        source = package / "figure-review/figure1-2026-11-26/simulation"
        old = {p: sha(p) for p in source.rglob("*") if p.is_file() and p.suffix in [".fasta", ".fa", ".fas", ".phy", ".nwk", ".tsv"]}
        python("figure1_sequences_revision.py", "--source-root", config["sources"]["0.64.1"], version="0.64.1", name="figure1")
        if any(sha(p) != value for p, value in old.items()):
            raise RuntimeError("Figure 1 simulation data differ")
        return {"unchanged_simulation_files": len(old)}

    def figure5():
        python("historical/transfers/figures.py", version="0.43.2")
        python("figure5_label_revision.py")
        return {"full_panels": "regenerated in staging directory", "label_correction": "verified by pixel comparison"}

    def figure6():
        python("historical/bisse/aggregate.py")
        python("historical/bisse/aggregate_size.py")
        python("historical/bisse/figures.py")
        python("figure6_label_revision.py")
        return {"raw_data_plot": "regenerated", "accepted_title_and_footer_edits": "verified by pixel comparison"}

    def figure7():
        output = python("pagel/plot_feedback.py", version="0.43.2")
        if "REGENERATED all three panels" not in output:
            raise RuntimeError("Feedback figure did not confirm fresh regeneration")
        return {"fresh_panels": 3, "archived_panels_reused": False}

    def cache_guard():
        paths = [package / "figures/feedback-revised.png", *[package / "figures/feedback-panels" / name for name in ["panel_a.png", "panel_b.png", "panel_d.png"]]]
        before = {p: sha(p) for p in paths}
        module = package / "reproducibility/pagel/plot_feedback.py"
        code = "import importlib.util,pathlib,sys;s=importlib.util.spec_from_file_location('feedback'," + repr(str(module)) + ");m=importlib.util.module_from_spec(s);s.loader.exec_module(m);m.panel_a=lambda p:pathlib.Path(p).with_suffix('.svg').write_text('<svg/>');sys.argv=['feedback'];m.main()"
        output = command([config["environments"]["main"], "-c", code], environment("0.43.2"), expect_failure=True)
        if "No cached image will be reused" not in output or any(sha(p) != value for p, value in before.items()):
            raise RuntimeError("The failed export was not safely rejected")
        return {"injected_export_failure": "correctly rejected", "existing_artifacts_unchanged": True}

    def benchmark():
        rows = []
        for tool in ["zombi2", "asymmetree"]:
            output = python("performance/v0.64.2/benchmark_asymmetree.py", "--source-root", config["sources"]["0.64.2"], "--only", tool, "--tips", "100", "--families", "20", version="0.64.2", name="peer")
            rows.append(json.loads(output))
        if rows[0]["tree"]["sha256"] != rows[1]["tree"]["sha256"]:
            raise RuntimeError("The two benchmark tools received different trees")
        return {"tools": 2, "tips": 100, "families": 20, "full_timing_grid": "not run"}

    def r_run(script, *arguments):
        if not config["R"]:
            return None
        return command([config["R"]["rscript"], "--vanilla", package / "reproducibility" / script, *arguments])

    def bisse_refits():
        if not config["R"]:
            return {"SKIPPED": "R was explicitly omitted during setup"}
        path = package / "results/bisse/nested-refits/refits.tsv"
        before = {(r["tag"], r["character"]): r for r in read_tsv(path)}
        r_run("bisse/refit_nested.R", package, "4")
        rows = read_tsv(path)
        differences = []
        for row in rows:
            old = before[(row["tag"], row["character"])]
            if row["status"] != "ok":
                raise RuntimeError("Unresolved BiSSE refit")
            differences.extend(abs(float(row[k])-float(old[k])) for k in ["p", "lnL_full", "lnL_null"])
        if len(rows) != 15 or max(differences) > 1e-8:
            raise RuntimeError("Fresh BiSSE estimates differ")
        return {"fresh_refits": len(rows), "maximum_difference": max(differences)}

    def feedback_refits():
        if not config["R"]:
            return {"SKIPPED": "R was explicitly omitted during setup"}
        r_run("check_feedback_fits.R", package, evidence)
        rows = read_tsv(evidence / "r-feedback-checks.tsv")
        differences = [float(r[key]) for r in rows for key in ["gls_difference", "pagel_difference", "pagel_different_seed_difference"] if r[key] not in ["NA", "NaN", ""]]
        if len(rows) != 4 or max(differences) > 1e-8:
            raise RuntimeError("Fresh feedback-model estimates differ")
        return {"PGLS_fits": 3, "Pagel_fits": 3, "maximum_p_difference": max(differences), "all_nonbase_R_packages_fresh": True}

    actions = {
        "summaries": summaries, "tables": tables, "validation": validation,
        "gy94-example": lambda: identical(["results/model-examples/gy94-v0.64.2.json"], lambda: python("verify_gy94_example.py", "--source-root", config["sources"]["0.64.2"], version="0.64.2")),
        "illustration-counts": lambda: identical(["results/illustrations-v0.54.0.json"], lambda: python("verify_illustrations.py")),
        "figure1": figure1,
        "figure2": lambda: python("figure2_from_manual.py", "--source-root", config["sources"]["0.54.0"]),
        "driver-figures": lambda: python("reproduce_driver_figures.py", "--gallery", Path(config["sources"]["0.54.0"]) / "gallery", "--out", evidence / "driver-figures"),
        "figure5": figure5, "figure6": figure6, "figure7": figure7,
        "figure8": lambda: [python("performance/plot_performance.py"), python("pagel/plot_sensitivity.py")],
        "supplement": lambda: [command([config["tools"]["pdflatex"], "-interaction=nonstopmode", "-halt-on-error", "-output-directory=" + str(package / "supplementary"), "main.tex"], dict(environment(), TEXINPUTS=str(package / "supplementary") + os.pathsep)) for _ in range(2)],
        "cache-guard": cache_guard,
        "bisse-inputs": lambda: python("reproduce_sample_inputs.py", "bisse", "--out", evidence / "bisse-inputs", version="0.42.2"),
        "feedback-inputs": lambda: python("reproduce_sample_inputs.py", "feedback", "--out", evidence / "feedback-inputs", version="0.43.2"),
        "benchmark-smoke": benchmark, "bisse-refits": bisse_refits, "feedback-refits": feedback_refits,
    }
    kinds = {name: "regeneration" for name in names}
    kinds["gy94-example"] = "executable model illustration"
    kinds.update({name: "reconstruction from archived records" for name in ["summaries", "tables", "figure5", "figure6", "figure8"]})
    kinds.update(validation="numerical validation", **{"cache-guard": "deliberate failure test", "benchmark-smoke": "small benchmark only", "bisse-refits": "selected fresh model fits", "feedback-refits": "selected fresh model fits"})
    for name in names:
        if args.only and name not in args.only:
            continue
        current = name
        started = time.monotonic()
        try:
            details = actions[name]()
            status = "SKIPPED" if isinstance(details, dict) and "SKIPPED" in details else "PASS"
            # Stdout is already saved in logs; keep the report compact.
            if not isinstance(details, dict):
                details = {"command_completed": True}
        except Exception as error:
            status, details = "FAIL", {"error": str(error)}
        record = {"check": name, "kind": kinds[name], "status": status, "seconds": round(time.monotonic()-started, 3), "details": details}
        records.append(record)
        (run / "checks.json").write_text(json.dumps(records, indent=2) + "\n")
        print(name + ": " + status, flush=True)
    report = {"status": "FAIL" if any(r["status"] == "FAIL" for r in records) else "PASS", "package_root": str(ROOT), "input_manifest_verified": manifest.exists(), "isolated_copy": str(package), "checks": records, "not_run": ["full ALE inference", "all original comparative-model fits", "all simulation replicates", "complete benchmark timing grid", "cross-platform or clean-OS tests"]}
    (run / "report.json").write_text(json.dumps(report, indent=2) + "\n")
    (run / "report.txt").write_text("Reproducibility check: " + report["status"] + "\n\n" + "\n".join(f"{r['status']}: {r['check']} — {r['kind']} ({r['seconds']:.1f} s)" for r in records) + "\n\nNot run: " + "; ".join(report["not_run"]) + "\n\nAll analysis commands ran in an isolated copy. The original package was not edited.\n")
    (work / "latest-check.json").write_text(json.dumps({"report": str(run / "report.json")}, indent=2) + "\n")
    print("Report:", run / "report.txt")
    if report["status"] == "FAIL":
        raise SystemExit(1)


if __name__ == "__main__":
    main()
```
