## Supplementary material for "ZOMBI2: simulating dependent evolution across species, genomes, sequences and traits": figure1_revision.py

```
"""Redraw the archived Figure 1 data as vectors, with explicit visual keys.

Uses Phylustrator for every tree, gene track and alignment. The review folder
contains the plotted inputs; canonical manuscript assets are installed separately.
"""
from pathlib import Path
import argparse, csv, hashlib, json, math, re, shutil, subprocess, sys
import xml.etree.ElementTree as ET

import matplotlib
matplotlib.use('Agg')
import matplotlib.pyplot as plt
import numpy as np
import phylustrator as ph

ROOT = Path(__file__).resolve().parents[1]
NS = 'http://www.w3.org/2000/svg'
ET.register_namespace('', NS)
INK, GREY = '#20262b', '#59636b'


def element(tag, parent=None, text=None, **attrs):
    e = ET.Element('{'+NS+'}'+tag, {k.replace('_','-'):str(v) for k,v in attrs.items()})
    if text is not None: e.text = text
    if parent is not None: parent.append(e)
    return e


def main():
    p=argparse.ArgumentParser()
    p.add_argument('--source-root', type=Path, required=True)
    a=p.parse_args(); source=a.source_root.resolve()
    sys.path.insert(0,str(source))
    from zombi2.tree import read_newick
    from zombi2.traits import simulate_continuous
    import zombi2

    out=ROOT/'figure-review/figure1-2026-11-08'
    data=out/'data'; parts=out/'components'
    data.mkdir(parents=True,exist_ok=True);parts.mkdir(exist_ok=True)
    original=source/'figures/_overview/_data/overview'
    for name in ['species/species_complete.nwk','species/species_extant.nwk',
                 'species/species_summary.json','genomes/initial_genome.tsv',
                 'genomes/gene_order.tsv','genomes/profiles.tsv',
                 'sequences/alignments/fam0.fasta',
                 'sequences/phylograms/phylogram_fam0_extant.nwk']:
        dest=data/name;dest.parent.mkdir(parents=True,exist_ok=True)
        if not dest.exists():shutil.copyfile(original/name,dest)
    ct,_=read_newick((data/'species/species_complete.nwk').read_text())
    full=ph.trees.read(str(data/'species/species_complete.nwk'))
    ext=ph.trees.read(str(data/'species/species_extant.nwk'))
    extinct_names={ct.labels()[i] for i in ct.extinct_leaves()}
    dashed=set()
    for node in full.walk('postorder'):
        if (node.is_leaf and node.name in extinct_names) or (node.children and all(c.name in dashed for c in node.children)):
            dashed.add(node.name)
    style=ph.Style(width=810,height=440,margin_left=24,margin_right=24,
                   margin_top=12,margin_bottom=18,branch_width=2.6,font_size=26)
    species=(ph.trees.plot(full,dashed=dashed,style=style)
             +ph.trees.time_axis('Time from origin',ticks=5,tick_size=23,label_size=26))
    # Reserve enough bottom margin for the external time axis.
    from dataclasses import replace
    species=species.with_style(replace(style,height=492,margin_bottom=70))
    species.save(str(parts/'species.svg'))

    genomes=ph.zombi.read_genomes(str(data))
    with (data/'genomes/initial_genome.tsv').open() as f:
        reference=[r['family'] for r in csv.DictReader(f,delimiter='\t')]
    tracks=ph.genomes.tracks(list(genomes.values()),reference=reference,
                            opacity=0.48,gene_height=0.62)
    base=ph.trees.plot(ext,style=style)
    ph.beside(base,tracks,width=810,height=440,tree_fraction=.23,gap=22,pad=12).save(str(parts/'genomes.svg'))

    gene=ph.trees.read(str(data/'sequences/phylograms/phylogram_fam0_extant.nwk'))
    # The archived single-copy alignment is keyed by species names.
    for node in gene.leaves:node.name=node.name.split('_g')[0]
    aln=ph.zombi.read_alignment(str(data),'0')
    assert set(aln.rows)=={n.name for n in gene.leaves}=={n.name for n in ext.leaves}
    profiles=ph.zombi.read_profiles(str(data)); j=profiles.cols.index('0')
    assert all(row[j]==1 for row in profiles.values)
    gene_figure=ph.trees.plot(gene,style=replace(style,margin_top=40))
    gene_geometry=gene_figure.with_size(round(810*.23),435).geometry()
    gene_scale_width=gene_geometry.px(.1)-gene_geometry.px(0.)
    ph.beside(gene_figure,
              ph.genomes.alignment(aln,letters=False,legend=False),width=810,
              height=435,tree_fraction=.23,gap=22,pad=12).save(str(parts/'sequences.svg'))

    res=simulate_continuous(ct,start={'x':0.,'y':0.},rate={'x':1.,'y':1.},
                            correlation={('x','y'):.9},seed=1)
    values={f'n{i}':v for i,v in res.node_values.items()}
    plotted=[values[n.name] for n in ext.walk()]
    limits=(math.floor(min(v[k] for v in plotted for k in ['x','y'])),
            math.ceil(max(v[k] for v in plotted for k in ['x','y'])))
    for key in ['x','y']:
        st=replace(style,width=430,height=230,margin_left=24,margin_right=16,
                   margin_top=12,margin_bottom=10,branch_width=3.6)
        (ph.trees.plot(ext,style=st)+ph.trees.color_branches(
            {n:v[key] for n,v in values.items()},limits=limits)).save(str(parts/f'trait-{key}.svg'))
    tips=[n.name for n in ext.leaves]
    xs=[values[n]['x'] for n in tips];ys=[values[n]['y'] for n in tips]
    plt.rcParams.update({'font.family':'DejaVu Sans','font.size':14,'svg.fonttype':'none',
                         'axes.spines.top':False,'axes.spines.right':False,
                         'axes.labelcolor':INK,'xtick.color':GREY,'ytick.color':GREY})
    fig,ax=plt.subplots(figsize=(3.5,4.8))
    ax.scatter(xs,ys,c=xs,cmap='viridis',vmin=limits[0],vmax=limits[1],s=36,
               edgecolors='white',linewidths=.5,zorder=3)
    ax.set(xlabel='Trait x',ylabel='Trait y');ax.tick_params(labelsize=12)
    ax.set_xticks([-1,0,1,2,3]);ax.set_yticks([-1,0,1,2,3,4])
    ax.grid(color='#e7eaec',linewidth=.55,zorder=0)
    fig.subplots_adjust(left=.25,right=.97,bottom=.15,top=.98)
    fig.savefig(parts/'scatter.svg',transparent=True);plt.close(fig)
    (data/'trait-node-values.json').write_text(json.dumps(values,indent=2)+'\n')

    W,H=1760,1390
    svg=element('svg',viewBox=f'0 0 {W} {H}',width=W,height=H,
                font_family='Helvetica, Arial, sans-serif')
    element('title',svg,text='The four simulation levels of ZOMBI2')
    element('desc',svg,text='One simulated species history, its ordered genomes, one gene-family alignment, and two correlated continuous traits. Legends explain extinction, gene identity, nucleotide colours and trait values.')
    element('rect',svg,x=0,y=0,width=W,height=H,fill='white')

    def text(x,y,s,size=25,color=INK,weight='normal',anchor='start'):
        return element('text',svg,x=x,y=y,text=s,font_size=size,fill=color,
                       font_weight=weight,text_anchor=anchor)
    def line(x1,y1,x2,y2,colour=INK,width=2.6,dash=None):
        attrs={'x1':x1,'y1':y1,'x2':x2,'y2':y2,'stroke':colour,'stroke_width':width}
        if dash:attrs['stroke_dasharray']=dash
        return element('line',svg,**attrs)
    def embed(name,x,y,w,h,prefix):
        s=(parts/name).read_text()
        ids=re.findall(r'\bid="([^"]+)"',s)
        for old in sorted(set(ids),key=len,reverse=True):
            s=s.replace(f'id="{old}"',f'id="{prefix}_{old}"').replace(f'url(#{old})',f'url(#{prefix}_{old})').replace(f'href="#{old}"',f'href="#{prefix}_{old}"')
        e=ET.fromstring(s);e.set('x',str(x));e.set('y',str(y));e.set('width',str(w));e.set('height',str(h))
        if name=='sequences.svg':
            # Phylustrator's composite ruler uses a small default font; preserve its coordinates.
            for n in e.iter():
                if n.tag.endswith('text'):n.set('font-size','22')
        svg.append(e)
    def heading(x,y,letter,title):
        text(x,y,letter,36,weight='bold');text(x+46,y,title,33,weight='bold')
    def swatch(x,y,col,label,size=24):
        element('rect',svg,x=x,y=y-19,width=22,height=22,fill=col)
        text(x+32,y,label,size=size)

    heading(40,48,'A','Species trees')
    line(42,91,89,91);text(101,99,'Surviving lineages',size=25)
    line(416,91,463,91,colour=GREY,dash='6 5');text(475,99,'Extinct lineages',size=25)
    embed('species.svg',40,135,810,492,'A')
    text(64,665,'Complete history: 30 extant and 16 extinct tips',size=25,color=GREY)

    heading(910,48,'B','Genomes (ordered level)')
    text(910,99,'One row per extant genome; arrows show gene orientation',size=24,color=GREY)
    embed('genomes.svg',910,136,810,440,'B')
    text(910,611,'Gene family',size=24)
    for k,fam in enumerate(reference):
        x=1071+k*45
        element('rect',svg,x=x,y=592,width=37,height=18,fill=tracks.palette[fam])
        text(x+18.5,635,str(int(fam)+1),size=22,anchor='middle')

    line(40,715,1720,715,colour='#d7dde1',width=1.3)
    heading(40,774,'C','Sequences')
    text(40,824,'Gene tree and 60-site DNA alignment for family 1',size=25,color=GREY)
    embed('sequences.svg',40,868,810,435,'C')
    for k,(base,col) in enumerate([('A','#3a923a'),('C','#3a6ea5'),('G','#e0a327'),('T','#c1443c')]):
        swatch(440+k*95,1352,col,base,size=25)
    line(64,1318,64+gene_scale_width,1318,width=2)
    line(64,1314,64,1322,width=2)
    line(64+gene_scale_width,1314,64+gene_scale_width,1322,width=2)
    text(64,1352,'0.1 subs/site',size=22)
    text(262,1352,'Nucleotides',size=24)

    heading(910,774,'D','Traits')
    text(910,824,'Two continuous traits on the extant species tree',size=25,color=GREY)
    text(934,880,'Trait x',size=25);embed('trait-x.svg',910,892,430,210,'Dx')
    text(934,1123,'Trait y',size=25);embed('trait-y.svg',910,1135,430,210,'Dy')
    embed('scatter.svg',1335,865,385,475,'Dscatter')
    # Both branch maps and the scatter use one fixed range.
    from phylustrator.color import colormap, to_hex
    sample=colormap('viridis')
    for k in range(120):
        element('rect',svg,x=1120+k*1.2,y=1364,width=1.25,height=12,
                fill=to_hex(sample(k/119)))
    text(934,1375,'Trait value',size=22)
    text(1108,1376,str(limits[0]),size=22,anchor='end')
    text(1274,1376,str(limits[1]),size=22)
    text(1335,1375,'Each point: one extant species',size=22,color=GREY)
    svgpath=out/'ZOMBI2-Figure-1-revised.svg'
    ET.ElementTree(svg).write(svgpath,encoding='unicode',xml_declaration=True)
    converter = shutil.which('rsvg-convert')
    if converter is None:
        raise RuntimeError('Install librsvg and put rsvg-convert on PATH.')
    subprocess.run([converter,'-f','pdf','-w','680.315','-o',str(out/'ZOMBI2-Figure-1-revised.pdf'),str(svgpath)],check=True)
    subprocess.run([converter,'-w','3200','-o',str(out/'ZOMBI2-Figure-1-revised.png'),str(svgpath)],check=True)
    pdf_output=ROOT/'output/pdf/ZOMBI2-Figure-1-revised.pdf'
    pdf_output.parent.mkdir(parents=True,exist_ok=True)
    shutil.copyfile(out/'ZOMBI2-Figure-1-revised.pdf',pdf_output)
    hashes={str(f.relative_to(data)):hashlib.sha256(f.read_bytes()).hexdigest() for f in data.rglob('*') if f.is_file()}
    metadata={'archived_species_genomes_sequences_version':'0.22.0','archived_seeds':{'species':56,'genomes':5,'sequences':7},'trait_simulation_version':zombi2.__version__,'trait_seed':1,'trait_increment_correlation':.9,'trait_colour_limits':limits,'phylustrator_version':ph.__version__,'gene_family_id':'0','displayed_family_label':'1','family_labels':'One-based ancestral positions; archived identifiers are zero-based.','extant_tips':30,'extinct_tips':16,'alignment_sites':60,'inputs_sha256':hashes}
    (out/'provenance.json').write_text(json.dumps(metadata,indent=2)+'\n')
    print(json.dumps({'output':str(out),'extant':len(ext.leaves),'extinct':len(extinct_names),'family':'0','all_single_copy':True,'trait_limits':limits},indent=2))


if __name__=='__main__':main()
```
