## Supplementary material for "ZOMBI2: simulating dependent evolution across species, genomes, sequences and traits": figure1_sequences_revision.py

```
"""Reproduce the approved sequence illustration in Figure 1 using ZOMBI2 0.64.1."""
from pathlib import Path
from dataclasses import replace
import argparse
import hashlib
import json
import re
import subprocess
import sys
import xml.etree.ElementTree as ET

parser = argparse.ArgumentParser(description=__doc__)
parser.add_argument('--source-root', type=Path, help='A checkout of ZOMBI2 0.64.1')
args = parser.parse_args()
if args.source_root:
    sys.path.insert(0, str(args.source_root.resolve()))
import phylustrator as ph
import zombi2
from zombi2.genomes import read_run
from zombi2.sequences import simulate_sequences
from zombi2.sequences.substitution_models import jc69
from zombi2.params import PerSite
from zombi2.params.conditioned import DriverTrajectory

PAPER = Path(__file__).resolve().parents[1]
HERE = PAPER / 'figure-review/figure1-2026-11-26'
BASE = PAPER / 'figure-review/figure1-2026-11-08'
NS = 'http://www.w3.org/2000/svg'
ET.register_namespace('', NS)


def elem(tag, parent, text=None, **attrs):
    e = ET.SubElement(parent, '{'+NS+'}'+tag,
                      {k.replace('_', '-'): str(v) for k, v in attrs.items()})
    if text is not None:
        e.text = text
    return e


def clades(tree):
    def descend(n):
        if n.is_leaf:
            return frozenset([n.name])
        group = frozenset().union(*(descend(c) for c in n.children))
        found.add(group)
        return group
    found = set()
    descend(tree.root)
    return found


def render(svg, width):
    import shutil
    converter = shutil.which('rsvg-convert')
    if converter is None:
        raise RuntimeError('rsvg-convert is required for PNG and PDF export')
    for suffix, args in [('.png', ['-w', str(width)]), ('.pdf', ['-f', 'pdf'])]:
        subprocess.run([converter, *args, '-o', str(svg.with_suffix(suffix)), str(svg)], check=True)


class BasalBranchDriver:
    """An explicit illustrative rate multiplier on the two basal extant paths."""
    def __init__(self, branches):
        self.branches = frozenset(branches)

    def as_driver_trajectory(self, tree, *, step=None):
        return DriverTrajectory({i: [(n.birth_time, 'basal' if i in self.branches else 'baseline')]
                                 for i, n in tree.nodes.items()})


def main():
    HERE.mkdir(parents=True, exist_ok=True)
    assert zombi2.__version__ == '0.64.1', 'This archived illustration requires ZOMBI2 0.64.1'
    params = dict(length=60, divergence=0.5, insertion=0.02, deletion=0.02,
                  insertion_extent=2.0, deletion_extent=2.0, seed=7)
    genome_path = HERE / 'data/source-run'
    genomes = read_run(genome_path)
    extant = genomes.gene_trees[0].extant
    tree = genomes.complete_tree
    basal_paths = []
    for child in extant.children:
        path = []
        i = child.species
        while i != extant.species:
            path.append(i)
            i = tree.nodes[i].parent
            assert i is not None
        basal_paths.append(path)
    basal_branches = set().union(*map(set, basal_paths))
    height = max(n.end_time for n in tree.nodes.values()) - min(n.birth_time for n in tree.nodes.values())
    base_rate = params['divergence']/height
    driver = BasalBranchDriver(basal_branches)
    rate = PerSite(base_rate).scaled_by(driver, {'baseline':1.0, 'basal':3.0})
    simulation_params = {k:v for k,v in params.items() if k != 'divergence'}
    result = simulate_sequences(genomes, model=jc69(), substitution=rate, **simulation_params)
    result.write(HERE/'simulation', outputs=('alignments', 'phylograms', 'summary'))
    seqs = result.alignments[0]
    assert len(seqs) == 30
    assert len({len(s) for s in seqs.values()}) == 1
    assert all(set(s) <= set('ACGT-') for s in seqs.values())
    columns = len(next(iter(seqs.values())))
    gap_cells = sum(s.count('-') for s in seqs.values())
    assert gap_cells > 0

    gene = ph.trees.read(str(HERE/'simulation/phylograms/phylogram_fam0_extant.nwk'))
    original = ph.trees.read(str(BASE/'data/sequences/phylograms/phylogram_fam0_extant.nwk'))
    for tree in [gene, original]:
        for node in tree.leaves:
            node.name = node.name.split('_g')[0]
    assert clades(gene) == clades(original)
    baseline = simulate_sequences(genomes, model=jc69(), **params)
    baseline_path = HERE/'baseline_fam0_extant.nwk'
    baseline_path.write_text(baseline.phylograms[0]['extant'])
    previous = ph.trees.read(str(baseline_path))
    # The two displayed basal edges must be exactly threefold, apart from Newick rounding.
    basal_checks = []
    for new, old in zip(gene.root.children, previous.root.children):
        ratio = new.length/old.length
        assert abs(ratio - 3.0) < 1e-5, ratio
        basal_checks.append({'node':new.name, 'old_length':old.length, 'new_length':new.length, 'ratio':ratio})
    seqs = {name.split('_g')[0]: seq for name, seq in seqs.items()}
    assert set(seqs) == {n.name for n in gene.leaves}
    aln = ph.genomes.Alignment(rows=list(seqs), seqs=seqs)
    palette = {'A':'#3a923a', 'C':'#3a6ea5', 'G':'#e0a327', 'T':'#c1443c', '-':'#d1d7dc'}
    style = ph.Style(width=810, height=440, margin_left=24, margin_right=24,
                     margin_top=40, margin_bottom=18, branch_width=2.6, font_size=26)
    tree_fig = ph.trees.plot(gene, style=style)
    ph.beside(tree_fig, ph.genomes.alignment(aln, palette=palette, letters=False, legend=False),
              width=810, height=435, tree_fraction=.23, gap=22, pad=12).save(str(HERE/'sequences.svg'))
    geo = tree_fig.with_size(round(810*.23), 435).geometry()
    scale_width = geo.px(.1)-geo.px(0.)
    fragment = ET.parse(HERE/'sequences.svg').getroot()
    ids = {n.attrib['id'] for n in fragment.iter() if 'id' in n.attrib}
    fragment_text = ET.tostring(fragment, encoding='unicode')
    for old in sorted(ids, key=len, reverse=True):
        fragment_text = fragment_text.replace(f'id="{old}"',f'id="Cnew_{old}"').replace(f'url(#{old})',f'url(#Cnew_{old})').replace(f'href="#{old}"',f'href="#Cnew_{old}"')
    fragment = ET.fromstring(fragment_text)
    for n in fragment.iter():
        if n.tag == '{'+NS+'}text':
            n.set('font-size', '22')

    full = ET.parse(BASE/'ZOMBI2-Figure-1-revised.svg').getroot()
    for child in list(full):
        if child.tag == '{'+NS+'}text' and child.text == 'Genomes (ordered level)':
            child.text = 'Genomes (gene order)'
        if child.tag == '{'+NS+'}svg' and child.attrib.get('x') == '40' and child.attrib.get('y') == '868':
            full.remove(child)
        elif child.tag == '{'+NS+'}text' and child.attrib.get('x') == '40' and child.attrib.get('y') == '824':
            child.text = f'Gene tree and {columns}-column DNA alignment for family 1'
        elif child.tag == '{'+NS+'}line' and child.attrib.get('y1') == '1318' and child.attrib.get('x1') == '64':
            child.set('x2', str(64+scale_width))
        elif child.tag == '{'+NS+'}line' and child.attrib.get('y1') == '1314' and child.attrib.get('x1') != '64':
            child.set('x1', str(64+scale_width)); child.set('x2', str(64+scale_width))
    fragment.attrib.update(x='40', y='868', width='810', height='435')
    full.append(fragment)
    full_path = HERE/'ZOMBI2-Figure-1-proposed.svg'
    ET.ElementTree(full).write(full_path, encoding='unicode', xml_declaration=True)
    render(full_path, 3200)

    # A close view makes the panel reviewable at normal chat width.
    panel = ET.Element('{'+NS+'}svg', viewBox='30 745 870 640', width='1088', height='800',
                       attrib={'font-family':'Helvetica, Arial, sans-serif'})
    elem('rect', panel, x=30, y=745, width=870, height=640, fill='white')
    for child in list(full):
        if child.tag == '{'+NS+'}svg':
            if child.attrib.get('x') == '40' and child.attrib.get('y') == '868':
                panel.append(ET.fromstring(ET.tostring(child)))
        elif child.tag in {'{'+NS+'}text','{'+NS+'}line','{'+NS+'}rect'}:
            x = float(child.attrib.get('x', child.attrib.get('x1', '9999')))
            y = float(child.attrib.get('y', child.attrib.get('y1', '-1')))
            if x < 900 and y >= 745:
                panel.append(ET.fromstring(ET.tostring(child)))
    panel_path = HERE/'Figure-1C-proposed.svg'
    ET.ElementTree(panel).write(panel_path, encoding='unicode', xml_declaration=True)
    render(panel_path, 1600)
    # Keep original panel for a fair, identically framed comparison.
    before = ET.parse(BASE/'ZOMBI2-Figure-1-revised.svg').getroot()
    before.set('viewBox', '30 745 870 640'); before.set('width','1088'); before.set('height','800')
    before_path = HERE/'Figure-1C-current.svg'
    ET.ElementTree(before).write(before_path, encoding='unicode', xml_declaration=True)
    render(before_path, 1600)
    metadata = {'status':'approved illustrative sequence simulation', 'zombi2':zombi2.__version__,
                'phylustrator':ph.__version__,
                'parameters':{'baseline_divergence':params['divergence'], **simulation_params}, 'model':'JC69',
                'displayed_family':1, 'archived_family_id':0, 'tips':len(seqs),
                'alignment_columns':columns, 'gap_cells':gap_cells,
                'gene_tree_topology_preserved':True,
                'basal_branch_multiplier':3.0, 'baseline_substitution_rate':base_rate,
                'basal_species_paths':basal_paths, 'basal_branch_checks':basal_checks,
                'genome_events_sha256':hashlib.sha256((genome_path/'genomes/genome_events.tsv').read_bytes()).hexdigest(),
                'caption_C':f'(C) The gene tree and {columns}-column DNA alignment for family 1, which is single-copy in all 30 extant species. Sequences were simulated with a threefold rate multiplier on the two basal branches to illustrate between-clade divergence. Branch lengths represent expected substitutions per site; colours identify nucleotides, and grey cells indicate alignment gaps.'}
    (HERE/'provenance.json').write_text(json.dumps(metadata, indent=2)+'\n')
    checks = {'two_basal_branches_threefold':True, 'gene_tree_topology_preserved':True,
              'same_30_tip_labels':True, 'gap_legend_removed':True,
              'alignment_rows':len(seqs), 'alignment_columns':columns}
    (HERE/'verification.json').write_text(json.dumps(checks, indent=2)+'\n')
    print(json.dumps(metadata, indent=2))


if __name__ == '__main__':
    main()
```
