## Supplementary material for "ZOMBI2: simulating dependent evolution across species, genomes, sequences and traits": figure2_from_manual.py

```
"""Compose a compact Figure 2 from the chapter 8 vector artwork.

Reuse the existing geometry rather than redraw diagrams. Replace labels in
the execution schematic for consistent, legible journal typography, and move
manual-specific explanatory notes into the proposed caption.
"""
from pathlib import Path
import argparse, hashlib, json, re, shutil, subprocess
import xml.etree.ElementTree as ET

ROOT=Path(__file__).resolve().parents[1]
NS='http://www.w3.org/2000/svg'
ET.register_namespace('',NS)


def element(tag,parent=None,text=None,**attributes):
    e=ET.Element('{'+NS+'}'+tag,{k.replace('_','-'):str(v) for k,v in attributes.items()})
    if text is not None:e.text=text
    if parent is not None:parent.append(e)
    return e


def label(parent,x,y,text,size=18.5,anchor='middle',weight='normal',fill='#202428'):
    return element('text',parent,text=text,x=x,y=y,font_size=size,text_anchor=anchor,
                   font_family='Helvetica, Arial, sans-serif',font_weight=weight,fill=fill)


def prefix_ids(svg,prefix):
    text=ET.tostring(svg,encoding='unicode')
    ids=re.findall(r'\bid="([^"]+)"',text)
    for key in sorted(set(ids),key=len,reverse=True):
        text=text.replace(f'id="{key}"',f'id="{prefix}_{key}"')
        text=text.replace(f'url(#{key})',f'url(#{prefix}_{key})')
        text=text.replace(f'href="#{key}"',f'href="#{prefix}_{key}"')
    return ET.fromstring(text)


def main():
    p=argparse.ArgumentParser();p.add_argument('--source-root',type=Path,required=True)
    a=p.parse_args()
    out=ROOT/'figure-review/figure2-2026-11-14';original=out/'source'
    original.mkdir(parents=True,exist_ok=True)
    for name in ['execution.svg','joining_map.svg']:
        dest=original/name
        if not dest.exists():shutil.copyfile(a.source_root/'manual/book/figures'/name,dest)

    execution=ET.parse(original/'execution.svg').getroot()
    # Remove outlined labels while retaining every frame, node, arrow and driver dot.
    for parent in execution.iter():
        for child in list(parent):
            if child.attrib.get('id','').startswith('text_'):parent.remove(child)
    for x,title in [(141.12,'Independent'),(421.92,'Conditioned'),(702.72,'Joint')]:
        element('rect',execution,x=x-115,y=23,width=230,height=30,fill='white')
        label(execution,x,45,title,size=20,weight='bold')
        label(execution,x,114,'level 1',size=22)
        label(execution,x,215,'level 2',size=22)
    for x,lines in [(141.12,['Sequential runs','No parameter connection']),
                    (421.92,['Driver simulated first','Target uses its history']),
                    (702.72,['Simulated together','In one run'])]:
        for y,text in zip([307,333],lines):label(execution,x,y,text)
    execution=prefix_ids(execution,'execution')
    execution.set('x','20');execution.set('y','65')
    execution.set('width','800');execution.set('height',str(800*360/843.84))

    joint=ET.parse(original/'joining_map.svg').getroot()
    for parent in joint.iter():
        for child in list(parent):
            if child.tag.endswith('style') or child.attrib.get('class')=='note':parent.remove(child)
    joint.set('font-family','Helvetica, Arial, sans-serif')
    for node in joint.iter():
        if node.attrib.get('class')=='lbl':
            node.set('font-size','20');node.set('font-weight','400')
    joint.set('viewBox','-6 18 418 306')
    joint=prefix_ids(joint,'joint')
    joint.set('x','840');joint.set('y','70');joint.set('width','380')
    joint.set('height',str(380*306/418))

    svg=element('svg',viewBox='0 0 1240 470',width='180mm',height=str(180*470/1240)+'mm')
    element('title',svg,text='Dependent simulations in ZOMBI2')
    element('desc',svg,text='Panel A compares independent, conditioned and joint execution. Panel B maps the pairs of evolutionary levels that can be simulated jointly. The geometry is reused from manual Figures 8.2 and 8.5.')
    element('rect',svg,x=0,y=0,width=1240,height=470,fill='white')
    label(svg,25,34,'A',size=27,anchor='start',weight='bold')
    label(svg,61,34,'Simulation workflow',size=25,anchor='start',weight='bold')
    label(svg,845,34,'B',size=27,anchor='start',weight='bold')
    label(svg,880,34,'Joint simulation pairs',size=25,anchor='start',weight='bold')
    svg.append(execution);svg.append(joint)
    element('line',svg,x1=829,y1=55,x2=829,y2=451,stroke='#d8dde0',stroke_width=1)
    label(svg,850,391,'Double arrows: joint simulation',size=18.5,anchor='start')
    label(svg,850,416,'Loops: two parts of one level',size=18.5,anchor='start')

    path=out/'ZOMBI2-Figure-2.svg'
    ET.ElementTree(svg).write(path,encoding='unicode',xml_declaration=True)
    converter=shutil.which('rsvg-convert')
    if converter is None:
        raise RuntimeError('Install librsvg and put rsvg-convert on PATH.')
    pdf=ROOT/'output/pdf/ZOMBI2-Figure-2.pdf';pdf.parent.mkdir(parents=True,exist_ok=True)
    subprocess.run([converter,'-f','pdf','-o',str(pdf),str(path)],check=True)
    png=out/'ZOMBI2-Figure-2.png'
    subprocess.run([converter,'-w','3200','-o',str(png),str(path)],check=True)
    for src,ext in [(path,'svg'),(pdf,'pdf'),(png,'png')]:
        shutil.copyfile(src,ROOT/'figures'/('dependencies.'+ext))
    metadata={'status':'approved for manuscript insertion','manual_figures':['8.2','8.5'],
              'source_hashes':{f.name:hashlib.sha256(f.read_bytes()).hexdigest() for f in original.iterdir()},
              'adaptations':['Composed two existing diagrams as one figure.',
                  'Original node, edge, marker and frame geometry retained.',
                  'Workflow labels changed to editable Helvetica and shortened.',
                  'Joint-map labels set in Helvetica; manual footer notes replaced by figure keys.'],
              'width_mm':180,'height_mm':180*470/1240,'vector_only':True}
    (out/'provenance.json').write_text(json.dumps(metadata,indent=2)+'\n')
    print(json.dumps({'svg':str(path),'pdf':str(pdf),'width_mm':180,'height_mm':metadata['height_mm']},indent=2))


if __name__=='__main__':main()
```
