## Supplementary material for "ZOMBI2: simulating dependent evolution across species, genomes, sequences and traits": figure5_label_revision.py

```
"""Render the Figure 5 heading correction while preserving the archived plot."""
from pathlib import Path
import base64
import hashlib
import json
import subprocess
import xml.etree.ElementTree as ET

ROOT = Path(__file__).resolve().parents[1]
ARCHIVE = ROOT / 'figure-review/figure5-2026-11-26'
NS = 'http://www.w3.org/2000/svg'
ET.register_namespace('', NS)


def main():
    source = ARCHIVE / 'transfers-before.png'
    raw = source.read_bytes()
    svg = ET.Element('{'+NS+'}svg', width='3040', height='4903', viewBox='0 0 3040 4903')
    ET.SubElement(svg, '{'+NS+'}title').text = 'Habitat inference from simulated and inferred transfers'
    ET.SubElement(svg, '{'+NS+'}desc').text = 'The archived Figure 5 with the panel D heading clarified as Simulated transfers. Trees, counts and all other plotted content are preserved.'
    ET.SubElement(svg, '{'+NS+'}image', x='0', y='0', width='3040', height='4903',
                  href='data:image/png;base64,'+base64.b64encode(raw).decode())
    ET.SubElement(svg, '{'+NS+'}rect', x='2250', y='1240', width='710', height='80', fill='white')
    text = ET.SubElement(svg, '{'+NS+'}text', x='2583.5', y='1302',
                         attrib={'font-family':'DejaVu Sans', 'font-size':'60',
                                 'text-anchor':'middle', 'fill':'#1a1a1a'})
    text.text = 'Simulated transfers'
    path = ROOT / 'figures/transfers.svg'
    ET.ElementTree(svg).write(path, encoding='unicode', xml_declaration=True)
    subprocess.run(['rsvg-convert', '-w', '3040', '-o', str(ROOT/'figures/transfers.png'), str(path)],check=True)
    # Check that the native heading correction leaves every other pixel unchanged.
    from PIL import Image, ImageChops
    old = Image.open(source).convert('RGB')
    new = Image.open(ROOT/'figures/transfers.png').convert('RGB')
    assert old.size == new.size == (3040,4903)
    changed = ImageChops.difference(old,new).getbbox()
    assert changed and changed[0]>=2250 and changed[1]>=1240 and changed[2]<=2960 and changed[3]<=1320,changed
    record = {'heading':'Simulated transfers','changed_pixel_bounds':changed,
              'all_other_pixels_identical':True,'dimensions':old.size,
              'source_sha256':hashlib.sha256(raw).hexdigest(),
              'output_sha256':hashlib.sha256((ROOT/'figures/transfers.png').read_bytes()).hexdigest()}
    (ARCHIVE/'verification.json').write_text(json.dumps(record,indent=2)+'\n')
    print(json.dumps(record))


if __name__ == '__main__':
    main()
```
