## Supplementary material for "ZOMBI2: simulating dependent evolution across species, genomes, sequences and traits": figure6_label_revision.py

```
"""Correct Figure 6's title and fit-count footer, preserving all plot pixels."""
from pathlib import Path
import base64
import hashlib
import json
import subprocess
import xml.etree.ElementTree as ET

ROOT = Path(__file__).resolve().parents[1]
ARCHIVE = ROOT / "figure-review/figure6-2026-11-26"
OLD = "What a default BiSSE fit reports"
NEW = "BiSSE rejection rates"
FOOTER_OLD = "2,965 BiSSE fits (diversitree)"
FOOTER_NEW = "2,947 estimable BiSSE fits (diversitree)"


def main():
    original_svg = (ARCHIVE / "casestudy_bisse-before.svg").read_text()
    assert original_svg.count(OLD) == 1
    assert original_svg.count(FOOTER_OLD) == 1
    revised_svg = original_svg.replace(OLD, NEW).replace(FOOTER_OLD, FOOTER_NEW)
    svg_path = ROOT / "figures/casestudy_bisse.svg"
    svg_path.write_text(revised_svg)
    subprocess.run(["rsvg-convert", "-f", "pdf", "-w", "680.315",
                    "-o", str(ROOT / "figures/casestudy_bisse.pdf"), str(svg_path)], check=True)
    # The submission PNG is preserved except for the native SVG title overlay.
    # The editable canonical SVG above retains all of its vector plot elements.
    raw = (ARCHIVE / "casestudy_bisse-before.png").read_bytes()
    ns = "http://www.w3.org/2000/svg"
    ET.register_namespace("", ns)
    wrapper = ET.Element("{"+ns+"}svg", width="3195", height="1077", viewBox="0 0 3195 1077")
    ET.SubElement(wrapper, "{"+ns+"}image", width="3195", height="1077",
                  href="data:image/png;base64,"+base64.b64encode(raw).decode())
    ET.SubElement(wrapper, "{"+ns+"}rect", x="1340", y="0", width="850", height="65", fill="white")
    title = ET.SubElement(wrapper, "{"+ns+"}text", x="1353", y="49",
                          attrib={"font-family": "DejaVu Sans", "font-size": "50", "fill": "#1a1a1a"})
    title.text = NEW
    # Only the footer is redrawn; every data mark and interval stays unchanged.
    ET.SubElement(wrapper, "{"+ns+"}rect", x="0", y="1038", width="3195", height="39", fill="white")
    footer_source = next(n for n in ET.fromstring(revised_svg).iter()
                         if n.text and FOOTER_NEW in n.text)
    footer = ET.SubElement(wrapper, "{"+ns+"}text", x="12", y="1058.7",
                           attrib={"font-family": "Helvetica, Arial, DejaVu Sans, sans-serif",
                                   "font-size": "27.77", "fill": "#8a8a8a"})
    footer.text = footer_source.text
    wrapper_path = ARCHIVE / "png-title-overlay.svg"
    ET.ElementTree(wrapper).write(wrapper_path, encoding="unicode", xml_declaration=True)
    output = ROOT / "figures/casestudy_bisse.png"
    subprocess.run(["rsvg-convert", "-w", "3195", "-h", "1077", "-o", str(output), str(wrapper_path)], check=True)
    from PIL import Image, ImageChops
    old = Image.open(ARCHIVE / "casestudy_bisse-before.png").convert("RGB")
    new = Image.open(output).convert("RGB")
    assert old.size == new.size == (3195, 1077)
    changed = ImageChops.difference(old, new).getbbox()
    difference = ImageChops.difference(old, new)
    difference.paste((0, 0, 0), (1340, 0, 2190, 65))
    difference.paste((0, 0, 0), (0, 1038, 3195, 1077))
    assert difference.getbbox() is None, difference.getbbox()
    record = {"title": NEW, "footer_fit_count": 2947, "changed_pixel_bounds": changed,
              "all_plot_png_pixels_identical": True,
              "canonical_svg_only_title_and_footer_text_changed": revised_svg.replace(NEW, OLD).replace(FOOTER_NEW, FOOTER_OLD) == original_svg,
              "dimensions": old.size, "source_png_sha256": hashlib.sha256(raw).hexdigest(),
              "revised_png_sha256": hashlib.sha256(output.read_bytes()).hexdigest(),
              "scope_note": "Metadata only: 1,800 joint runs and the original simulation version are unchanged. No data or fitted results were recalculated."}
    (ARCHIVE / "verification.json").write_text(json.dumps(record, indent=2)+"\n")
    print(json.dumps(record))


if __name__ == "__main__":
    main()
```
