## Supplementary material for "ZOMBI2: simulating dependent evolution across species, genomes, sequences and traits": package_data.py

```
"""Build Supplementary Data S1 with a file-hash manifest and integrity checks."""
from pathlib import Path
import argparse
import hashlib,json,zipfile
ROOT=Path(__file__).resolve().parents[1]
def main():
 parser=argparse.ArgumentParser(description=__doc__)
 parser.add_argument('--output',type=Path,default=ROOT/'output/ZOMBI2-Supplementary-Data-S1.zip',help='Use a separate output path for a review archive.')
 args=parser.parse_args()
 summary=json.loads((ROOT/'results/pagel/summary.json').read_text())
 assert set(summary)=={'original','equal5','equal12'},'Sensitivity fitting must finish before packaging'
 assert json.loads((ROOT/'results/pagel/input-audit.json').read_text())['status']=='pass'
 entries={'README.md':(ROOT/'reproducibility/README.md').read_bytes()}
 for directory in ['reproducibility','results','supplementary']:
  for p in (ROOT/directory).rglob('*'):
   if not p.is_file():continue
   rel=p.relative_to(ROOT)
   if '__pycache__' in rel.parts or 'checkpoints' in rel.parts:continue
   if p.name=='REPORT.md' and 'historical' in rel.parts:continue
   if p.name=='restart-record.json' or p.suffix not in {'.py','.R','.json','.tsv','.txt','.md','.tex','.pdf','.png','.nwk','.uTs','.uml_rec','.slurm'}:continue
   if directory=='supplementary' and p.name=='main.pdf':continue
   entries[str(rel)]=p.read_bytes()
 for name in ['fig1_levels.svg','fig1_levels.pdf','fig1_levels.png','dependencies.svg','dependencies.pdf','dependencies.png','gene_drives_trait.png','module_drives_motility.png','transfers.png','transfers.svg','casestudy_bisse.png','casestudy_bisse.svg','casestudy_bisse.pdf','feedback-revised.png','performance-v0.54.0.png','performance-v0.54.0.pdf','performance-v0.64.2.png','performance-v0.64.2.pdf','performance-v0.64.2.svg','feedback-sensitivity.png','feedback-sensitivity.pdf']:
  p=ROOT/'figures'/name;entries[str(p.relative_to(ROOT))]=p.read_bytes()
 for name in ['source/execution.svg','source/joining_map.svg','caption.txt','provenance.json','verification.json']:
  p=ROOT/'figure-review/figure2-2026-11-14'/name
  entries[str(p.relative_to(ROOT))]=p.read_bytes()
 for p in (ROOT/'figure-review/figure1-2026-11-08').rglob('*'):
  if p.is_file():entries[str(p.relative_to(ROOT))]=p.read_bytes()
 for p in (ROOT/'figure-review/figure1-2026-11-26').rglob('*'):
  if p.is_file() and '__pycache__' not in p.parts:entries[str(p.relative_to(ROOT))]=p.read_bytes()
 for p in (ROOT/'figure-review/figure5-2026-11-26').rglob('*'):
  if p.is_file():entries[str(p.relative_to(ROOT))]=p.read_bytes()
 for p in (ROOT/'figure-review/figure6-2026-11-26').rglob('*'):
  if p.is_file():entries[str(p.relative_to(ROOT))]=p.read_bytes()
 for name in ['panel_a.png','panel_b.png','panel_d.png']:
  p=ROOT/'figures/feedback-panels'/name;entries[str(p.relative_to(ROOT))]=p.read_bytes()
 for p in (ROOT/'figure-review/figure7-2026-11-14').rglob('*'):
  if p.is_file():entries[str(p.relative_to(ROOT))]=p.read_bytes()
 manifest=''.join(hashlib.sha256(data).hexdigest()+'  '+name+'\n' for name,data in sorted(entries.items()))
 entries['MANIFEST-SHA256.txt']=manifest.encode()
 out=args.output;out.parent.mkdir(parents=True,exist_ok=True)
 with zipfile.ZipFile(out,'w',compression=zipfile.ZIP_DEFLATED,compresslevel=9) as z:
  for name,data in sorted(entries.items()):
   info=zipfile.ZipInfo(name,date_time=(2026,11,22,0,0,0));info.compress_type=zipfile.ZIP_DEFLATED;info.external_attr=0o644<<16
   z.writestr(info,data,compress_type=zipfile.ZIP_DEFLATED,compresslevel=9)
 with zipfile.ZipFile(out) as z:
  assert z.testzip() is None
  for name,data in entries.items():assert z.read(name)==data
 print({'archive':str(out),'files':len(entries),'bytes':out.stat().st_size,'sha256':hashlib.sha256(out.read_bytes()).hexdigest(),'integrity':'pass'})
if __name__=='__main__':main()
```
