## Supplementary material for "ZOMBI2: simulating dependent evolution across species, genomes, sequences and traits": audit_inputs.py

```
"""Check paired trees, dataset completeness and archived fit testability."""
from pathlib import Path
import csv,json,math
ROOT=Path(__file__).resolve().parents[2];D=ROOT/'results/pagel'
def read(p):
 with p.open() as f:return list(csv.DictReader(f,delimiter='\t'))
def main():
 arms=['feedback','trait2gen','gen2trait','null'];variants=['original','equal5','equal12'];total=0
 for seed in range(1,151):
  trees=[]
  for v in variants:
   for a in arms:
    base=D/v/'data';rows=read(base/'states'/f'{a}_r{seed:03d}.tsv')
    assert len(rows)==150 and len({r['tip'] for r in rows})==150,(v,a,seed)
    assert all(int(r['genes'])>=0 and r['habitat'] in ['free-living','parasitic'] and r['A'] in ['present','absent'] for r in rows)
    trees.append((base/'trees'/f'{a}_r{seed:03d}.nwk').read_text())
    total+=1
  assert len(set(trees))==1,('unmatched species trees',seed)
 old=read(D/'original-archived-pagel-fits.tsv');checked=0
 for r in old:
  rows=read(D/'original/data/states'/f"{r['arm']}_r{int(r['rep']):03d}.tsv")
  varying=len({x['habitat'] for x in rows})>1 and len({x[r['pair']] for x in rows})>1
  assert (r['note']!='invariant')==varying,('archived testability mismatch',r)
  checked+=1
 out={'datasets':total,'tips_per_dataset':150,'matched_tree_sets':150,'datasets_per_tree':12,'archived_testability_records_checked':checked,'status':'pass'}
 (D/'input-audit.json').write_text(json.dumps(out,indent=2));print(out)
if __name__=='__main__':main()
```
