## Supplementary material for "ZOMBI2: simulating dependent evolution across species, genomes, sequences and traits": experiment.py

```
#!/usr/bin/env python3
"""A gene family and a habitat that shape each other: the runs behind the paper's
correlated-evolution example.

Four experiments on matched seeds, 150 replicates each, 150 extant tips. The two
connections: the habitat multiplies the loss rate of every gene family (5x in the
parasitic habitat), and the absence of family A multiplies the rate of switching to
the parasitic habitat (12x). The experiments switch each connection on or off:

  feedback    both connections on
  trait2gen   only connection 1: the habitat drives the loss rate
  gen2trait   only connection 2: family A drives the switch rate
  null        no connections (both factors are 1)

Every replicate also carries a control character from an INDEPENDENT genome run on the
same tree: one family under plain loss and transfer, connected to nothing, so any signal
Pagel's test finds on it is an artifact of the tree or the method.

Each replicate writes
  data/trees/{arm}_r{rep:03d}.nwk   the extant tree
  data/states/{arm}_r{rep:03d}.tsv  tip, habitat, A presence, control presence, gene number

    python experiment.py
"""

from __future__ import annotations

import csv
import json
import os
import platform
import time

import zombi2
from zombi2 import joint, traits
from zombi2.genomes import family, genome as genome_spec, simulate_genomes_family
from zombi2.params import PerCopy, PerLineage
from zombi2.species import simulate_species_tree

HERE = os.path.dirname(os.path.abspath(__file__))
TREES = os.path.join(HERE, "data", "trees")
STATES = os.path.join(HERE, "data", "states")

# --------------------------------------------------------------------------- design
N_REPS = 150
N_EXTANT = 150
LOSS_BASE = 0.25            # per copy; the habitat multiplies it in the parasitic habitat
LOSS_FACTOR = 5.0
SWITCH_BASE = 0.08          # free-living -> parasitic; the absence of A multiplies it
SWITCH_FACTOR = 12.0
SWITCH_BACK = 0.10          # parasitic -> free-living, constant
ARMS = {"feedback": (LOSS_FACTOR, SWITCH_FACTOR),
        "trait2gen": (LOSS_FACTOR, 1.0),
        "gen2trait": (1.0, SWITCH_FACTOR),
        "null": (1.0, 1.0)}
CTRL_SEED_OFFSET = 1000     # the control run's seed, relative to the replicate's


def one(arm, L, S, seed):
    ct = simulate_species_tree(birth=1.0, n_extant=N_EXTANT, seed=seed).complete_tree
    r = joint.simulate(
        genome_spec(duplication=0.05, origination=8.0, initial_families=40,
                    loss=PerCopy(LOSS_BASE).scaled_by("trait", {"parasitic": L, "free-living": 1.0}),
                    families=[family("A")]),
        traits.discrete(states=["free-living", "parasitic"], start="free-living",
                        switch={"free-living->parasitic": PerLineage(SWITCH_BASE).scaled_by(
                                    "genomes:A", {"present": 1.0, "absent": S}),
                                "parasitic->free-living": SWITCH_BACK}),
        tree=ct, seed=seed)
    ctrl_run = simulate_genomes_family(ct, initial_families=1, duplication=0.0,
                                       origination=0.0, loss=0.2, transfer=0.25,
                                       families=[family("ctrl")],
                                       seed=seed + CTRL_SEED_OFFSET)
    lab = ct.labels()
    A = r.genome.family_names["A"]
    ctrl = ctrl_run.family_names["ctrl"]
    rows = []
    for n in sorted(ct.extant_leaves()):
        rows.append({"tip": lab[n],
                     "habitat": r.trait.values[lab[n]],
                     "A": "present" if r.genome.family_counts(n)[A] > 0 else "absent",
                     "ctrl": "present" if ctrl_run.family_counts(n)[ctrl] > 0 else "absent",
                     "genes": len(r.genome.genomes[lab[n]])})
    return r.species.extant_tree.to_newick(), rows


def main() -> int:
    os.makedirs(TREES, exist_ok=True)
    os.makedirs(STATES, exist_ok=True)
    t0 = time.time()
    for arm, (L, S) in ARMS.items():
        for rep in range(1, N_REPS + 1):
            nwk, rows = one(arm, L, S, rep)
            with open(os.path.join(TREES, f"{arm}_r{rep:03d}.nwk"), "w") as fh:
                fh.write(nwk + "\n")
            with open(os.path.join(STATES, f"{arm}_r{rep:03d}.tsv"), "w", newline="") as fh:
                w = csv.DictWriter(fh, fieldnames=["tip", "habitat", "A", "ctrl", "genes"],
                                   delimiter="\t")
                w.writeheader()
                w.writerows(rows)
        print(f"{arm}: {N_REPS} replicates", flush=True)
    manifest = {"zombi2": zombi2.__version__, "python": platform.python_version(),
                "elapsed_s": round(time.time() - t0, 1),
                "design": {"n_reps": N_REPS, "n_extant": N_EXTANT,
                           "loss_base": LOSS_BASE, "loss_factor": LOSS_FACTOR,
                           "switch_base": SWITCH_BASE, "switch_factor": SWITCH_FACTOR,
                           "switch_back": SWITCH_BACK, "arms": {a: list(v) for a, v in ARMS.items()}}}
    with open(os.path.join(HERE, "manifest.json"), "w") as fh:
        json.dump(manifest, fh, indent=1)
    print(f"done in {manifest['elapsed_s']}s")
    return 0


if __name__ == "__main__":
    raise SystemExit(main())
```
