## Supplementary material for "ZOMBI2: simulating dependent evolution across species, genomes, sequences and traits": fit_feedback.R

```
# PGLS on all three designs; Pagel fits for the equal-parameter sensitivity designs.
suppressPackageStartupMessages({library(phytools);library(ape);library(nlme);library(parallel)})
args<-commandArgs(trailingOnly=TRUE)
root<-normalizePath(args[1]); outdir<-file.path(root,"results","pagel")
variants<-c("original","equal5","equal12");arms<-c("feedback","trait2gen","gen2trait","null")
jobs<-expand.grid(variant=variants,arm=arms,rep=1:150,stringsAsFactors=FALSE)
one<-function(i){
 j<-jobs[i,];base<-file.path(outdir,j$variant,"data")
 tr<-read.tree(file.path(base,"trees",sprintf("%s_r%03d.nwk",j$arm,j$rep)))
 dat<-read.delim(file.path(base,"states",sprintf("%s_r%03d.tsv",j$arm,j$rep)))
 dat<-dat[match(tr$tip.label,dat$tip),];rownames(dat)<-dat$tip
 set.seed(20261031+i)
 psize<-NA_real_;size_note<-""
 if(length(unique(dat$habitat))<2)size_note<-"invariant_habitat"
 else if(any(dat$genes<=0))size_note<-"nonpositive_genome_size"
 else{
  dat$habitat<-factor(dat$habitat,levels=c("free-living","parasitic"))
  f<-tryCatch(gls(log(genes)~habitat,data=dat,correlation=corBrownian(phy=tr,form=~tip),method="REML"),error=function(e)e)
  if(inherits(f,"error"))size_note<-paste("fit-error",conditionMessage(f))
  else psize<-summary(f)$tTable["habitatparasitic","p-value"]
 }
 pp<-NA_real_;pn<-"archived_original"
 if(j$variant!="original"){
  x<-setNames(as.character(dat$habitat),dat$tip);y<-setNames(dat$A,dat$tip)
  if(length(unique(x))<2 ||length(unique(y))<2)pn<-"invariant"
  else{
   f<-tryCatch(fitPagel(tr,x,y),error=function(e)e)
   if(inherits(f,"error"))pn<-paste("fit-error",conditionMessage(f))
   else {pp<-f$P;pn<-""}
  }
 }
 data.frame(variant=j$variant,arm=j$arm,rep=j$rep,pgls_P=psize,pgls_note=size_note,pagel_P=pp,pagel_note=pn)
}
# Each design is saved separately, so interrupted fitting can resume.
for(v in variants){
 path<-file.path(outdir,paste0(v,"-new-fits.tsv"))
 if(file.exists(path)){cat("Retaining",path,"\n");next}
 ix<-which(jobs$variant==v)
 res<-mclapply(ix,one,mc.cores=8,mc.preschedule=FALSE)
 write.table(do.call(rbind,res),path,sep="\t",row.names=FALSE,quote=TRUE)
 cat("Saved",v,"\n");flush.console()
}
capture.output(sessionInfo(),file=file.path(outdir,"R-sessionInfo.txt"))
```
