## Supplementary material for "ZOMBI2: simulating dependent evolution across species, genomes, sequences and traits": fit_log1p.R

```
# Robustness check that retains simulated zero-size genomes with log(1 + genes).
suppressPackageStartupMessages({library(ape);library(nlme);library(parallel)})
args<-commandArgs(trailingOnly=TRUE);root<-normalizePath(args[1]);outdir<-file.path(root,'results','pagel')
jobs<-expand.grid(variant=c('original','equal5','equal12'),arm=c('feedback','trait2gen','gen2trait','null'),rep=1:150,stringsAsFactors=FALSE)
one<-function(i){
 j<-jobs[i,];base<-file.path(outdir,j$variant,'data')
 tr<-read.tree(file.path(base,'trees',sprintf('%s_r%03d.nwk',j$arm,j$rep)))
 dat<-read.delim(file.path(base,'states',sprintf('%s_r%03d.tsv',j$arm,j$rep)))
 dat<-dat[match(tr$tip.label,dat$tip),];rownames(dat)<-dat$tip
 p<-NA_real_;note<-''
 if(length(unique(dat$habitat))<2)note<-'invariant_habitat'
 else {
  stopifnot(all(dat$genes>=0));dat$habitat<-factor(dat$habitat,levels=c('free-living','parasitic'))
  fit<-tryCatch(gls(log1p(genes)~habitat,data=dat,correlation=corBrownian(phy=tr,form=~tip),method='REML'),error=function(e)e)
  if(inherits(fit,'error'))note<-paste('fit-error',conditionMessage(fit))
  else p<-summary(fit)$tTable['habitatparasitic','p-value']
 }
 data.frame(variant=j$variant,arm=j$arm,rep=j$rep,pgls_log1p_P=p,note=note)
}
res<-mclapply(seq_len(nrow(jobs)),one,mc.cores=2)
write.table(do.call(rbind,res),file.path(outdir,'log1p-fits.tsv'),sep='\t',row.names=FALSE,quote=TRUE)
cat('Saved',length(res),'zero-inclusive PGLS fits\n')
```
