## Supplementary material for "ZOMBI2: simulating dependent evolution across species, genomes, sequences and traits": generate_feedback.py

```
"""Regenerate original and equal-parameter feedback experiments on ZOMBI2 0.43.2."""
from pathlib import Path
from concurrent.futures import ProcessPoolExecutor
import csv,json,sys,time,hashlib,platform,os
SOURCE=os.environ.get("ZOMBI2_HISTORICAL_SOURCE")
if SOURCE:sys.path.insert(0,SOURCE)
import numpy as np
import zombi2
from zombi2 import joint,traits
from zombi2.genomes import family,genome,simulate_genomes_family
from zombi2.params import PerCopy,PerLineage
from zombi2.species import simulate_species_tree
ROOT=Path(__file__).resolve().parents[2]
OUT=ROOT/"results/pagel"
VARIANTS={"original":{"loss":.25,"duplication":.05,"origination":8.,"switch":.08,"back":.1,"L":5.,"S":12.},
          "equal5":{"loss":.1,"duplication":0.,"origination":4.,"switch":.1,"back":.1,"L":5.,"S":5.},
          "equal12":{"loss":.1,"duplication":0.,"origination":4.,"switch":.1,"back":.1,"L":12.,"S":12.}}
def one(seed):
 tree=simulate_species_tree(birth=1.,n_extant=150,seed=seed).complete_tree
 labels=tree.labels()
 ctrl=simulate_genomes_family(tree,initial_families=1,duplication=0.,origination=0.,loss=.2,transfer=.25,families=[family("ctrl")],seed=seed+1000)
 ctrl_id=ctrl.family_names["ctrl"]
 for variant,cfg in VARIANTS.items():
  for arm,L,S in (("feedback",cfg["L"],cfg["S"]),("trait2gen",cfg["L"],1.),("gen2trait",1.,cfg["S"]),("null",1.,1.)):
   path=OUT/variant/"data"
   (path/"trees").mkdir(parents=True,exist_ok=True);(path/"states").mkdir(exist_ok=True)
   target=path/"states"/f"{arm}_r{seed:03d}.tsv"
   if target.exists():continue
   r=joint.simulate(
    genome(duplication=cfg["duplication"],origination=cfg["origination"],initial_families=40,
           loss=PerCopy(cfg["loss"]).scaled_by("trait",{"parasitic":L,"free-living":1.}),families=[family("A")]),
    traits.discrete(states=["free-living","parasitic"],start="free-living",
     switch={"free-living->parasitic":PerLineage(cfg["switch"]).scaled_by("genomes:A",{"present":1.,"absent":S}),"parasitic->free-living":cfg["back"]}),
    tree=tree,seed=seed)
   fid=r.genome.family_names["A"]
   rows=[{"tip":labels[n],"habitat":r.trait.values[labels[n]],
      "A":"present" if r.genome.family_counts(n)[fid]>0 else "absent",
      "ctrl":"present" if ctrl.family_counts(n)[ctrl_id]>0 else "absent",
      "genes":len(r.genome.genomes[labels[n]])} for n in sorted(tree.extant_leaves())]
   (path/"trees"/f"{arm}_r{seed:03d}.nwk").write_text(r.species.extant_tree.to_newick()+"\n")
   with target.open("w",newline="") as f:
    w=csv.DictWriter(f,fieldnames=["tip","habitat","A","ctrl","genes"],delimiter="\t");w.writeheader();w.writerows(rows)
 return seed
if __name__=="__main__":
 assert zombi2.__version__=="0.43.2"
 OUT.mkdir(parents=True,exist_ok=True)
 start=time.time()
 with ProcessPoolExecutor(max_workers=6) as pool:
  for n,seed in enumerate(pool.map(one,range(1,151)),1):
   if n%10==0:print(f"Regenerated {n}/150 matched seeds",flush=True)
 files=sorted(OUT.glob("*/data/**/*.*"))
 (OUT/"manifest.json").write_text(json.dumps({"zombi2":zombi2.__version__,"source_commit":"957c15fd119e05ae98774a17d4e5df27f3b84f3a",
  "python":platform.python_version(),"numpy":np.__version__,"variants":VARIANTS,"seeds":list(range(1,151)),
  "elapsed_s":time.time()-start,"sha256":{str(f.relative_to(OUT)):hashlib.sha256(f.read_bytes()).hexdigest() for f in files}},indent=2))
 print("Generation complete",flush=True)
```
