## Supplementary material for "ZOMBI2: simulating dependent evolution across species, genomes, sequences and traits": plot_feedback.py

```
#!/usr/bin/env python3
"""The three-panel feedback figure, written to ``figures/feedback-revised.png``.

    python reproducibility/pagel/plot_feedback.py

Panel A is one replicate of the feedback experiment (seed 8), drawn radially with
Phylustrator: branches painted by habitat, arrowheads at the habitat switches, an inner
ring for the presence of family A and an outer ring for genome size. Panel B is the two
connections in the gallery's diagram language. Panel C shows rejection proportions
for Pagel's test and PGLS, using ``results/pagel/summary.json``. The former genome-size
boxplot panel was removed after author approval on 14 November 2026.

Needs Phylustrator (the plotting library built to read ZOMBI2's output) and, for panel B,
the repo's ``gallery/helpers.py``; run it from a repo checkout.
"""
from __future__ import annotations

import argparse
import json
import pathlib
import sys
import tempfile

import matplotlib

matplotlib.use("Agg")
import matplotlib.pyplot as plt
import numpy as np

import os
ROOT = pathlib.Path(__file__).resolve().parents[2]
sys.path.insert(0, str(ROOT / "reproducibility"))
from runtime import require_image, publish_file
HERE = ROOT / "results/pagel/original"
FIG = ROOT / "figures/feedback-panels"
if os.environ.get("ZOMBI2_HISTORICAL_SOURCE"):
    sys.path.insert(0, os.environ["ZOMBI2_HISTORICAL_SOURCE"])
if os.environ.get("ZOMBI2_GALLERY"):
    sys.path.insert(0, os.environ["ZOMBI2_GALLERY"])

PAL = {"free-living": "#C44E52", "parasitic": "#4C72B0"}
INK, MUTED, FAINT = "#1a1a1a", "#8a8a8a", "#c9c9c9"
EXPERIMENTS = [("feedback", "both\nconnections"), ("trait2gen", "connection 1"),
               ("gen2trait", "connection 2"), ("null", "no\nconnections")]
SEED_A = 8      # the replicate panel A shows

plt.rcParams.update({"font.size": 10, "axes.spines.top": False, "axes.spines.right": False,
                     "savefig.bbox": "tight"})


def panel_a(out: pathlib.Path) -> None:
    """One replicate of the feedback experiment, radial, with the two tip rings."""
    import phylustrator as ph
    import zombi2
    if zombi2.__version__ != "0.43.2":
        raise RuntimeError("Figure 7 requires the pinned ZOMBI2 0.43.2 snapshot. Run the configured figure command from check_reproduction.py.")
    from zombi2 import joint, traits
    from zombi2.genomes import family, genome as genome_spec
    from zombi2.params import PerCopy, PerLineage
    from zombi2.species import simulate_species_tree

    from experiment import ARMS, LOSS_BASE, N_EXTANT, SWITCH_BACK, SWITCH_BASE

    L, S = ARMS["feedback"]
    ct = simulate_species_tree(birth=1.0, n_extant=N_EXTANT, seed=SEED_A).complete_tree
    r = joint.simulate(
        genome_spec(duplication=0.05, origination=8.0, initial_families=40,
                    loss=PerCopy(LOSS_BASE).scaled_by("trait", {"parasitic": L, "free-living": 1.0}),
                    families=[family("A")]),
        traits.discrete(states=["free-living", "parasitic"], start="free-living",
                        switch={"free-living->parasitic": PerLineage(SWITCH_BASE).scaled_by(
                                    "genomes:A", {"present": 1.0, "absent": S}),
                                "parasitic->free-living": SWITCH_BACK}),
        tree=ct, seed=SEED_A)
    lab, tips = ct.labels(), sorted(ct.extant_leaves())
    A = r.genome.family_names["A"]
    history = {lab[i]: segs for i, segs in r.trait.history.items()}
    switches = [{"kind": f"to {e.to_state}", "node": lab[e.lineage], "x": float(e.time)}
                for e in r.trait.events if e.kind != "initial" and lab.get(e.lineage)]
    presence = {lab[n]: ("present" if r.genome.family_counts(n)[A] > 0 else "absent")
                for n in tips}
    sizes = {lab[n]: len(r.genome.genomes[lab[n]]) for n in tips}

    fig = (ph.trees.plot(ph.trees.loads(ct.to_newick()), layout="radial", skeleton=False,
                         style=ph.Style(width=1250, height=1250, margin=88, branch_width=3.9))
           + ph.trees.color_history(history, palette=PAL)
           + ph.trees.branch_events(switches,
                                    styles={f"to {s}": ("triangle_right", c)
                                            for s, c in PAL.items()},
                                    size=7.5, legend=False)
           + ph.trees.ring(presence, palette={"present": "#111111", "absent": "#ffffff"},
                           gap=14, width=16, edge="#666666", edge_width=1.8)
           + ph.trees.ring(sizes, cmap="cividis", gap=38, width=16)
           + ph.trees.colorbar("number of genes", loc="top-left", width=196, height=14,
                               size=20, inset=24)
           + ph.trees.legend(entries={"free-living": PAL["free-living"], "parasitic": PAL["parasitic"]},
                             size=20, dy=86, inset=24)
           + ph.trees.legend(entries={"A present": "#111111", "A absent": "#ffffff"},
                             size=20, dy=158, inset=24))
    fig.save(str(out))


def panel_b(out: pathlib.Path) -> None:
    """The two connections, numbered as in the rejection-rate panel."""
    import helpers as h

    h.joint_png(str(out), [
        (("traits", "habitat", []), ("genomes", "loss rate", []),
         "(1) in the parasitic habitat, genes are lost 5x faster"),
        (("genomes", "family A", []), ("traits", "switch rate", []),
         "(2) with no copy of A, turns parasitic 12x faster"),
    ], frame=None, keys=False, sentence_size=15.5, wrap_width=230, font_scale=1.18, pitch=152)


def panel_tests(out: pathlib.Path) -> None:
    d = json.loads((ROOT / "results/pagel/summary.json").read_text())["original"]
    fig, ax = plt.subplots(figsize=(4.2, 3.1))
    x = np.arange(len(EXPERIMENTS)) * 1.15
    for off, pair, color, label in ((-.26,"A",INK,"Pagel: family A"),
                                    (0,"ctrl",FAINT,"Pagel: control"),
                                    (.26,"pgls","#36956f","PGLS: genome size")):
        rates=np.array([d[a][pair]["rate"] for a,_ in EXPERIMENTS])
        los=[d[a][pair]["rate"]-d[a][pair]["wilson95"][0] for a,_ in EXPERIMENTS]
        his=[d[a][pair]["wilson95"][1]-d[a][pair]["rate"] for a,_ in EXPERIMENTS]
        ax.bar(x+off,rates,width=.24,color=color,label=label,yerr=[los,his],error_kw={"ecolor":MUTED,"capsize":2,"lw":1})
    ax.axhline(.05,color=MUTED,lw=.9,ls=(0,(3,3)))
    ax.set_xticks(x,[lab for _,lab in EXPERIMENTS],fontsize=9)
    ax.set_ylabel("Significant / estimable replicates")
    ax.set_ylim(0,1.03);ax.set_xlim(-.6,x[-1]+.6)
    ax.legend(frameon=False,loc="upper center",bbox_to_anchor=(.5,1.25),ncol=2,fontsize=8)
    fig.savefig(out,dpi=300,bbox_inches="tight");plt.close(fig)


def compose(out: pathlib.Path, a, b, c) -> None:
    from PIL import Image, ImageChops, ImageDraw, ImageFont
    def trim(p):
        im=Image.open(p).convert("RGB")
        return im.crop(ImageChops.difference(im,Image.new("RGB",im.size,"white")).getbbox())
    panels=[trim(p) for p in [a,b,c]]
    W=2500;cw=1100;gap=150;left=110;top=100
    scaled=[]
    for im in panels:scaled.append(im.resize((cw,round(im.height*cw/im.width))))
    # Tree at left; connection diagram above the test results at right.
    y2=top+scaled[1].height+140
    H=max(top+scaled[0].height,y2+scaled[2].height)+60
    canvas=Image.new("RGB",(W,H),"white");draw=ImageDraw.Draw(canvas)
    try:font=ImageFont.truetype("/System/Library/Fonts/Helvetica.ttc",60)
    except OSError:
        from matplotlib import font_manager
        font=ImageFont.truetype(font_manager.findfont('DejaVu Sans'),60)
    for label,im,(x,y) in zip("ABC",scaled,[(left,top),(left+cw+gap,top),(left+cw+gap,y2)]):
        canvas.paste(im,(x,y));draw.text((x-85,y-20),label,fill="#111111",font=font)
    canvas.save(out)


def main() -> int:
    parser=argparse.ArgumentParser(description=__doc__)
    parser.add_argument('--compose-only', action='store_true',
                        help='Reuse archived panels A, B and D; do not rerun simulations or fits.')
    args=parser.parse_args()
    FIG.mkdir(parents=True,exist_ok=True)
    a, b = FIG / "panel_a.png", FIG / "panel_b.png"
    c = FIG / "panel_d.png"  # archived test panel, now labelled C in the composition
    out = ROOT / "figures/feedback-revised.png"
    if args.compose_only:
        for path in [a, b, c]:
            require_image(path)
        with tempfile.TemporaryDirectory(prefix="zombi2-feedback-") as temporary:
            rendered = pathlib.Path(temporary) / "feedback.png"
            compose(rendered, a, b, c)
            require_image(rendered)
            publish_file(rendered, out)
        print("REUSED archived panels (--compose-only):", out)
    else:
        # Compose only freshly exported panels. Existing files never mask failures.
        with tempfile.TemporaryDirectory(prefix="zombi2-feedback-") as temporary:
            stage = pathlib.Path(temporary)
            fresh = [stage / p.name for p in [a, b, c]]
            for renderer, path in zip([panel_a, panel_b, panel_tests], fresh):
                renderer(path)
                require_image(path)
            rendered = stage / "feedback.png"
            compose(rendered, *fresh)
            require_image(rendered)
            for source, target in zip(fresh, [a, b, c]):
                publish_file(source, target)
            publish_file(rendered, out)
        print("REGENERATED all three panels:", out)
    return 0


if __name__ == "__main__":
    raise SystemExit(main())
```
