## Supplementary material for "ZOMBI2: simulating dependent evolution across species, genomes, sequences and traits": plot_sensitivity.py

```
"""Supplementary Figure S1: rejection proportions with Wilson intervals."""
from pathlib import Path
import json
import numpy as np
import matplotlib
matplotlib.use('Agg')
import matplotlib.pyplot as plt
ROOT=Path(__file__).resolve().parents[2]
d=json.loads((ROOT/'results/pagel/summary.json').read_text())
robust=json.loads((ROOT/'results/pagel/log1p-summary.json').read_text())
assert all(v in d for v in ['original','equal5','equal12'])
plt.rcParams.update({'font.size':10,'axes.spines.top':False,'axes.spines.right':False,'pdf.fonttype':42})
fig,axs=plt.subplots(1,2,figsize=(10,4),layout='constrained')
arms=['feedback','trait2gen','gen2trait','null'];x=np.arange(4)
for ax,key,title in zip(axs,['A','pgls'],["Pagel's test: family A",'PGLS: log(1 + gene count)']):
 for off,v,col,label,marker in [(-.24,'original','#444444','Original','o'),(0,'equal5','#25878a','Equal rates, 5-fold','s'),(.24,'equal12','#a96c25','Equal rates, 12-fold','^')]:
  vv=[d[v][a]['A'] if key=='A' else robust[v][a]['log1p'] for a in arms];yy=np.array([r['rate'] for r in vv])
  lo=[r['rate']-r['wilson95'][0] for r in vv];hi=[r['wilson95'][1]-r['rate'] for r in vv]
  ax.errorbar(x+off,yy,yerr=[lo,hi],fmt=marker,color=col,capsize=3,label=label,markersize=5)
 ax.axhline(.05,color='#999999',ls='--',lw=.9)
 ax.set_xticks(x,['Both','1 only','2 only','Neither']);ax.set(xlabel='Connections present',title=title,ylim=(-.02,1.04))
axs[0].set_ylabel('Significant / estimable replicates')
axs[1].legend(frameon=False,loc='upper right',fontsize=8)
for ax,label in zip(axs,'AB'):ax.text(-.12,1.04,label,transform=ax.transAxes,fontweight='bold',fontsize=14)
for ext in ['png','pdf']:fig.savefig(ROOT/f'figures/feedback-sensitivity.{ext}',dpi=300)
```
