## Supplementary material for "ZOMBI2: simulating dependent evolution across species, genomes, sequences and traits": summarize_feedback.py

```
"""Aggregate estimable fits; skipped tests never count as negative results."""
from pathlib import Path
import csv,json,math
ROOT=Path(__file__).resolve().parents[2]
OUT=ROOT/'results/pagel'
ARMS=['feedback','trait2gen','gen2trait','null']
def read(p):
 with p.open() as f:return list(csv.DictReader(f,delimiter='\t'))
def num(x):
 try:return float(x)
 except (TypeError,ValueError):return float('nan')
def rate(vals):
 a=[x for x in vals if math.isfinite(x)]; n=len(a);k=sum(x<.05 for x in a)
 if not n:return dict(estimable=0,significant=0,skipped=len(vals),rate=None,wilson95=None)
 p=k/n;z=1.959963984540054;den=1+z*z/n;c=(p+z*z/(2*n))/den
 h=z*math.sqrt(p*(1-p)/n+z*z/(4*n*n))/den
 return dict(estimable=n,significant=k,skipped=len(vals)-n,rate=p,wilson95=[c-h,c+h])
def main():
 old={(r['arm'],int(r['rep']),r['pair']):num(r['P']) for r in read(OUT/'original-archived-pagel-fits.tsv')}
 result={}
 for v in ['original','equal5','equal12']:
  if not (OUT/f'{v}-new-fits.tsv').exists():continue
  rows=read(OUT/f'{v}-new-fits.tsv');result[v]={}
  for arm in ARMS:
   rr=[r for r in rows if r['arm']==arm];assert len(rr)==150
   a=[old[(arm,int(r['rep']),'A')] if v=='original' else num(r['pagel_P']) for r in rr]
   g=[num(r['pgls_P']) for r in rr]
   out={'A':rate(a),'pgls':rate(g)}
   if v=='original':out['ctrl']=rate([old[(arm,int(r['rep']),'ctrl')] for r in rr])
   paired=[(x,y) for x,y in zip(a,g) if math.isfinite(x) and math.isfinite(y)]
   truth=(arm in ['feedback','gen2trait'],arm in ['feedback','trait2gen'])
   correct=sum((x<.05,y<.05)==truth for x,y in paired)
   out['classification']={'estimable_both':len(paired),'correct':correct,'fraction':correct/len(paired) if paired else None,
    'rule':'Pagel significant -> connection 2; PGLS significant -> connection 1; both tests must be estimable'}
   result[v][arm]=out
 (OUT/'summary.json').write_text(json.dumps(result,indent=2))
 print(json.dumps(result,indent=2))
if __name__=='__main__':main()
```
