## Supplementary material for "ZOMBI2: simulating dependent evolution across species, genomes, sequences and traits": summarize_robustness.py

```
"""Summarize the zero-inclusive PGLS check and primary log-size testability."""
from pathlib import Path
import json,csv
from summarize_feedback import rate,num
D=Path(__file__).resolve().parents[2]/'results/pagel'
def read(p):
 with p.open() as f:return list(csv.DictReader(f,delimiter='\t'))
def main():
 rows=read(D/'log1p-fits.tsv');out={}
 for v in ['original','equal5','equal12']:
  out[v]={}
  for arm in ['feedback','trait2gen','gen2trait','null']:
   rr=[r for r in rows if r['variant']==v and r['arm']==arm];assert len(rr)==150
   zero=sum(any(int(r['genes'])==0 for r in read(D/v/'data/states'/f'{arm}_r{i:03d}.tsv')) for i in range(1,151))
   out[v][arm]={'log1p':rate([num(r['pgls_log1p_P']) for r in rr]),'datasets_with_zero_size_tip':zero}
 (D/'log1p-summary.json').write_text(json.dumps(out,indent=2))
 print(json.dumps(out,indent=2))
if __name__=='__main__':main()
```
