## Supplementary material for "ZOMBI2: simulating dependent evolution across species, genomes, sequences and traits": plot_performance.py

```
"""Figure 7 from raw release-pinned benchmark records."""
from pathlib import Path
import json
import matplotlib
matplotlib.use('Agg')
import matplotlib.pyplot as plt
import numpy as np
ROOT=Path(__file__).resolve().parents[3];D=ROOT/'results/performance';F=ROOT/'figures'
F.mkdir(exist_ok=True)
plt.rcParams.update({'font.family':'DejaVu Sans','font.size':13,'axes.spines.top':False,'axes.spines.right':False,'pdf.fonttype':42})
fig,axs=plt.subplots(1,3,figsize=(12,3.6),layout='constrained')
s=json.loads((D/'species-v0.54.0.json').read_text());a=axs[0]
x=[r['tips'] for r in s['summary']];y=[r['median_s'] for r in s['summary']]
a.loglog(x,y,'o-',color='#187f83');a.set(xlabel='Extant species tips',ylabel='Runtime (s)',title='Species trees')
g=json.loads((D/'genomes-v0.54.0.json').read_text());a=axs[1]
for mode,col,marker in [('family','#187f83','o'),('ordered','#c38220','s'),('nucleotide','#765da1','^')]:
 rr=[r for r in g['summary'] if r['resolution']==mode]
 xx=np.array([r['tips'] for r in rr]);yy=np.array([r['median_s'] for r in rr])
 a.errorbar(xx,yy,yerr=[yy-np.array([r['min_s'] for r in rr]),np.array([r['max_s'] for r in rr])-yy],fmt=marker+'-',color=col,label='gene order' if mode=='ordered' else mode,capsize=2)
a.set(xscale='log',yscale='log',xlabel='Extant species tips',ylabel='Runtime (s)',title='Genome resolutions');a.legend(frameon=False,fontsize=11)
d=json.loads((D/'asymmetree-v0.54.0.json').read_text());a=axs[2];rr=d['summary'];xx=np.arange(len(rr))
for off,tool,col,label in [(-.18,'zombi2','#187f83','ZOMBI2 0.54.0'),(.18,'asymmetree','#8a8a8a','AsymmeTree 2.3.1')]:
 yy=[r[tool+'_complete_median_s'] for r in rr]
 a.bar(xx+off,yy,width=.34,color=col,label=label)
a.set(yscale='log',ylabel='Runtime (s)',title='Complete gene trees',xlabel='Species tips / initial families')
a.set_xticks(xx,[str(r['tips'])+'/'+str(r['families']) for r in rr],rotation=50,ha='right',fontsize=11)
a.legend(frameon=False,fontsize=11)
for label,a in zip('ABC',axs):a.text(-.18,1.07,label,transform=a.transAxes,fontweight='bold',fontsize=14)
fig.savefig(F/'performance-v0.54.0.png',dpi=300);fig.savefig(F/'performance-v0.54.0.pdf')
```
