## Supplementary material for "ZOMBI2: simulating dependent evolution across species, genomes, sequences and traits": reproduce_driver_figures.py

```
"""Regenerate Figures 3 and 4 from the pinned ZOMBI2 0.54.0 gallery."""
from pathlib import Path
import argparse
import sys
import tempfile

from runtime import publish_file, require_image


def main():
    parser = argparse.ArgumentParser(description=__doc__)
    parser.add_argument("--gallery", required=True, type=Path)
    parser.add_argument("--out", required=True, type=Path)
    args = parser.parse_args()
    sys.path.insert(0, str(args.gallery.resolve()))
    import zombi2
    if zombi2.__version__ != "0.54.0":
        raise RuntimeError("Use the pinned ZOMBI2 0.54.0 source for these illustrations.")
    import joining
    with tempfile.TemporaryDirectory(prefix="zombi2-driver-figures-") as directory:
        stage = Path(directory)
        for name in ["gene_drives_trait", "module_drives_motility"]:
            getattr(joining, name)(str(stage / (name + ".png")))
            require_image(stage / (name + ".png"))
        for path in stage.iterdir():
            if path.is_file():
                publish_file(path, args.out / path.name)
    print("REGENERATED Figures 3 and 4:", args.out)


if __name__ == "__main__":
    main()
```
