## Supplementary material for "ZOMBI2: simulating dependent evolution across species, genomes, sequences and traits": reproduce_sample_inputs.py

```
"""Regenerate selected archived simulation inputs in a new, empty output directory."""
from pathlib import Path
import argparse
import importlib.util
import json

ROOT = Path(__file__).resolve().parents[1]


def load(path, name):
    spec = importlib.util.spec_from_file_location(name, path)
    module = importlib.util.module_from_spec(spec)
    spec.loader.exec_module(module)
    return module


def main():
    parser = argparse.ArgumentParser(description=__doc__)
    parser.add_argument("kind", choices=["bisse", "feedback"])
    parser.add_argument("--out", required=True, type=Path)
    args = parser.parse_args()
    if args.out.exists() and any(args.out.iterdir()):
        raise RuntimeError("Use an empty output directory; cached simulations are not accepted.")
    args.out.mkdir(parents=True, exist_ok=True)
    comparisons = []
    if args.kind == "feedback":
        generator = load(ROOT / "reproducibility/pagel/generate_feedback.py", "feedback_generator")
        assert generator.zombi2.__version__ == "0.43.2"
        generator.OUT = args.out
        for seed in [1, 8, 150]:
            generator.one(seed)
            for variant in generator.VARIANTS:
                for arm in ["feedback", "trait2gen", "gen2trait", "null"]:
                    for folder, ext in [("trees", ".nwk"), ("states", ".tsv")]:
                        rel = Path(variant) / "data" / folder / f"{arm}_r{seed:03d}{ext}"
                        comparisons.append((ROOT / "results/pagel" / rel, args.out / rel))
    else:
        historical = ROOT / "reproducibility/historical/bisse"
        generator = load(historical / "experiment.py", "bisse_generator")
        sizes = load(historical / "size_experiment.py", "bisse_sizes")
        assert generator.zombi2.__version__ == "0.42.2"
        seeds = json.loads((historical / "results.json").read_text())["seeds"]
        assert generator.make_seeds(generator.MASTER_SEED, 200) == seeds
        for module, sub in [(generator, "data"), (sizes, "data_size")]:
            module.TREES = str(args.out / sub / "trees")
            module.STATES = str(args.out / sub / "states")
            Path(module.TREES).mkdir(parents=True)
            Path(module.STATES).mkdir(parents=True)
            tasks = ([(f, r, 150) for f in [1., 3., 5.] for r in [0, 50, 99]]
                     if module is generator else [(f, 0, n) for f in [3., 5.] for n in [500, 1000]])
            for factor, replicate, tips in tasks:
                tag = (f"f{factor}_r{replicate:03d}" if module is generator
                       else f"n{tips}_f{factor}_r{replicate:03d}")
                if module is generator:
                    module.one_run(factor, seeds[replicate], n_extant=tips, dump=tag)
                else:
                    module.one_run(factor, tips, seeds[replicate], tag)
                for folder, ext in [("trees", ".nwk"), ("states", ".tsv")]:
                    rel = Path(sub) / folder / (tag + ext)
                    comparisons.append((historical / rel, args.out / rel))
    mismatches = [str(old.relative_to(ROOT)) for old, new in comparisons if old.read_bytes() != new.read_bytes()]
    report = {"kind": args.kind, "datasets": len(comparisons)//2, "files": len(comparisons), "mismatches": mismatches}
    (args.out / "comparison.json").write_text(json.dumps(report, indent=2) + "\n")
    print(json.dumps(report))
    if mismatches:
        raise RuntimeError("Regenerated simulation inputs differ from the archived inputs.")


if __name__ == "__main__":
    main()
```
