## Supplementary material for "ZOMBI2: simulating dependent evolution across species, genomes, sequences and traits": run_performance.py

```
from pathlib import Path
import subprocess,os,sys,json,time,argparse,tempfile
root=Path(__file__).resolve().parents[1]
p=argparse.ArgumentParser()
p.add_argument('--source-root',required=True)
p.add_argument('--python',default=sys.executable)
p.add_argument('--peer-python',default=sys.executable)
a=p.parse_args()
py=a.python;peer=a.peer_python;src=str(Path(a.source_root).resolve())
(root/'results/performance').mkdir(parents=True,exist_ok=True)
tasks=[
("peer",[peer,str(root/"reproducibility/performance/v0.64.2/benchmark_asymmetree.py"),"--source-root",src,"--out",str(root/"results/performance/asymmetree-v0.64.2.json")]),
("species",[py,str(root/"reproducibility/performance/v0.64.2/benchmark_species.py"),"--source-root",src,"--out",str(root/"results/performance/species-v0.64.2.json")]),
("genomes",[py,str(root/"reproducibility/performance/v0.64.2/benchmark_genomes.py"),"--source-root",src,"--out",str(root/"results/performance/genomes-v0.64.2.json")]),
]
status=[]
for name,cmd in tasks:
 print("START "+name,flush=True);t=time.time()
 with open(root/("results/performance/"+name+".log"),"w") as f:
  result=subprocess.run(cmd,cwd=tempfile.gettempdir(),stdout=f,stderr=subprocess.STDOUT)
 status.append({"task":name,"exit_code":result.returncode,"elapsed_s":time.time()-t})
 (root/"results/run-status.json").write_text(json.dumps(status,indent=2))
 if result.returncode:sys.exit(result.returncode)
 print("DONE "+name,flush=True)
```
