## Supplementary material for "ZOMBI2: simulating dependent evolution across species, genomes, sequences and traits": runtime.py

```
"""Shared setup and preflight helpers; no third-party Python imports."""
from pathlib import Path
import os
import shutil
import subprocess
import sys


def child_environment(python, sources=None):
    env = os.environ.copy()
    env.pop("PYTHONHOME", None)
    env.pop("PYTHONPATH", None)
    env.update(PYTHONNOUSERSITE="1", OPENBLAS_NUM_THREADS="1", OMP_NUM_THREADS="1")
    env["PATH"] = str(Path(python).parent) + os.pathsep + env.get("PATH", "")
    if sources:
        env["PYTHONPATH"] = os.pathsep.join(map(str, sources))
    return env


def graphics_environment(python, env):
    """Verify the actual target interpreter; locate a declared native Cairo install."""
    probe = [str(python), "-c", "import cairosvg; cairosvg.svg2png(bytestring=b'<svg xmlns=\"http://www.w3.org/2000/svg\" width=\"1\" height=\"1\"/>')"]
    attempts = [env.copy()]
    if sys.platform == "darwin":
        directories = []
        brew = shutil.which("brew")
        if brew:
            p = subprocess.run([brew, "--prefix"], capture_output=True, text=True)
            if p.returncode == 0:
                directories.append(Path(p.stdout.strip()) / "lib")
        directories.extend([Path(sys.prefix) / "lib"])
        if os.environ.get("CONDA_PREFIX"):
            directories.append(Path(os.environ["CONDA_PREFIX"]) / "lib")
        for directory in directories:
            if (directory / "libcairo.2.dylib").exists():
                candidate = env.copy()
                candidate["DYLD_FALLBACK_LIBRARY_PATH"] = str(directory) + os.pathsep + env.get("DYLD_FALLBACK_LIBRARY_PATH", "")
                attempts.append(candidate)
    last = ""
    for candidate in attempts:
        p = subprocess.run(probe, env=candidate, capture_output=True, text=True)
        if p.returncode == 0:
            return candidate
        last = p.stderr
    raise RuntimeError("PNG/PDF export is unavailable. Install the pinned Python export dependencies and native Cairo; see README setup instructions.\n" + last[-2000:])


def require_image(path):
    from PIL import Image
    path = Path(path)
    if not path.is_file():
        raise RuntimeError(f"Export failed: {path.name} was not created. No cached image will be reused. Check phylustrator[export] and native Cairo, then rerun setup_reproduction.py.")
    with Image.open(path) as image:
        image.verify()


def publish_file(source, target):
    """Replace one completed artifact without exposing a partially written file."""
    target = Path(target)
    target.parent.mkdir(parents=True, exist_ok=True)
    temporary = target.with_name(target.name + ".tmp")
    shutil.copyfile(source, temporary)
    os.replace(temporary, target)
```
