## Supplementary material for "ZOMBI2: simulating dependent evolution across species, genomes, sequences and traits": setup_reproduction.py

```
"""Install the pinned reproducibility environments in a separate work directory."""
from pathlib import Path
import argparse
import hashlib
import json
import os
import shutil
import subprocess
import sys
import tarfile
import urllib.request

from runtime import child_environment, graphics_environment

ROOT = Path(__file__).resolve().parents[1]
PINS = ROOT / "reproducibility/environments"


def run(command, log, env=None):
    with Path(log).open("w") as handle:
        result = subprocess.run(list(map(str, command)), env=env, stdout=handle, stderr=subprocess.STDOUT)
    if result.returncode:
        raise RuntimeError(f"Command failed; see {log}\n" + Path(log).read_text(errors="replace")[-2500:])


def download(url, target, sha):
    target = Path(target)
    if not target.exists():
        with urllib.request.urlopen(url, timeout=120) as response:
            data = response.read()
        if hashlib.sha256(data).hexdigest() != sha:
            raise RuntimeError("Download checksum mismatch: " + url)
        target.write_bytes(data)
    if hashlib.sha256(target.read_bytes()).hexdigest() != sha:
        raise RuntimeError("Cached download checksum mismatch: " + str(target))


def main():
    parser = argparse.ArgumentParser(description=__doc__)
    parser.add_argument("--work-dir", type=Path, default=ROOT / ".repro-work")
    parser.add_argument("--python", default=sys.executable, help="CPython 3.12 interpreter")
    parser.add_argument("--rscript", default=shutil.which("Rscript"))
    parser.add_argument("--skip-r", action="store_true", help="Explicitly configure a Python-only check")
    parser.add_argument("--resume", action="store_true", help="Resume an interrupted setup in this work directory")
    args = parser.parse_args()
    work = args.work_dir.resolve()
    if work.exists() and any(work.iterdir()) and not args.resume:
        raise RuntimeError("Work directory is not empty; choose a new directory or pass --resume.")
    work.mkdir(parents=True, exist_ok=True)
    for name in ["logs", "downloads", "sources", "environments", "mpl"]:
        (work / name).mkdir(exist_ok=True)
    version = subprocess.check_output([args.python, "-c", "import sys;print('.'.join(map(str,sys.version_info[:3])))"], text=True).strip()
    if not version.startswith("3.12."):
        raise RuntimeError("The pinned environments require CPython 3.12 (tested with 3.12.2).")
    tools = {name: shutil.which(name) for name in ["rsvg-convert", "pdflatex"]}
    if not all(tools.values()):
        raise RuntimeError("Install librsvg (rsvg-convert) and TeX (pdflatex) before setup; see README.")
    if not args.skip_r and not args.rscript:
        raise RuntimeError("Select R 4.4.3 with --rscript /path/to/Rscript, or explicitly use --skip-r.")
    report = {"work_dir": str(work), "python": version, "tools": tools, "sources": {}, "environments": {}, "R": None}
    for row in json.loads((PINS / "sources.json").read_text()):
        archive = work / "downloads" / (row["commit"] + ".tar.gz")
        download(row["url"], archive, row["sha256"])
        target = work / "sources" / ("zombi2-" + row["version"])
        if not target.exists():
            staging = work / "sources" / ("unpack-" + row["version"])
            staging.mkdir(exist_ok=True)
            with tarfile.open(archive) as tar:
                prefix = tar.getnames()[0].split("/")[0]
                tar.extractall(staging, filter="data")
            (staging / prefix).rename(target)
            staging.rmdir()
        report["sources"][row["version"]] = str(target)
    base = child_environment(args.python)
    base.update(PIP_CONFIG_FILE=os.devnull, PIP_DISABLE_PIP_VERSION_CHECK="1", PIP_NO_INPUT="1", PIP_CACHE_DIR=str(work / "pip-cache"), MPLCONFIGDIR=str(work / "mpl"))
    for name in ["main", "peer", "figure1"]:
        directory = work / "environments" / name
        if not directory.exists():
            run([args.python, "-m", "venv", "--copies", directory], work / "logs" / ("venv-" + name + ".log"), base)
        python = directory / ("Scripts/python.exe" if os.name == "nt" else "bin/python")
        env = child_environment(python)
        env.update({key: base[key] for key in ["PIP_CONFIG_FILE", "PIP_DISABLE_PIP_VERSION_CHECK", "PIP_NO_INPUT", "PIP_CACHE_DIR", "MPLCONFIGDIR"]})
        run([python, "-m", "pip", "install", "--index-url", "https://pypi.org/simple", "--report", work / "logs" / ("pip-"+name+".json"), "-r", PINS / (name + ".txt")], work / "logs" / ("install-" + name + ".log"), env)
        if name == "main":
            run([python, "-m", "pip", "install", "--index-url", "https://pypi.org/simple", "--no-deps", report["sources"]["0.54.0"]], work / "logs/install-zombi2.log", env)
            verified = graphics_environment(python, env)
            report["graphics_environment"] = {key: verified[key] for key in ["DYLD_FALLBACK_LIBRARY_PATH"] if key in verified}
        run([python, "-m", "pip", "freeze"], work / "logs" / ("freeze-" + name + ".txt"), env)
        report["environments"][name] = str(python)
        print("Installed clean Python environment:", name, flush=True)
    if not args.skip_r:
        rscript = Path(os.path.abspath(shutil.which(args.rscript) or args.rscript))
        r_version = subprocess.check_output([str(rscript), "--vanilla", "-e", "cat(as.character(getRversion()))"], text=True).strip()
        if r_version != "4.4.3":
            raise RuntimeError("The tested R lock requires R 4.4.3; choose that Rscript or explicitly use --skip-r.")
        r_home = Path(subprocess.check_output([str(rscript), "--vanilla", "-e", "cat(R.home())"], text=True).strip())
        library = work / "environments/r-library"
        library.mkdir(exist_ok=True)
        env = os.environ.copy()
        env.update(R_LIBS_USER=str(library), R_LIBS_SITE=str(library), OPENBLAS_NUM_THREADS="1", OMP_NUM_THREADS="1")
        env["PATH"] = str(rscript.parent) + os.pathsep + env.get("PATH", "")
        if sys.platform == "darwin":
            # Apple's /usr/bin drivers select the SDK correctly; a bare compiler
            # inside CommandLineTools can miss standard headers under conda R.
            cc, cxx = "/usr/bin/clang", "/usr/bin/clang++"
            makevars = work / "R-Makevars"
            makevars.write_text(f"CC = {cc}\nCXX = {cxx} -std=gnu++17\nCXX11 = {cxx}\nCXX14 = {cxx}\nCXX17 = {cxx}\n")
            env.update(CC=cc, CXX=cxx, R_MAKEVARS_USER=str(makevars))
            env["MAKEFLAGS"] = env.get("MAKEFLAGS", "") + f" CC={cc} CXX={cxx}"
        prefix = next((p for p in [rscript.parent.parent, r_home.parents[1]] if (p / "conda-meta").is_dir()), None)
        if prefix:
            env["PATH"] = str(prefix / "bin") + os.pathsep + env["PATH"]
            env["CPPFLAGS"] = env.get("CPPFLAGS", "") + " -I" + str(prefix / "include")
            env["LDFLAGS"] = env.get("LDFLAGS", "") + " -L" + str(prefix / "lib") + " -Wl,-rpath," + str(prefix / "lib")
        packages = json.loads((PINS / "r-packages.json").read_text())
        for row in packages:
            archive = work / "downloads" / (row["package"] + "_" + row["version"] + ".tar.gz")
            download(row["source"], archive, row["sha256"])
            description = library / row["package"] / "DESCRIPTION"
            if not (args.resume and description.exists() and ("Version: " + row["version"] + "\n") in description.read_text()):
                run([r_home / "bin/R", "CMD", "INSTALL", "--library=" + str(library), archive], work / "logs" / ("R-"+row["package"]+".log"), env)
            print("Installed pinned R package:", row["package"], flush=True)
        # Loading the entire locked set must not fall back to contributed packages in a shared library.
        check = "pkgs<-c(" + ",".join(json.dumps(row["package"]) for row in packages) + ");for(p in pkgs){stopifnot(requireNamespace(p,quietly=TRUE));stopifnot(startsWith(normalizePath(find.package(p)),normalizePath(Sys.getenv('R_LIBS_USER'))))};sessionInfo()"
        run([rscript, "--vanilla", "-e", check], work / "logs/R-isolation.txt", env)
        report["R"] = {"rscript": str(rscript), "version": r_version, "library": str(library), "packages": len(packages)}
    (work / "setup.json").write_text(json.dumps(report, indent=2) + "\n")
    print("Setup complete. Run:")
    print(f"{args.python} {ROOT / 'reproducibility/check_reproduction.py'} --work-dir {work}")


if __name__ == "__main__":
    main()
```
