## Supplementary material for "ZOMBI2: simulating dependent evolution across species, genomes, sequences and traits": summarize_validation_proposal.py

```
"""Make the proposed Table S5 from logged release-test diagnostics, without editing the paper."""
from pathlib import Path
import argparse
import csv
import json
import math


def main():
    parser = argparse.ArgumentParser(description=__doc__)
    parser.add_argument('--diagnostics', type=Path, required=True)
    args = parser.parse_args()
    data = json.loads(args.diagnostics.read_text())
    assert data['release'] == '0.54.0'
    assert len(data['tests']) == 30 and all(r['status'] == 'pass' for r in data['tests'])
    assert data['assertions_and_simulation_ast_preserved']
    rows = []

    def diagnostic(test, expression, occurrence=0):
        found = [r for r in data['diagnostics'] if test in r['test'] and expression in r['assertion']]
        assert found, (test, expression)
        return found[occurrence]

    def add(label, expected, observed, se, replicates, record, units, **extra):
        z = (observed - expected) / se if se else None
        row = {'check': label, 'expected': expected, 'observed': observed,
               'standard_error': se, 'z': z, 'replicates': replicates, 'units': units,
               'source_test': record['test'], 'source_line': record['line'],
               'source_assertion': record['assertion'], 'criterion': '|z| < 4', **extra}
        assert z is None or abs(z) < 4, row
        rows.append(row)

    def mean_row(label, test, expression, replicates, occurrence=0, units='mean count'):
        record = diagnostic(test, expression, occurrence)
        zs = [r for r in data['z_diagnostics'] if r['test'] == record['test'] and r['line'] == record['line']]
        z = zs[occurrence]
        add(label, z['expected'], z['observed'], z['se'], replicates, record, units,
            observations=z['n'])

    mean_row('Yule: mean extant-lineage count', 'test_yule_tree_size', '_z(counts', 2000)
    mean_row('Birth–death: mean extant-lineage count', 'test_birth_death_mean', '_z(counts', 3000)
    r = diagnostic('test_birth_death_mean', 'p_ext');v = r['locals']
    add('Birth–death: extinction probability', v['p_ext'], v['died'] / v['reps'], v['se'],
        v['reps'], r, 'probability')
    mean_row('Origination: mean event count (rate 2)', 'test_origination_is_counted', '_z(counts',
             400, occurrence=1)
    for k, label in enumerate(['Duplication: mean event count', 'Transfer: mean event count',
                               'Loss: mean event count']):
        mean_row(label, 'test_duplication_transfer_and_loss', '_z(observed', 300, occurrence=k)

    r = diagnostic('test_jc69_site_differences', 'observed - expected');v = r['locals']
    add('JC69: ancestor–descendant site differences', v['expected'], v['observed'],
        math.sqrt(v['variance']), 1, r, 'pooled site differences',
        design='One seeded dataset: eight gene families, 400 sites per sequence; pooled over gene-tree branches.')

    for label, test, reps in [('Brownian', 'test_brownian_motion', 400),
                              ('OU', 'test_ornstein_uhlenbeck', 2000)]:
        mean_row(label + ': standardized increment mean', test, '_z(standardised', reps,
                 units='standardized increment')
        r = diagnostic(test, 'abs(variance_z)');v = r['locals'];n = v['standardised']['n']
        add(label + ': standardized increment variance', 1.0, v['standardised']['variance'],
            math.sqrt(2 / n), reps, r, 'variance of standardized increments', observations=n)

    r = diagnostic('test_an_mk_branch_ends', 'observed - expected');v = r['locals']
    add('Binary Mk: branches ending in the other state', v['expected'], v['observed'],
        math.sqrt(v['variance']), v['reps'], r, 'pooled branch count')

    for label, test, reps in [('Conditioned origination', 'test_a_conditioned_rate', 120),
                              ('Joint speciation', 'test_a_joint_rate', 60)]:
        for k in range(2):
            r = diagnostic(test, 'realised - expected', k);v = r['locals']
            add(label + ': ' + v['state'] + ' state', v['expected'], v['realised'], v['se'],
                reps, r, 'events per unit lineage time',
                design='Fixed 25-tip tree shared across replicates.' if reps == 120
                       else 'Each replicate jointly grows a tree to 120 extant tips and evolves the trait.')

    r = diagnostic('test_a_trait_driving_the_substitution', 'worst <');v = r['locals']
    add('Trait-driven sequence branch lengths: maximum relative error', 0.0, v['worst'], None,
        v['reps'], r, 'maximum relative error', observations=v['checked'],
        switched_branches=v['switched'])
    rows[-1]['criterion'] = 'maximum relative error < 1e-9'
    assert rows[-1]['observed'] < 1e-9
    assert len(rows) == 18

    proposal = {
        'status': 'PROPOSED; not added to the manuscript or supplement',
        'caption': 'Table S5. Selected numerical validation results for ZOMBI2 0.54.0.',
        'source_commit': data['source_commit'], 'release': data['release'],
        'test_sha256': data['test_sha256'], 'suite_passed': 30, 'suite_total': 30,
        'suite_seconds_with_logging': data['elapsed_seconds'],
        'notes': [
            'Replicates are independent seeded simulation runs; some runs share a fixed input tree.',
            'z = (observed − expected)/SE, with SE calculated as in the existing test. The pre-specified criterion for the listed stochastic checks is |z| < 4. This is a test-suite diagnostic, not a significance test of a biological hypothesis.',
            'Origination and duplication/transfer/loss rows report mean event counts. Expected copy-event counts are the declared per-copy rate multiplied by mean gene-copy time measured in the same runs.',
            'JC69 and binary Mk values are pooled counts rather than means. The JC69 check uses one seeded dataset with eight families and 400 sites per sequence.',
            'Brownian and OU increments are standardized by their theoretical branch-specific moments. Their diagnostics pool 18,000 and 90,000 branch increments, respectively.',
            'The driven-sequence check compares each phylogram branch length with the rate integrated over the recorded trait history. It includes 1,004 branches, of which 391 contain a trait switch, across 20 datasets; its tolerance is 1e-9 maximum relative error.',
            'These are selected diagnostics, not an exhaustive list of all 30 tests or all 141 assertions recorded in diagnostics.json.'
        ],
        'rows': rows}
    root = args.diagnostics.parent
    (root / 'table-s5-proposed.json').write_text(json.dumps(proposal, indent=2, ensure_ascii=False) + '\n')
    with (root / 'table-s5-proposed.tsv').open('w', newline='') as handle:
        writer = csv.DictWriter(handle, delimiter='\t', fieldnames=['check', 'expected', 'observed',
                                 'replicates', 'z', 'standard_error', 'units', 'criterion'])
        writer.writeheader()
        writer.writerows({k: r.get(k) for k in writer.fieldnames} for r in rows)
    for r in rows:
        z = f"{r['z']:+.3f}" if r['z'] is not None else '—'
        print(f"{r['check']} | {r['expected']:.6g} | {r['observed']:.6g} | {r['replicates']} | {z}")


if __name__ == '__main__':
    main()
```
