## Supplementary material for "ZOMBI2: simulating dependent evolution across species, genomes, sequences and traits": table2_verify.py

```
#!/usr/bin/env python
"""Verification for Table 2 of the ZOMBI2 paper: the named literature models.

Every row of table2.tex has one function here, running the row's *unabbreviated*
written form against the installed zombi2. The table's claim is that every line
in it runs, so this script is the evidence for that claim: it prints PASS or FAIL
per row, with what the run produced, and exits non-zero if any row fails.

Run with the configured environment: python reproducibility/table2_verify.py

The row names and their order are the Model column of table2.tex, so the printout
reads against the table row by row. Sizes are deliberately small (20 extant tips,
tens of families, sequences of a few hundred sites), so the whole table verifies
in a second or two. Seeds are set, so a rerun gives the same numbers.
"""

from __future__ import annotations

import math
import re
import sys
import time

from zombi2 import genomes, joint, sequences, species, traits
from zombi2.params import (
    Curve,
    Drift,
    Gamma,
    LogNormal,
    PerCopy,
    PerLineage,
    PerSite,
    TotalDiversity,
)
from zombi2.sequences.substitution_models import dayhoff, gtr, hky85, jtt, lg, wag

# ---------------------------------------------------------------------------
# Shared inputs. A species tree, and a gene-family genome run along it, so the
# sequence rows do not each pay for a genome run. Every row below states its own
# model; these are only the inputs the model runs on.
# ---------------------------------------------------------------------------

TREE = species.simulate_species_tree(birth=1.0, death=0.3, n_extant=20, seed=1)
TALL_TREE = species.simulate_species_tree(birth=1.0, death=0.2, total_time=5.0, seed=5)
FAMILIES = genomes.simulate_genomes_family(
    TREE, duplication=0.2, loss=0.25, origination=0.5, initial_families=10, seed=1
)


def n_tips(result) -> int:
    return len(result.complete_tree.extant_leaves())


def birth_rates(result) -> list[float]:
    """The birth rate each lineage was born with, one per node of the complete tree."""
    return [entry[0] for entry in result.rates_at_birth.values()]


# ---------------------------------------------------------------------------
# Species trees
# ---------------------------------------------------------------------------


def row_skyline():
    """Skyline / episodic birth-death: the birth rate follows a time schedule."""
    r = species.simulate_species_tree(
        birth=PerLineage(1.0).changing_at({0: 1.0, 3: 0.33}),
        death=0.2,
        total_time=5.0,
        seed=2,
    )
    early = [e for e in r.events if e.kind == "speciation" and e.time < 3.0]
    late = [e for e in r.events if e.kind == "speciation" and e.time >= 3.0]
    assert n_tips(r) > 0
    return f"{n_tips(r)} extant tips, {len(early)} speciations before time 3, {len(late)} after"


def row_diversity_dependent():
    """Diversity-dependent diversification: the birth rate falls toward a cap."""
    r = species.simulate_species_tree(
        birth=PerLineage(1.0).scaled_by(TotalDiversity(cap=200)),
        death=0.2,
        total_time=8.0,
        seed=2,
    )
    uncapped = species.simulate_species_tree(birth=1.0, death=0.2, total_time=8.0, seed=2)
    assert 0 < n_tips(r) < n_tips(uncapped)
    return (
        f"{n_tips(r)} extant tips at cap 200, against {n_tips(uncapped)} "
        f"with the same seed and no cap"
    )


def row_clads():
    """ClaDS: each daughter inherits the parent's rate and takes a step at the split."""
    r = species.simulate_species_tree(
        birth=PerLineage(1.0).varying_among('lineages', Drift(LogNormal(0.0, 0.3))),
        death=0.2,
        n_extant=20,
        seed=1,
    )
    rates = birth_rates(r)
    assert n_tips(r) == 20
    assert len(set(rates)) > 1, "ClaDS rates should differ between lineages"
    return (
        f"20 extant tips, {len(set(rates))} distinct birth rates, "
        f"{min(rates):.2f} to {max(rates):.2f}"
    )


def row_uncorrelated_lineage_rates():
    """Uncorrelated ('relaxed') rates: each lineage draws its own, no memory."""
    r = species.simulate_species_tree(
        birth=PerLineage(1.0).varying_among('lineages', LogNormal(0.0, 0.5)),
        death=0.2,
        n_extant=20,
        seed=1,
    )
    rates = birth_rates(r)
    assert n_tips(r) == 20
    assert len(set(rates)) > 1
    return (
        f"20 extant tips, {len(set(rates))} distinct birth rates, "
        f"{min(rates):.2f} to {max(rates):.2f}"
    )


def row_mass_extinction():
    """Mass extinction: a scheduled pulse killing a fraction of standing lineages."""
    r = species.simulate_species_tree(
        birth=1.0, death=0.4, total_time=5.0, mass_extinctions=[(3, 0.75)], seed=2
    )
    pulse = [e for e in r.events if "extinction" in e.kind and abs(e.time - 3.0) < 1e-9]
    assert pulse, "the pulse at time 3 left no extinction events"
    return f"{len(pulse)} lineages lost at the pulse, {n_tips(r)} extant tips"


def row_sampling_and_fossils():
    """Incomplete sampling of the survivors, and fossils recovered along branches."""
    r = species.simulate_species_tree(
        birth=1.0, death=0.3, n_extant=20, sampling=0.5, fossils=0.1, seed=1
    )
    unsampled = len(r.complete_tree.unsampled_leaves())
    assert unsampled > 0 and len(r.fossils) > 0
    return f"{n_tips(r)} sampled tips, {unsampled} unsampled, {len(r.fossils)} fossils"


# ---------------------------------------------------------------------------
# Genomes
# ---------------------------------------------------------------------------


def row_transfer_from_the_dead():
    """Transfer from lineages that later go extinct: the run walks the complete tree."""
    tree = species.simulate_species_tree(birth=1.0, death=0.5, n_extant=20, seed=3)
    g = genomes.simulate_genomes_family(
        tree, transfer=PerCopy(0.5), loss=0.1, initial_families=20, seed=2
    )
    transfers = [e for e in g.events if e.kind.startswith("transfer")]
    assert transfers, "no transfers happened"

    # The donor branch of a transfer is written into the gene tree as the internal
    # label transfer_n<species>, so count the donors whose branch ends extinct.
    dead = set(tree.complete_tree.extinct_leaves())
    from_dead = 0
    for gene_tree in g.gene_trees.values():
        newick = gene_tree.to_newick("complete") or ""
        for kind, lineage in re.findall(r"\)([a-z_]+)_n(\d+)", newick):
            if kind.startswith("transfer") and int(lineage) in dead:
                from_dead += 1
    assert from_dead > 0, "no transfer was donated by a lineage that ends extinct"
    return (
        f"{len(transfers)} transfers, {from_dead} donated by a lineage that ends extinct "
        f"({len(dead)} extinct tips on the tree)"
    )


def row_genome_skyline():
    """A skyline genome rate: the inversion rate drops fivefold at time 3."""
    g = genomes.simulate_genomes_nucleotide(
        TALL_TREE,
        root_length=3000,
        genes=3,
        gene_length=400,
        inversion=PerLineage(5.0).changing_at({0: 1.0, 3: 0.2}),
        inversion_extent=600,
        seed=56,
    )
    inversions = list(g.rearrangements)
    early = [e for e in inversions if e.time < 3.0]
    assert inversions
    return (
        f"{len(inversions)} inversions, {len(early)} before the drop at time 3 "
        f"and {len(inversions) - len(early)} after"
    )


def row_core_and_accessory():
    """Core and accessory gene content: the loss rate is drawn per family."""
    g = genomes.simulate_genomes_family(
        TREE,
        duplication=0.2,
        origination=0.5,
        loss=PerCopy(0.3).varying_among('families', Gamma(shape=0.5, scale=2.0)),
        initial_families=30,
        seed=3,
    )
    present = g.profiles.presence.sum(axis=1)
    n_species = g.profiles.presence.shape[1]
    core = int((present == n_species).sum())
    assert g.profiles.presence.size > 0
    return (
        f"{g.profiles.presence.shape[0]} families x {n_species} species, "
        f"{core} in every species"
    )


# ---------------------------------------------------------------------------
# Sequences and clocks
# ---------------------------------------------------------------------------


def row_hky85():
    """HKY85: transition/transversion bias and unequal base frequencies."""
    r = sequences.simulate_sequences(
        FAMILIES,
        model=hky85(kappa=2.0, frequencies=(0.3, 0.2, 0.2, 0.3)),
        length=300,
        divergence=0.2,
        seed=1,
    )
    assert r.alignments
    return f"{len(r.alignments)} alignments of 300 sites, model {hky85().name}"


def row_gtr():
    """GTR: six free exchangeabilities and unequal frequencies."""
    r = sequences.simulate_sequences(
        FAMILIES,
        model=gtr(
            exchangeabilities=(1.0, 2.0, 1.0, 1.0, 2.0, 1.0),
            frequencies=(0.3, 0.2, 0.2, 0.3),
        ),
        length=300,
        divergence=0.2,
        seed=1,
    )
    assert r.alignments
    return f"{len(r.alignments)} alignments of 300 sites, model {gtr().name}"


def row_lg():
    """LG, and the WAG, JTT and Dayhoff matrices: the same call with another name."""
    r = sequences.simulate_sequences(
        FAMILIES, model=lg(), length=200, divergence=0.2, seed=1
    )
    assert r.alignments and r.alphabet != "ACGT"
    others = []
    for matrix in (wag, jtt, dayhoff):
        run = sequences.simulate_sequences(
            FAMILIES, model=matrix(), length=100, divergence=0.2, seed=1
        )
        assert run.alignments
        others.append(matrix().name)
    return (
        f"{len(r.alignments)} protein alignments of 200 residues under {lg().name}; "
        f"also ran {', '.join(others)}"
    )


def row_gamma_invariant():
    """+I+G: a discretised Gamma over sites with an invariant class."""
    model = hky85(kappa=2.0).across_sites(gamma_shape=0.5, invariant=0.1)
    r = sequences.simulate_sequences(
        FAMILIES, model=model, length=300, divergence=0.2, seed=1
    )
    assert r.alignments and "+I+G" in model.name
    return f"{len(r.alignments)} alignments, model {model.name}"


def row_ucln():
    """Uncorrelated lognormal clock: each species branch draws its own rate."""
    r = sequences.simulate_sequences(
        FAMILIES,
        model=hky85(kappa=2.0),
        length=300,
        substitution=PerSite(1.0).varying_among('lineages', LogNormal(0.0, 0.3)),
        seed=1,
    )
    assert r.alignments
    return f"{len(r.alignments)} alignments under a relaxed clock"


def row_autocorrelated_clock():
    """Per-split inherited lognormal clock: the rate drifts parent to daughter."""
    r = sequences.simulate_sequences(
        FAMILIES,
        model=hky85(kappa=2.0),
        length=300,
        substitution=PerSite(1.0).varying_among(
            'lineages', Drift(LogNormal(0.0, 0.3))
        ),
        seed=1,
    )
    assert r.alignments
    return f"{len(r.alignments)} alignments under an autocorrelated clock"


# ---------------------------------------------------------------------------
# Traits
# ---------------------------------------------------------------------------


def row_brownian_motion():
    """Brownian motion: a value diffusing at variance-rate sigma squared."""
    r = traits.simulate_continuous(TREE, start=0.0, rate=1.0, seed=1)
    assert len(r.values) > 0
    return f"{len(r.values)} tip values, {len(r.node_values)} nodes"


def row_ou():
    """Ornstein-Uhlenbeck: the same diffusion pulled toward an optimum."""
    r = traits.simulate_continuous(
        TREE, start=0.0, rate=1.0, reverts_to=2.0, pull=0.5, seed=1
    )
    mean = sum(r.values.values()) / len(r.values)
    assert len(r.values) > 0
    return f"{len(r.values)} tip values, mean {mean:.2f} against an optimum of 2.0"


def row_early_burst():
    """Stepwise early-burst approximation: the diffusion rate decays through time."""
    r = traits.simulate_continuous(
        TALL_TREE,
        start=0.0,
        rate=PerLineage(1.0).changing_at({0: 1.0, 1: 0.61, 2: 0.37, 3: 0.22, 4: 0.14}),
        seed=1,
    )
    assert len(r.values) > 0
    return f"{len(r.values)} tip values under a decaying rate"


def row_multi_optimum_ou():
    """Multi-optimum OU (OUM): painted clades pull toward different optima."""
    habitat = traits.simulate_discrete(
        TREE, states=["cave", "surface"], switch=0.5, seed=1
    )
    r = traits.simulate_continuous(
        TREE,
        start=0.0,
        rate=1.0,
        regimes=habitat,
        reverts_to={"cave": -1.0, "surface": 3.0},
        pull=0.5,
        seed=1,
    )
    assert len(r.values) > 0
    return f"{len(r.values)} tip values under two optima"


def row_mk():
    """Mk: a k-state character switching along the branches."""
    r = traits.simulate_discrete(
        TREE, states=["marine", "terrestrial"], switch=0.1, start="marine", seed=1
    )
    assert len(r.values) > 0
    return f"{len(r.values)} tip states, {len(r.events)} switches"


def row_threshold():
    """Threshold / liability: the state is read off a diffusing liability."""
    r = traits.simulate_discrete(
        TREE,
        states=["absent", "present"],
        liability=1.0,
        threshold=0.0,
        seed=1,
    )
    assert len(r.values) > 0
    return f"{len(r.values)} tip states from a Brownian liability"


# ---------------------------------------------------------------------------
# Conditioning and joining
# ---------------------------------------------------------------------------


def row_trait_dependent_substitution():
    """A trait sets the substitution rate: conditioning, two runs in order."""
    habitat = traits.simulate_discrete(TREE, states=["hot", "cold"], switch=0.5, seed=1)
    r = sequences.simulate_sequences(
        FAMILIES,
        model=hky85(kappa=2.0),
        length=300,
        substitution=PerSite(0.05).scaled_by(habitat, {"hot": 3.0, "cold": 1.0}),
        seed=1,
    )
    assert r.alignments
    return f"{len(r.alignments)} alignments, rate read off the habitat trait"


def row_bisse():
    """BiSSE: a binary trait drives speciation and extinction."""
    r = joint.simulate(
        species.birth_death(
            birth=PerLineage(1.0).scaled_by('trait', {"small": 1.0, "large": 2.0}),
            death=PerLineage(0.2).scaled_by('trait', {"small": 2.0, "large": 1.0}),
            n_extant=20,
        ),
        traits.discrete(states=["small", "large"], switch=0.1),
        seed=1,
    )
    states = list(r.trait.values.values())
    assert len(states) == 20
    return f"20 extant tips, {states.count('large')} of them large"


def row_musse():
    """MuSSE: a multi-state trait drives speciation."""
    r = joint.simulate(
        species.birth_death(
            birth=PerLineage(1.0).scaled_by(
                "trait", {"low": 0.5, "mid": 1.0, "high": 2.0}
            ),
            death=0.2,
            n_extant=30,
        ),
        traits.discrete(states=["low", "mid", "high"], switch=0.5),
        seed=1,
    )
    states = list(r.trait.values.values())
    assert len(set(states)) == 3, "all three states should be present at the tips"
    return (
        f"30 extant tips: "
        + ", ".join(f"{s} {states.count(s)}" for s in ("low", "mid", "high"))
    )


def row_classe():
    """ClaSSE: the trait drives speciation and can also jump at the split."""
    r = joint.simulate(
        species.birth_death(
            birth=PerLineage(1.0).scaled_by('trait', {"small": 1.0, "large": 2.0}),
            death=0.2,
            n_extant=20,
        ),
        traits.discrete(states=["small", "large"], switch=0.1, at_speciation=0.2),
        seed=1,
    )
    jumps = [e for e in r.trait.events if e.kind == "on_speciation"]
    assert jumps, "no state change at a speciation"
    return f"20 extant tips, {len(jumps)} state changes at a split"


def row_quasse():
    """QuaSSE: a continuously diffusing trait drives speciation."""
    r = joint.simulate(
        species.birth_death(
            birth=PerLineage(0.4).scaled_by(
                "trait", Curve(lambda x: math.exp(0.5 * x)), step=0.05
            ),
            death=0.05,
            n_extant=40,
        ),
        traits.continuous(start=0.0, rate=1.0),
        seed=11,
    )
    values = list(r.trait.values.values())
    assert len(values) == 40
    return f"40 extant tips, tip values from {min(values):.2f} to {max(values):.2f}"


# ---------------------------------------------------------------------------
# The table, in the order the rows appear in table2.tex
# ---------------------------------------------------------------------------

ROWS = [
    ("Species trees", "Skyline birth-death", row_skyline),
    ("Species trees", "Diversity-dependent diversification", row_diversity_dependent),
    ("Species trees", "ClaDS (heritable rates)", row_clads),
    ("Species trees", "Uncorrelated rates among lineages", row_uncorrelated_lineage_rates),
    ("Species trees", "Mass extinction", row_mass_extinction),
    ("Species trees", "Incomplete sampling, fossils", row_sampling_and_fossils),
    ("Genomes", "Transfer from extinct lineages", row_transfer_from_the_dead),
    ("Genomes", "Skyline genome rates", row_genome_skyline),
    ("Genomes", "Core and accessory gene content", row_core_and_accessory),
    ("Sequences and clocks", "HKY85", row_hky85),
    ("Sequences and clocks", "GTR", row_gtr),
    ("Sequences and clocks", "LG (also WAG, JTT, Dayhoff)", row_lg),
    ("Sequences and clocks", "Gamma rates across sites (+I+G)", row_gamma_invariant),
    ("Sequences and clocks", "Uncorrelated lognormal clock (UCLN)", row_ucln),
    ("Sequences and clocks", "Per-split inherited lognormal clock", row_autocorrelated_clock),
    ("Traits", "Brownian motion (BM)", row_brownian_motion),
    ("Traits", "Ornstein-Uhlenbeck (OU)", row_ou),
    ("Traits", "Stepwise early-burst approximation", row_early_burst),
    ("Traits", "Multi-optimum OU (OUM)", row_multi_optimum_ou),
    ("Traits", "Mk (k-state Markov)", row_mk),
    ("Traits", "Threshold (liability)", row_threshold),
    (
        "Conditioning and joining",
        "Trait-dependent rate of molecular evolution",
        row_trait_dependent_substitution,
    ),
    ("Conditioning and joining", "BiSSE", row_bisse),
    ("Conditioning and joining", "MuSSE", row_musse),
    ("Conditioning and joining", "ClaSSE", row_classe),
    ("Conditioning and joining", "QuaSSE", row_quasse),
]


def main() -> int:
    import zombi2

    print(f"zombi2 {zombi2.__version__} at {zombi2.__file__}")
    print(f"python {sys.version.split()[0]}")
    print(f"{len(ROWS)} rows to verify\n")

    group = None
    failed = []
    for level, name, fn in ROWS:
        if level != group:
            group = level
            print(f"-- {level}")
        started = time.perf_counter()
        try:
            note = fn()
            status = "PASS"
        except Exception as exc:  # noqa: BLE001 - the point is to report any failure
            note = f"{type(exc).__name__}: {exc}"
            status = "FAIL"
            failed.append(name)
        elapsed = time.perf_counter() - started
        print(f"   {status}  {name:<44} {elapsed:5.2f}s  {note}")

    print(f"\n{len(ROWS) - len(failed)} passed / {len(ROWS)} total")
    if failed:
        print("failed rows: " + ", ".join(failed))
        return 1
    return 0


if __name__ == "__main__":
    raise SystemExit(main())
```
