## Supplementary material for "ZOMBI2: simulating dependent evolution across species, genomes, sequences and traits": capture.py

```
"""Record numerical diagnostics from the unchanged fixed-seed 0.64.2 tests.

The AST adds a read-only logger immediately before assertions. Simulation calls,
parameters, seeds and assertions remain unchanged. No manuscript files are edited.
"""
from pathlib import Path
import argparse
import ast
import copy
import hashlib
import json
import platform
import sys
import time
import traceback

COMMIT = '047ce05fd96362439a9b9f633b13ce0cfd45f94e'
TEST_SHA = 'b79583f1318dd47179fca7f71b8452fdf50643059dfb687c01828bd29f2e3e32'


def main():
    parser = argparse.ArgumentParser(description=__doc__)
    parser.add_argument('--source-root', type=Path, required=True)
    parser.add_argument('--output', type=Path, required=True)
    args = parser.parse_args()
    source = args.source_root.resolve()
    sys.path.insert(0, str(source))
    import numpy as np
    import zombi2

    assert zombi2.__version__ == '0.64.2', zombi2.__version__
    assert Path(zombi2.__file__).resolve() == source / 'zombi2/__init__.py'
    test_path = source / 'tests/test_validation.py'
    code = test_path.read_text()
    assert hashlib.sha256(test_path.read_bytes()).hexdigest() == TEST_SHA
    package_hashes = {str(p.relative_to(source)): hashlib.sha256(p.read_bytes()).hexdigest()
                      for p in sorted((source / 'zombi2').rglob('*.py'))}

    def pack(value, depth=0):
        if isinstance(value, (str, bool, int, float)) or value is None:
            return value
        if isinstance(value, np.generic):
            return value.item()
        if isinstance(value, np.ndarray):
            if value.dtype.kind in 'biuf' and value.size:
                out = {'shape': list(value.shape), 'n': int(value.size),
                       'mean': float(value.mean()), 'sum': float(value.sum()),
                       'min': float(value.min()), 'max': float(value.max())}
                if value.size > 1:
                    out.update(sd=float(value.std(ddof=1)), variance=float(value.var(ddof=1)))
                if value.size <= 20:
                    out['values'] = value.tolist()
                return out
            return {'shape': list(value.shape), 'dtype': str(value.dtype)}
        if depth < 3 and isinstance(value, dict) and len(value) <= 100:
            return {str(k): pack(v, depth + 1) for k, v in value.items()}
        if isinstance(value, (list, tuple)):
            if value and all(isinstance(v, (int, float, bool, np.number)) for v in value):
                return pack(np.asarray(value), depth + 1)
            if depth < 3 and len(value) <= 20:
                return [pack(v, depth + 1) for v in value]
            return {'length': len(value)}
        return {'type': type(value).__name__}

    diagnostics = []

    def capture(test, line, assertion, local_values):
        values = {k: pack(v) for k, v in local_values.items()
                  if not k.startswith('__') and not callable(v)}
        diagnostics.append({'test': test, 'line': line, 'assertion': assertion,
                            'locals': values})

    class Instrument(ast.NodeTransformer):
        def __init__(self):
            self.context = None

        def visit_FunctionDef(self, node):
            previous = self.context
            if node.name.startswith('test_'):
                self.context = node.name
            result = self.generic_visit(node)
            self.context = previous
            return result

        def visit_Assert(self, node):
            if self.context is None:
                return node
            call = ast.Expr(value=ast.Call(func=ast.Name(id='_review_capture', ctx=ast.Load()),
                args=[ast.Constant(self.context), ast.Constant(node.lineno),
                      ast.Constant(ast.unparse(node.test)),
                      ast.Call(func=ast.Name(id='locals', ctx=ast.Load()), args=[], keywords=[])],
                keywords=[]))
            return [ast.copy_location(call, node), node]

    tree = ast.fix_missing_locations(Instrument().visit(ast.parse(code)))

    class RemoveLogger(ast.NodeTransformer):
        def visit_Expr(self, node):
            if (isinstance(node.value, ast.Call)
                    and isinstance(node.value.func, ast.Name)
                    and node.value.func.id == '_review_capture'):
                return None
            return self.generic_visit(node)

    restored = RemoveLogger().visit(copy.deepcopy(tree))
    assert ast.dump(restored) == ast.dump(ast.parse(code))
    scope = {'__name__': 'validation_review_tests', '__file__': str(test_path),
             '_review_capture': capture}
    exec(compile(tree, str(test_path), 'exec'), scope)
    original_z = scope['_z']
    z_diagnostics = []

    def recorded_z(sample, expected):
        value = original_z(sample, expected)
        caller = sys._getframe(1)
        z_diagnostics.append({'test': caller.f_code.co_name, 'line': caller.f_lineno,
                              'n': len(sample), 'observed': float(sample.mean()),
                              'expected': float(expected),
                              'se': float(sample.std(ddof=1) / np.sqrt(len(sample))),
                              'z': float(value)})
        return value

    scope['_z'] = recorded_z
    tests = [(name, fn) for name, fn in scope.items() if name.startswith('test_') and callable(fn)]
    assert len(tests) == 33, len(tests)
    results = []
    args.output.parent.mkdir(parents=True, exist_ok=True)
    start = time.perf_counter()

    def save():
        payload = {'status': 'proposed table diagnostics; not inserted into manuscript',
                   'release': zombi2.__version__, 'source_commit': COMMIT,
                   'test_sha256': TEST_SHA, 'package_source_sha256': package_hashes,
                   'python': sys.version, 'numpy': np.__version__, 'platform': platform.platform(),
                   'instrumentation': 'Read-only diagnostic capture before existing assertions; the original _z helper is called and its unchanged output is logged. All simulation calls and checks unchanged.',
                   'assertions_and_simulation_ast_preserved': True,
                   'tests': results, 'diagnostics': diagnostics, 'z_diagnostics': z_diagnostics,
                   'elapsed_seconds': time.perf_counter() - start}
        args.output.write_text(json.dumps(payload, indent=2, allow_nan=False) + '\n')

    for name, fn in tests:
        began = time.perf_counter()
        try:
            fn()
            result = {'test': name, 'status': 'pass'}
        except Exception:
            result = {'test': name, 'status': 'fail', 'traceback': traceback.format_exc()}
        result['seconds'] = time.perf_counter() - began
        results.append(result)
        save()
        print(f"{result['status'].upper()}: {name}", flush=True)
    failures = [x for x in results if x['status'] != 'pass']
    print(f'{len(results) - len(failures)}/{len(results)} passed; {len(diagnostics)} diagnostic records', flush=True)
    if failures:
        raise SystemExit(1)


if __name__ == '__main__':
    main()
```
