## Supplementary material for "ZOMBI2: simulating dependent evolution across species, genomes, sequences and traits": verify_gy94_example.py

```
"""Execute the GY94 illustration added to Table S4; no timing or inference analysis."""
from pathlib import Path
import argparse
import hashlib
import json
import sys

ROOT = Path(__file__).resolve().parents[1]


def main():
    parser = argparse.ArgumentParser(description=__doc__)
    parser.add_argument("--source-root", type=Path, required=True)
    parser.add_argument("--output", type=Path, default=ROOT / "results/model-examples/gy94-v0.64.2.json")
    args = parser.parse_args()
    sys.path.insert(0, str(args.source_root.resolve()))
    import zombi2
    from zombi2 import genomes, species, sequences
    from zombi2.sequences import gy94

    assert zombi2.__version__ == "0.64.2"
    assert Path(zombi2.__file__).resolve() == args.source_root.resolve() / "zombi2/__init__.py"
    tree = species.simulate_species_tree(birth=1.0, n_extant=3, seed=1)
    genome = genomes.simulate_genomes_family(tree, initial_families=2, duplication=0, transfer=0, loss=0, origination=0, seed=5)
    result = sequences.simulate_sequences(genome, model=gy94(omega=0.1, kappa=2.0, code=11), length=60, divergence=0.2, seed=7)
    alignments = {str(k): dict(sorted(v.items())) for k, v in sorted(result.alignments.items())}
    dna = [s for a in alignments.values() for s in a.values()]
    assert len(alignments) == 2 and len(dna) == 6
    assert all(len(s) == 60 and set(s) <= set("ACGT") for s in dna)
    assert not any(s[i:i+3] in {"TAA", "TAG", "TGA"} for s in dna for i in range(0, 60, 3))
    record = {"version": zombi2.__version__, "commit": "047ce05fd96362439a9b9f633b13ce0cfd45f94e", "model": "GY94", "omega": 0.1, "kappa": 2.0, "code": 11, "species_seed": 1, "genome_seed": 5, "sequence_seed": 7, "tips": 3, "families": 2, "alignment_length": 60, "divergence": 0.2, "sequences_checked": len(dna), "alignment_sha256": hashlib.sha256(json.dumps(alignments, sort_keys=True).encode()).hexdigest(), "status": "pass", "scope": "Executable illustration; historical numerical validation records are unchanged."}
    args.output.parent.mkdir(parents=True, exist_ok=True)
    args.output.write_text(json.dumps(record, indent=2) + "\n")
    print(json.dumps(record))


if __name__ == "__main__":
    main()
```
