## Supplementary material for "ZOMBI2: simulating dependent evolution across species, genomes, sequences and traits": verify_illustrations.py

```
"""Check the seeded numerical statements in the two driver illustrations at 0.54.0."""
from pathlib import Path
import os,sys,json
if os.environ.get('ZOMBI2_SOURCE'):sys.path.insert(0,os.environ['ZOMBI2_SOURCE'])
from zombi2 import __version__
from zombi2.species import simulate_species_tree
from zombi2.genomes import simulate_genomes_family,family
from zombi2.traits import simulate_discrete
from zombi2.params import PerLineage,Curve
ROOT=Path(__file__).resolve().parents[1]
def main():
 assert __version__=='0.54.0'
 ct=simulate_species_tree(birth=1.,death=.2,n_extant=200,seed=4).complete_tree
 g=simulate_genomes_family(ct,initial_families=20,families=[family('tox')],duplication=.1,loss=.13,seed=5)
 r=simulate_discrete(ct,states=['harmless','pathogenic'],start='harmless',seed=2,switch={'harmless->pathogenic':PerLineage(.02).scaled_by(g.presence('tox'),{'present':40.,'absent':1.}),'pathogenic->harmless':.6})
 lab=ct.labels();tips=ct.extant_leaves();fid=g.family_names['tox']
 pres={n:g.family_counts(n)[fid]>0 for n in tips};path={n:r.values[lab[n]]=='pathogenic' for n in tips}
 f2={'toxin_carriers':sum(pres.values()),'pathogenic':sum(path.values()),'pathogenic_carriers':sum(pres[n] and path[n] for n in tips),'tips':len(tips)}
 ct=simulate_species_tree(birth=1.,death=.2,n_extant=200,seed=6).complete_tree
 g=simulate_genomes_family(ct,initial_families=20,duplication=.08,loss=.08,seed=11,families=[family(f'fli{c}',module='flagellum') for c in 'ABCD'])
 comp=g.completion('flagellum')
 r=simulate_discrete(ct,states=['sessile','motile'],start='sessile',seed=2,switch={'sessile->motile':PerLineage(.3).scaled_by(comp,Curve(lambda f:20. if f>.5 else 1.)),'motile->sessile':PerLineage(.3).scaled_by(comp,Curve(lambda f:1. if f>.5 else 20.))})
 lab=ct.labels();h=comp.history(ct);good=total=0.
 def intervals(n,segs):
  t=ct.nodes[n].birth_time
  for state,duration in segs:
   yield t,t+duration,state
   t+=duration
 for n,segs in h.items():
  for a,b,f in intervals(n,segs):
   for c,d,s in intervals(n,r.history.get(n,[])):
    dt=max(0.,min(b,d)-max(a,c));total+=dt
    if (f>.5)==(s=='motile'):good+=dt
 # Convert the two character maps to common absolute times on the complete tree.
 correct=sum(((h[n][-1][0]>.5)==(r.values[lab[n]]=='motile')) for n in ct.extant_leaves())
 f3={'tips':len(ct.extant_leaves()),'predicted_tip_states_correct':correct,'predicted_branch_length_fraction':good/total,'branch_time':total}
 out={'version':__version__,'figure2':f2,'figure3':f3}
 (ROOT/'results/illustrations-v0.54.0.json').write_text(json.dumps(out,indent=2));print(out)
if __name__=='__main__':main()
```
