## Supplementary material for "ZOMBI2: simulating dependent evolution across species, genomes, sequences and traits": main.tex

\documentclass[11pt,a4paper]{article}
\usepackage[T1]{fontenc}
\usepackage[utf8]{inputenc}
\usepackage{lmodern,microtype,amsmath,booktabs,longtable,array,graphicx}
\usepackage[margin=25mm]{geometry}
\usepackage[hidelinks]{hyperref}
\usepackage{setspace}
\setstretch{1.12}
\setlength{\parindent}{0pt}
\setlength{\parskip}{6pt}
\renewcommand{\thetable}{S\arabic{table}}
\renewcommand{\thefigure}{S\arabic{figure}}
\renewcommand{\thepage}{S\arabic{page}}
\newcommand{\code}[1]{\texttt{\small #1}}
\begin{document}
\begin{center}
{\Large\bfseries Supplementary Material}\par\medskip
{\large ZOMBI2: simulating dependent evolution across species, genomes, sequences and traits}\par\medskip
Adrián A. Davín, Alyssa Henderson, Krister Swenson and Shinichi Sunagawa\par
Correspondence: \href{mailto:aaredav@gmail.com}{aaredav@gmail.com}
\end{center}

\section*{S1. Software versions and data availability}
The software description, performance measurements, numerical validation and 27 executable model examples refer to ZOMBI2 0.64.2, released on 26 November 2026 and archived as \href{https://doi.org/10.5281/zenodo.24569028}{doi:10.5281/zenodo.24569028} (commit \code{047ce05f\allowbreak{}d9636243\allowbreak{}9a9b9f63\allowbreak{}3b13ce0c\allowbreak{}fd45f94e}). The performance and validation runs were repeated on 27 November 2026. Earlier results from release 0.54.0 remain in Supplementary Data S1 with their original version labels.

The worked examples used ZOMBI2 0.42.2 for gene-dependent diversification and 0.43.2 for habitat-dependent transfer and genome--habitat feedback. The BiSSE simulations used source snapshot \code{c70d8ddc\allowbreak{}fea12a66\allowbreak{}33d12de3\allowbreak{}14ae22e4\allowbreak{}14452885}. The transfer, genome-size regression and sensitivity simulations used commit \code{ae659ae4\allowbreak{}d2c07eb4\allowbreak{}f7cc9910\allowbreak{}6bcaf49f\allowbreak{}07f3d6aa} of 0.43.2; the previously recorded identifier \code{957c15fd\allowbreak{}119e05ae\allowbreak{}98774a17\allowbreak{}d4e5df27\allowbreak{}f3b84f3a} denotes its annotated release tag.

Main Figure 1 uses archived species-tree and genome simulations from ZOMBI2 0.22.0 (seeds 56 and 5). Panel C uses the same gene history, with sequences regenerated in ZOMBI2 0.64.1 (seed 7) under JC69 with indels and a threefold substitution-rate multiplier on the two basal paths, yielding 72 alignment columns. Correlated traits used ZOMBI2 0.54.0, seed 1 and increment correlation 0.9. Full settings, inputs, checksums and scripts are included in Supplementary Data S1.

The driver illustrations were checked with ZOMBI2 0.54.0 using the recorded seeds. In main Figure 3, 105 tips carry the toxin family, including 58 of the 66 pathogenic tips. In Figure 4, the predicted motility state matches 187 of 200 tips and 94.7\% of total branch length (rounded to 95\% in the main text). Verification scripts and results are included in Supplementary Data S1.

Supplementary Data S1 contains analysis scripts, inputs, raw timings, fit records, seeds and computing-environment details, with a README describing the analysis order and a SHA-256 checksum manifest. Original worked-example scripts and summaries are also available in the \href{https://github.com/AADavin/ZOMBI2}{public ZOMBI2 repository} under \code{analyses/transfers}, \code{analyses/bisse} and \code{analyses/pagel}.

\section*{S2. Worked-example analyses}
\subsection*{S2.1. Habitat-dependent transfer}
This illustrative example used one complete species tree with 100 extant and 75 extinct tips, a two-state habitat history and 1,000 initial gene families. Transfer recipients sharing the donor's habitat at the time of transfer received a tenfold preference. The true extant gene trees for families present in at least four species were reconciled with the extant species tree using ALEml\_undated, version 0.4 (Szöllősi et al. 2013a, 2015). Supplementary Data S1 includes event histories, 718 gene-tree inputs, 718 inferred-transfer files, the species-tree branch mapping between ZOMBI2 and ALE, and scoring code.

Precision and recall were calculated for distinct donor--recipient branch pairs within each family. At inferred frequency $\geq0.5$, ALE called 1,900 pairs against 3,143 detectable true pairs, yielding 88.2\% precision and 53.3\% recall. Pair counts differ from event counts because transfers can recur between the same branches. The network and habitat reconstruction used all inferred calls, weighted by ALE frequency.

For habitat reconstruction, each terminal branch was labelled with the observed habitat of its present-day tip. For each ancestral branch, we summed inferred transfer frequencies separately for terminal-branch partners in each habitat, considering both donor and recipient connections. The habitat with the larger total was assigned to the ancestral branch. Transfers between two ancestral branches were excluded, and habitat changes along terminal branches were not reconstructed. An assignment was counted as correct if it matched the habitat occupying the largest fraction of the ancestral branch's duration in the simulated history. All 99 ancestral branches received an assignment, of which 91 were correct (91.9\%).

For comparison, the same rule applied to detectable true transfers mapped onto the extant tree assigned habitats to 80 branches, with 67 correct (83.8\%). Iteratively propagating assigned labels classified 92 branches, with 85 correct (92.4\%). Different networks and classified branch sets prevent interpreting these scores as an accuracy bound. General accuracy and the contribution of transfers would require replicated simulations and comparison with reconstruction using only the species tree and tip habitats. This single-dataset illustration uses true gene trees, excluding sequence-based gene-tree estimation error.

\subsection*{S2.2. Gene-dependent diversification}
The diversification example used six speciation-rate multipliers, $f=1$, 1.25, 1.5, 2, 3 and 5, and 200 replicates per multiplier, each stopped at 150 extant tips. Baseline speciation and extinction rates were 1 and 0.3 per lineage per unit time. Driver and control families began present and were lost at rate 0.12 per copy per unit time; duplication and origination were disabled. Only the driver multiplied speciation by $f$. Seeds were matched across multipliers, with $f=1$ providing the null treatment.

We fitted the six-parameter Binary State Speciation and Extinction model (BiSSE; Maddison et al. 2007) separately to driver and control presence at the tips, using diversitree (FitzJohn 2012). Each fit was compared with a model constrained to $\lambda_1=\lambda_0$ and $\mu_1=\mu_0$ by a likelihood-ratio test with two degrees of freedom at $\alpha=0.05$.

Fitting assumed complete tip sampling and conditioning on survival. Initial optimisation produced 15 cases in which the full-model likelihood was lower than the nested null-model likelihood: four driver and eleven control fits, all at 150 tips. We refitted both models from multiple starting points using subplex, with additional nlminb refinements. Full-model starts included the fitted null-model parameters, the original full-model estimates and the package starting values. We accepted only converged fits with nonnegative rates and a full-model likelihood no lower than the null-model likelihood, allowing a numerical tolerance of $10^{-6}$ log-likelihood units. All 15 repaired fits remained nonsignificant, leaving rejection counts and detection rates unchanged. Original inputs, optimisation records, repaired fits and the refitting environment are included in Supplementary Data S1.

Of 2,400 attempted fits, 2,165 were estimable and 235 were skipped because the character was invariant. Reported rejection proportions use only estimable fits.

Confidence intervals for mean prevalence and paired prevalence differences used 20,000 bootstrap resamples. The paired driver--control difference was also evaluated with a two-sided Monte Carlo sign-flip test using 200,000 random sign vectors. The reported probability was the fraction of randomised differences at least as large in absolute value as the observed difference, with a minimum reported value of $1/200{,}000=5\times10^{-6}$. Seeds and individual simulation results are included in Supplementary Data S1.

The larger-tree analysis used $f=3$ and 5, with 100 replicates at each of 500 and 1,000 extant tips and matched seeds across multipliers and sizes. Fitting both characters produced 800 additional attempted fits. The archived results give the estimable counts. This analysis assesses detection under the specified design, rather than general BiSSE calibration.

Confidence intervals for rejection rates within each multiplier and tree-size combination used the Wilson method. The 150-tip control rate in the main text pools all five multipliers greater than one, whereas the control curve in main Figure 6C pools $f=3$ and $f=5$ at each tree size. For pooled control rates, the same simulation seeds were reused across multipliers. We therefore resampled replicate IDs with replacement, retaining all multiplier-specific runs associated with each selected ID. Each resample preserved exclusions for invariant characters, and its rejection rate was the total number of significant fits divided by the total number of estimable fits. We calculated 95\% confidence intervals from the 2.5th and 97.5th percentiles of 200,000 bootstrap resamples.

\subsection*{S2.3. Genome--habitat feedback}
For each of 150 replicates (seeds 1--150), we generated a Yule tree with birth rate 1 and 150 extant tips and held it fixed across four treatments. Genomes began with 40 unnamed families plus family A, and habitat began in the free-living state. Connection 1 multiplied gene-loss rates in parasitic lineages by $L$. Connection 2 multiplied the rate of switching to the parasitic state by $S$ when A was absent. The treatments were both connections $(L,S)$, connection 1 only $(L,1)$, connection 2 only $(1,S)$, and neither connection $(1,1)$. A separate control simulation on the same tree began with one unnamed family plus the control family. It used loss rate 0.2, transfer rate 0.25, no duplication or origination, and seed $1000+r$ for replicate $r$.

The original parameter regime used loss rate 0.25 per copy, duplication rate 0.05 per copy, origination rate 8 per lineage, and habitat-switching rates of 0.08 towards the parasitic state and 0.10 towards the free-living state, with $L=5$ and $S=12$. All rates are per unit time. The two sensitivity regimes used loss rate 0.10, no duplication, origination rate 4, switching rate 0.10 in both directions, and equal multipliers of either $L=S=5$ or $L=S=12$. These regimes assess sensitivity to the generating conditions: they change baseline rates and turnover as well as equalising the multipliers, so differences cannot be attributed to a single parameter.

Pagel's test compared the independent four-parameter and dependent eight-parameter models for habitat and family A (Pagel 1994), using \code{fitPagel} in phytools (Revell 2012). The original-regime results, including control-family fits, use the archived fit records. The corresponding script did not specify an R random seed; the archived records therefore define the reported results. Fits for the sensitivity regimes used the same default model comparison, with an explicit R seed for each job and an archived R session record. Invariant characters were excluded from the denominator, and fitting errors were recorded separately.

Phylogenetic generalized least squares (PGLS) tested the association between log genome size and habitat. We fitted $\log(\mathrm{genes})\sim\mathrm{habitat}$ by restricted maximum likelihood using \code{gls} in nlme and a Brownian-motion correlation structure specified by \code{corBrownian} in ape. The habitat coefficient was tested at $\alpha=0.05$. Replicates with invariant habitat or any zero-sized genome were excluded. The analysis used phytools 2.5.2, ape 5.8.1 and nlme 3.1.170; the complete R session is archived. Rejection proportions are reported with Wilson 95\% confidence intervals. Skipped fits were excluded rather than counted as nonsignificant.

The five-fold and twelve-fold regimes had identical null datasets, verified by checksums of the dated trees and complete tip-state tables. Their fit records were reused. Each regime contains 150 distinct null datasets; duplicates were not counted independently in pooled calculations.

With both connections and with connection 1 only, respectively, zero-sized genomes occurred in 9 and 2 replicates in the original regime, 1 and 0 in the five-fold regime, and 67 and 39 in the twelve-fold regime. None occurred under the other treatments. Regressing $\log(1+\mathrm{genes})$ allowed all 150 replicates per treatment to be included. Rejection proportions across regimes were 82.7--96.7\% with connection 1 and 4.7--7.3\% without it. Main Figure 7 and Table S1 show the primary log-size analysis; Figure S1B includes zero-sized genomes. Individual results and Wilson intervals are in \code{log1p-fits.tsv} and \code{log1p-summary.json}.

We classified connection 1 from PGLS significance and connection 2 from Pagel significance, using only replicates in which both tests were estimable. This rule identifies the simulated treatments rather than establishing causal direction in general.
\input{results-feedback.tex}

\clearpage
\section*{S3. Performance protocols}
All performance measurements used ZOMBI2 0.64.2 on one arm64 computer running macOS 27.2.1, with ten logical CPUs and CPython 3.12.2. Species-tree and genome scaling used NumPy 1.26.4. The comparison with AsymmeTree 2.3.1 (Schaller et al. 2022) used NumPy 2.5.1 for both tools. Measurements ran serially on AC power with low-power mode disabled, after three observations with at least 85\% CPU idle time and one-minute load at most 5. No other study analysis ran concurrently. Raw records include the platform, seeds, dependency versions and system observations.

\subsection*{S3.1. Species-tree and genome scaling}
Species-tree simulations used birth rate 1 and death rate 0.3, with three runs in separate processes for each requested tip count. Timing stopped when the simulation returned, before conversion to output files or downstream processing. Cyclic garbage collection was disabled during timed calls, and garbage collection was forced between genome-simulation repeats. Species-tree generation was excluded from genome-simulation timings.

Genome scaling used three seeds (7001--7003) per point and a shared species tree at each size. Trees were generated with seed $100+N$ for $N$ extant tips. Family and gene-order genomes began with 20 gene families. Duplication, transfer, loss and origination rates were 0.2, 0.1, 0.25 and 0.5, respectively. Duplication, transfer and loss rates in family and gene-order simulations were per copy, and origination was per lineage. Nucleotide simulations used the same numerical rate values per lineage, starting from one synthetic circular chromosome with 4,411,532 nucleotides and 4,000 genes of 1,000 nucleotides each. Gene-order and nucleotide simulations also used inversion rate 0.1 per lineage. All rates are per unit time.

Nucleotide event extents were 50 bases, whereas initial genes spanned 1,000 bases. Duplication, transfer and loss boundaries cannot cut a declared gene, so most short events leave complete genes unchanged. Release 0.64.2 warns about this configuration; we retained it to repeat the original workload. These curves compare configurations rather than equal event counts or gene turnover. Gene-tree construction and writing were excluded. Table S3 reports median runtimes.

\subsection*{S3.2. Comparison with AsymmeTree}
For each workload, both tools received the same dated species tree, with root age 1; a checksum of its Newick representation was recorded. Duplication, transfer and loss rates were 0.5, 0.3 and 0.6 per copy, respectively, and origination was disabled. Seven paired runs used genome seeds 1000--1006. After a short warm-up, execution order alternated between tools. Timing included simulation and construction of \emph{all complete gene trees} in both tools. Species-tree generation, counting gene-tree leaves and file writing were excluded.

Median complete-gene-tree leaf counts differed by at most 1.63\%, a workload-size check rather than evidence of equivalent stochastic distributions. Table S2 reports runtimes. With 200 initial families, three fresh processes per tool and size gave median peak resident memory of 306.78 versus 197.20 MiB at 400 tips, and 540.27 versus 331.59 MiB at 800 tips (ZOMBI2 versus AsymmeTree; interpreter and imports included).
\input{performance-tables.tex}

\clearpage
\section*{S4. Model examples and numerical validation}
Table S4 lists models and related constructions available in ZOMBI2, with references and example arguments; main-text Table 2 summarises selected dependent simulations. All 27 executable model examples passed their checks with ZOMBI2 0.64.2. In the GY94 codon-model example (Goldman and Yang 1994), two families on a three-tip species tree produced six 60-base coding sequences, with no in-frame stop codons (sequence seed 7). Its script, parameters and output hash are included in Supplementary Data S1. Some examples implement restricted versions or approximations of the cited models. The early-burst example uses a stepwise diffusion-rate schedule, with multipliers 1.00, 0.61, 0.37, 0.22 and 0.14 at times 0, 1, 2, 3 and 4 on a tree ending at time 5. The inherited lognormal clock applies a multiplier with fixed variance at each split, without scaling variance by branch duration. The cladogenetic trait-shift example uses a single shift-probability parameter, and fossil recovery follows a Poisson process on a previously generated tree.

All 33 mathematical validation tests in \code{tests/test\_validation.py} passed with release 0.64.2 in the recorded environment. They assess species-tree moments and conditioning, event counts, inversion and transfer-recipient sampling, substitution probabilities, stationary composition and reversibility, codon-model substitution rates and composition, site profiles and profile mixtures, rate classes, clock means, trait moments, burn-in equilibrium and rates controlled by drivers. Each test specifies its seeds, replicate counts and tolerance. Most stochastic checks use a tolerance of four standard errors; exact acceptance criteria are given in the test code.

Main-text Table 3 gives selected theoretical expectations. Table S5 reports expected and observed values, replicate counts and numerical agreement for 18 diagnostics, including conditioned and joint simulations. We obtained these values by recording intermediate quantities during the existing tests, without changing simulation calls, parameters, seeds or assertions. Full-precision measurements and all 350 recorded assertion diagnostics are included in Supplementary Data S1. The 18 selected numerical values in Table S5 were unchanged from the earlier 0.54.0 measurements; the version, complete test suite and source hashes were updated to the repeated 0.64.2 run. These checks assess specific implementation properties; passing them does not establish equivalence to every cited model or guarantee detection of arbitrarily small errors.

A discrete driver can be evaluated at its recorded transition times. A continuously varying driver is evaluated at discrete time intervals, introducing an approximation. Its effect should be assessed by comparing distributions from independent replicate simulations at successively smaller intervals; agreement between two runs with the same seed is insufficient to establish convergence.

\clearpage
\input{model-catalogue.tex}

\clearpage
\input{validation-table.tex}

\clearpage
\section*{References}
\small
\input{model-references.tex}
\end{document}
