## Supplementary material for "ZOMBI2: simulating dependent evolution across species, genomes, sequences and traits": model-catalogue.tex

\begingroup
\setlength{\tabcolsep}{4pt}
\renewcommand{\arraystretch}{1.22}
\setlength{\LTcapwidth}{\textwidth}
\setlength{\LTleft}{0pt}
\setlength{\LTright}{0pt}
\footnotesize
\begin{longtable}{@{}>{\raggedright\arraybackslash}p{31mm}>{\raggedright\arraybackslash}p{40mm}>{\raggedright\arraybackslash\ttfamily}p{83mm}@{}}
\caption{Models and related constructions available in ZOMBI2. The final column shows representative Python arguments, rather than complete scripts; ellipses indicate omitted arguments. Complete executable examples are included in Supplementary Data S1. The stepwise early-burst schedule, inherited lognormal clock, Poisson fossil recovery and cladogenetic trait shifts are restricted constructions or approximations of the cited models. Python callbacks, including lambda expressions, require the Python API. All 27 executable examples were checked with ZOMBI2 0.64.2.}\label{tab:model-catalogue}\\
\toprule \textbf{Model} & \textbf{Reference} & \textnormal{\textbf{Example arguments}} \\ \midrule
\endfirsthead
\multicolumn{3}{l}{\textit{Table \thetable\ continued.}}\\
\toprule \textbf{Model} & \textbf{Reference} & \textnormal{\textbf{Example arguments}} \\ \midrule
\endhead
\midrule
\multicolumn{3}{r}{\textit{Continued on next page.}}\\
\endfoot
\bottomrule
\endlastfoot
\addlinespace[6pt]\multicolumn{3}{l}{\textbf{Species trees}}\\*
Skyline birth--death & (Stadler 2011) & birth=\allowbreak{}PerLineage(\allowbreak{}1.0)\allowbreak{}.\allowbreak{}changing\_at(\allowbreak{}\{0: 1.0,\allowbreak{} 3: 0.33\})\allowbreak{} \\
Diversity-dependent diversification & (Rabosky and Lovette 2008; Etienne et al. 2012) & birth=\allowbreak{}PerLineage(\allowbreak{}1.0)\allowbreak{}.\allowbreak{}scaled\_by(\allowbreak{}\newline{}  TotalDiversity(\allowbreak{}cap=\allowbreak{}200)\allowbreak{})\allowbreak{} \\
ClaDS (heritable rates) & (Maliet et al. 2019) & birth=\allowbreak{}PerLineage(\allowbreak{}1.0)\allowbreak{}.\allowbreak{}varying\_among(\allowbreak{}\textquotesingle{}lineages\textquotesingle{},\allowbreak{} Drift(\allowbreak{}LogNormal(\allowbreak{}0.0,\allowbreak{} 0.3)\allowbreak{})\allowbreak{})\allowbreak{} \\
Uncorrelated rates among lineages & --- & birth=\allowbreak{}PerLineage(\allowbreak{}1.0)\allowbreak{}.\allowbreak{}varying\_among(\allowbreak{}\textquotesingle{}lineages\textquotesingle{},\allowbreak{} LogNormal(\allowbreak{}0.0,\allowbreak{} 0.5)\allowbreak{})\allowbreak{} \\
Mass extinction & (Höhna 2015) & mass\_extinctions=\allowbreak{}[\allowbreak{}(\allowbreak{}3,\allowbreak{} 0.75)\allowbreak{}]\allowbreak{},\allowbreak{} total\_time=\allowbreak{}5.0 \\
Incomplete sampling; Poisson fossil recovery & (Stadler 2009; Heath et al. 2014; Gavryushkina et al. 2014) & sampling=\allowbreak{}0.5,\allowbreak{} fossils=\allowbreak{}0.1 \\
\addlinespace[6pt]\multicolumn{3}{l}{\textbf{Genomes}}\\*
Transfer from extinct lineages & (Szöllősi et al. 2013b) & transfer=\allowbreak{}PerCopy(\allowbreak{}0.5)\allowbreak{},\allowbreak{} run on the complete tree \\
Skyline genome rates & --- & inversion=\allowbreak{}PerLineage(\allowbreak{}5.0)\allowbreak{}.\allowbreak{}changing\_at(\allowbreak{}\{0: 1.0,\allowbreak{} 3: 0.2\})\allowbreak{} \\
Core and accessory gene content & (Tettelin et al. 2005) & loss=\allowbreak{}PerCopy(\allowbreak{}0.3)\allowbreak{}.\allowbreak{}varying\_among(\allowbreak{}\textquotesingle{}families\textquotesingle{},\allowbreak{} Gamma(\allowbreak{}shape=\allowbreak{}0.5,\allowbreak{} scale=\allowbreak{}2.0)\allowbreak{})\allowbreak{} \\
\addlinespace[6pt]\multicolumn{3}{l}{\textbf{Sequences and clocks}}\\*
HKY85 & (Hasegawa et al. 1985) & model=\allowbreak{}hky85(\allowbreak{}kappa=\allowbreak{}2.0,\allowbreak{} frequencies=\allowbreak{}(\allowbreak{}0.3,\allowbreak{} 0.2,\allowbreak{} 0.2,\allowbreak{} 0.3)\allowbreak{})\allowbreak{} \\
GTR & (Tavaré 1986) & model=\allowbreak{}gtr(\allowbreak{}exchangeabilities=\allowbreak{}(\allowbreak{}1.0,\allowbreak{} 2.0,\allowbreak{} \ldots{})\allowbreak{},\allowbreak{} frequencies=\allowbreak{}(\allowbreak{}0.3,\allowbreak{} \ldots{})\allowbreak{})\allowbreak{} \\
GY94 codon model & (Goldman and Yang 1994) & model=\allowbreak{}gy94(\allowbreak{}omega=\allowbreak{}0.1,\allowbreak{} kappa=\allowbreak{}2.0,\allowbreak{} code=\allowbreak{}11)\allowbreak{},\allowbreak{} length=\allowbreak{}60 \\
LG (also WAG, JTT, Dayhoff) & (Le and Gascuel 2008; Whelan and Goldman 2001; Jones et al. 1992; Dayhoff et al. 1978) & model=\allowbreak{}lg(\allowbreak{})\allowbreak{} \\
Gamma site rates with invariant sites & (Yang 1994; Gu et al. 1995) & model=\allowbreak{}hky85(\allowbreak{}kappa=\allowbreak{}2.0)\allowbreak{}.\allowbreak{}across\_sites(\allowbreak{}gamma\_shape=\allowbreak{}0.5,\allowbreak{} invariant=\allowbreak{}0.1)\allowbreak{} \\
Uncorrelated lognormal clock (UCLN) & (Drummond et al. 2006) & substitution=\allowbreak{}PerSite(\allowbreak{}1.0)\allowbreak{}.\allowbreak{}varying\_among(\allowbreak{}\textquotesingle{}lineages\textquotesingle{},\allowbreak{} LogNormal(\allowbreak{}0.0,\allowbreak{} 0.3)\allowbreak{})\allowbreak{} \\
Per-split inherited lognormal clock & (Thorne et al. 1998) & substitution=\allowbreak{}PerSite(\allowbreak{}1.0)\allowbreak{}.\allowbreak{}varying\_among(\allowbreak{}\textquotesingle{}lineages\textquotesingle{},\allowbreak{} Drift(\allowbreak{}LogNormal(\allowbreak{}0.0,\allowbreak{} 0.3)\allowbreak{})\allowbreak{})\allowbreak{} \\
\addlinespace[6pt]\multicolumn{3}{l}{\textbf{Traits}}\\*
Brownian motion (BM) & (Felsenstein 1985) & simulate\_continuous(\allowbreak{}tree,\allowbreak{} start=\allowbreak{}0.0,\allowbreak{} rate=\allowbreak{}1.0)\allowbreak{} \\
Ornstein--Uhlenbeck (OU) & (Hansen 1997; Butler and King 2004) & reverts\_to=\allowbreak{}2.0,\allowbreak{} pull=\allowbreak{}0.5 \\
Stepwise early-burst approximation & (Harmon et al. 2010) & rate=\allowbreak{}PerLineage(\allowbreak{}1.0)\allowbreak{}.\allowbreak{}changing\_at(\allowbreak{}\{0: 1.0,\allowbreak{} 1: 0.61,\allowbreak{} 2: 0.37,\allowbreak{} 3: 0.22,\allowbreak{} 4: 0.14\})\allowbreak{} \\
Multi-optimum OU (OUM) & (Beaulieu et al. 2012) & regimes=\allowbreak{}habitat,\allowbreak{} reverts\_to=\allowbreak{}\{\textquotedbl{}cave\textquotedbl{}: -1.0,\allowbreak{} \textquotedbl{}surface\textquotedbl{}: 3.0\},\allowbreak{} pull=\allowbreak{}0.5 \\
Mk (discrete-state Markov) & (Lewis 2001) & simulate\_discrete(\allowbreak{}tree,\allowbreak{} states=\allowbreak{}[\allowbreak{}\textquotedbl{}marine\textquotedbl{},\allowbreak{} \textquotedbl{}terrestrial\textquotedbl{}]\allowbreak{},\allowbreak{} switch=\allowbreak{}0.1)\allowbreak{} \\
Threshold (liability) & (Felsenstein 2012) & states=\allowbreak{}[\allowbreak{}\textquotedbl{}absent\textquotedbl{},\allowbreak{} \textquotedbl{}present\textquotedbl{}]\allowbreak{},\allowbreak{} liability=\allowbreak{}1.0,\allowbreak{} threshold=\allowbreak{}0.0 \\
\addlinespace[6pt]\multicolumn{3}{l}{\textbf{Dependent runs}}\\*
Trait-dependent rate of molecular evolution & (Lartillot and Poujol 2011) & substitution=\allowbreak{}PerSite(\allowbreak{}0.05)\allowbreak{}.\allowbreak{}scaled\_by(\allowbreak{}habitat,\allowbreak{} \{\textquotedbl{}hot\textquotedbl{}: 3.0,\allowbreak{} \textquotedbl{}cold\textquotedbl{}: 1.0\})\allowbreak{} \\
BiSSE & (Maddison et al. 2007) & birth=\allowbreak{}PerLineage(\allowbreak{}1.0)\allowbreak{}.\allowbreak{}scaled\_by(\allowbreak{}\textquotesingle{}trait\textquotesingle{},\allowbreak{} \{\textquotedbl{}small\textquotedbl{}: 1.0,\allowbreak{} \textquotedbl{}large\textquotedbl{}: 2.0\})\allowbreak{},\allowbreak{} map death in the same way,\allowbreak{} using joint.\allowbreak{}simulate(\allowbreak{}species.\allowbreak{}birth\_death(\allowbreak{}\ldots{})\allowbreak{},\allowbreak{} traits.\allowbreak{}discrete(\allowbreak{}\ldots{})\allowbreak{})\allowbreak{} \\
MuSSE & (FitzJohn 2012) & scaled\_by(\allowbreak{}\textquotesingle{}trait\textquotesingle{},\allowbreak{} \{\textquotedbl{}low\textquotedbl{}: 0.5,\allowbreak{} \textquotedbl{}mid\textquotedbl{}: 1.0,\allowbreak{} \textquotedbl{}high\textquotedbl{}: 2.0\})\allowbreak{} with traits.\allowbreak{}discrete(\allowbreak{}states=\allowbreak{}[\allowbreak{}\textquotedbl{}low\textquotedbl{},\allowbreak{} \textquotedbl{}mid\textquotedbl{},\allowbreak{} \textquotedbl{}high\textquotedbl{}]\allowbreak{},\allowbreak{} \ldots{})\allowbreak{} \\
Restricted cladogenetic trait shifts & (Goldberg and Igić 2012) & traits.\allowbreak{}discrete(\allowbreak{}\ldots{},\allowbreak{} switch=\allowbreak{}0.1,\allowbreak{} at\_speciation=\allowbreak{}0.2)\allowbreak{} with trait-dependent birth \\
QuaSSE & (FitzJohn 2010) & birth=\allowbreak{}PerLineage(\allowbreak{}0.4)\allowbreak{}.\allowbreak{}scaled\_by(\allowbreak{}\textquotesingle{}trait\textquotesingle{},\allowbreak{} Curve(\allowbreak{}lambda x: math.\allowbreak{}exp(\allowbreak{}0.5 * x)\allowbreak{})\allowbreak{},\allowbreak{} step=\allowbreak{}0.05)\allowbreak{} with traits.\allowbreak{}continuous(\allowbreak{}\ldots{})\allowbreak{} \\
\end{longtable}
\endgroup
{\footnotesize Notes. PerLineage, PerCopy and PerSite specify whether rates are counted per lineage, per gene copy or per site. Rate modifiers can be combined to specify time schedules and variation among lineages. Uncorrelated lineage rates omit Drift. Serializable rate expressions can be used in Python, on the command line and in TOML parameter files; Python callbacks require the Python API. State-dependent diversification requires a joint run that generates the species tree. The trait-dependent sequence-rate example is conditioned on a previously simulated trait history. Full scripts and validation results are included in Supplementary Data S1.\par}
