## Supplementary material for "ZOMBI2: simulating dependent evolution across species, genomes, sequences and traits": performance-tables.tex

\begin{table}[p]\centering\small
\caption{Runtime comparison including complete gene-tree construction. Values are medians of seven paired runs for ZOMBI2 0.64.2 and AsymmeTree 2.3.1. The ratio is the AsymmeTree median divided by the ZOMBI2 median.}
\begin{tabular}{rrrrr}\toprule
Species tips & Initial families & ZOMBI2 (s) & AsymmeTree (s) & Ratio \\\midrule
200 & 50 & 0.092 & 0.127 & 1.38 \\
200 & 100 & 0.222 & 0.262 & 1.18 \\
200 & 200 & 0.476 & 0.611 & 1.28 \\
200 & 400 & 1.170 & 1.333 & 1.14 \\
100 & 100 & 0.093 & 0.122 & 1.31 \\
400 & 100 & 0.561 & 0.756 & 1.35 \\
800 & 100 & 1.563 & 2.301 & 1.47 \\
\bottomrule\end{tabular}\end{table}
\begin{table}[p]\centering\small
\caption{Scaling benchmarks for ZOMBI2 0.64.2. Values are median runtimes from three repeats per point. Species-tree runs used separate processes; genome configurations and timing boundaries are defined in Section S3.1.}
\begin{tabular}{lrr}\toprule
Configuration & Species tips & Median runtime (s) \\\midrule
Species tree & 1,000 & 0.005 \\
Species tree & 10,000 & 0.047 \\
Species tree & 100,000 & 0.524 \\
Species tree & 500,000 & 2.824 \\
Species tree & 1,000,000 & 5.899 \\
Family genome & 100 & 0.015 \\
Family genome & 300 & 0.056 \\
Family genome & 1,000 & 0.303 \\
Family genome & 3,000 & 2.408 \\
Family genome & 10,000 & 22.440 \\
Gene-order genome & 100 & 0.020 \\
Gene-order genome & 300 & 0.106 \\
Gene-order genome & 1,000 & 0.271 \\
Gene-order genome & 3,000 & 1.198 \\
Nucleotide genome & 100 & 1.240 \\
Nucleotide genome & 300 & 3.583 \\
Nucleotide genome & 1,000 & 11.805 \\
Nucleotide genome & 3,000 & 34.787 \\
\bottomrule\end{tabular}\end{table}
\clearpage
