## Supplementary figures and images for "ZOMBI2: simulating dependent evolution across species, genomes, sequences and traits"

### bisse.pdf

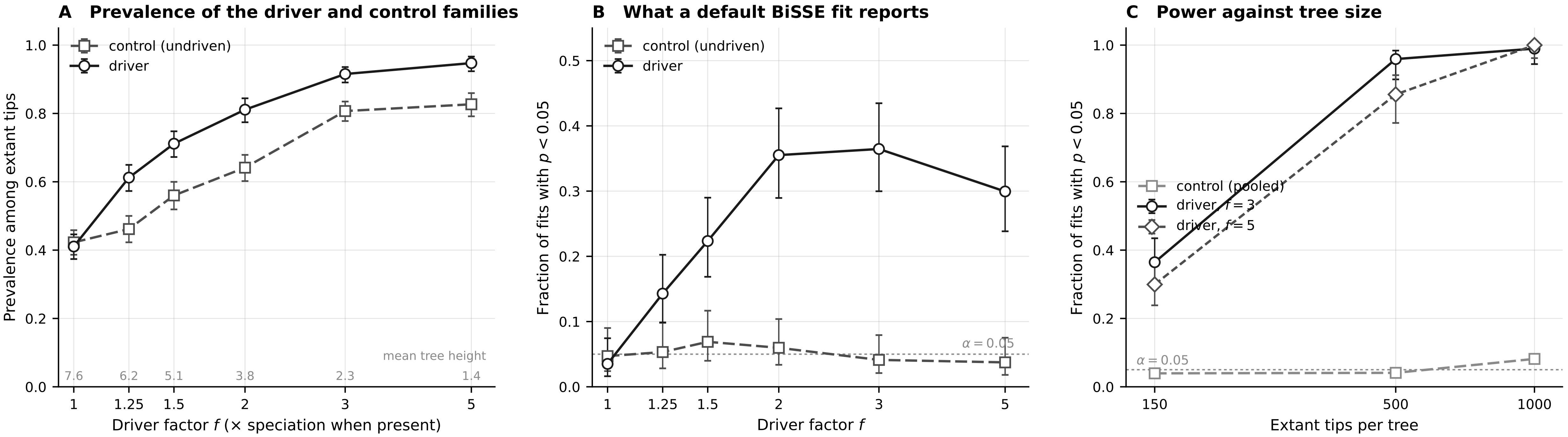

A Prevalence of the driver and control families
control (undriven)
driver
Prevalence among extant tips
0.0
0.2
0.4
0.6
0.8
1.0
mean tree height
7.6
6.2
5.1
3.8
2.3
1.4
1
1.25
1.5
2
3
5
Driver factor $f$ (× speciation when present)
B What a default BiSSE fit reports
control (undriven)
driver
Fraction of fits with $p < 0.05$
0.0
0.1
0.2
0.3
0.4
0.5
$\alpha = 0.05$
1
1.25
1.5
2
3
5
Driver factor $f$
C Power against tree size
control (pooled)
driver, $f = 3$
driver, $f = 5$
Fraction of fits with $p < 0.05$
0.0
0.2
0.4
0.6
0.8
1.0
$\alpha = 0.05$
150
500
1000
Extant tips per tree

### bisse.png

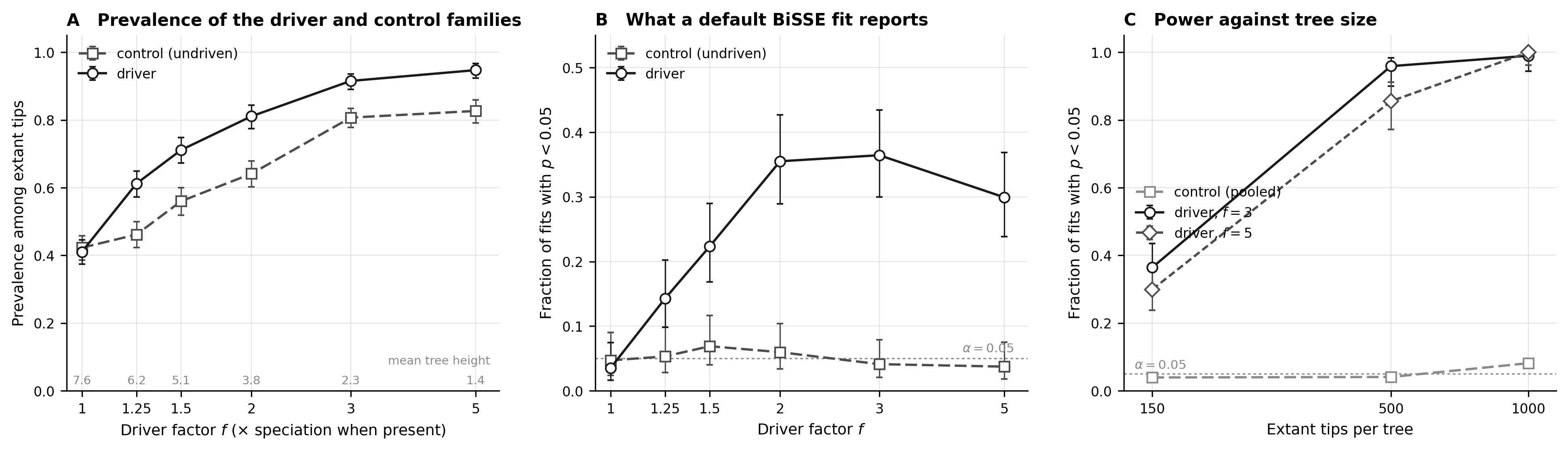

### bisse_a.png

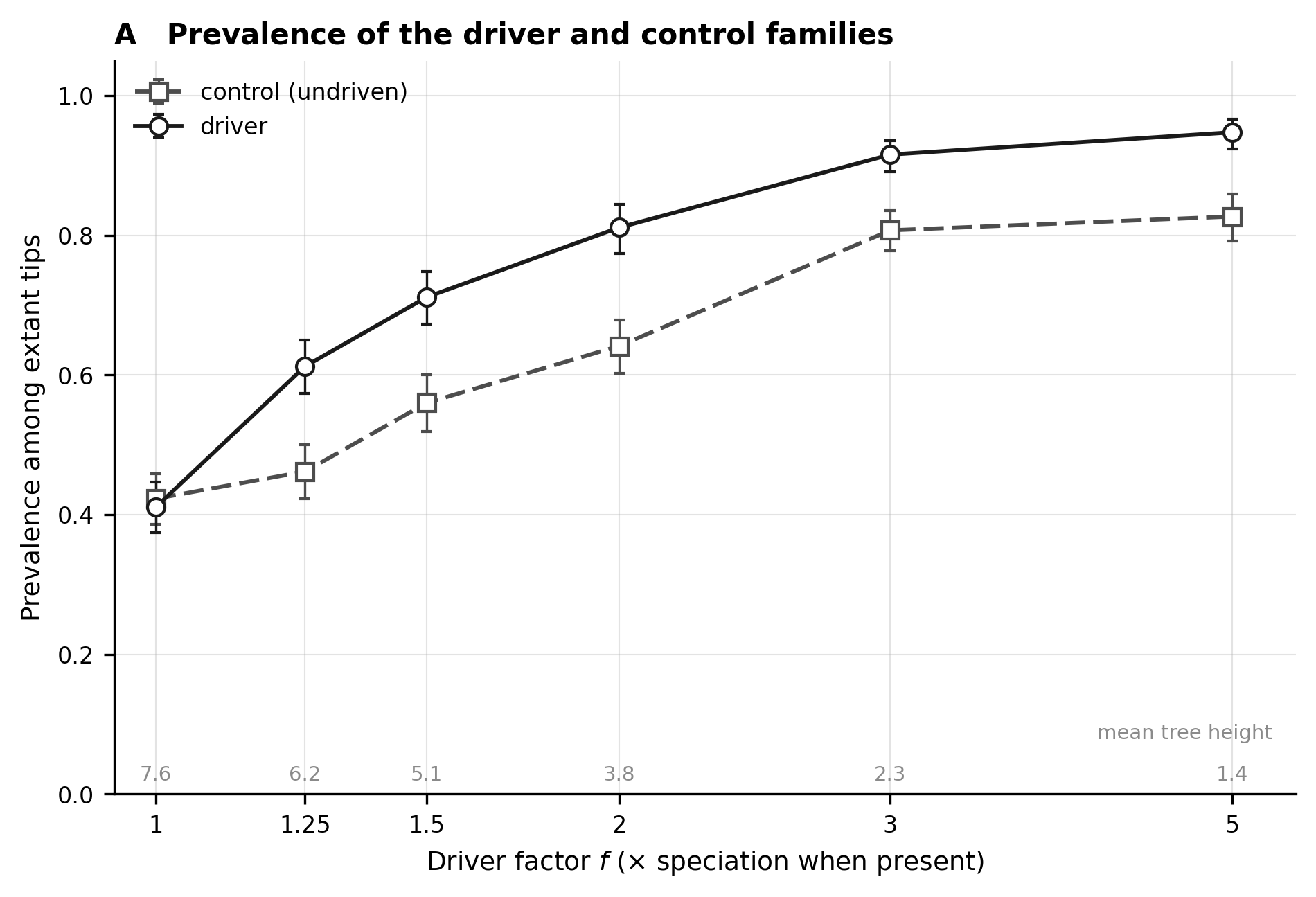

### bisse_b.png

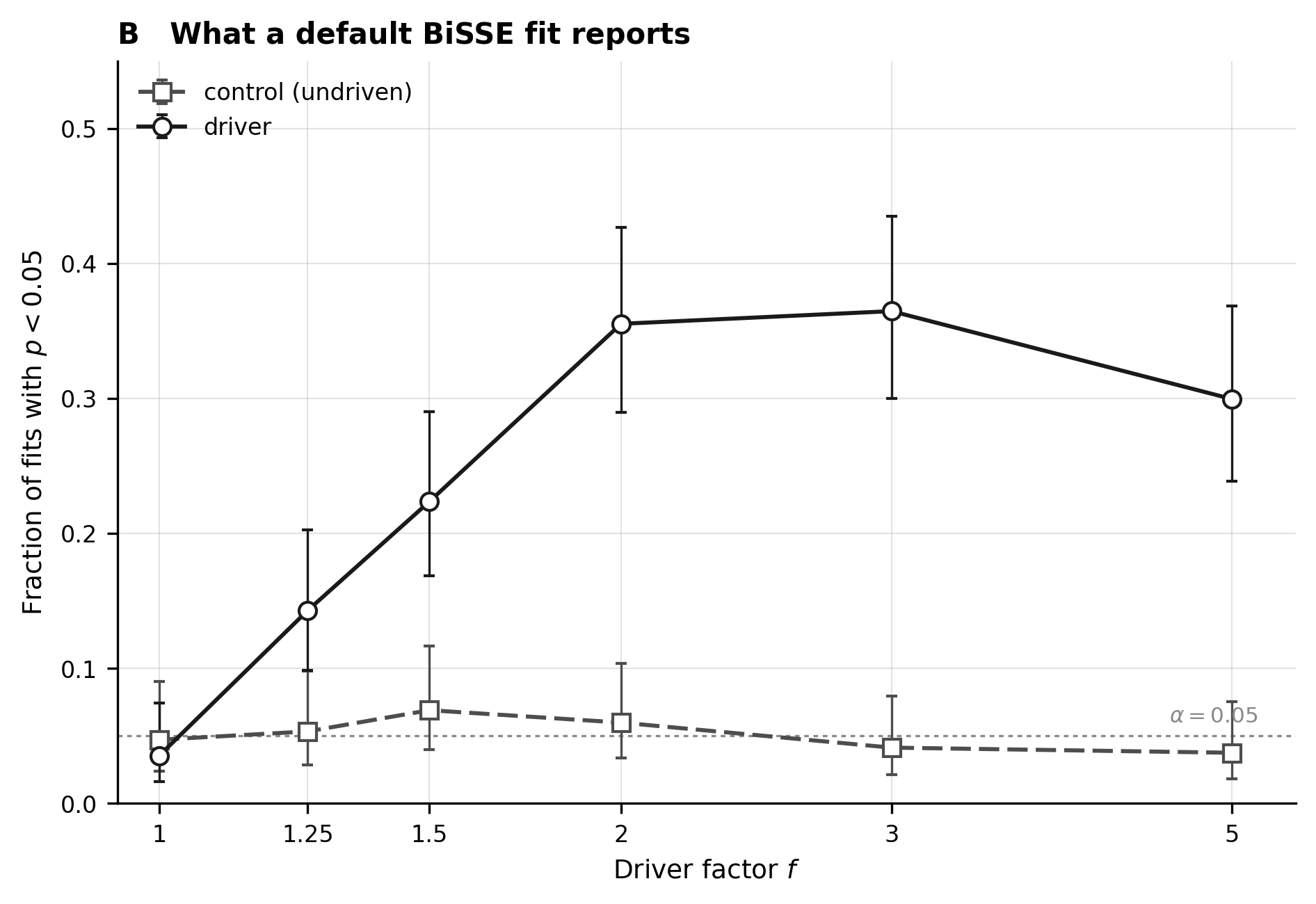

### bisse_c.png

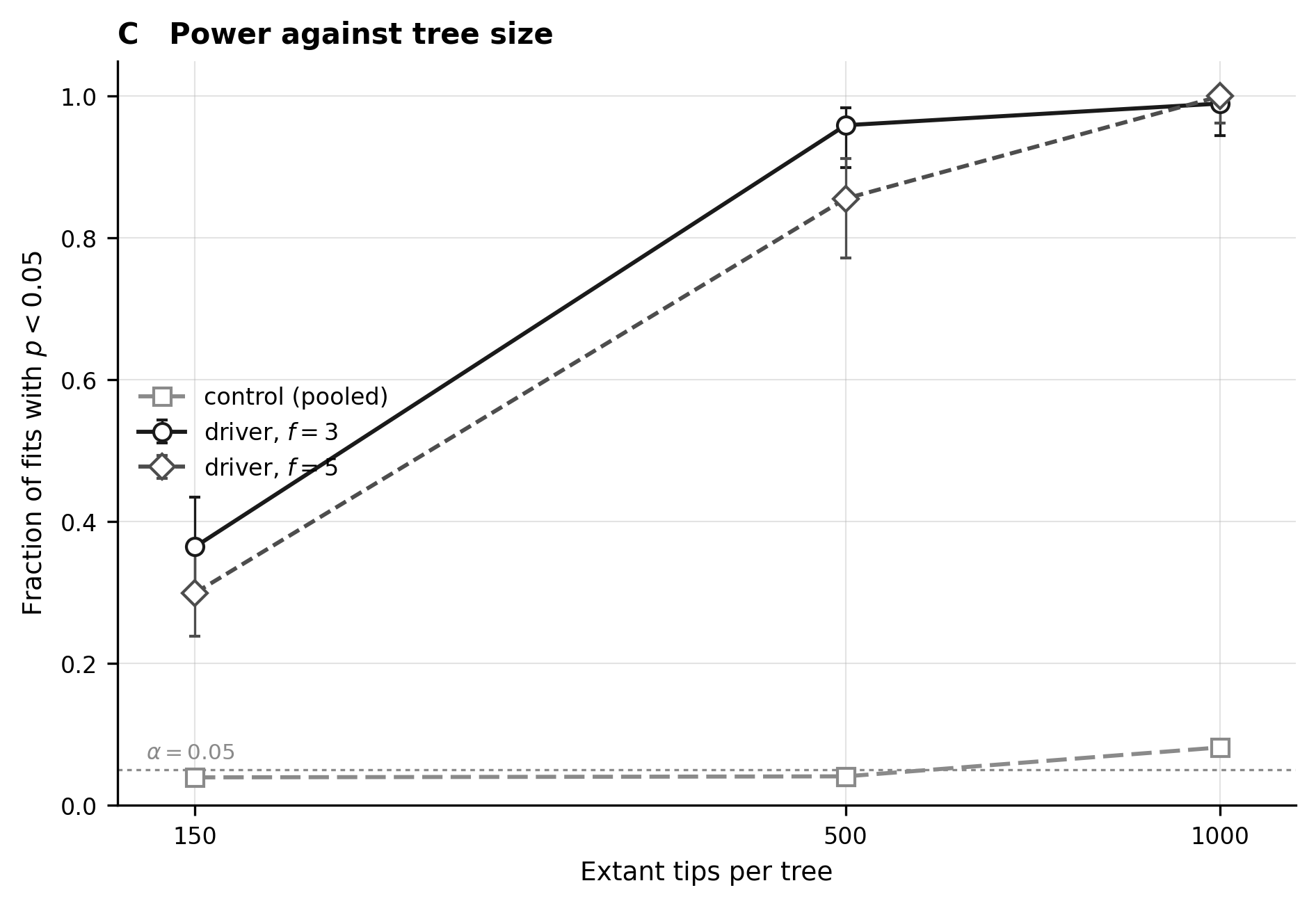

### casestudy_bisse-before.pdf

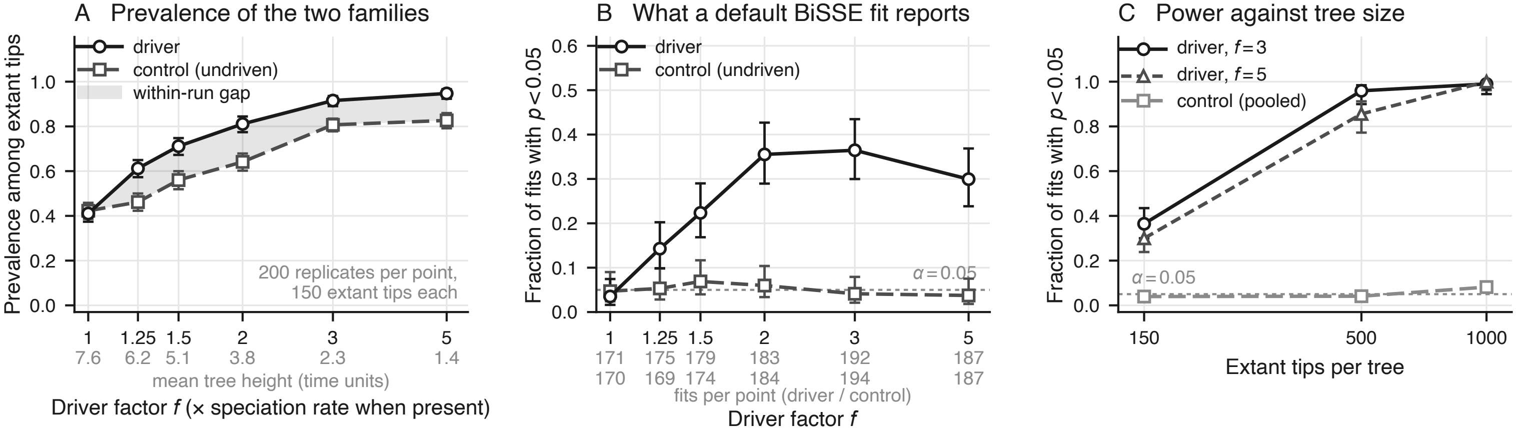


zombi2 0.42.2 @c70d8dd · python 3.12.2 · numpy 1.26.4 · 1,800 joint runs · 2,965 BiSSE fits (diversitree) · master seed 20260802

### casestudy_bisse-before.png

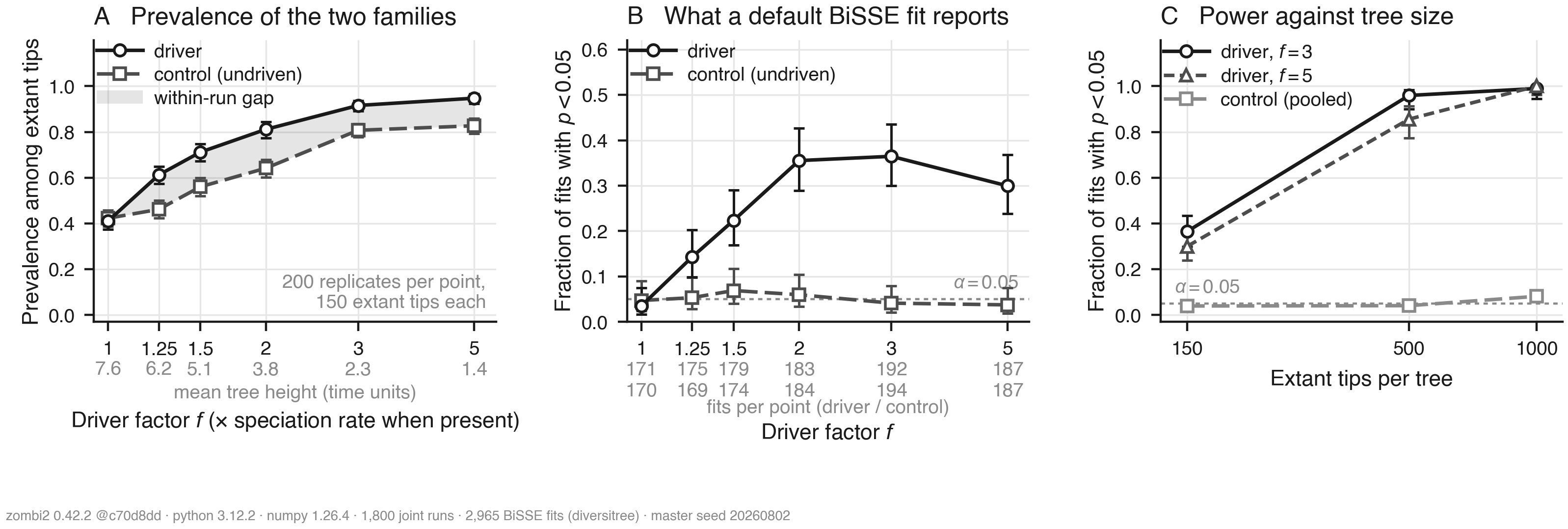

### casestudy_bisse.pdf

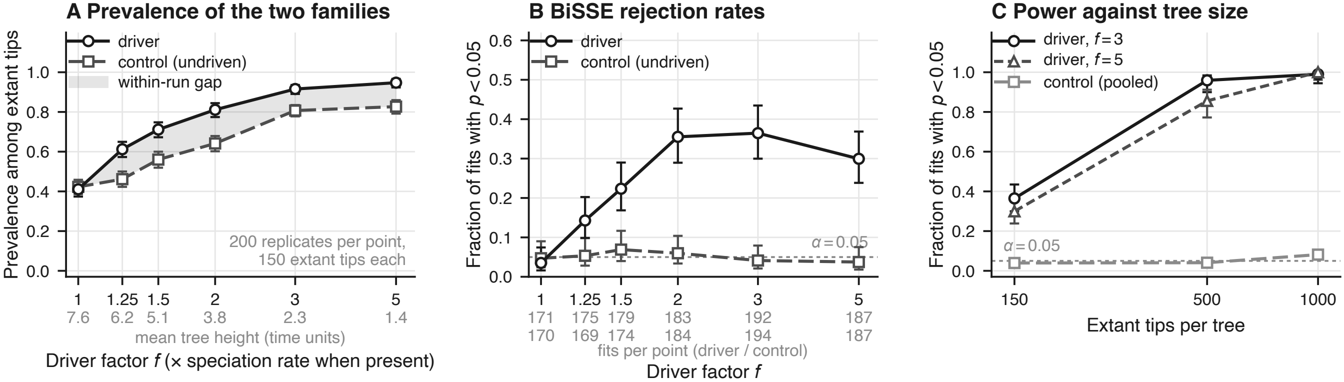



zombi2 0.42.2 @c70d8dd · python 3.12.2 · numpy 1.26.4 · 1,800 joint runs · 2,947 estimable BiSSE fits (diversitree) · master seed 20260802

### casestudy_bisse.png

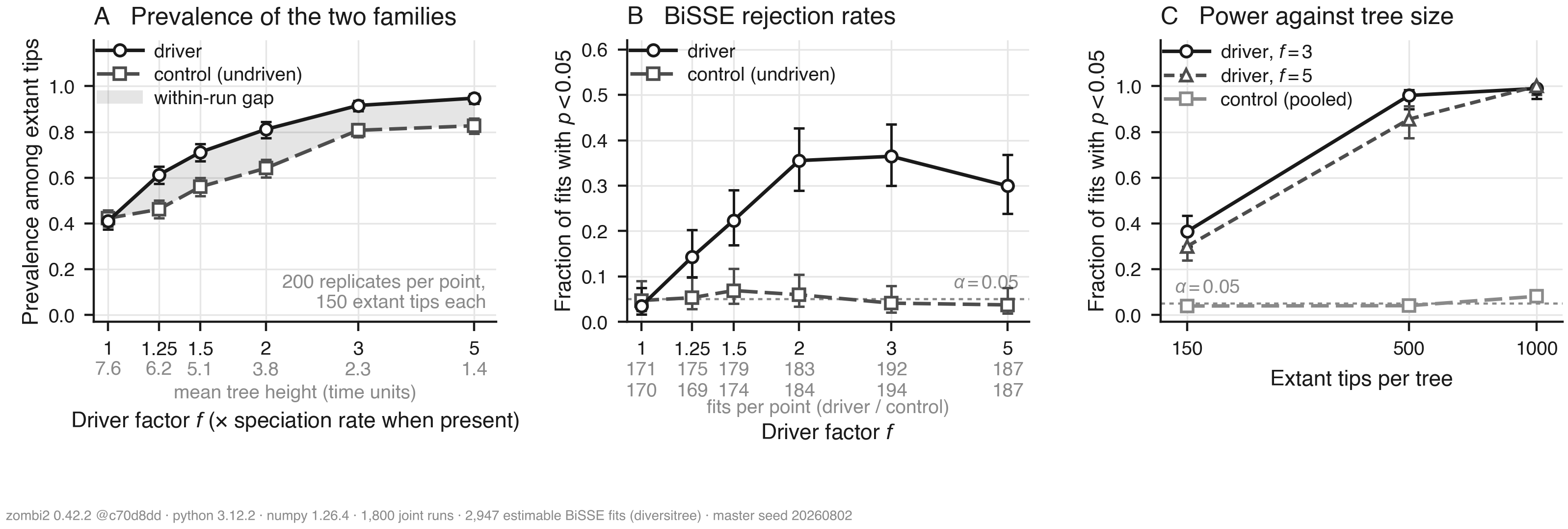

### dependencies.pdf

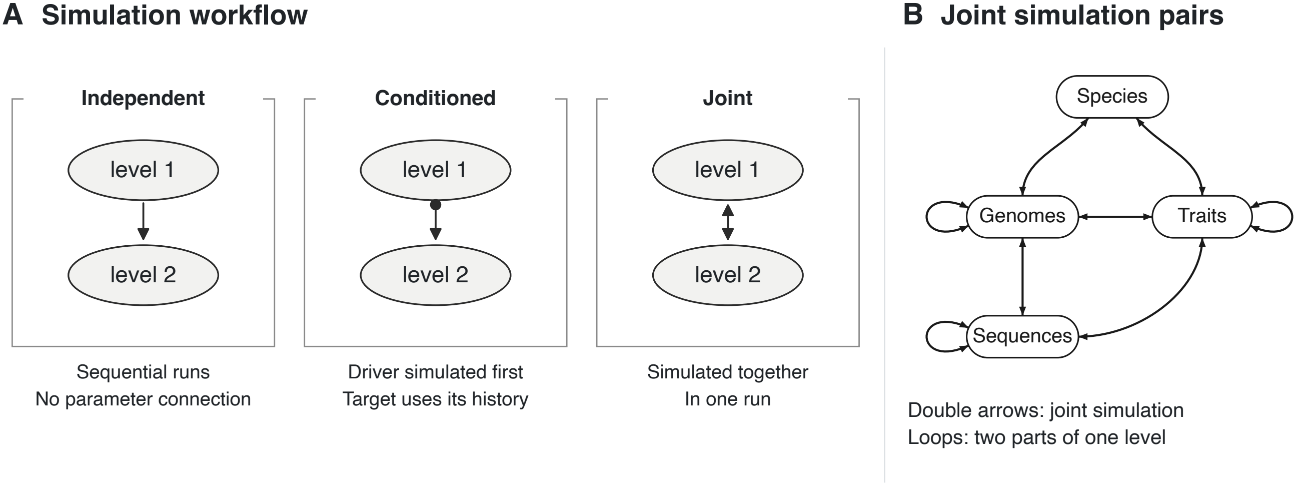

A Simulation workflow
Independent
level 1
level 2
Sequential runs
No parameter connection
Conditioned
level 1
level 2
Driver simulated first
Target uses its history
Joint
level 1
level 2
Simulated together
In one run
B Joint simulation pairs
Species
Genomes
Traits
Sequences
Double arrows: joint simulation
Loops: two parts of one level

### dependencies.png

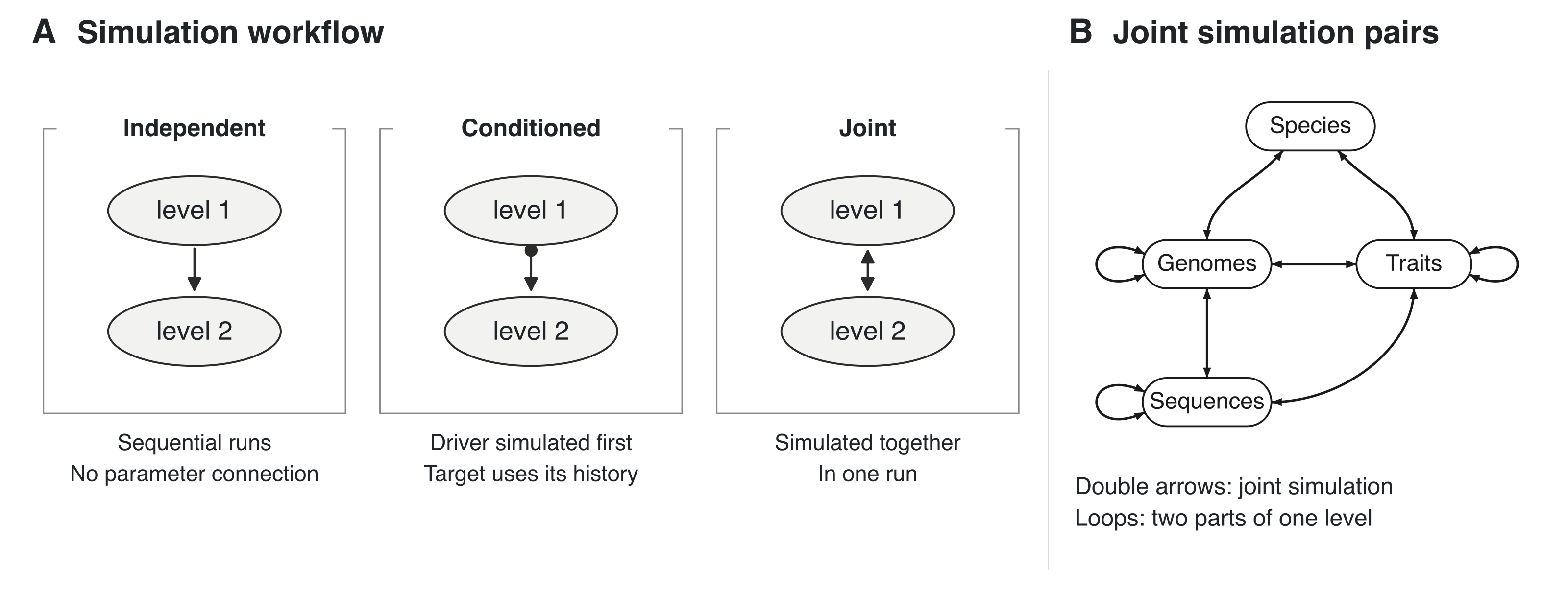

### feedback-revised.png

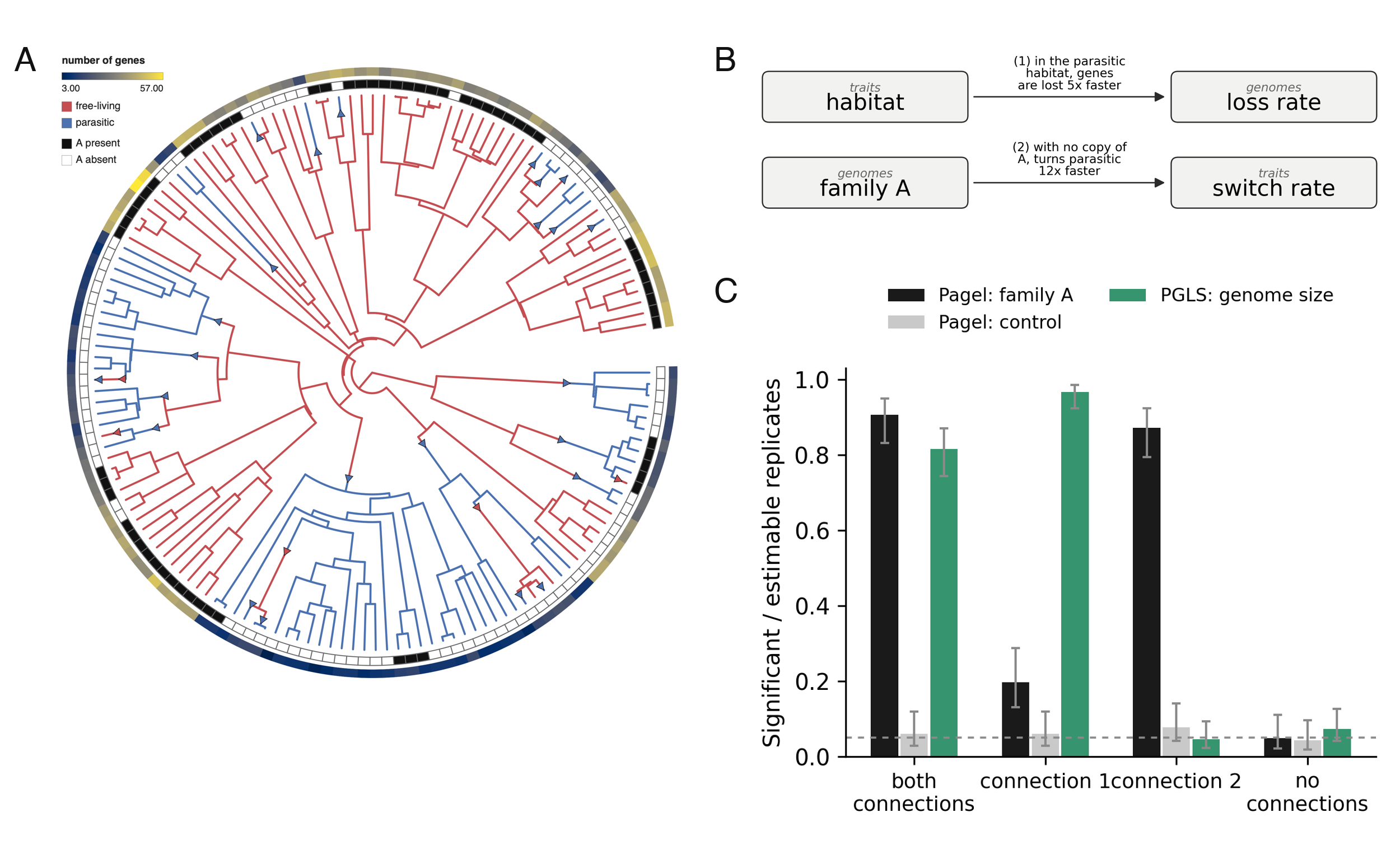

### feedback-sensitivity.pdf

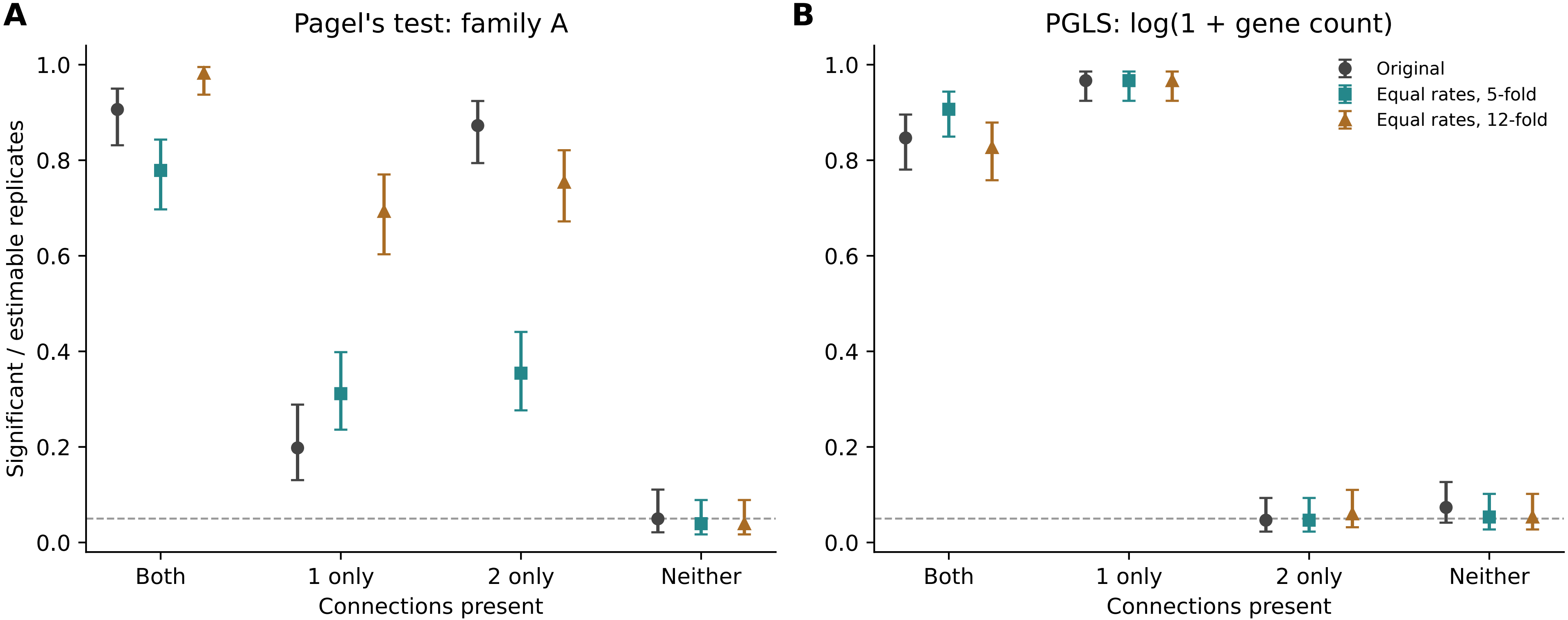

A
Pagel's test: family A
Significant / estimable replicates
1.0
0.8
0.6
0.4
0.2
0.0
Both
1 only
2 only
Neither
Connections present
B
PGLS: log(1 + gene count)
1.0
0.8
0.6
0.4
0.2
0.0
Both
1 only
2 only
Neither
Connections present
Original
Equal rates, 5-fold
Equal rates, 12-fold

### feedback-sensitivity.png

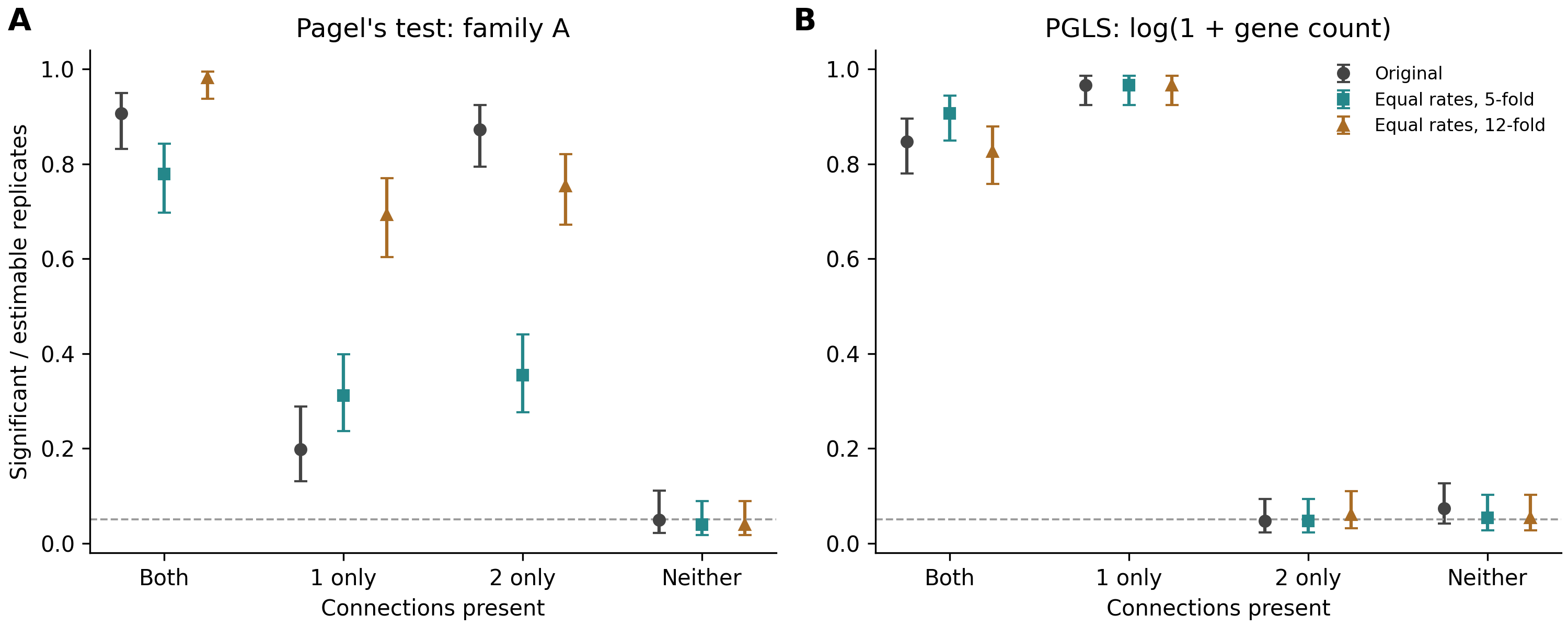

### Figure-1C-current.pdf

#### C Sequences

Gene tree and 60-site DNA alignment for family 1

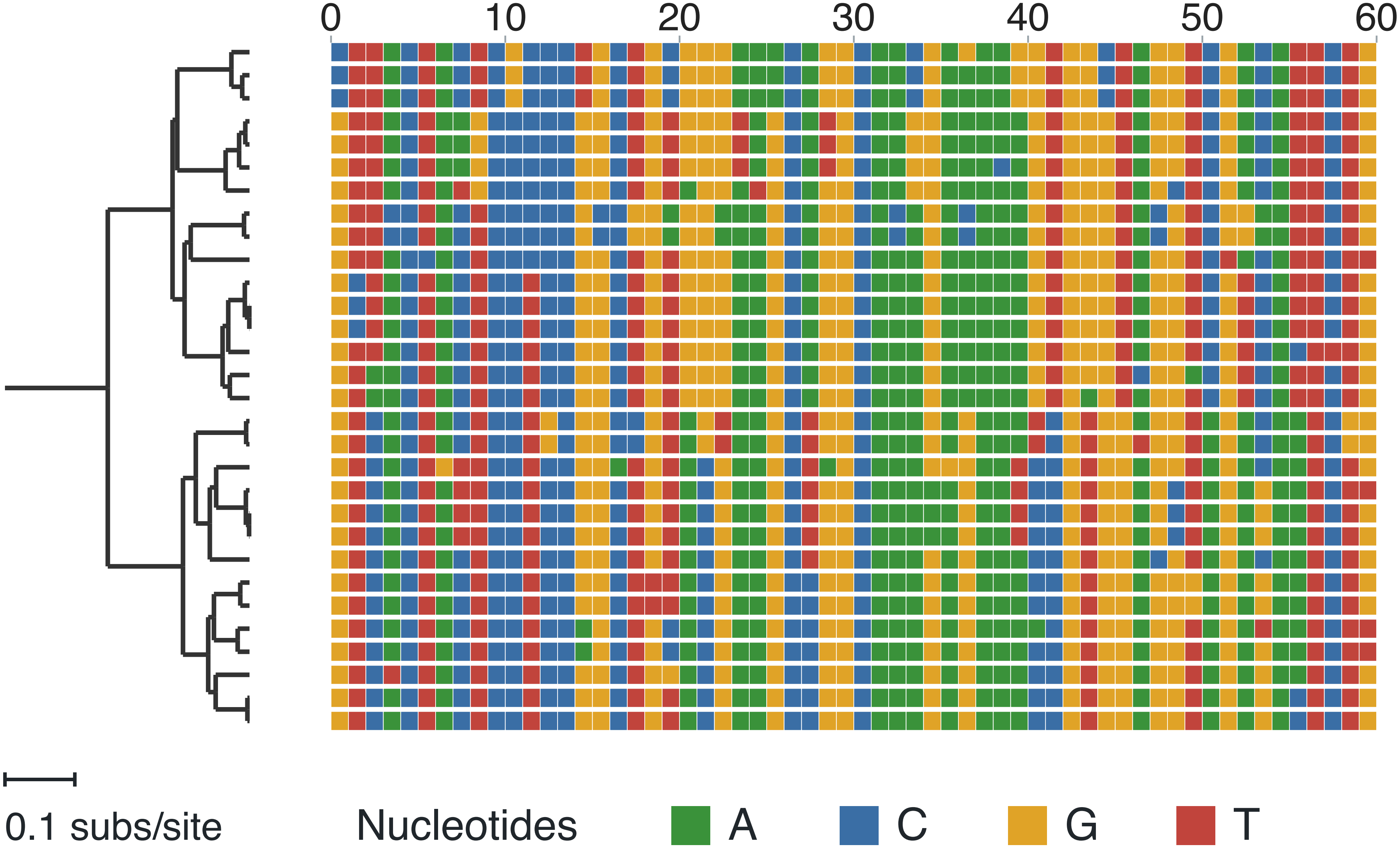

### Figure-1C-current.png

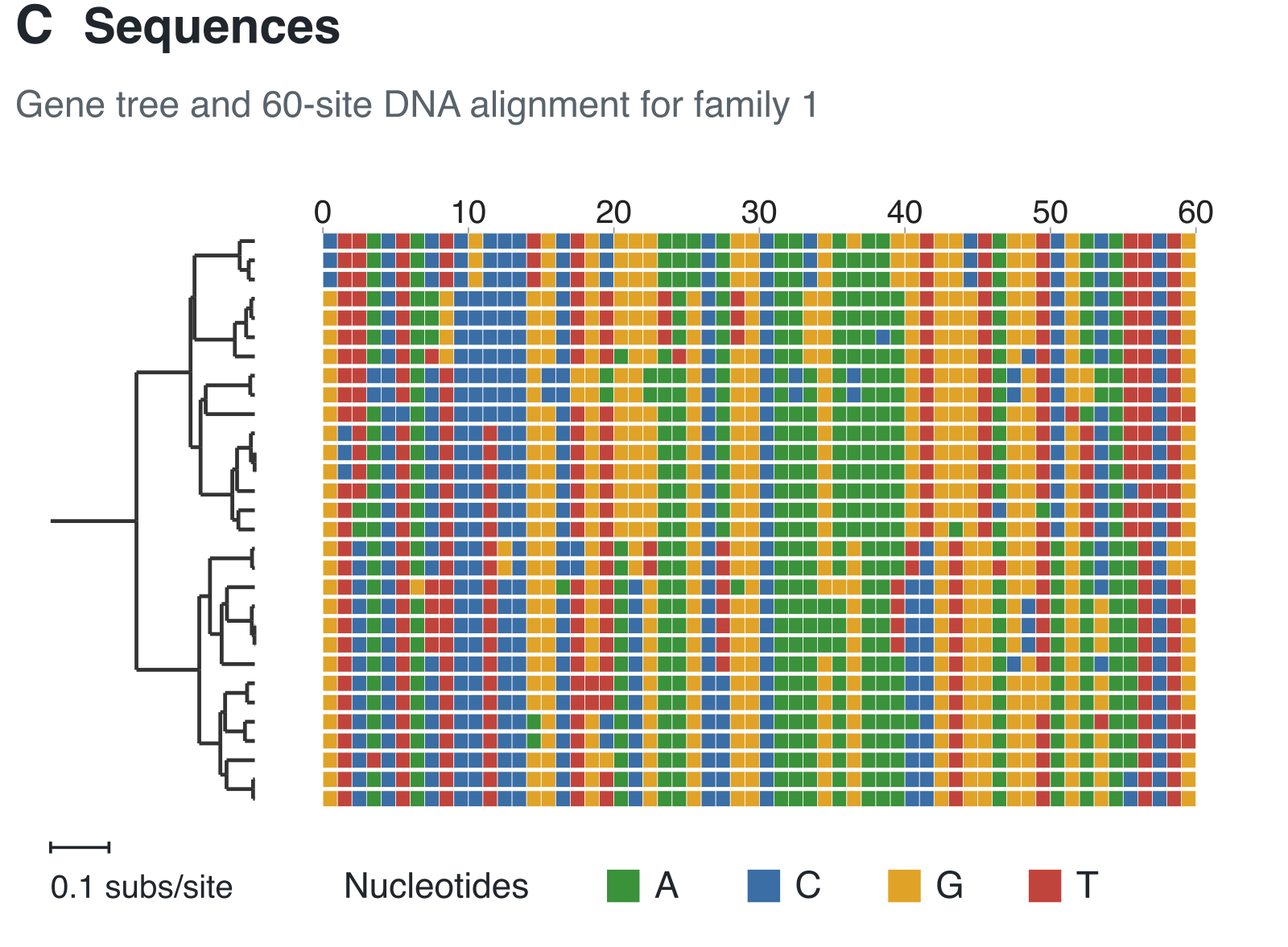

### Figure-1C-proposed.pdf

#### C Sequences

Gene tree and 72-column DNA alignment for family 1

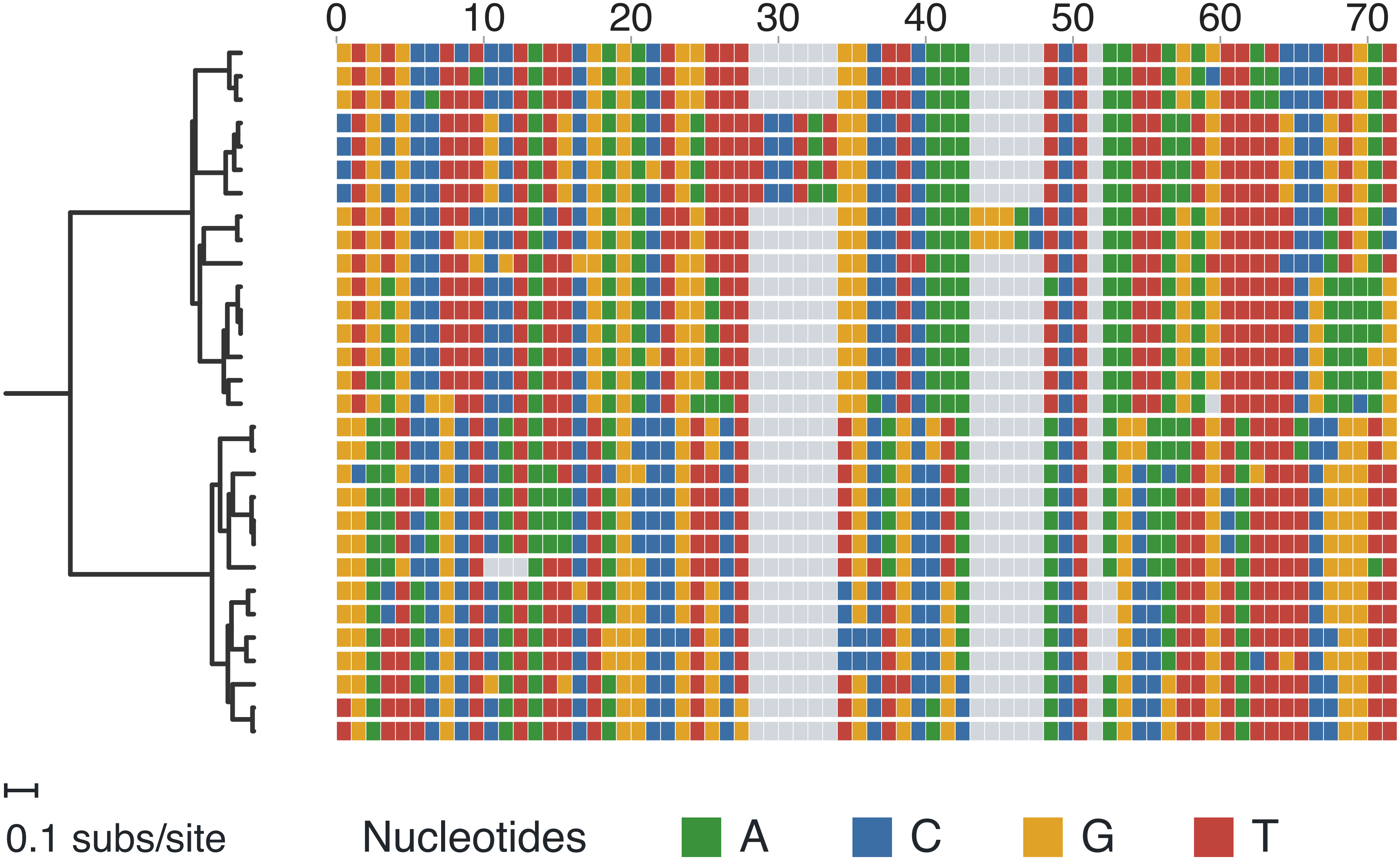

### Figure-1C-proposed.png

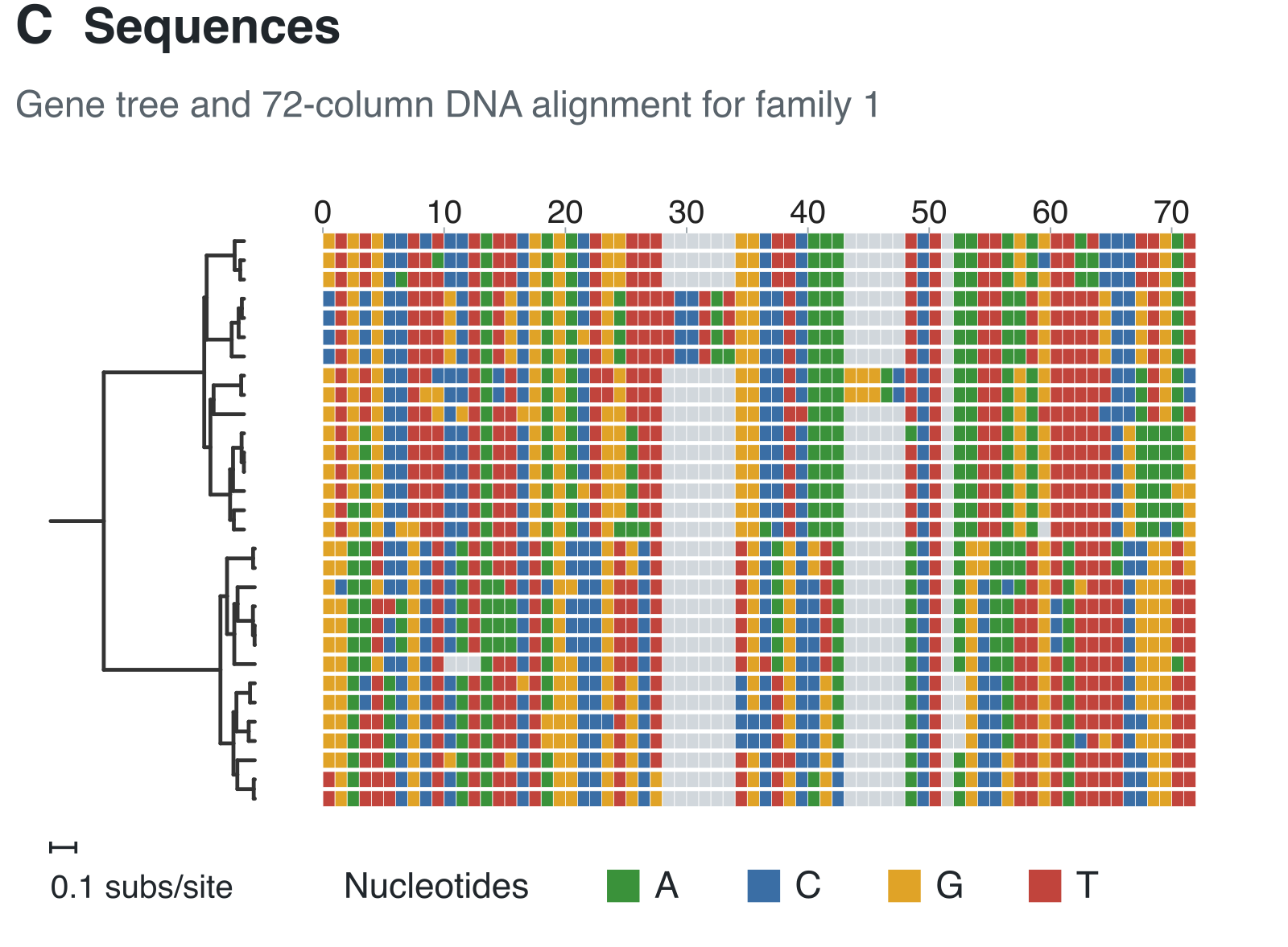

### gene_drives_trait.png

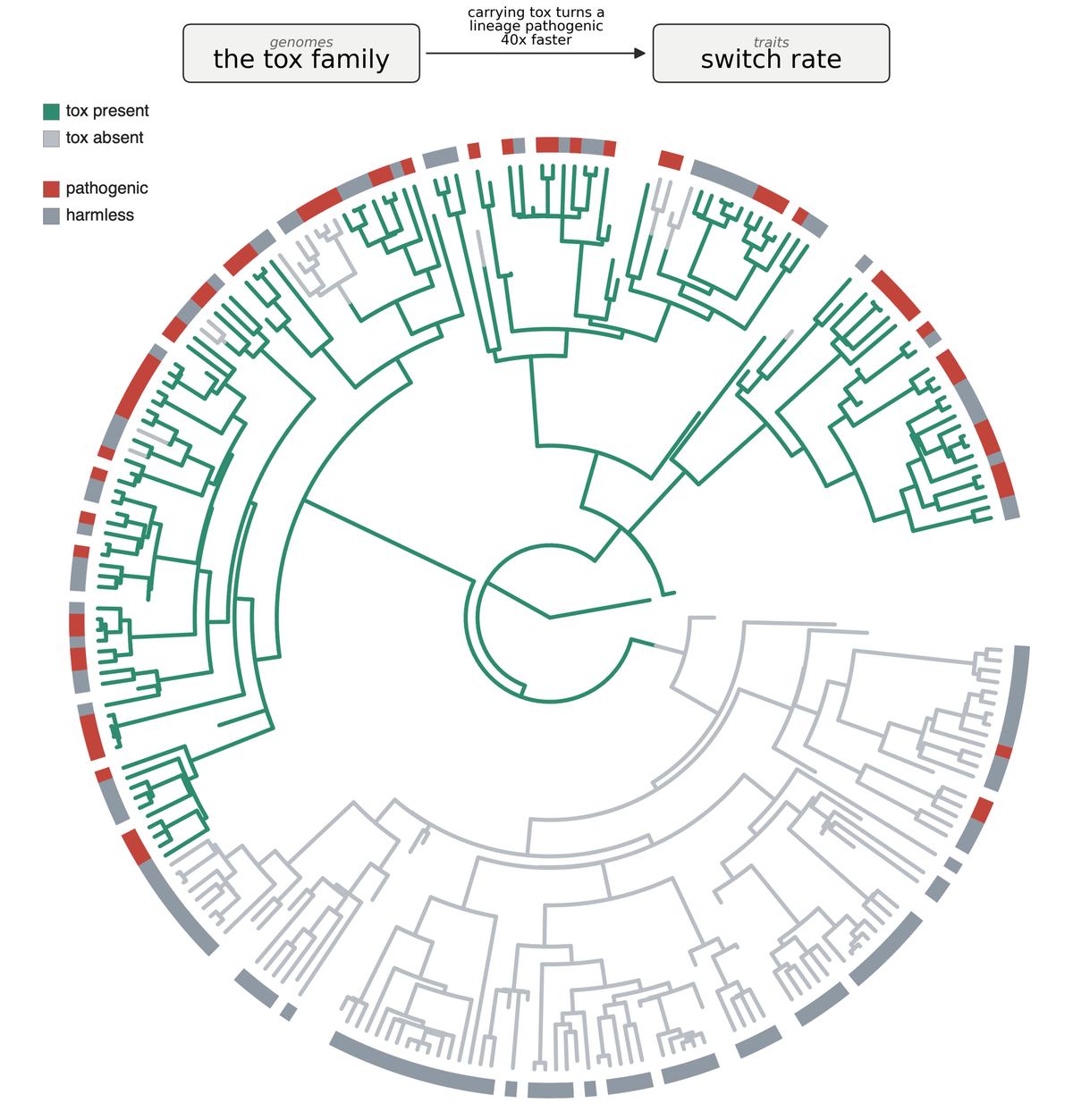

### module_drives_motility.png

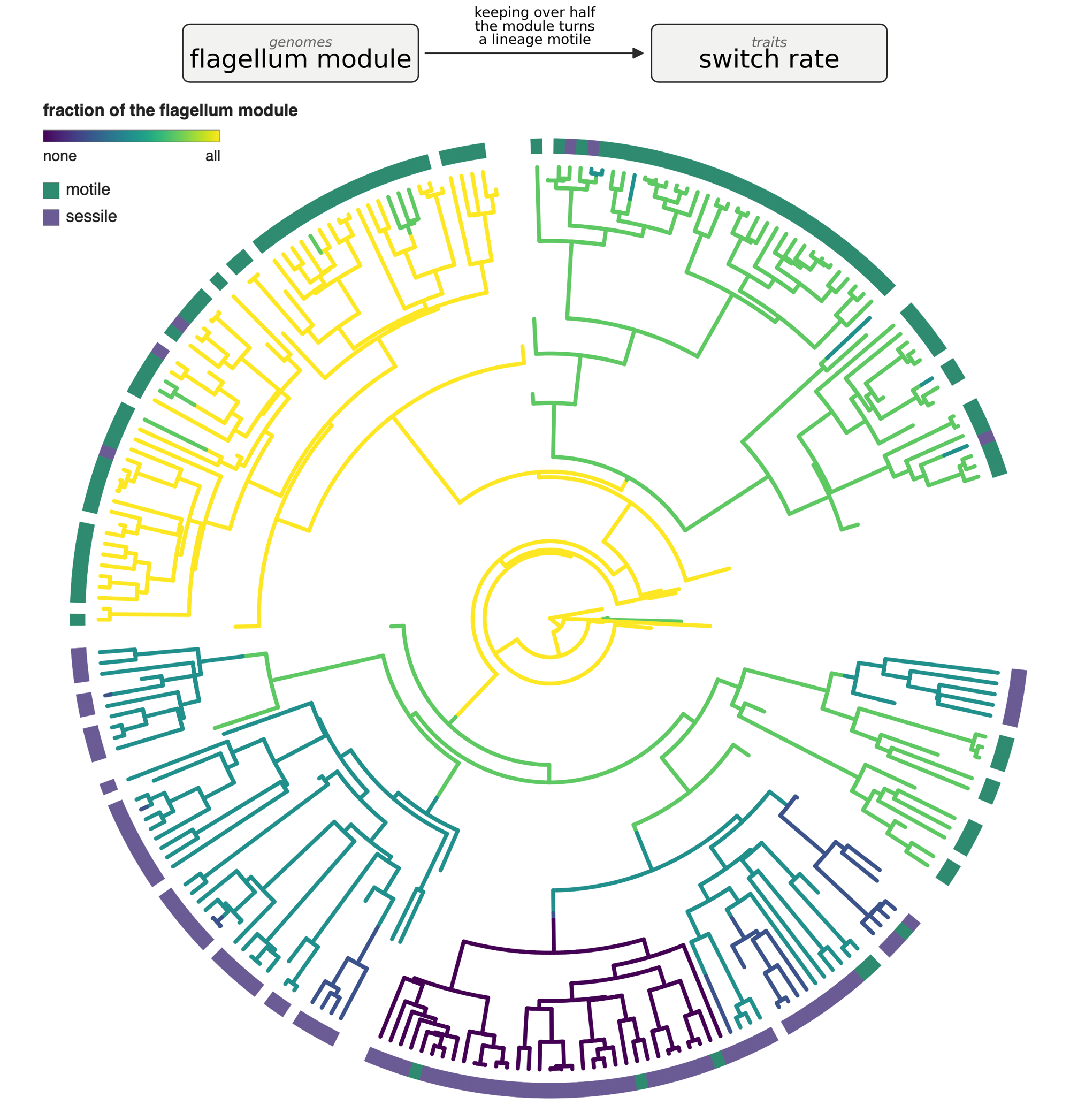

### panel_a.png

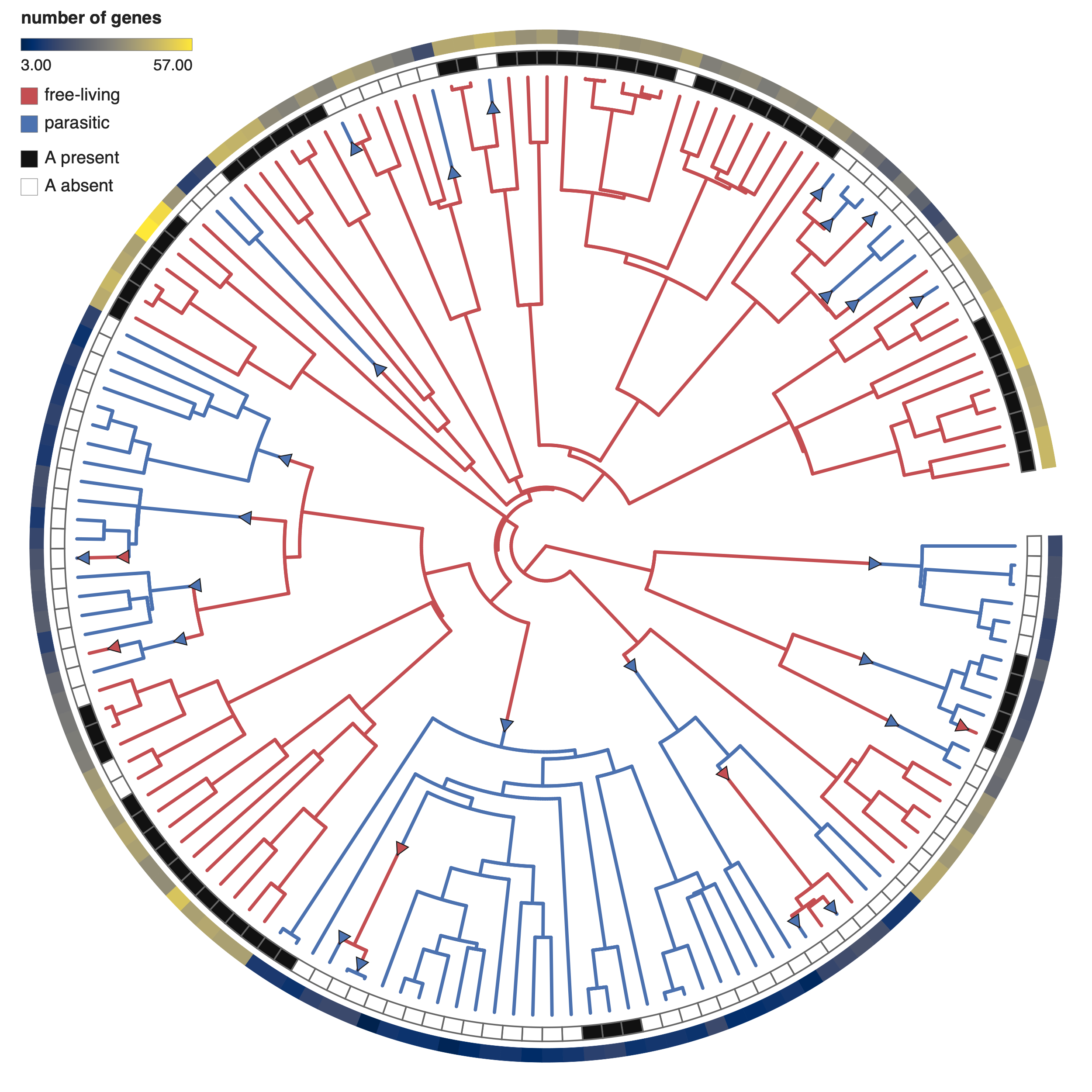

### panel_b.png

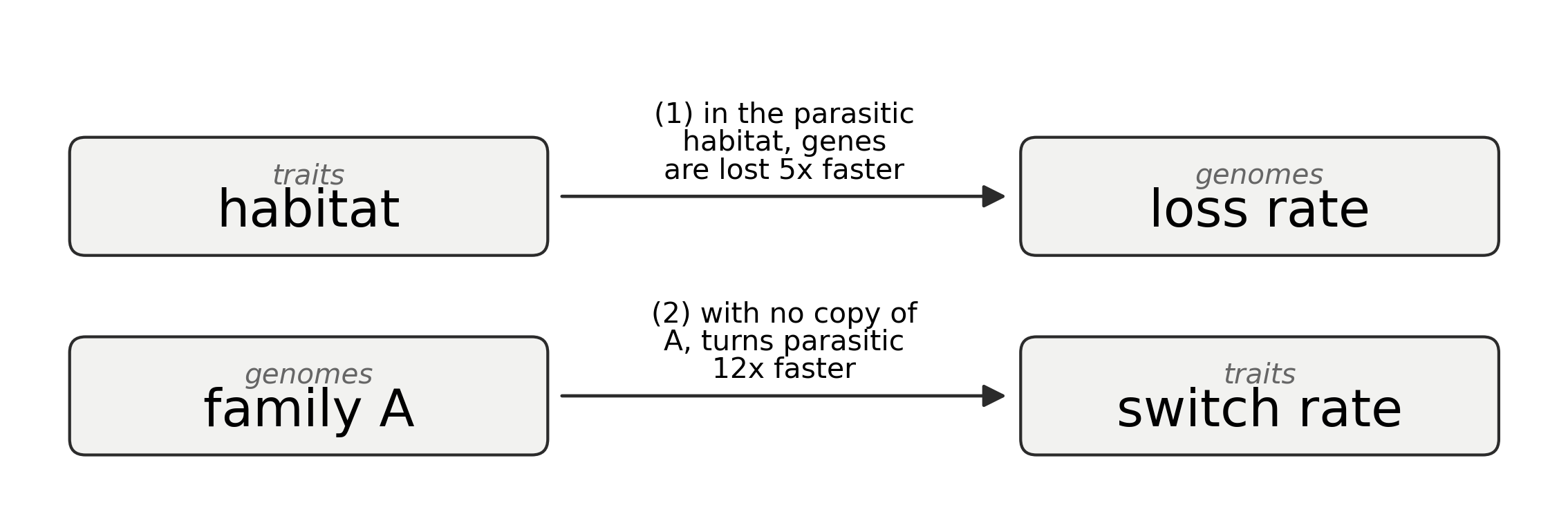

### panel_d.png

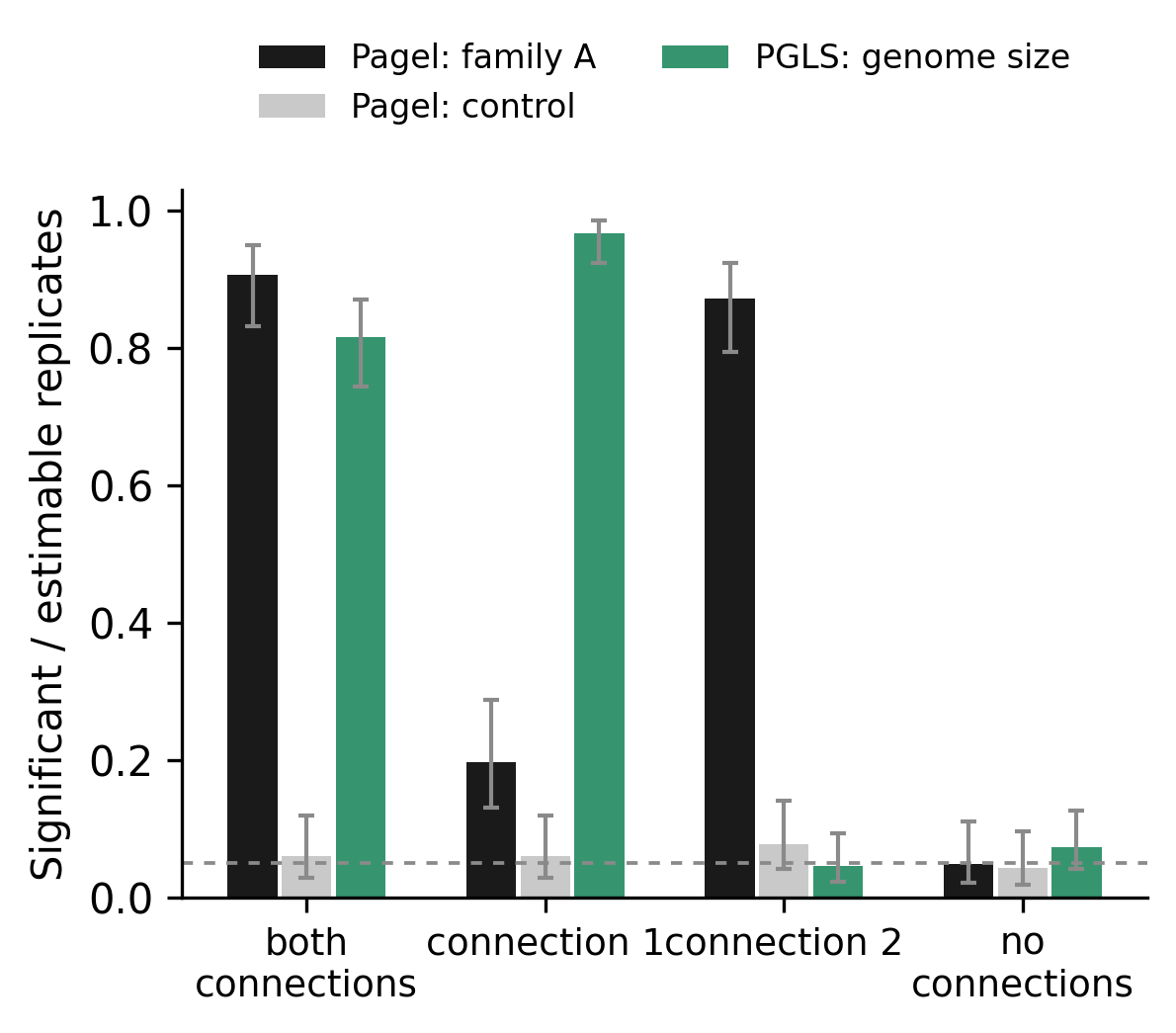

### performance-v0.54.0.pdf

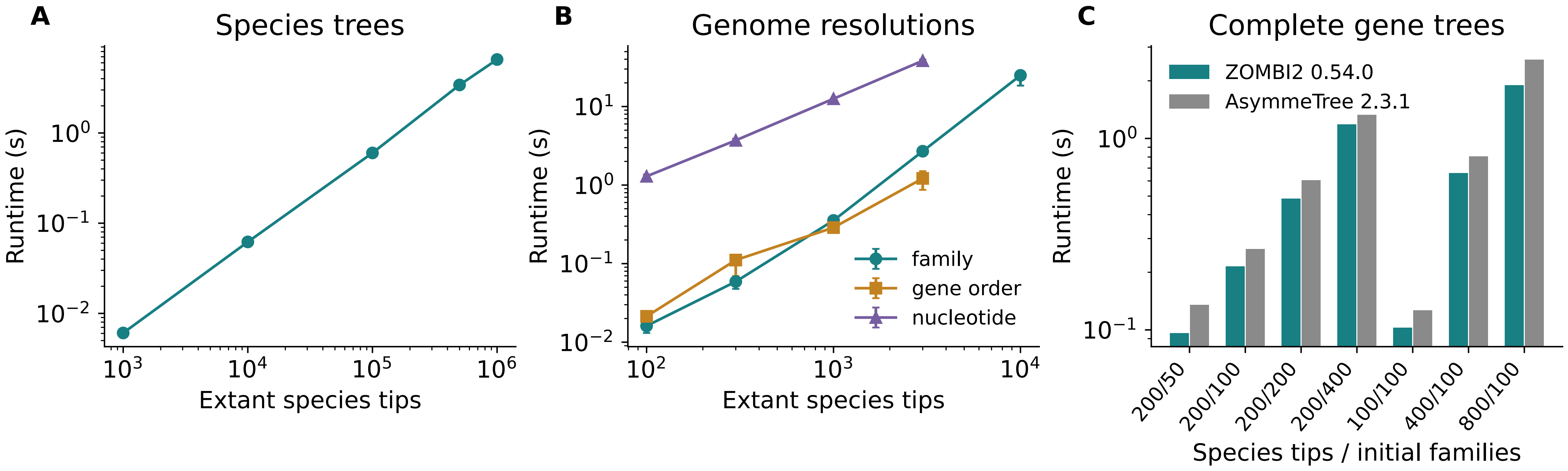

A
Species trees
Runtime (s)
$10^{0}$
$10^{-1}$
$10^{-2}$
$10^{3}$
$10^{4}$
$10^{5}$
$10^{6}$
Extant species tips
B
Genome resolutions
Runtime (s)
$10^{1}$
$10^{0}$
$10^{-1}$
$10^{-2}$
$10^{2}$
$10^{3}$
$10^{4}$
family
gene order
nucleotide
Extant species tips
C
Complete gene trees
Runtime (s)
$10^{0}$
$10^{-1}$
ZOMBI2 0.54.0
AsymmeTree 2.3.1
200/50
200/100
200/200
200/400
100/100
400/100
800/100
Species tips / initial families

### performance-v0.54.0.png

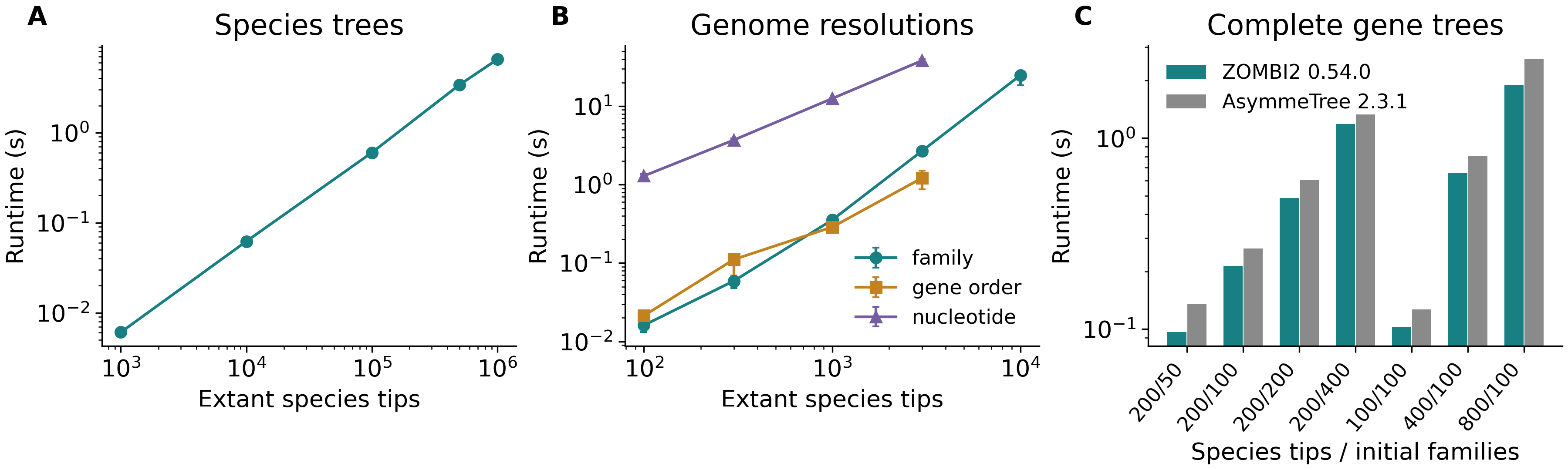

### performance-v0.64.2.pdf

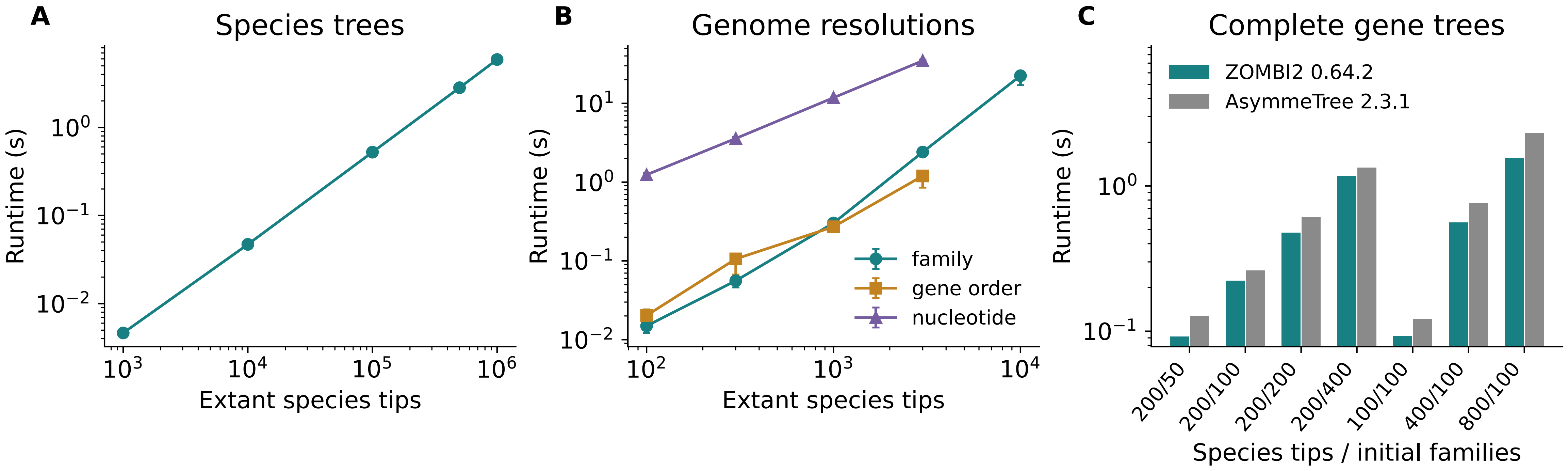


A
Species trees
Runtime (s)
$10^{0}$
$10^{-1}$
$10^{-2}$
$10^{3}$
$10^{4}$
$10^{5}$
$10^{6}$
Extant species tips
B
Genome resolutions
Runtime (s)
$10^{1}$
$10^{0}$
$10^{-1}$
$10^{-2}$
family
gene order
nucleotide
$10^{2}$
$10^{3}$
$10^{4}$
Extant species tips
C
Complete gene trees
ZOMBI2 0.64.2
AsymmeTree 2.3.1
Runtime (s)
$10^{0}$
$10^{-1}$
200/50
200/100
200/200
200/400
100/100
400/100
800/100
Species tips / initial families

### performance-v0.64.2.png

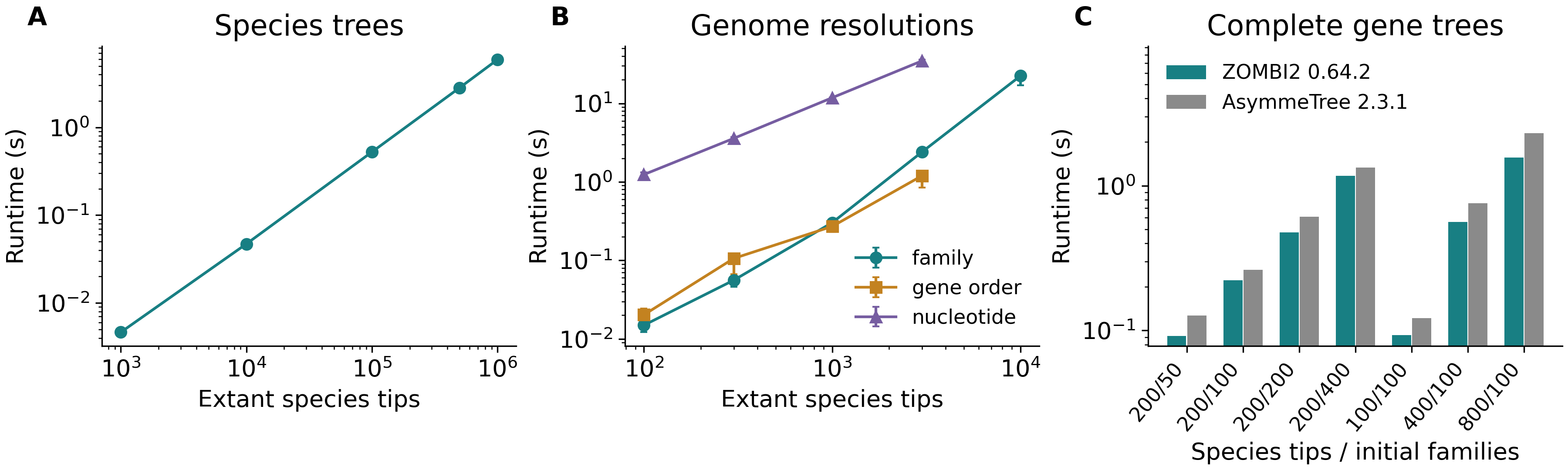

### transfers-before.png

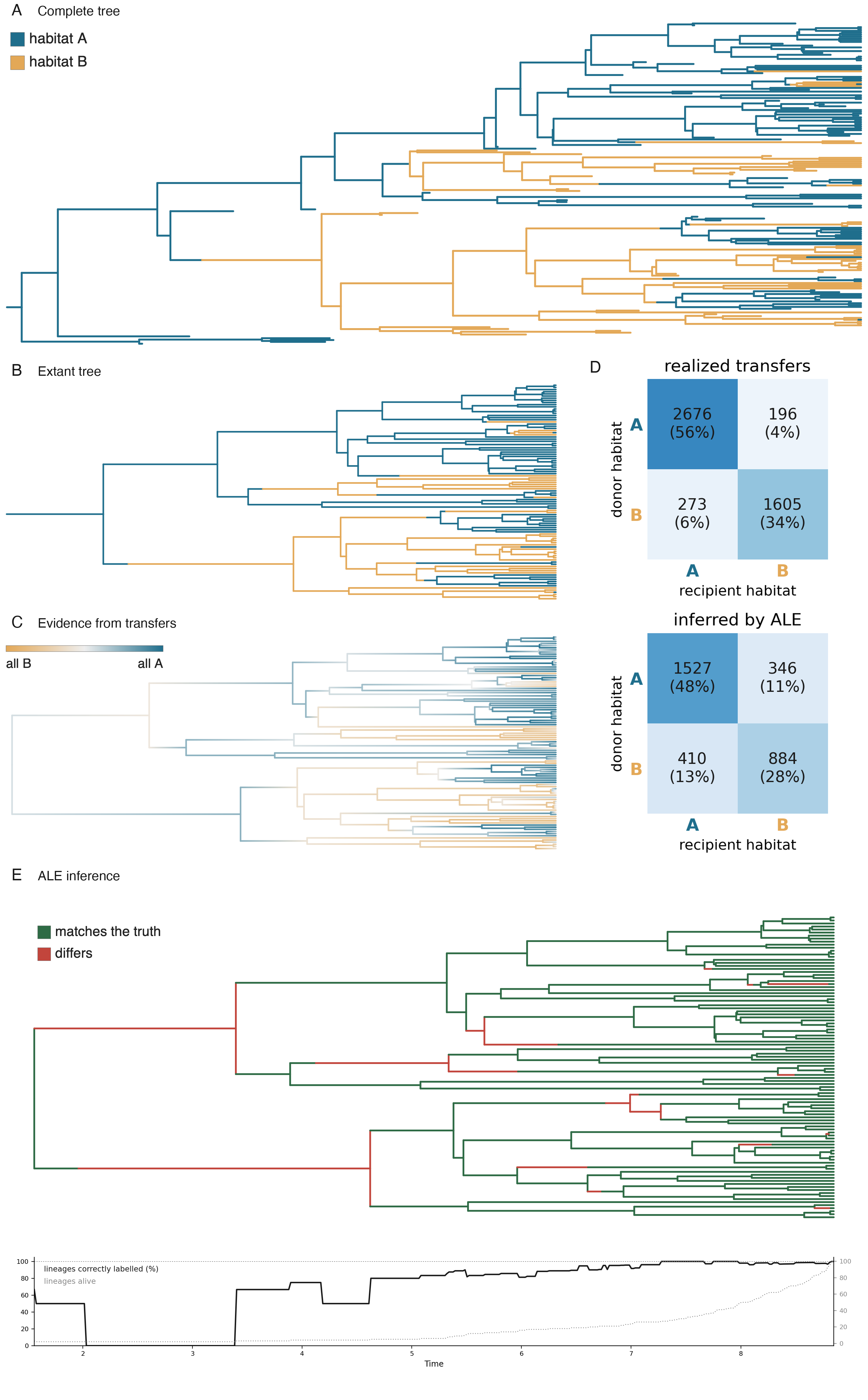

### transfers.png

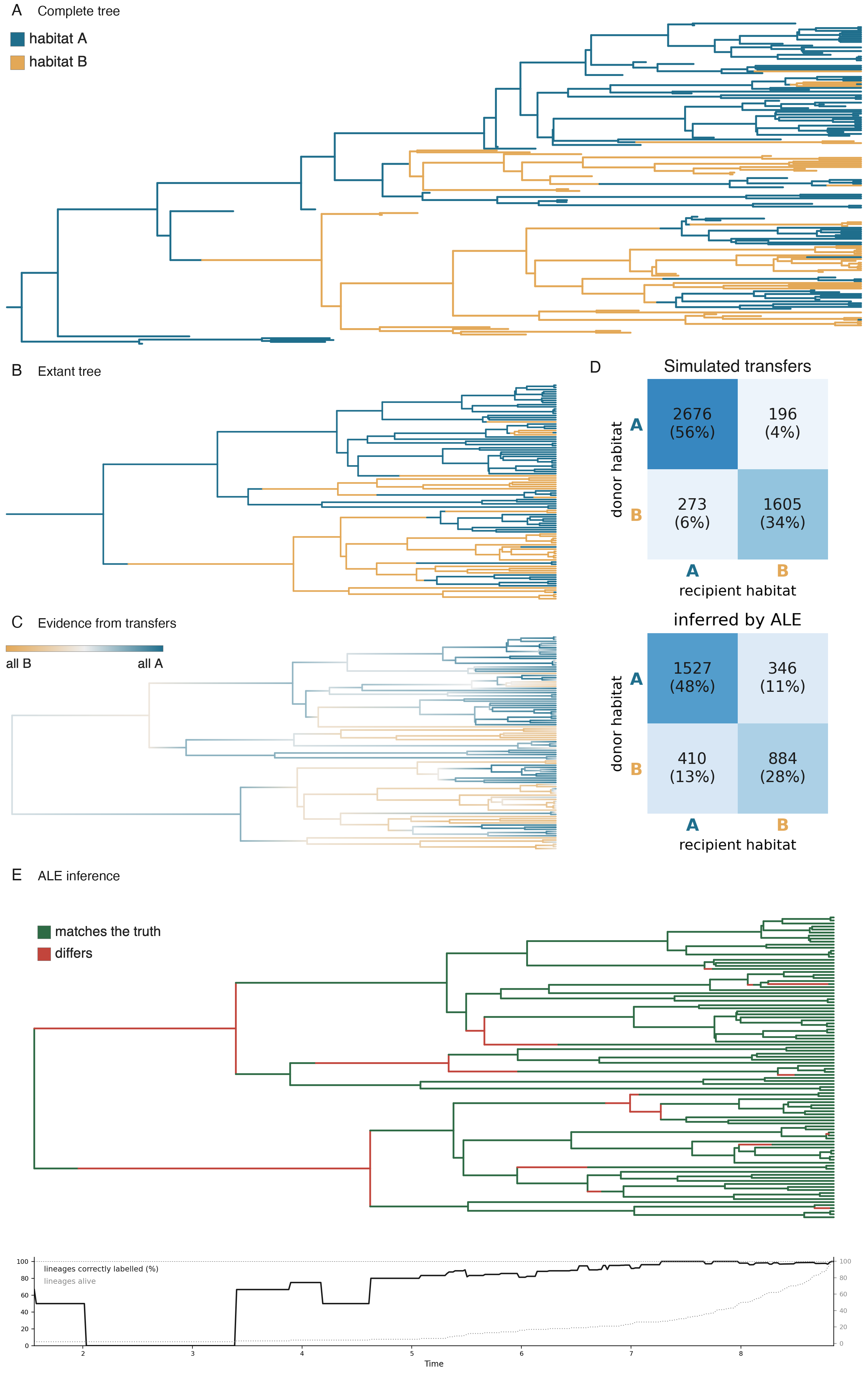

### ZOMBI2-Figure-1-proposed.png

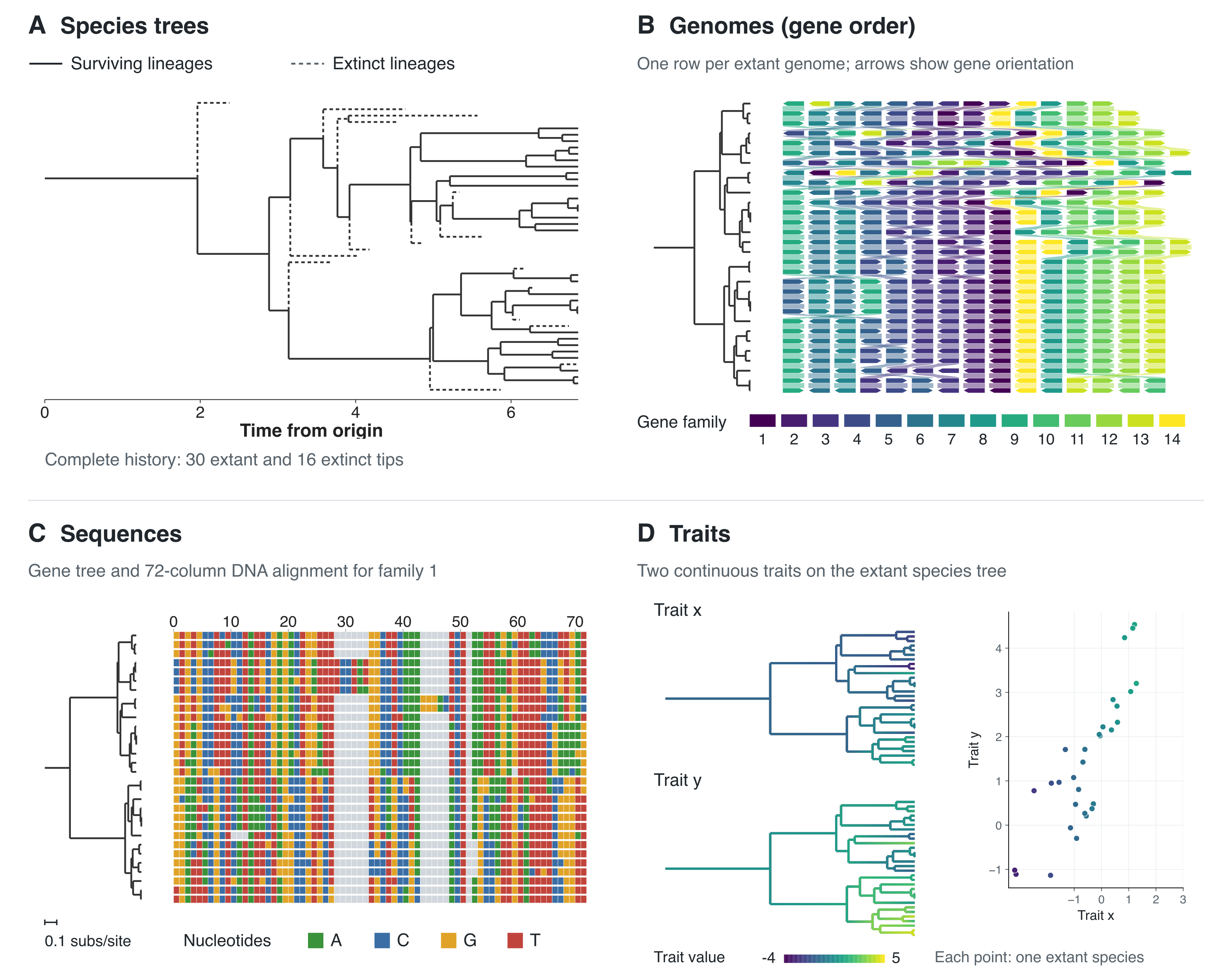

### ZOMBI2-Figure-1-revised.pdf

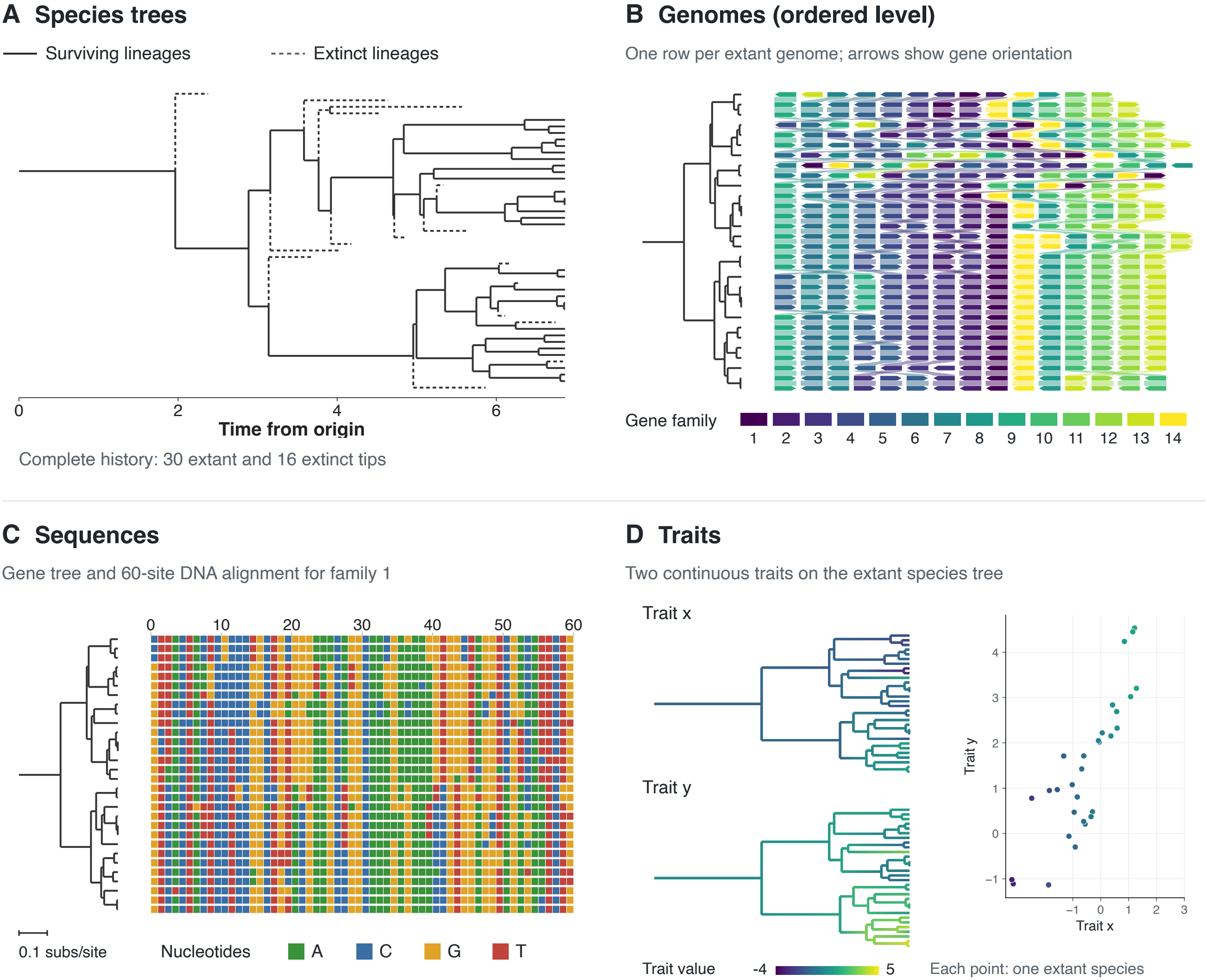

A Species trees
Surviving lineages
Extinct lineages
0 2 4 6
Time from origin
Complete history: 30 extant and 16 extinct tips
B Genomes (ordered level)
One row per extant genome; arrows show gene orientation
Gene family
1 2 3 4 5 6 7 8 9 10 11 12 13 14
C Sequences
Gene tree and 60-site DNA alignment for family 1
0 10 20 30 40 50 60
0.1 subs/site
Nucleotides
A
C
G
T
D Traits
Two continuous traits on the extant species tree
Trait x
Trait y
Trait value
-4
5
Trait y
4
3
2
1
0
−1
−1 0 1 2 3
Trait x
Each point: one extant species

### ZOMBI2-Figure-1-revised.png

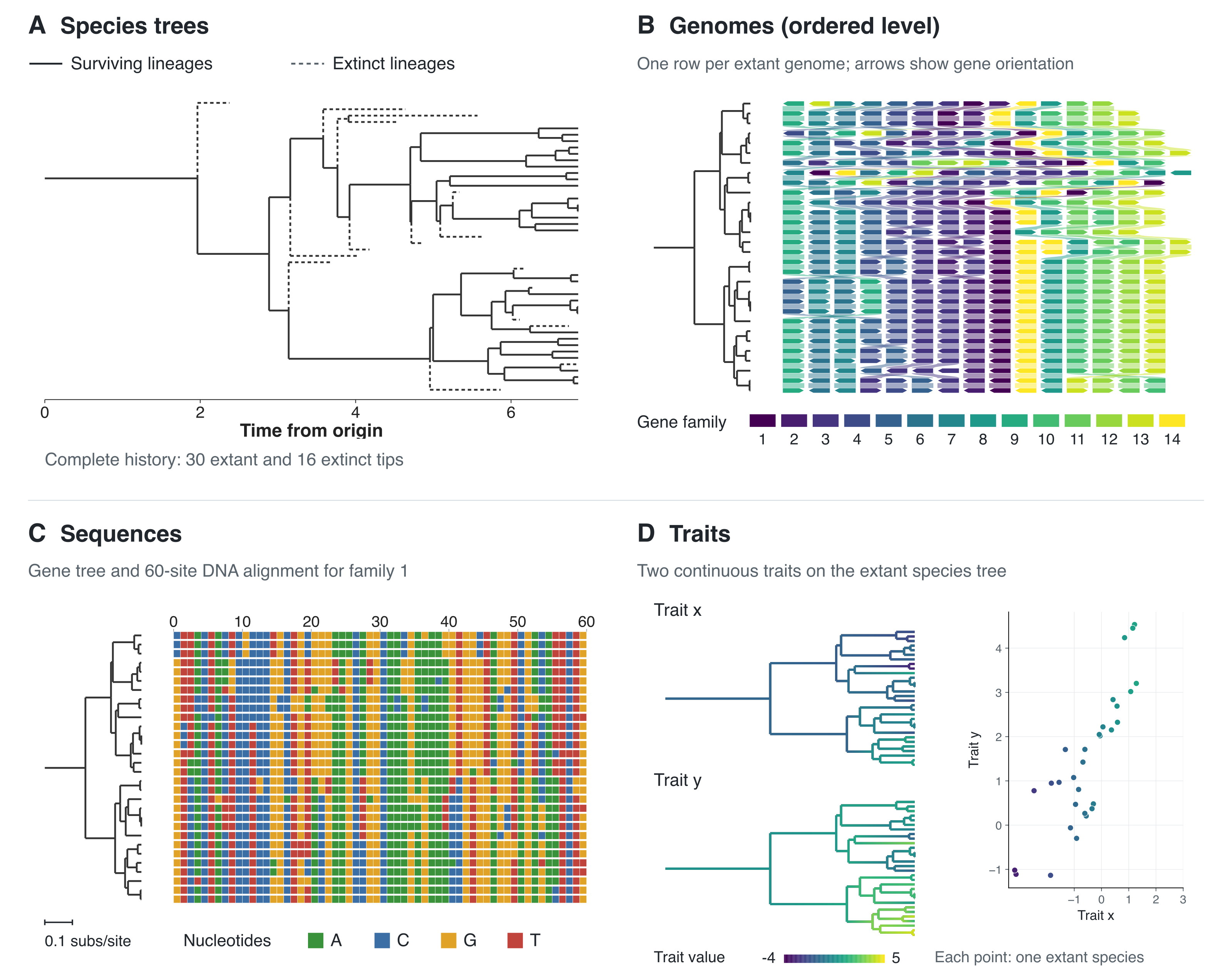
